# Quantitative Single-Cell Stable Isotope Probing of microorganisms using Heme *c*-Based Resonance Raman Microspectroscopy

**DOI:** 10.64898/2026.12.30.777497

**Authors:** Nicole M.J. Geerlings, Arno Schintlmeister, Teresa Weiß, Moritz Fahrner, Sonja V. Alge, Markus C. Schmid, Anton Legin, Marton Palatinszky, Wolfgang Wanek, Ludwig Seidl, Senwei Tong, Sarah Al-Ajeel, Michael Wagner, Holger Daims

## Abstract

Microbial populations often exhibit substantial cell-to-cell variation in metabolic activity, yet quantifying this heterogeneity remains challenging. Here, we establish ^13^C stable-isotope probing coupled with resonance Raman microspectroscopy as an approach to quantify carbon assimilation in individual microorganisms rich in *c*-type cytochromes. In four physiologically distinct chemolithoautotrophic bacteria, ^13^C incorporation caused characteristic red shifts of heme *c*-associated Raman bands. The position of the ν_15_ pyrrole-breathing band closely tracked the ^13^C enrichment of the medium, whereas the relative intensities of its shifted and unshifted bands provided a quantitative proxy for cellular ^13^C incorporation. In the ammonia oxidizer *Nitrosomonas nitrosa*, this proxy correlated strongly with phenylalanine-based Raman estimates (Spearman’s ρ = 0.95) and NanoSIMS measurements (Spearman’s ρ = 0.92). Applied to the nitrite oxidizer *Nitrospira moscoviensis*, the method revealed lower apparent carbon assimilation rates and an initially higher anabolic heterogeneity following a substrate switch from nitrite to formate. Anabolic heterogeneity decreased during incubation with formate, consistent with physiological adaptation, whereas it increased slightly in nitrite-grown controls. This approach enables comparatively rapid, non-destructive analysis of single-cell carbon incorporation and anabolic heterogeneity, particularly in microbial isolates, enrichment cultures, and defined communities where substrate labeling can be controlled.

## Introduction

Our understanding of how microorganisms interact in complex microbial communities and how they shape their environment greatly benefits from measurements of metabolic activity on the single-cell level. Only at this high spatial resolution, key questions on cellular physiology, the variability of cellular activity within spatially structured communities (e.g., biofilms), and intra-population metabolic heterogeneity can be properly addressed (Kopf et al., 2015; Musat et al., 2016; Wagner, 2009). Furthermore, single-cell *in situ* analyses are a powerful approach to test “(meta)omics”-based hypotheses on ecophysiological functions of (uncultured) microorganisms.

One of the most widely available single-cell *in situ* methods used within the field of microbiology is Raman microspectroscopy. Raman microspectroscopy is a form of vibrational spectroscopy that relies on the inelastic scattering of photons, which provides information about the molecular bonds present, and thereby gives insight into the chemical composition of the sample (Lee et al., 2021). When Raman microspectroscopy is applied to analyze microbial cells, a combination of Raman peaks at distinct spectral positions indicate the presence of chemical bonds within (macro)molecules, such as carbohydrates, proteins, lipids, nucleic acids, and pigments such as carotenoids or *c*-type cytochromes (Hu et al., 1993; Huang et al., 2004; Taylor et al., 2017b). Thus, a Raman spectrum can provide a “biochemical fingerprint” of an organism and is useful to monitor the physiological state of a cell (Angel et al., 2018; Cui et al., 2022; Eichorst et al., 2015; Huang et al., 2004; Kubryk et al., 2015; Muhamadali et al., 2015; Weng et al., 2023). To measure metabolic activity at the single-cell level, stable isotope probing (SIP) can be combined with Raman microspectroscopy (Alcolombri et al., 2022; Angel et al., 2018; Berry et al., 2015; Cui et al., 2018; Eichorst et al., 2015; Huang et al., 2004, 2007; Ivleva et al., 2017; Lee et al., 2021; Li et al., 2012; Taylor et al., 2017b; Wagner, 2009; Wang et al., 2016; Weber et al., 2021; Weng et al., 2023). For SIP, substrates enriched in stable isotopes (e.g., ^13^C, ^15^N, ^2^H) are added to the growth medium and are then incorporated into the biomass of metabolically active cells. The mass increase associated with the incorporation of heavy isotope tracers modifies the bond vibrational states and causes a Raman “red-shift” towards lower wavenumbers (Huang et al., 2007, 2004). SIP-Raman approaches have been successful using deuterated water (^2^H_2_O, Berry et al., 2015; Ge et al., 2022), ^13^C labeled substrates (Eichorst et al., 2015; Huang et al., 2004, 2007; Li et al.,1 2012; Taylor et al., 2017b; Weber et al., 2021; Weng et al., 2023; Yue et al., 2026), and ^15^N labeled substrates (Angel et al., 2018; Cui et al., 2018). Co-detection of multiple stable isotopes at the single-cell level is also possible (Cui et al., 2022; Sun et al., 2024; Wang et al., 2016).

Besides Raman microspectroscopy, SIP can also be combined with nanoscale secondary ion mass spectrometry (NanoSIMS) to measure metabolic activity at the single-cell level (Musat et al., 2016; Wagner, 2009). In comparison with Raman microspectroscopy, NanoSIMS offers a much higher spatial resolution (50 nm vs. ∼1 µm), as well as a higher isotope detection sensitivity (Musat et al., 2016; Wagner, 2009). NanoSIMS is sensitive enough to measure isotopic enrichment close to the natural isotope abundance level (Bontognali et al., 2012; Hauri et al., 2016), whereas the detection limit for SIP-Raman is in the range of several at% (Berry et al., 2015; Cui et al., 2018; Schaible et al., 2025; Taylor et al., 2017b). However, Raman microspectroscopy is a non-destructive and relatively rapid technique that can be performed on living cells (Alcolombri et al., 2022; Caro et al., 2024; Lee et al., 2021; Schaible et al., 2025; Wagner, 2009) and even allows for the targeted sorting of active cells based on their labeling by SIP (Berry et al., 2015; Lee et al., 2019; Riva et al., 2023; Yue et al., 2026). Hence, the choice of method should depend on the sensitivity and spatial resolution required as well as the potential need for further downstream analysis.

### SIP-Resonance Raman microspectroscopy

The physical process of light scattering that underlies Raman spectroscopy is a rare event, where just one out of 10^6^ photons interacting with the sample undergo Raman scattering. However, when the energy of the incident photons is close to the energy of an electronic transition in the irradiated molecule, certain Raman active vibrational modes show drastically enhanced Raman scattering cross sections. The associated resonance Raman (RR) signals show an up to 10^6^-fold enhanced intensity and therefore require much shorter acquisition times (milliseconds to seconds vs. minutes) (Lee et al., 2021; Li et al., 2012; Pätzold et al., 2008). For instance, irradiating biological samples with a 532 nm laser light-source generates characteristic Raman spectra for cells containing carotenoids (Li et al., 2012; Pätzold et al., 2008; Taylor et al., 2017b). Single-cell RR microspectroscopy of carotenoids has been combined with ^13^C SIP, and this single-cell resonance Raman-SIP (SCRR-SIP) approach detected carbon assimilation at the single-cell level (Li et al., 2012; Taylor et al., 2017b; Weng et al., 2023).

Another prevalent group of biomolecules showing RR activity are the c-type cytochromes, or more precisely, their heme *c* cofactor(s), where cytochrome *c* is the most studied protein in this group (Bertini et al., 2006; Hu et al., 1993; Spiro and Strekas, 1972). Heme *c* carrying proteins (*c*-type cytochromes) are widespread and an essential part of the electron transport chain of many prokaryotes, where they facilitate electron transfer, both in aerobic and anaerobic respiration (Bertini et al., 2006). Heme *c*-containing proteins are structurally and functionally diverse, but the commonality is that they have at least one heme *c* covalently attached to a polypeptide via two thioether bonds formed by the vinyl groups of the heme *c* and the cysteine side chains in a CXXCH peptide motif (Bertini et al., 2006). Bacteria involved in the biological nitrogen and sulfur cycle often contain many c-type cytochromes with multiple hemes per polypeptide chain and these proteins can represent a significant portion of the total protein pool in chemolithoautotrophic microbes such as nitrifiers, anaerobic ammonium oxidizers, and sulfide oxidizers (Bertini et al., 2006; Klotz et al., 2008). Raman spectra of *c*-type cytochromes exhibit a rich pattern of Raman bands in the spectral range from 600 to 1700 cm^-1^, arising from RR active vibrational modes of the heme chromophores. Hence, whenever we discuss RR Raman microscopy related to c-type cytochromes, we refer to heme *c*. The RR effect of heme *c* has been leveraged to map the microbial distribution of nitrifiers and anammox bacteria in their natural environment (Pätzold et al., 2008) and to automatically sort microbial cells rich in *c*-type cytochromes out of a nitrite-oxidizing enrichment culture (Lee et al., 2019). Raman microspectroscopy on heme *c* has also been used to detect microorganisms capable of extracellular electron transfer (Virdis et al., 2012) and to monitor the heme *c* oxidation state of cytochromes along a redox gradient in cable bacteria (Bjerg et al., 2018). SCRR-SIP analysis of heme *c*-associated peaks has been successful in distinguishing active diazotrophs from other members of a soil community via ^15^N_2_ incubation (Cui et al., 2018) and in identifying novel sulfur-oxidizing chemoautotrophs in coastal sediments via ^13^C incorporation (Yue et al., 2026).

Here, we demonstrate that SCRR-SIP using ^13^C can be utilized for the assessment of single-cell activities of functionally diverse bacteria containing elevated amounts of *c*-type cytochromes. Furthermore, we compared the relative intensities of the red-shifted and unshifted ν_15_ heme *c*-associated peak (f_cell_[heme *c*]) as a proxy for single-cell activity with two established methods to quantify single-cell activity: the phenylalanine Raman peak intensity ratio (f_cell_[phe], Weber et al., 2021), and the ^13^C isotope fractions as measured by NanoSIMS (Musat et al., 2016). Because f_cell_[heme *c*] showed a significant correlation with both f_cell_[phe] and the NanoSIMS measurements, we concluded that it is a useful quantitative proxy for single-cell activity. To highlight the quantitative aspect of this approach, we investigated the single-cell response of the nitrite-oxidizing bacterium *Nitrospira moscoviensis* during a substrate switch from nitrite to formate.

## Methods

### Cultivation of Nitrospira inopinata, Nitrospira moscoviensis, and Nitrosomonas nitrosa

For all nitrifying organisms, a mineral medium (Daims et al., 2015) was prepared that contained per 1000 mL of water 0.584 g NaCl, 75 mg KCl, 11 mg CaCl_2_·2H_2_O, 24 mg MgSO_4_·7H_2_O, 34.4 µg MnSO_4_·1H_2_O, 50 µg H_3_BO_3_, 70.0 µg ZnCl_2_, 72.6 µg Na_2_MoO_4_·2H_2_O, 20 µg CuCl_2_·2H_2_O, 24.0 µg NiCl_2_·6H_2_O, 80.0 µg CoCl_2_·6H_2_O, 1.0 mg FeSO_4_·7 H_2_O, 3.0 µg Na_2_SeO_3_·5H_2_O, 4.0 µg Na_2_WO_4_·2H_2_O. As a buffering agent, 1 g·L^-1^ of HEPES was added. Before autoclaving, the pH of the medium was adjusted by adding a 1 M NaOH solution until pH 7.8 was reached. After autoclaving, 10 mL·L^-1^ of a 5.44 g·L^-1^ NaH_2_PO_4_ solution was added to a final concentration of 54.4 mg·L^-1^.

### Incubation experiments with *N. inopinata, N. moscoviensis* and *N. nitrosa* for ^13^C labeling

Pure cultures of *N. inopinata, N. moscoviensis* and *N. nitrosa* were grown in mineral medium amended with 1 mM NH_4_Cl (*N. inopinata, N. nitrosa*) or 1 mM NaNO_2_ (*N. moscoviensis*) and 2 mM NaHCO_3_. These cultures were grown using isotopically unlabeled substrate solutions. Cultures were incubated in the dark at 37 °C ( *N. inopinata, N. moscoviensis*) or 28 °C (*N. nitrosa*).

Biomass was harvested by centrifuging 100 mL of each culture (3500×g, 25 min, 37 °C for *N. inopinata* and *N. moscoviensis*, 28 °C for *N. nitrosa*). The cells were washed twice and re-suspended in 7 mL mineral medium, and for each species 1 mL aliquots were distributed into five 60 mL serum bottles that had already been filled with 45 mL mineral medium amended with 1 mM NaNO_2_ for *N. moscoviensis* and 1 mM NH_4_Cl for *N. inopinata* and *N. nitrosa* (triplicates for the ^13^C labelling incubations plus duplicates for the ^12^C control incubations). To each serum bottle, NaHCO_3_ was added from a sterile-filtered 1 M stock solutions to reach a final concentration HCO_3_^-^ of 2 mM, either labeled with 98 at% ^13^C (Sigma Aldrich), resulting in a media containing 89.2 at% ^13^C, or unlabeled (1.1% ^13^C). To minimize ^13^C label dilution during incubations, the serum bottles were tightly closed using a rubber stopper and a crimp seal to avoid isotope exchange with the atmosphere (via CO _2_). All serum bottles were incubated in the dark at 37°C (*N. inopinata, N. moscoviensis*) or 28 °C (*N. nitrosa*). *N. inopinata* cells were sampled after 7 days of incubation. Samples of *N. moscoviensis* and *N. nitrosa* cells were taken after 48 h and 6 days of incubation.

### Incubation experiments with *N. inopinata* for ^2^H and ^15^N labeling

A pure culture of *N. inopinata* was grown as described in the previous paragraph. Biomass was harvested by centrifuging 100 mL of the culture (3500×g, 25 min, 37 °C). The cells were washed twice with mineral medium and re-suspended in 10 mL of fresh mineral medium, and 1 mL aliquots were distributed into nine 60 mL serum bottles that had already been filled with 45 mL unlabeled mineral medium (6 bottles) or mineral medium prepared with 20% (vol/vol) D_2_O (99.9% at% D; Sigma–Aldrich, 3 bottles). To each serum bottle, 1 mM NH_4_Cl was added as substrate. To three bottles filled with unlabeled mineral medium, ^15^NH_4_Cl (98 at%, Sigma Aldrich) was added whereas for all other incubations, NH_4_Cl with natural ^15^N abundance (0.37 at%) was added. As carbon source, 2 mM NaHCO_3_ was added. All bottles were incubated in the dark at 37 °C, and samples were taken after 5 days (^15^N incubation) or 7 days (D_2_O incubation).

### Incubation experiments with *Desulfurivibrio alkaliphilus* for ^13^C labeling

A pure culture of *D. alkaliphilus* (DSM 19089, ATH2) was grown anaerobically in a 500 mL Schott bottle in an alkaline mineral medium with a pH of 9.3 (Chen et al., 2025) containing 3 g·L^-1^ NaCl, 0.25 g·L^-1^ K_2_HPO_4_, 0.65 g·L^-1^ Na_2_CO_3_ and 1.5 g·L^-1^ NaHCO_3_. According to the original protocol, 6.5 g·L^-1^ Na_2_CO_3_ and 15 g·L^-1^ NaHCO_3_ were added to the medium, but in order to decrease the total amount of ^13^C-labeled bicarbonate necessary for the incubation experiments, only 10% of these amounts was used. After sterilization, the medium was made anoxic by flushing the headspace with N_2_. After that, the medium was supplemented with sterile-filtered 4 mM NH_4_Cl, 1 mM MgCl_2_·6H_2_O, 1 mL·L^-1^ trace element solution (Widdel and Bak, 1992), 1 mL·L^-1^ selenite-tungstate solution, 1 mL·L^-1^ riboflavin vitamin solution, 1 mL·L^-1^ B_12_ vitamin solution, 1 mL·L^-1^ 7 vitamin solution, and 1 mL·L^-1^ thiamine solution (Widdel and Bak, 1992). The culture was grown under nitrate-reducing, sulfide-oxidizing conditions with 3 mM Na_2_S·9H_2_O and 3 mM KNO_3_ added as substrates.

Incubation experiments were prepared in triplicate in 60 mL serum bottles filled with alkaline medium, which had been prepared without bicarbonate addition. Bicarbonate was then added by injecting a sterile-filtered ^13^C-labeled (98 at%) or an unlabeled stock solution (controls) leading to incubations with either 66% ^13^C (NaHCO_3_ + Na_2_CO_3_) or natural isotope composition. After bicarbonate addition, 3.6 mL of the *D. alkaliphilus* pure culture was added aseptically and anaerobically. The cultures were incubated at room temperature and 15 mL samples were taken after 48 h and 7 days.

### Incubation of *N. inopinata* for RR peak shift calibration and NanoSIMS measurements

To investigate the effect of the ^13^C isotope content of the medium on the heme *c*-associated Raman peak shift, *N. inopinata* was subjected to different concentrations of ^13^C-bicarbonate. Biomass from 100 mL of pure culture was harvested by centrifugation (3500×g, 25 min, 37 °C). The cell pellet was resuspended in 30 mL of ammonium- and bicarbonate-free mineral medium (composition see above). 1 mL aliquots of the resuspended biomass were added aseptically with a needle to 60 mL serum bottles that had been pre-filled with 45 mL of mineral medium amended with 1 mM NH_4_Cl and closed with a crimp cap to avoid isotope exchange with the atmosphere and thereby prevent ^13^C label dilution. The isotope label content of the media (f_medium_ = ^13^C/(^12^C + ^13^C), given at%) was adjusted by mixing appropriate amounts of NaH^13^CO_3_ (98 at% ^13^C) with isotopically unlabeled NaHCO_3_ (1.1 at% ^13^C). To each bottle, 2 mM of the prepared bicarbonate solutions was added. Considering the background dissolved inorganic carbon (DIC) measured in the media (see below) before adding labeled ^13^C, this yielded ^13^C label contents of 1.1, 2.8, 4.6, 6.9, 9.2, 22.8, 45.6, and 89.2 at%. Each incubation was conducted in triplicate.

After one week of incubation, the bottles were opened and the biomass in 10 mL aliquots sampled from each bottle was harvested by centrifugation (3500×g, 25 min, 37 °C). The cell pellets were re-suspended in 1 mL of fresh medium and added to a fresh, pre-filled 60 mL serum bottle that was closed with a crimp cap. Each bottle contained 1 mM NH_4_Cl and 2 mM bicarbonate of the targeted ^13^C content. This procedure was repeated three times, corresponding to a total time of incubation of four weeks. The repeated transfers and long incubation time ensured that all cells were as close as possible to isotopic equilibrium with the media.

### Incubation of *N. nitrosa* for comparing single-cell analysis methods

Pure cultures of *N. nitrosa* were used for single-cell comparison experiments, because the larger cell size of this species compared to *N. inopinata* led to reduced background noise in Raman microspectroscopy and facilitated NanoSIMS analysis. Labeling experiments were performed similarly to the incubations for RR peak-shift calibration with *N. inopinata* (see above), but with varying incubation times and without transfers to fresh media to obtain a mixture of cells exhibiting a wide range of label content.

Again, 100 mL of a pure culture was harvested by centrifugation (3500× g, 25 min, 28 °C) and the cells were re-suspended in fresh mineral medium. Aliquots of 1 mL were divided into nine 60 mL serum bottles that had been pre-filled with 45 mL of mineral medium amended with 1 mM NH_4_Cl and 2 mM of bicarbonate with either a ^13^C content of 1.1, 6.9 or 89.2 at% (triplicate bottles for each ^13^C content). For the first batch of incubations, samples were taken after 2 h, 6.5 h, 24 h, 72 h and 6 d. For the second batch of incubations, samples were taken after 3 h, 6.5 h, 13 h and 19 h.

### Incubation of *N. moscoviensis* with nitrite or formate

*N. moscoviensis* was grown in mineral medium supplemented with 1 mM sterile NaNO_2_, at 37 °C without agitation and in the dark. The nitrite concentration of the medium was regularly checked using nitrite test stripes (Merkoquant; Merck), and once nitrite was consumed, it was replenished. *N. moscoviensis* biomass was harvested by centrifugation (8,228 × g, 10 min, 37 °C). The cell pellet was re-suspended in 30 mL of nitrite-free mineral medium and centrifuged again. This step was repeated once more until no residual nitrite was detected by the test stripes. After the final washing step, the cells were re-suspended in nitrite-free mineral medium and 80 mL aliquots were distributed into six 150 mL serum bottles. To two of the bottles, 2 mM nitrite was added, whereas the other two bottles received 2 mM of ^13^C-labeled formate (Sigma Aldrich) as substrate. To each bottle, 2 mM of a bicarbonate solution with a 98% ^13^C content was added. The bottles were then closed with butyl rubber stoppers and crimp caps. All bottles were incubated at 37 °C in the dark. After 22 h, 46 h, 70 h, 118 h, 166 h, and 214 h, a 7 mL aliquot was sampled from each bottle. One mL of each aliquot was fixed with 1% glutaraldehyde for 10 to 20 min and then flash frozen and stored at -80°C for later cell count analysis, and 1 mL was immediately stored at -20 °C to analyze the concentration of nitrite and nitrate or formate, respectively. The rest of each aliquot was prepared for Raman analysis (see below).

### Chemical analyses

Nitrite and nitrate concentrations were measured photometrically in the same sample. First, the concentration of nitrite was determined using the Griess assay (Griess-Romijn van Eck, 1966). Following nitrite determination, nitrate was reduced to nitrite by addition of vanadium(III)chloride and measured as NO_x_ by the Griess assay. Nitrate concentrations were calculated from the NO_x_ measurements as described elsewhere (Miranda et al., 2001). Additional nitrite standards were included to account for inaccuracies in nitrate determination at high nitrite concentrations. A standard series of sodium formate solutions was prepared in the mineral medium described above. To minimize interference from the high chloride concentrations in the medium, both standards and samples were diluted 1:4 with Milli-Q water. Formate concentrations were determined by high-performance anion-exchange chromatography (HPAEC; Dionex ICS-5000, Thermo Fisher Scientific, Vienna, Austria) with conductivity detection, using Chromeleon 7.2 software for data acquisition and analysis. Anions were separated on a Dionex IonPac AS11-HC analytical column (2 × 250 mm) equipped with an AS11-HC guard column (2 × 50 mm), at a flow rate of 0.3 mL min⁻¹ and a column temperature of 30°C. Samples were injected at a volume of 10 µL and separated using the following KOH gradient: 0–0.2 min, 1 mM; 0.2–17 min, 1–85 mM; 17– 20 min, 85 mM; 20–21 min, 85–1 mM; and 21–30 min, 1 mM. The KOH gradient was generated online using an EGM4 eluent generator.

### N. moscoviensis cell counts

Growth was monitored by flow cytometry. Cells were stained with SYBR-Green 1x (ThermoFisher) and incubated for 5 to 10 minutes at room temperature in the dark. Flow cytometric analysis was performed using a CytoFLEX S flow cytometer (Beckman Coulter) equipped with a blue 488 nm laser. SYBR-Green emission was detected using a 525/40 nm bandpass filter. The acquisition threshold (trigger) was set on the green fluorescent channel to minimize the detection of non-fluorescent background particles and electronic noise. Background particles were discriminated from cells by gating of SYBR-Green positive cells that displayed fluorescence shifts relative to unstained controls. For each sample, 100 µL of (diluted) sample was measured. Total counts were monitored over time, and only data acquired during the period of stable event rates (counts per second) were included in the analysis. Gating was adapted individually for each sample to account for sample-specific variation. Multiplets (events in which the instrument records two or more microbial cells as one) were identified to assess whether cell aggregation might cause an underestimation of total cell counts. To identify multiplets, density plots displaying the pulse-area versus pulse-height of the side scatter were analyzed using the CytExpert software v2.6 (Beckman Coulter).

The specific growth rate (k; h^−1^) was estimated via linear regression analysis of ln(cell_t_/cell_0_) versus time (hour) over an apparent exponential growth phase:

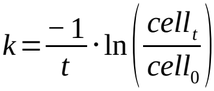

Here, cell_t_ is the cell density (in cells mL^-1^) at sampling time t (hours) and cell_0_ is the cell density at time point 0. The corresponding doubling time (τ) was then calculated as:

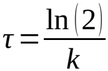

### Background dissolved inorganic carbon measurement in the mineral medium

To determine the background DIC concentration of the medium used in the incubation experiments, autoclaved medium without additional DIC was equilibrated with air at 37 °C and pH 7.8, identical to the conditions used during the incubations. For DIC analysis, 12-mL glass vials were amended with 100 µL 85% phosphoric acid, sealed airtight with screw caps containing septa, and flushed with N_2_ for 3 min. Subsequently, 1 mL of medium was injected into these vials, gently mixed with the phosphoric acid, and incubated overnight to allow complete conversion of DIC to CO_2_. The CO_2_ released into the headspace was analyzed using GC-IRMS (GasBench II system coupled to a Delta V Advantage IRMS, Thermo Fisher Scientific, Bremen, Germany). DIC concentrations were calculated using liquid Li_2_CO_3_ standards of known concentrations. Measurements were performed in triplicate.

### Cell collection and fixation for Raman analysis

Cells from all bacterial strains were harvested by taking 5 to 50 mL of culture and fixed directly by adding the appropriate amounts of a 23.5% (v/v) formaldehyde solution to a final concentration of 2% (v/v) formaldehyde. Cells were fixed for 1 h at room temperature. The biomass was then collected by centrifugation (3500×g, 25 min, 4 °C), washed three times in 1× phosphate buffered saline (PBS) to remove residual formaldehyde, and stored in a 1:1 mixture of PBS with 98% (v/v) ethanol at -20 °C until analysis.

For the nitrite and formate incubation experiments with *N. moscoviensis*, cells were collected by filtration on a polycarbonate filter (0.22 µm pore size, 47 mm diameter) instead of centrifugation. The collected cells were washed on the filter with 1× PBS and then with Milli-Q water (Millipore), air-dried, and stored at -20 °C until analysis.

### Confocal Raman microspectroscopy

Fixed cells were spotted onto aluminum-coated glass slides (Al136; EMF Corporation) and washed by dipping the slides into ice-cold Milli-Q water to remove residual buffer. Cells deposited on filters were transferred to aluminum-coated glass slides by the Filter-Transfer-Freeze technique (Taylor et al., 2017a), which minimized cell loss and carryover of buffer salts and is therefore the recommended preparation method.

Raman spectra of single cells were acquired using a LabRAM HR800 confocal Raman microspectroscope (Horiba Jobin-Yvon) with 800 mm focal length. The instrument was equipped with a 532 nm neodymium-yttrium aluminum garnet laser. Spectra were acquired over different wavenumber ranges, which always included the fingerprint region from 600 to 1800 cm^-1^, using a laser power of 10% through a 100× magnification Leica air objective lens (numerical aperture, 0.9). The entrance slit width was set to 100 µm. Spectra were recorded with 300 lines mm^-1^ diffraction grating, yielding a spectral resolution of 1.6 to 2.4 cm^-1^ and a spectral coverage from 150 to 3200 cm^-1^. For evaluating the extent of Raman peak shift as a function of isotope labeling strength, and for correlative Raman-NanoSIMS analyses, a 600 lines mm^-1^ diffraction grating was used, which yielded a spectral resolution of 0.9 to 1.2 cm^-1^ with the trade-off that the spectral coverage was lower (300 to 1900 cm^-1^). For those spectra, only the fingerprint region was acquired. Both settings allowed for the measurement of the phenylalanine peak, which is the sharpest of the non-resonant Raman peaks among biologically important compounds (Lee et al., 2021). Calibration was done using the strong Raman peak of a silicon wafer at 520.5 cm^-1^, either before the start of an experiment or at the start of each day if analyses took longer. The acquisition time to record the heme *c* peaks was either 5 s or 10 s, and spectra were only acquired once per cell to prevent bleaching. Spectra to assess deuterium uptake (by recording the C-H and C-D peak) were acquired by 80 s measurements after the 10 s measurements for recording the heme *c* peaks were done.

### Raman spectra preprocessing

Raman spectra were preprocessed using the RamanSPy Python library, which enables the definition of preprocessing pipelines (Georgiev et al., 2024). For spectral visualization, spectra were confined to the wavenumber range from 600 to 1800 cm ^-1^ or from 600 to 3200 cm^-1^. Baseline correction was performed using a modified second-degree polynomial to remove the intensity contribution from (auto)fluorescence while preserving the Raman bands. Specifically, the baseline was estimated by least-squares polynomial fitting, with the fitting procedure modified so that any points of the fitted curve lying above the measured spectrum were replaced by the corresponding original spectral intensities. In this way, Raman bands were excluded from the baseline fit. This process of curve-fitting and reassignment was repeated for up to 250 iterations (Gan et al., 2006; Lieber and Mahadevan-Jansen, 2003). Peak intensities were normalized by the highest peak intensity present in a spectrum.

### Multivariate analysis

Differences between preprocessed Raman spectra of *N. inopinata* cells equilibrated with the ^13^C at% of the medium were examined via principal component analysis (PCA), the principal components were then used for a discriminant function analysis (PC-DFA) (Gromski et al., 2015).

### Spectra simulation and calculation of the wavenumber shift of the pyrrole breathing mode

Our calculations of the red-shift of the band associated with the pyrrole breathing mode, ν_15_, as a function of the ^13^C content in the medium were based on three assumptions: *i*) the red-shift depended only on the ^13^C substitution within a pyrrole group, *ii)* the red-shift depended solely on the mass of the pyrrole isotopomer but not on the positions of the substituted carbon atoms, and *iii)* the peak shift was not affected by interactions between the different pyrrole groups within a heme. This simplification reduced the theoretical number of 2^34^ isotopomers of heme *c* to only five mass isotopomers of pyrrole. The Raman shift (i.e., wavenumber position) was calculated by assuming that each additional ^13^C atom in a pyrrole structure causes the same extent of red-shift, which is a fraction of the difference between the wavenumber positions of the unlabeled (748 cm^-1^) and the most labeled samples (727 cm^-1^).

The probability *P_i_* for the formation of a given mass isotopomer, *i*, was calculated using the following function (adapted from (Li et al., 2013)):

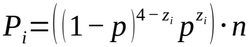

where *p* is the fractional ^13^C content (0 ≤ p ≤ 1), *z_i_* is the number of ^13^C atoms in the isotopomer, and *n* is the number of isotopomers that can be formed based on the assumption that each carbon atom in the pyrrole group results from a combination of four independent statistical events (e.g., there are four combinations to get one ^13^C substitution and six combinations that would result in two ^13^C substitutions). The calculated *P_i_* value for each isotopomer was then used as the relative intensity contribution of the peaks from the different mass isotopomers.

For each mass isotopomer, *i*, of pyrrole, a Voigt function representing the individual Raman band was modeled using SciPy (Virtanen et al., 2020). A Voigt profile is a convolution of a Gaussian probability distribution and a Lorentzian probability. If *G*(*x*; *σ*) is the centered Gaussian function, with x being the center of the peak, and *σ* is a constant that represents the standard deviation of a Gaussian distribution, and *L*(*x*; *ɣ*) is the centered Lorentzian function, where *ɣ* is a constant that represents the half-width at half-maximum of the Lorentzian distribution, the centered Voigt profile is given by:

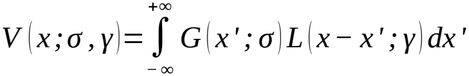

The defining integral can be written as:

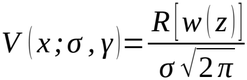

where *Re*[*w*(*z*)] is the real part of the Faddeeva function evaluated for

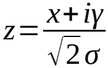

Values of *σ* and *ɣ* were calculated using the value for the full-width at half-maximum (FWHM) observed in the unlabeled peak:

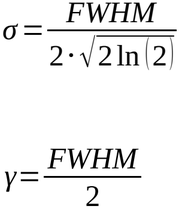

The resulting spectra of pyrrole at each of the different ^13^C labeling levels (p = 1.1, 2.8, 4.6, 6.9, 9.2, 22.8, 45.6, and 89.2%) were calculated by summation of the five different Voigt peaks using:

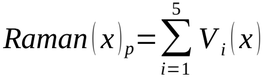

### Comparison of heme *c* and phenylalanine Raman peaks

Comparison of the spectra was performed on a per-cell basis. The laser power was set to 10% and a 600 lines mm^-1^ diffraction grating was used. First, a spectrum covering the heme *c* peaks was acquired for 10 s. Afterwards, the same cell was bleached for a period of 4 min to reduce the intensity of the heme *c* peaks to a minimum (Pätzold et al., 2006). Then, another spectrum was acquired with a 2 min acquisition time, which showed the phenylalanine peaks. As also observed by Pätzold et al (2006), bleaching did not affect the phenylalanine peaks.

### Raman peak deconvolution

For deconvolution of the heme *c* peaks obtained from cells incubated with 89.2 at% ^13^C labeled bicarbonate, spectra were confined to the wavenumber range from 680 to 800 cm^-1^. Local baselining and peak intensity normalization were performed as described above. Spectra were then subjected to a nonlinear least-squares peak-fitting routine that iteratively fitted two Voigt probability distribution functions positioned at 748 and 727 cm ^-1^ of the recorded spectrum. As explained above, a Voigt probability distribution function is a convolution of a Gaussian and a Lorentzian distribution and can be described by four parameters: peak position, σ, ɣ, and amplitude. The positions of the pyrrole breathing mode peaks at 748 and 727 cm^-1^ were allowed to vary by ±2 cm^-1^, and the wavenumber difference between them was adjusted in the range from 19 to 23 cm^-1^. The amplitude was unbound, and the σ and ɣ parameters were limited to 5, based on the maximum values observed in peaks from cells incubated with the most labeled (89.2 at% ^13^C) or unlabeled (1.1 at% ^13^C) bicarbonate. For spectra obtained from cells incubated with 6.9 at% ^13^C labeled bicarbonate, the positions of the pyrrole breathing mode peaks at 748 and 746 cm ^-1^ were allowed to vary by ±2 cm^-1^ and the wavenumber difference between them was adjusted to a range of 1 to 3 cm^-1^. Peak deconvolution performed on individual cells from which the phenylalanine peaks were also analyzed can be found in the Supplemental Material (peakfits_hemec.pdf).

For deconvolution of the phenylalanine peaks, the acquired spectra were confined to the wavenumber range from 950 to 1030 cm^-1^. Local baselining and peak intensity normalization were performed as described above. The recorded spectra were subjected to a nonlinear least-squares peak-fitting routine that iteratively fitted five Voigt probability distribution functions positioned at 967, 978, 988, 1002, and 1010 cm ^-1^. Peak positions of the 967 and 1002 cm^-1^ peaks were allowed to vary by ± 3 cm^-1^ and the wavenumber difference between them was adjusted in the range from 34 to 36 cm ^-1^. The σ and ɣ parameters were limited to 4, which was the maximum value observed in spectra acquired from unlabeled cells. The boundaries for the σ and ɣ parameters were assumed to be identical for the red-shifted peak. Similar to the peak deconvolution conducted by Weber et al. (2021) the unassigned peaks at 978, 988 and 1010 cm^-1^ were introduced to improve the quality of fit. The peaks at 978 and 1010 cm^-1^ appear as shoulders to the right of the shifted and unshifted phenylalanine peak, respectively. Peaks at 978, 988, and 1010 cm^-1^ were allowed to vary by ± 5 cm^-1^. Peak deconvolution on the phenylalanine peaks performed on individual cells can be found in the Supplemental Material (peakfits_phenylalanine.pdf).

### Calculation of the cellular ^13^C content based on Raman peaks

The cellular ^13^C content (f_cell_), as determined by ν_15_ heme *c*-associated peak analysis, was compared to f_cell_ as determined by phenylalanine peak analysis on a per-cell basis.

For the ν_15_ heme *c*-associated peaks from the 89.2 at% ^13^C labeling incubations, f_cell_[heme *c*] was calculated as follows:

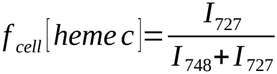

where *I*_748_ is the intensity of the deconvoluted peak at wavenumber 748 cm^-1^ and *I*_727_ is the intensity of the red-shifted deconvoluted peak at wavenumber 727 cm^-1^. For the 6.9 at% ^13^C labeling experiments, the calculation was the same, but the position of the red-shifted peak was set to 746 cm^-1^.

The ^13^C fractional abundance using the phenylalanine peak was defined as:

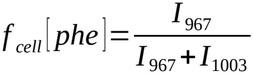

### Calculation of the signal-to-noise ratio

Signal-to-noise ratios (SNR) for the heme *c* and phenylalanine peaks were evaluated in spectra from cells that had first been measured to analyze heme *c* peaks and then bleached and measured to analyze the phenylalanine peaks. SNR was calculated as follows:

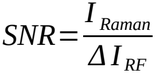

where I_Raman_ is the intensity value of the Raman peak and ΔI_RF_ the random fluctuation noise at the baseline (Fang et al., 2024). I_Raman_ was determined as the peak with the highest intensity in the wavenumber region 720-780 cm^-1^ for heme *c* and in the region 950-1020 cm^-1^ for phenylalanine. For all spectra, ΔI_RF_ was determined in a region where no peaks were observed (Fang et al., 2024), which was in the the 250-400 cm^-1^ region of the preprocessed spectra.

### NanoSIMS analysis

Two sample types were analyzed by NanoSIMS; *i) N. nitrosa* cells grown in 1.1, 6.9, or 89.2 at% ^13^C bicarbonate; and *(ii) N. inopinata* cells that had been equilibrated with the media (see above).

### Sample preparation for N. nitrosa cells

An aluminum coated glass slide, which is a sample carrier compatible with both Raman and NanoSIMS measurements (Caro et al., 2024), was cut to a size of 25.3 × 37 mm to fit into the NanoSIMS sample holder. Three separated grids were engraved onto this slide using a laser dissection microscope (Leica LMD7000) to ensure that the areas analyzed by Raman microspectroscopy could be localized via the video images of the NanoSIMS instrument. For each ^13^C label content of the incubation media (1.1, 6.9, and 89.2 at%), a mixed suspension of cells incubated for different time periods was prepared by mixing 10 µL of fixed cells (stored in 1:1 PBS:ethanol) from each time point. . For each background label (1.1, 6.9, and 89.2 at%), a mixed suspension of cells incubated for different time periods was prepared by mixing 10 µL of fixed cells (stored in 1:1 PBS:ethanol) from each time point. These mixtures were centrifuged for 10 min at 12100×g, the supernatant was discarded, and the cell pellets were re-suspended in 10 µL PBS. Then, 5 µL of each master-mix cell suspension was spotted onto a grid. The cells were air-dried and the whole slide was dipped into ice-cold milli-Q water to remove salt precipitates.

Grid areas for analysis were selected using the confocal Raman microspectroscope. Care was taken to select fields of view that were not too close to the raster engravings to ensure compatibility with NanoSIMS analysis. Since comparisons were done on a per-cell basis, all cells located in a selected area were first analyzed by Raman and subsequently by NanoSIMS.

### Sample preparation for N. inopinata cells

Fixed cells grown for four weeks in media containing 1.1, 9.2, 45.6 and 89.2 at% ^13^C bicarbonate were deposited onto a separate silicon wafer for each at%. The cells were air-dried and the wafer was dipped into ice-cold milli-Q water to remove salt precipitates. Grid areas for analysis were selected via the video images of the NanoSIMS instrument. Areas were selected based on cell density to keep the number of fields of view to be analyzed as low as possible.

### NanoSIMS analysis

NanoSIMS analysis was performed at the Large-Instrument Facility for Environmental and Isotope Mass Spectrometry of the University of Vienna utilizing a NanoSIMS NS50L instrument (Cameca, France) to determine the ^13^C isotope content of individual cells. The base pressure in the analysis chamber was in a range between 1.7-3.4 · 10^-10^ mbar. Areas selected for analysis on Al-coated glass slides were pre-sputtered utilizing a slightly defocused Cs^+^ ion beam with 16 keV impact energy and 200 pA beam current, until secondary ion signal intensities stabilized, which was achieved after ion irradiation to a fluence of 5.0·10^16^ ions·cm^-2^. Analysis areas on Si-wafers were pre-conditioned by rastering with a high-intensity, defocused Cs⁺ beam, following an extreme low ion impact energy (EXLIE) *in situ* thin Cs film deposition procedure. Samples were first bombarded at high impact energy (HE; 16 keV) using a 100 pA beam to a fluence of 5·10^14^ ions/cm^2^, followed by an EXLIE step at 50 eV impact energy with a 400 pA beam to a fluence of 5·10^16^ ions/cm^2^ and finally a second HE step to an additional fluence of 2.5·10^14^ ions/cm^2^. Subsequently, the Cs^+^ ion beam was focused to approx. 80 nm probe size at ∼2 pA beam current, 16 keV ion impact energy, and a dwell time of 2.0 ms·pixel^-1^ while detecting the secondary ions ^12^C_2_^-^, ^12^C^13^C^-^, ^12^C^14^N^-^, ^31^P^-^, and ^32^S^-^. The mass spectrometer was tuned for achieving a mass resolving power (MRP) of 7000-8000 (according to Cameca’s definition) for detection of C^-^ ions and 9000-10000 for detection of C_2_^-^ ions. To improve counting statistics, analysis areas were scanned multiple times and the resulting ion count images were aligned and accumulated. Planes collected after cells had been eroded away were rejected in analysis, as were some of the top planes from the equilibrated *N. inopinata* cell analyses that contained were covered by extracellular polymeric substances. In several fields of view from the sample of equilibrated *N. inopinata* cells, the secondary ions ^12^C^-^ and ^13^C^-^ were additionally detected in order to compare the ^13^C content based on atomic ions (^12^C^-^ and ^13^C^-^) with the ^13^C content based on molecular ions (^12^C_2_^-^, ^12^C^13^C). C_2_^-^ ions are often utilized in NanoSIMS analyses instead of C^-^ ions due to the higher secondary ion yield of the molecular ions relative to the atomic ions.

NanoSIMS data were processed using the MATLAB based software Look@NanoSIMS (Polerecky et al., 2012). Secondary ion signal intensities were corrected for detector dead time and quasi-simultaneous arrival (QSA) of secondary ions at the detector on a per-pixel basis with QSA sensitivity factors of 1.1, 1.06 and 1.05 for the C^-^, C_2_^-^ and CN^-^ ions, respectively (Legin et al., 2021). For all other ions, the sensitivity factor was set to 1.0. The individual images from the recorded multilayer stacks were drift corrected and the signal intensities were accumulated. Regions of interest (ROIs) corresponding to individual cells were drawn manually using the ^12^C^14^N^-^, ^31^P^-^ and ^32^S^-^ ion count images as indicators of biomass. For each ROI, the ROI-specific ^13^C isotope fraction, designated as f_cell_ [NanoSIMS], was calculated from the C_2_- signal intensities as follows:

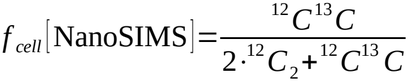

The analytical uncertainty of the f_cell_[NanoSIMS] values emerging from random error in single ion counting was estimated based on Poisson statistics and calculated from the signal intensities via:

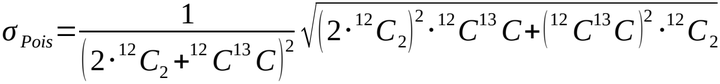

When the atomic carbon ions of a cell were also measured, the ROI-specific ^13^C isotope fraction was calculated from the C^-^ signal intensities as follows:

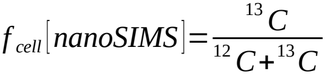

The corresponding Poisson error was calculated from the signal intensities via:

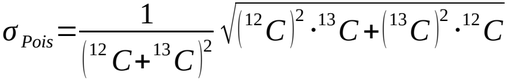

Cells were considered to be significantly enriched in ^13^C if *(i)* the respective f_cell_[NanoSIMS] value was higher than the mean f_cell_[NanoSIMS] value of the unlabeled control plus three times the standard deviation, and *(ii)* the counting error (3× σ_Pois_) was smaller than the deviation of the ROI value from the mean f_cell_[NanoSIMS] value of the unlabeled control.

Using f_cell_[NanoSIMS] measured for the single cells [x(t)], the mean f_cell_[NanoSIMS] measured in unlabeled cells (x_i_), and the ^13^C content of the carbon source (x_S,eff_), the excess ^13^C atom fraction (*x*_S_^E^(*t*)) was calculated as (Polerecky et al., 2021):

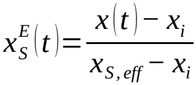

### Correlation analyses

To investigate whether f_cell_[phe] and f_cell_[heme *c*] were linearly correlated, we performed a linear total least squares analysis, taking into account that both the dependent and independent variables had measurement errors (Markovsky and Van Huffel, 2007). Since the analytical error in f_cell_[NanoSIMS] was low (Poisson error was around 0.2% for most cells and <1% for all cells), we assumed f_cell_[NanoSIMS] and in extension x_S_^E^ to be the “ground truth”. Therefore, the linear correlation between f_cell_[heme c] and x_S_^E^ was assessed using a standard linear regression analysis where f_cell_[NanoSIMS] was the independent and f_cell_[heme c] was the dependent variable. A standard linear regression analysis was performed to assess the linear correlation between f_cell_[NanoSIMS] and the ^13^C atom fraction of the equilibrated *N. inopinata* cells.

Equality of variances was tested using Levene’s test. A Shapiro-Wilks test was performed to check whether data were normally distributed. Since all data sets showed a non-normal distribution and unequal variances, a Spearman rank correlation coefficient (Spearman’s ρ) was calculated to determine the strength of the linear correlation between f_cell_[phe] and f_cell_[heme *c*], between f_cell_[heme *c*] and x_S_^E^, and between f_cell_[NanoSIMS] and the ^13^C atom fraction in the growth media of the equilibrated *N. inopinata* cells. All statistical analyses were performed using scipy.stats statistical functions in Python (Virtanen et al., 2020), combined with a custom-made Python function to perform the linear total least squares analysis.

### Quantification and statistical analysis of heme *c*-based apparent carbon assimilation rates

Since the intensity contribution of the red-shifted peak to the total ν_15_ intensity (f_cell_[heme *c*]) increases from 0 to 1, and f_cell_[heme *c*] showed a linear correlation with x_S_^E^, f_cell_[heme *c*] was considered to be comparable to x_S_^E^. The single-cell, heme *c*-based apparent rate of carbon assimilation (k_[heme c]_) was calculated as:

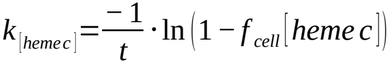

Using the calculated k_[heme c]_, the corresponding doubling time, τ, was calculated by the same equation as described for the cell counts.

Statistical analysis of *N. moscoviensis* cells grown on nitrite or formate focused on the following aspects: *(i)* the effect of the growth substrate on the single-cell k_[heme c]_; *(ii)* temporal changes in single-cell k_[heme c]_ within each treatment (i.e., nitrite or formate); and *(iii)* heterogeneity in anabolic activity among individual cells within each treatment at each time point. This was assessed by fitting the single cell k_[heme c]_ values with a generalized least squares (gls) linear model using the R package *nlme* (Pinheiro et al., 1999). The analysis considered treatment (nitrite or formate) and time (22 h, 46 h, 70 h, 118 h) as independent variables (fixed effects). This minimal model was then used to find the best variance structure and random structure (Zuur et al., 2009), and the outcome of the model was used to explain the variance in the data, to assess biologically relevant significant differences between the data, and to address changes in anabolic heterogeneity between treatments and time points. The step-by-step approach is provided in the Supplementary Methods (see also Supplementary Figures S11 to S16 and Supplementary Tables S3 to S9). Intra-population anabolic heterogeneity was also quantified using the heterogeneity coefficient (HC) (Calabrese et al., 2019) and the Gini coefficient (Arandia-Gorostidi et al., 2023; Gini, 1912) using custom-made Python scripts. Both coefficients take the skewness of the data into account.

## Results and Discussion

### Dominant Raman peaks from heme *c* in the analyzed chemolithoautotrophs

Since *c*-type cytochromes are part of the respiratory chain of many prokaryotes and constitute a large part of the protein pool in chemolithotrophic bacteria (Bertini et al., 2006; Pätzold et al., 2008), we analyzed the RR spectra of four physiologically different chemolithotrophs. These comprised three species of nitrifying bacteria -the canonical ammonia oxidizer *Nitrosomonas nitrosa,* the canonical nitrite oxidizer *Nitrospira moscoviensis*, and the complete ammonia oxidizer (comammox organism) *Nitrospira inopinata* -as well as *Desulfurivibrio alkaliphilus,* an anaerobic sulfide oxidizer that uses nitrate or iron(III) (Chen et al., 2025) as terminal electron acceptor. Raman spectra of isotopically unlabeled cells of these four species (Fig. 1, Fig. 2, Fig. S1) were dominated by four intense resonance Raman bands. The four main peaks were attributed to vibrations of the porphyrin ring of heme *c* and were located around the wavenumbers 750 cm^-1^ (pyrrole breathing mode, ν_15_), 1130 cm^-1^ [ν(C-N), ν_22_], 1310 cm^-1^ [δ(C-H), ν_21_], and 1585 cm^-1^ [ν(C-C), ν_19_] (Cui et al., 2018; Hu et al., 1993; Pätzold et al., 2008).

**Figure 1.**
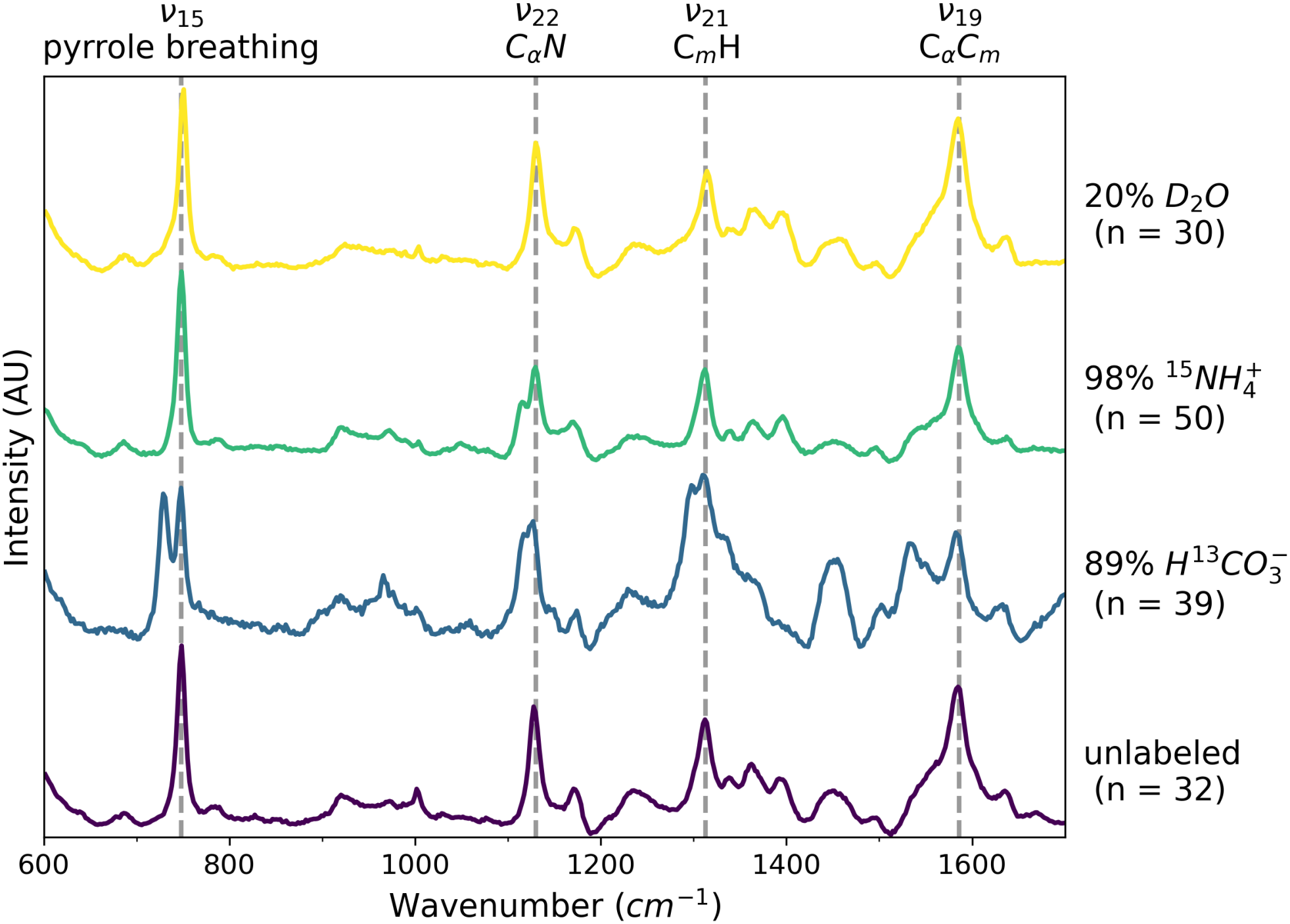
Averaged spectra showing the peak shifts observed in Raman spectra acquired from single cells of *N. inopinata* after labeling with the respective isotope for a period of 7 d (D_2_O), 5 d (^15^NH_4_^+^) or 6 d (H^13^CO_3_^-^, unlabeled). The gray dotted lines mark the positions of the four main heme *c* peaks in unlabeled cells. Numbers of analyzed cells (n) are indicated.

**Figure 2.**
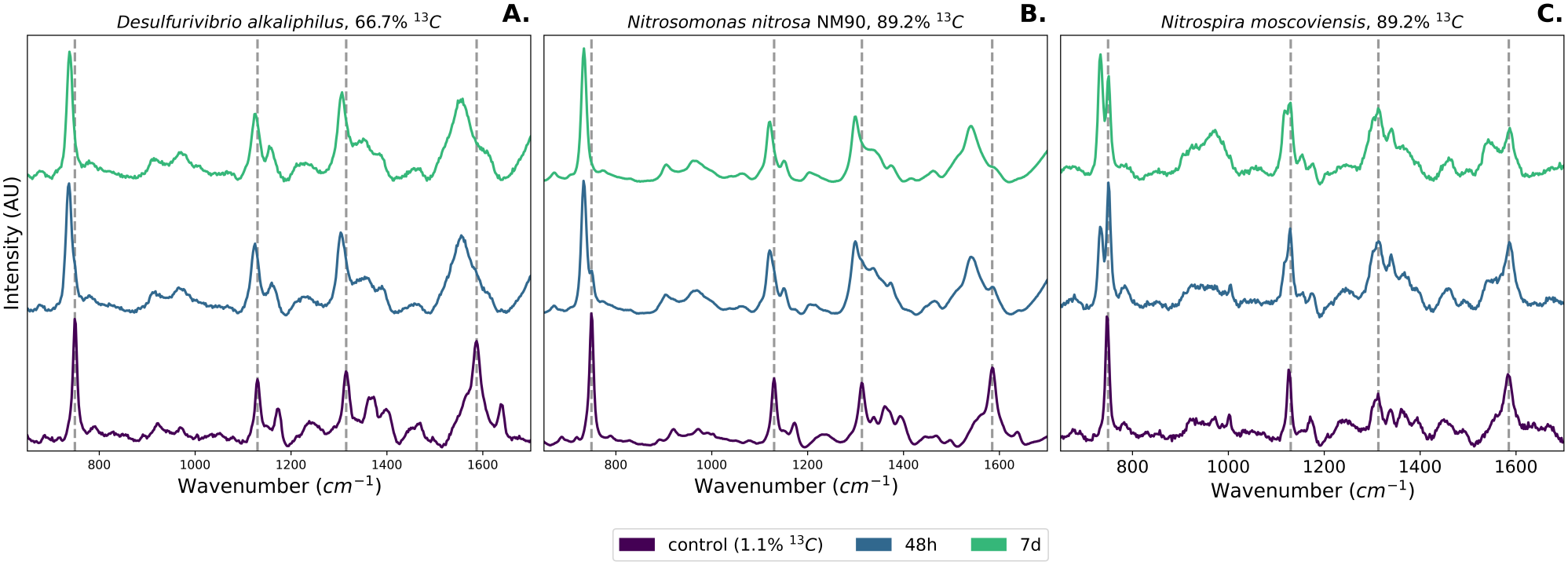
Averaged spectra (>35 cells per condition) from **A)** *D. alkaliphilus*, **B)** *N. nitrosa*, and **C)** *N. moscoviensis*. All species were incubated with ^13^C labeled bicarbonate and cells were measured after 48 h and 7 d of incubation. The ^13^C content of the medium was 66.7 at% for *D. alkaliphilus* and 89.2 at% for *N. nitrosa* and *N. moscoviensis*. For all three species, the averaged spectrum obtained from unlabeled cells is shown for comparison. The gray dotted lines mark the positions of the four main heme *c* peaks in unlabeled cells.

When irradiating single cells with a 532 nm light source, *b*- and *c*-type hemes show resonance Raman (RR) signal intensity enhancement (Adar et al., 1981). Other cytochromes (e.g., cyt. *a*, cyt. *d* and cyt. P_450_) are not resonance active upon excitation at 532 nm; cyt. *a* and *d* are selectively enhanced at 605 nm and 648 nm, respectively (Argade et al., 1986; Poole et al., 1982), whereas the cyt. P_450_ signal enhancement requires an excitation wavelength between 350 and 450 nm (Champion et al., 1978). For heme *c*, the intensity of the band around 750 cm^-1^ is enhanced by resonance above the intensity of all other bands, whereas for *b*-type hemes, the intensity of the band in the region around 1100 cm^-1^ is preferentially enhanced (Adar et al., 1981). In the region around 1300 cm^-1^, marker bands for each heme type have been identified. Hemes of type *b* exhibit marker bands around both 1298 and 1340 cm^-1^, whereas *c*-type hemes exhibit a marker band at 1314 cm^-1^ (Adar et al., 1981). Since the spectra of all investigated species showed a dominant peak around 750 cm^-1^ as well as a marker band around 1314 cm^-1^, without clear marker bands around 1298 cm^-1^ and 1340 cm^-1^ (Fig. 1, Fig. 2, Table 1), we conclude that the spectra were dominated by the RR activity of heme *c*. Besides the four dominant peaks in the fingerprint region, the usually featureless “silent” region between wavenumbers 1800 cm^-1^ and 2800 cm^-1^ showed several low-intensity peaks (Fig. S1), which have also been observed in other organisms containing *c*-type cytochromes (Pätzold et al., 2008, 2006).

**Table 1.** Original and shifted wavenumber positions (cm^-1^) of the pyrrole breathing (ν_15_), ν(C-N) (ν_22_), δ(C-H) (ν_21_), and ν(C-C) (ν_19_) heme *c*-related Raman peaks in *N. inopinata*, *N. nitrosa*, and *N. moscoviensis* after labeling with 89.2% ^13^C and in *D. alkaliphilus* after labeling with 66.7% ^13^C.

|  |  | pyrrole breathing (ν<sub>15</sub>) |  | ν(C-N) (ν<sub>22</sub>) |  | δ(C-H) (ν<sub>21</sub>) |  | ν(C-C) (ν<sub>19</sub>) |  |
|  | <sup>13</sup>C (at%) | original | shifted | original | shifted | original | shifted | original | shifted |
|---|---|---|---|---|---|---|---|---|---|
| *N. inopinata* | 89.2 | 748 | 727 | 1128 | 1114 | 1313 | 1295 | 1583 | 1531 |
| *N. nitrosa* | 89.2 | 749 | 730 | 1130 | 1118 | 1313 | 1300 | 1585 | 1540 |
| *N. moscoviensis* | 89.2 | 751 | 733 | 1130 | 1118 | 1312 | 1304 | 1587 | 1542 |
| *D. alkaliphilus* | 66.7 | 749 | 739 | 1130 | 1126 | 1315 | 1307 | 1587 | 1558 |

### Red-shift of dominant heme *c*-associated Raman peaks after ^13^C labeling

The four main peaks assigned to heme *c* are associated with vibrational modes comprising bonds between C-N, C-H, and C-C atoms (Hu et al., 1993; Pätzold et al., 2008). Therefore, red-shifts are expected when the hemes are labeled with ^2^H, ^15^N and/or ^13^C. After labeling *N. inopinata* cells by incubation in 20 vol% D_2_O, no shift was observed for the ν_21_ peak at 1310 cm^-1^ representing C-H bending vibrations in the porphyrin moiety (Fig. 1), even though a signature C-D peak was detected in the silent region (Fig. S2). The lack of an observable red-shift may be due to an insufficient ^2^H content of the medium leading to biomass labeling below the detection limit for this peak shift, or due to insufficient spectral resolution. A higher ^2^H content in the medium might have yielded a detectable peak shift, as observed for carotenoids in phototrophs (Weng et al., 2023), but heavy water can inhibit metabolic activity and can be toxic at high concentrations, especially for autotrophic organisms that obtain all of their hydrogen atoms from water (Berry et al., 2015; Kopf et al., 2015; Lester et al., 1960). At concentrations above 20%, heavy water affects the solvent properties of water and can functionally disturb biological macromolecules by substituting for ^1^H in essential functional groups (Kopf et al., 2015). Therefore, D_2_O labeling percentages above 20% were not applied in this study.

Labeling of *N. inopinata* cells with ^15^N by incubation in medium containing ^15^N-labeled ammonium resulted in a peak shift of the ν_22_ band (C-N stretch) from 1128 cm^-1^ to 1115 cm^-1^ (Fig. 1). Labeling of diazotrophs with ^15^N-labeled N_2_ gas caused a similar shift, where the ν_22_ peak shifted from wavenumber 1129 cm^-1^ to 1114 cm^-1^ (Cui et al., 2018). Consistently, pure cytochrome *c* whose hemes had been isotopically labeled with ^15^N displayed a v_22_ peak shift from wavenumber 1130 cm^-1^ to 1117 cm^-1^ (Hu et al., 1993). The observed co-occurrence of two peaks at 1128 and 1115 cm^−1^ (Fig. 1) indicates that the *N. inopinata* cells contained newly synthesized ^15^N-labeled heme *c*, as well as unlabeled legacy heme *c*. Thus, the cells were not in isotopic equilibrium with the medium after incubation. Although each heme contains four nitrogen-containing pyrrole moieties, no shift was observed for the ν_15_ peak at 750 cm^-1^. That peak shift was also not detected in diazotrophs labeled with ^15^N_2_ (Cui et al., 2018), but a peak shift from 750 cm^-1^ to 746 cm^-1^ was observed for pure cytochrome *c* with ^15^N-labeled hemes (Hu et al., 1993). Apparently, the increase in mass of heme *c* after incorporation of ^15^N from isotopically labeled ammonium (98 at% ^15^N) for the incubation period of 5 days was insufficient to cause a visible red-shift of the ν_15_ peak at 750 cm^-1^ in *N. inopinata*.

Pronounced peak shifts were observed after labeling of all tested nitrifiers with ^13^C-bicarbonate (Fig. 1, Fig. 2, Table 1). The co-occurrence of shifted and unshifted peaks in the spectra (Fig. 1, Fig. 2) suggested that only the newly synthesized fraction of heme *c* contained the ^13^C tracer. Similar ^13^C induced shifts were observed in the heme *c* peaks in different sulfur-oxidizing chemoautotrophs after labeling with 99 at% ^13^C-bicarbonate (Yue et al., 2026). The slightly less pronounced red-shift of peaks in the *D. alkaliphilus* spectra (Fig. 2) were likely caused by the lower ^13^C content of the medium (66 at% ^13^C for *D. alkaliphilus* vs. 89.2 at% ^13^C for the nitrifiers).

We detected the red-shift in all heme *c*-related Raman peaks in all tested organisms after incubation with ^13^C bicarbonate. Thus, analyses of these peaks can reveal whether a cell containing *c*-type cytochromes has assimilated ^13^C as long as new heme *c* is synthesized. This can be useful to identify the active autotrophs under certain environmental conditions and substrate regimes, and it can be combined with Raman activated cell sorting (RACS) for targeted downstream analyses or cultivation of specific autotrophs. For instance, labeling with ^13^C-bicarbonate in the presence of nitrite as the sole energy source, followed by automated Raman analysis of the red-shifted heme *c* peaks, could be applied to sort nitrite-oxidizing bacterial cells for subsequent genomic analysis or cultivation, similar to the already demonstrated RACS of *c*-type cytochromes containing cells without SIP (Lee et al., 2021). Similar workflows have recently been successful in detecting and isolating chemoautotrophic sulfur-oxidizing bacteria from coastal sediments (Yue et al., 2026).

Raman microspectroscopy has also been used to quantitatively assess the incorporation of stable isotope tracers at the single-cell level. Quantitative analyses require precise information on the relative contributions of the different isotopologues (Berry et al., 2015; Lee et al., 2021; Li et al., 2012; Weber et al., 2021; Weng et al., 2023) and a curve-fitting routine that allows for the precise deconvolution of (partially overlapping) peaks. Peak deconvolution can be hampered by the presence of interfering vibrational modes from other moieties or by red-shifts to wavenumbers that are already occupied by peaks representing other macromolecules or chemical moieties (Weber et al., 2021). A potential additional hindrance for heme *c* peak deconvolution would be a different vibrational response of reduced and oxidized cytochromes, with changes in both peak intensities and peak positions (Bjerg et al., 2018; Spiro and Strekas, 1974; Virdis et al., 2012). A decrease in peak intensity would not cause problems if the respective peak is still visible and the signal-to-noise ratio is adequate, but a peak shift not related to the incorporation of the heavier isotope would interfere with spectral deconvolution. In the case of heme *c*, the position of all four main peaks is not dependent on the redox state of the heme , although peak intensity decreases once heme *c* is oxidized (Bjerg et al., 2018; Spiro and Strekas, 1974; Virdis et al., 2012). Overall, we found that the ν_22_, ν_21_, and ν_19_ peaks showed too many interfering peaks to allow for precise deconvolution and could therefore not be used for quantitative analysis. The ν_15_ peak around 750 cm^-1^ did not overlap with other vibrational modes, did not shift to a wavenumber that was already occupied by other peaks, and the peak position did not change as a function of the redox state of the cytochrome (Bjerg et al., 2018; Spiro and Strekas, 1974; Virdis et al., 2012). Therefore, this peak can potentially be used for quantitative analysis of ^13^C incorporation by cells rich in heme *c*.

### Dependence of the v_15_ peak red-shift on the ^13^C-content of the medium

To evaluate the red-shift of the ν_15_ peak as a quantitative marker of ^13^C incorporation and to assess its sensitivity to different levels of ^13^C labeling, *N. inopinata* cells were grown to isotopic equilibrium with media containing different ^13^C-bicarbonate concentrations. Extensive isotopic equilibration of the cells with the medium was supported by NanoSIMS analysis (Fig. S3, Table S1), and no difference was observed when calculating the ^13^C isotope fraction either from atomic or molecular secondary ions (Fig. S4). In averaged Raman spectra from multiple cells, all main heme *c* Raman peaks showed a gradual red-shift with increasing ^13^C labeling (Fig. 3A). A gradual red-shift with an increasing ^13^C content of the medium had already been observed for the peak related to thymine in eukaryotic cells (Li et al., 2013), and for the ν_1_ C=C and ν_2_ C-C stretching modes and the ν_3_ deformation mode of methyl groups in bacterial cells rich in carotenoids (Li et al., 2012; Taylor et al., 2017b; Weng et al., 2023). In our analyses, the red-shift of the ν_15_ peak became visible after labeling with at least 6.9 at% ^13^C (Fig. 3B). A principal component analysis followed by a discriminant function analysis (PC-DFA) of all measured spectra from individual cells over the wavenumber range from 680 cm^-1^ to 800 cm^-1^ confirmed that labeled cells could be distinguished from unlabeled cells once the ^13^C content of the medium in which the biomass was grown exceeded 6.9 at%, whereas there was still overlap between unlabeled cells and cells grown in media with 2.8 and 4.6 at% ^13^C (Fig. S5). This limit of detection is comparable to the value reported for the red-shift of the ν_22_ peak after incubating diazotrophs with ^15^N labeled N_2_ and for the red shift of the phenylalanine peak after labeling *E. coli* with ^13^C-glucose, which were both ∼10 at% of the respective isotope tracer (Cui et al., 2018; Weber et al., 2021).

**Figure 3.**
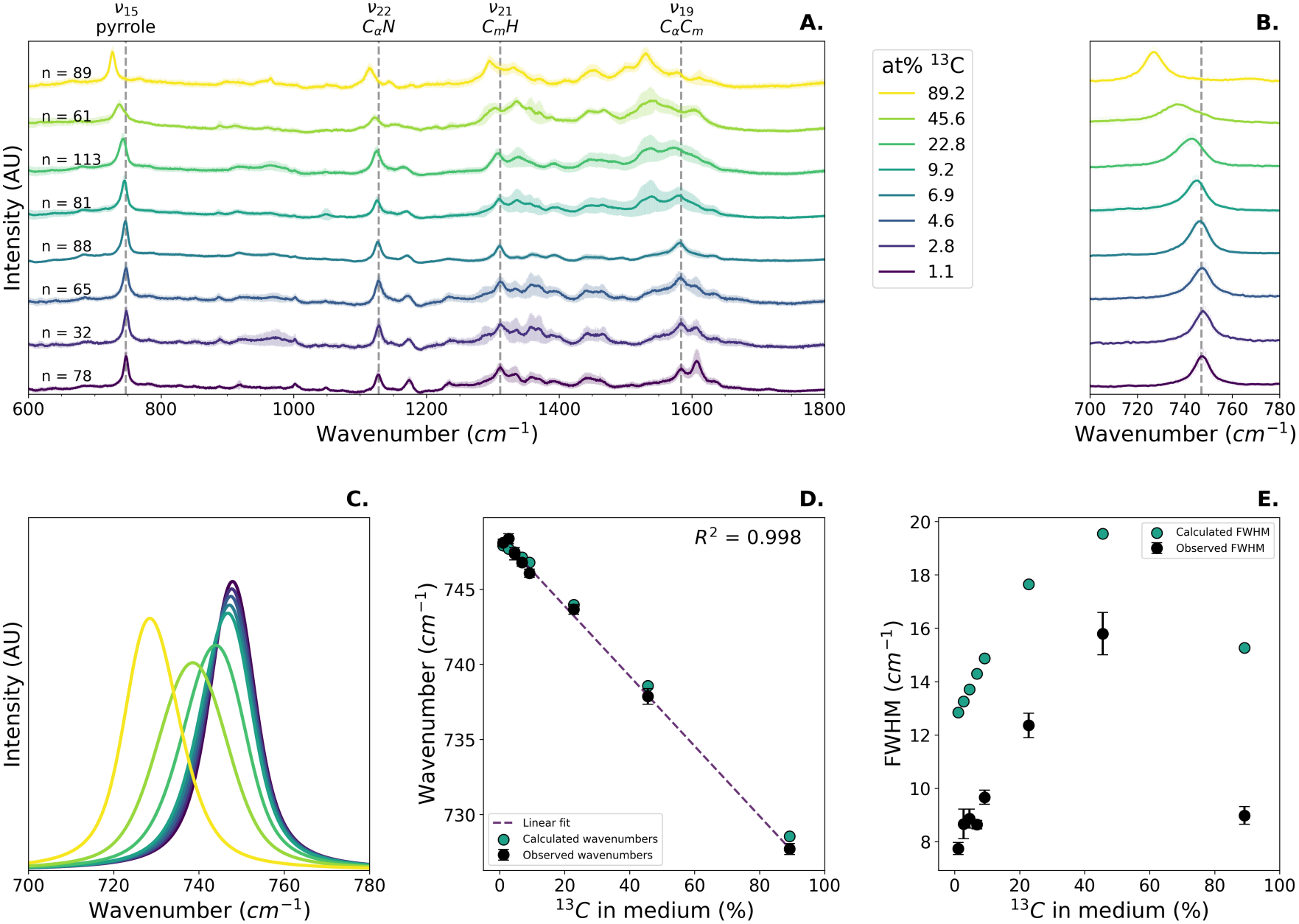
Heme *c* peak shifts as a function of the ^13^C content of the incubation medium. *N. inopinata* cells were allowed to achieve isotopic equilibrium with the medium. **A)** Averaged Raman spectra (± 1 SD, shaded areas) from ≥32 cells per f_medium_ (1.1, 2.8, 4.6, 6.9, 9.2, 22.8, 45.6, 89.2 at%). Grey dashed lines mark the positions of the four main heme *c* peaks in spectra from unlabeled cells. The numbers (n) of cells measured to obtain the averaged spectra is indicated. **B)** Enlarged view of the spectral region of the ν_15_ heme *c*-associated peak, showing that the peak shift became visible when f_medium_ ≥ 6.9 at %. Colors as in panel A. **C)** Simulated Raman spectra using a Voigt function of the ν_15_ peak (see Materials and Methods). The simulated spectra show a gradual red-shift with increasing ^13^C content, which resembles the observed red-shift (panel B). Colors as in panel A. **D)** The Raman red-shift of the ν_15_ peak as a function of the ^13^C-bicarbonate content in the incubation medium. Black circles show mean wavenumber positions of the shifted ν_15_ peak (±99% CI) observed for cells analyzed in panel A. The purple dashed line shows the linear fit (R^2^ = 0.998). Green circles show simulated wavenumber positions of the shifted ν_15_ peak. **E)** The full width at half maximum (FWHM) of the original and red-f_cell_[NanoSIMS]shifted ν**_15_** peak as a function of the ^13^C-bicarbonate content in the medium. Black circles show the averaged FWHM (±99% CI) measured in the same cells as those in panel A. Green circles show simulated FWHM values.

Notably, the ν_15_ peak red-shift observed for isotopically equilibrated cells correlated linearly with the ^13^C content of the bicarbonate in the incubation media (R^2^= 0.998, Fig. 3D). The heme isotope content was also reflected by the full width at half maximum (FWHM) of the ν_15_ peak. Among the tested ^13^C concentrations, the FWHM had a maximum at 45.6 at% ^13^C (Fig. 3E). As described for the thymine peak (Li et al., 2013), the ν_15_ Raman band could be conceived as a superposition of the Raman peaks of all possible isotopomers obtained from ^12^C/^13^C substitution within heme *c*. In each *c*-type heme, the C atoms ultimately originated from the added ^12^C- and ^13^C-bicarbonate, which means that all isotopomers were possible. Since heme *c* carries 34 C atoms and the ν_15_ breathing mode is not totally symmetric (Hu et al., 1993), this theoretically gave rise to 2^34^ isotopomers, each with its characteristic wavenumber and intensity. The intensity profile of the ν_15_ band then depended on the probability that a specific isotopomer was formed, and this probability depended on the ^13^C content of the medium. Thus, both the gradual shift towards lower wavenumbers and the change of the FWHM at increasing isotope content can be explained by the presence and overlap of signals associated with the pyrrole breathing mode of the different mass isotopomers. Since it is reasonable to assume that conventional Raman spectroscopy cannot resolve all 2^34^ isotopomers, we applied a simplified model for simulating spectra (see Materials and Methods). The modeled spectra in the v_15_ peak region appeared similar to the observed ν_15_ Raman peaks (Fig. 3B, C), the corresponding simulated peak maxima exhibited a red-shift matching the observed red shift at the investigated ^13^C concents (Fig. 3D), and similar patterns were obtained for the calculated and measured FWHM, although the modeled widths were higher (Fig. 3E).

### Heme *c*-associated ν_15_ Raman peaks are a proxy for single-cell metabolic activity

A complete shift of the ν_15_ peak towards lower wavenumbers will only be observed for cells incubated long enough in the presence of ^13^C-bicarbonate to allow for isotopic equilibration of the biomass with the medium (Fig. 3). When unlabeled cells are incubated with ^13^C-labeled bicarbonate, the ν_15_ signal will be separated into a ’legacy’ heme *c* peak and a second, red-shifted peak that reflects heme *c* synthesized during incubation. Accordingly, both peaks were detectable in cells that were not in isotopic equilibrium with the media (Fig. 1, Fig. 2, Fig. S6A). If new heme *c* is mainly synthesized from freshly fixed carbon (and not by recycling intracellular C compounds), the wavenumber position of the red-shifted peak will depend on the ^13^C content of the medium, similar to isotopically equilibrated cells (Fig 3A-C). The relative intensities of the red-shifted peak and the unshifted peak will change as a function of incubation time and of the heme *c* biosynthesis rate, which depends on the metabolic activity of the cell. Thus, the ν_15_ peak intensity pattern could potentially be used as a quantitative biomarker for the single-cell metabolic activity of chemolithoautotrophic microorganisms rich in heme *c*.

We tested this approach by comparing the cellular ^13^C content of *N. nitrosa* inferred heme *c* ν_15_ peak analysis (f_cell_[heme *c*]) with the cellular ^13^C content as (a) inferred from phenylalanine Raman peak analysis (f_cell_[phe], Fig. S6) and (b) determined by NanoSIMS analysis (source-normalized excess ^13^C atom fraction, *x*_S_^E^), both of which are established methods to determine single-cell activity (Alcolombri et al., 2022; Huang et al., 2004; Li et al., 2012; Wagner, 2009; Weber et al., 2021). While all three methods address ^13^C incorporation by individual cells, differences emerge from the biomolecules analyzed: f_cell_[heme *c*] considers the heme *c* pool in all *c*-type cytochromes; f_cell_[phe] is a measure of protein biosynthesis; whereas *x*_S_^E^ refers to the total cellular carbon pool including proteins, lipids, nucleic acids, and all other C compounds not lost from the cells during cell fixation and sample processing (Meyer et al., 2021; Musat et al., 2014). Thus, the inferred *x*_S_^E^ values result from the sum of of all metabolic activity, including C fixation, biomolecule synthesis and degradation, excretion or secretion of C compounds from cells, and the recycling of intracellular building blocks into newly synthesized biomolecules.

The values obtained for f_cell_[heme *c*] showed a robust and significant linear correlation with both f_cell_[phe] (Fig. 4A, Spearman ρ = 0.95, p < 0.0001) and with the source normalized excess ^13^C atom fraction (*x*_S_^E^) as measured by NanoSIMS (Fig. 4B, Spearman ρ = 0.92, p < 0.0001).

**Figure 4:**
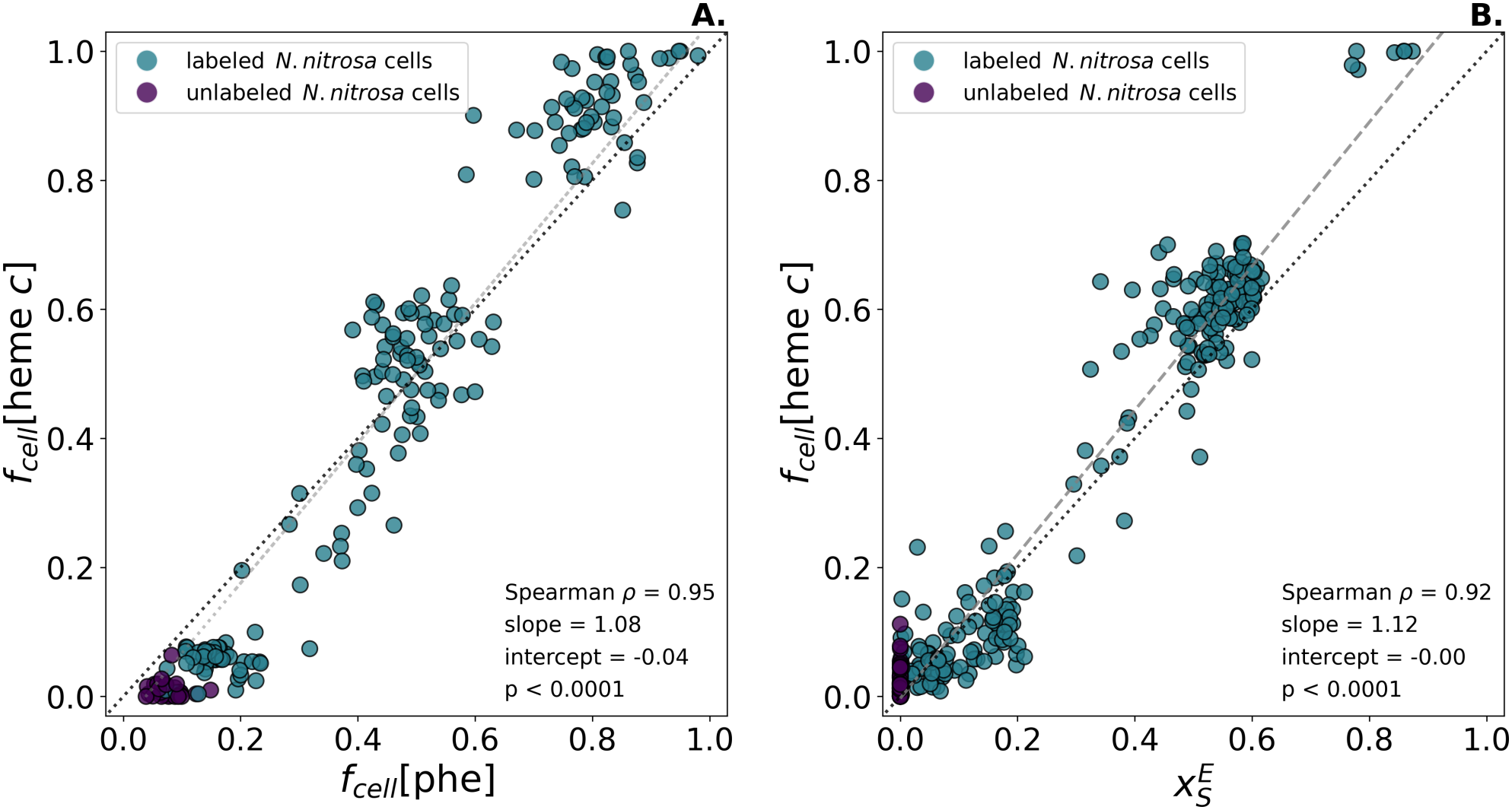
A) Correlation between f_cell_ of *N. nitrosa* cells, as inferred from the relative intensities of the ν_15_ heme *c*-associated Raman peaks, with f_cell_ inferred from the relative intensities of the phenylalanine Raman peaks. The black dotted line indicates the 1:1 line, while the grey dashed line shows the linear fit based on the data (Spearman ρ = 0.95, slope = 1.08, p < 0.0001). Each data point represents a single cell. **B)** Correlation of f_cell_ of *N. nitrosa* cells inferred from the relative intensities of the ν_15_ heme *c* Raman peaks with the excess ^13^C isotope fraction inferred from NanoSIMS analysis based on the detection of C_2_^-^ secondary ions. The black dotted line represents the 1:1 line, while the grey dashed line shows the linear fit based on the data (Spearman ρ = 0.92, slope = 1.12, p < 0.0001). Each data point represents a single cell.

### Comparison of heme *c* -based and phenylalanine-based Raman analyses

The slope of the total least squares linear regression line between f_cell_[heme *c*] and f_cell_[phe] was 1.08 and thus very close to the ideal slope of 1.0 (Fig. 4A), and heme *c-*based f_cell_ estimates were statistically indistinguishable from phenylalanine-based f_cell_ estimates (Wilcoxon test, statistic = 8765, p = 0.317). The observed slope can be explained by the differences in the signal-to-noise ratio (SNR), defined as the ratio between the detected signal intensity and the random measurement error (signal intensity fluctuation) at the baseline (Fang et al., 2024). Long acquisition times were used to increase the SNR for the phenylalanine peaks, but at low isotope fractions, peak deconvolution for the shifted peak at 967 cm^-1^ was hampered, which resulted in an overestimation of f_cell_[phe]. The same was observed for high isotope fractions, where peak deconvolution for the unshifted peak at 1003 cm^-1^ was more difficult, which underestimated the value of f_cell_[phe]. Peak deconvolution of small peaks was also difficult for heme *c* but due to the higher intensity of the peaks resulting from the resonance Raman effect, this issue was less pronounced. On average, the SNR was lower in the phenylalanine peaks when compared to heme *c* peaks (µ_snr_[phe] = 21.8 ± 6.5, µ_snr_[heme *c*] = 38.1 ± 9.0). This means that acquisition and analysis of heme c spectra is superior to phenylalanine spectra with respect to the achievable limit of detection for low ^13^C enrichment levels.

### Comparison of heme *c*-based Raman and NanoSIMS analyses

NanoSIMS is a frequently utilized method for determining single-cell isotope compositions (Wagner, 2009), and NanoSIMS-derived f_cell_ values have been associated with single-cell metabolic activity and can be converted to single-cell carbon assimilation rates (Polerecky et al., 2012; Stryhanyuk et al., 2018). Because the ^13^C isotope fraction of the medium sets the position of the red-shifted peak, f_cell_[heme *c*] is inherently normalized to the ^13^C at% of the medium and therefore ranges from 0 to 1. To allow direct comparison with NanoSIMS measurements, f_cell_[heme *c*] was compared with the source-normalized excess ^13^C isotope fraction (x_S_^E^), which is also normalized to ^13^C isotope fraction of the medium value and likewise varies between 0 and 1. The observed linear correlation between f_cell_[heme c] and *x*_S_^E^ (Fig. 4B) indicates that both measures reflected cellular ^13^C incorporation. Still, the values obtained by the two methods differed significantly (Wilcoxon test, statistic = 12499, p < 0.0001) and the slope of the regression line was 1.12, which deviated from the expected slope of 1.0. Thus, f_cell_[heme *c*] was overall higher than *x*_S_^E^. We propose two mechanisms that may contribute to this discrepancy. First, formaldehyde fixation, which is commonly used to preserve microbial cells and was also applied in our study, has been reported to reduce cellular ^13^C enrichment by 3 to 15% relative to unfixed, air-dried cells (Meyer et al., 2021; Musat et al., 2014). Accordingly, a reduction in ^13^C enrichment by 0.9 to 4.7% was observed in *N. inopinata* (Fig. S3, Table S1). Incorporation of unlabeled carbon from the fixative could therefore decrease *x*_S_^E^ without affecting f_cell_[heme *c*]. Second, the difference between f_cell_[heme *c*] and *x*_S_^E^ may partly reflect differences in carbon turnover and recycling between cellular proteins and other biomass components. The statistically indistinguishable estimates obtained from heme *c* and phenylalanine (Figure 4A) suggest that f_cell_[heme *c*] may reflect labeling dynamics representative of cellular proteins more broadly. Proteins undergo continuous turnover and renewal, although amino acids released by proteolysis can be recycled (Reddien, 2024). In contrast, total cellular carbon also includes structural components such as cell wall material, which can undergo extensive recycling (Reddien, 2024). Retention or recycling of previously synthesized, less ^13^C-enriched cellular material could therefore reduce the overall ^13^C atom fraction, resulting in lower *x*_S_^E^ values relative to f_cell_[heme *c*]. While all proposed explanations appear plausible, their individual contributions to the detected differences can currently not be resolved.

Overall, the observed good correlation of the heme *c*-based analyses with f_cell_[phe] (Fig. 4A) and with *x_S_*^E^ (Fig. 4B), allowed us to conclude that f_cell_[heme *c*] is a quantitative proxy for carbon incorporation and a valid quantitative biomarker of single-cell metabolic activity.

### Heme *c*-based Raman analysis at lower ^13^C background labeling

The quantitative comparisons reported above used *N. nitrosa* cells incubated for different periods in medium containing 89.2 at% ^13^C (Fig. 4). However, achieving such high levels of background ^13^C enrichment in environmental samples may be impractical or cause undesirable changes in sample chemistry. For example, in samples with naturally high concentrations of ^12^C-DIC, substantial additions of ^13^C-bicarbonate would be required, potentially altering the total DIC concentration, alkalinity, and ionic strength. Alternatively, one could remove the natural DIC and then replace it with ^13^C-DIC, which would require flushing with CO_2_-free air, boiling, or pH manipulation (Taylor et al., 2017b). To test whether f_cell_[heme *c*] could also serve as a quantitative marker of metabolic activity at substantially lower ^13^C enrichment, we compared it with *x_S_*^E^ in *N. nitrosa* cells grown in medium containing only 6.9 at% ^13^C. This enrichment level corresponded to the detection limit previously determined for f_cell_[heme *c*] in isotopically equilibrated *N. inopinata* cells (Fig. 3B, Fig. S5). We could not include f_cell_[phe] in this comparison, because the red-shifted Raman peak at 967 cm^-1^ is detectable only when all six carbon atoms of the phenylalanine aromatic ring are ^13^C-labeled (Li et al., 2013), which requires a substantially higher degree of labeling.

Regression analysis revealed a weak correlation of f_cell_[heme *c*] with *x_S_*^E^ (Fig. S7A, Spearman ρ = 0.29). This result contrasts the observed good correlation of f _cell[_heme *c*] with *x_S_*^E^ obtained at higher labeling intensities (Fig. 4B). We attribute this difference to an insufficient sensitivity of the heme *c* Raman peak deconvolution. Due to the small red shift (2 cm^-1^) of the ν_15_ peak at the low degree of ^13^C-labeling, the relative contributions of the pyrrole isotopologues could not be accurately quantified. A principal component analysis of the peak intensities over the spectral range from 680 to 800 cm^-1^ showed that Raman analysis could not reliably distinguish even the most strongly labeled (*x_S_*^E^ > 0.6) from unlabeled cells (Fig. S7B). Thus, using f_cell_[heme *c*] as a quantitative biomarker of single-cell activity requires a sufficiently strong background ^13^C-enrichment.

Theoretically, the spectral resolution used in our set-up would be sufficiently high to perform peak deconvolution on two peaks whose positions differ by 2 cm^-1^. However, distinguishing two peaks not only depends on their positions, but also on their peak shapes (i.e., intensity and FWHM). Peak shapes in recorded spectra result from the combination of the intrinsic peak shape and the instrument resolution -if the instrumental resolution exceeds the intrinsic FWHM, the observed peak will be broadened. Overall, a common practice for accurate peak deconvolution is to have a difference in peak positions of ≥ 1 FWHM, where the relative peak intensities are between 0.25 and 1.00 (Robertson, 2013; Taylor et al., 2017b; Tuschel, 2021). Since the FWHM of the ν_15_ peak also depends on the degree of ^13^C labeling in the media with a maximum at 50 at% ^13^C (Fig. 3E), peak deconvolution becomes more challenging with labeling intensity around 50 at% ^13^C. We therefore recommend to use the highest possible ^13^C at%, given that peak shapes are comparable to the peak shape of unlabeled heme *c*, and peak positions are separated by ≥ 1 FWHM.

### Conversion of heme *c* Raman peak intensity ratios to heme *c*-based apparent carbon assimilation rates

The observed good correlations between f_cell_[heme *c*] and f_cell_[phe] as well as *x*_S_^E^ suggest that f_cell_[heme *c*] can be converted to a heme *c*-based apparent C assimilation rate (k_[heme_ *_c_*_]_), similar to the calculation of substrate assimilation rates from SIP-NanoSIMS data (Polerecky et al., 2021; Stryhanyuk et al., 2018). The underlying assumptions (Polerecky et al., 2021) are also similar: (*i)* catabolism or turnover of cell material does not occur, even though the half-live of a *c*-type cytochrome (or its heme *c*) may be shorter that the duration of the labeling period (Reddien, 2024); *(ii)* the activity of the cell is constant during the labeling period; *(iii)* the concentration of heme *c* in the cell is constant; *(iv)* when a cell reaches a critical value [heme *c*]_max_, it divides into two identical cells; and (*v)* the isotopic composition of the substrate is constant during the incubation. Since it is unlikely that all these conditions are met in biological reality, the calculated k_[heme_ *_c_*_]_ must be considered as an estimate rather than a precise measurement of the single-cell C assimilation rate, and therefore, we refer to k_[heme_ *_c_*_]_ as an apparent C assimilation rate. Note that intensity ratios between the red-shifted and the original ν_15_ peak can only be converted to k_[heme_ *_c_*_]_ if the peak shapes (i.e., FWHM) are comparable. If that is not the case, peak intensity ratios are good for relative comparisons between cells, whereas a conversion to k_[heme_ *_c_*_]_ would then require peak area integration.

### Single-cell, heme *c*-based apparent carbon assimilation rates of *Nitrospira moscoviensis*

To demonstrate the applicability of Raman-based ^13^C detection in heme *c* to quantify single-cell activity, we investigated the response of *N. moscoviensis* to a substrate switch in terms of carbon assimilation. *N. moscoviensis* has a pronounced physiological flexibility and can switch from a chemolithoautotrophic lifestyle using nitrite as an energy source to a chemoorganoautotrophic lifestyle where it conserves energy by oxidizing formate to CO_2_ and still fixes CO_2_ (including that generated from formate) to satisfy its carbon demand (Koch et al., 2015). Here, *N. moscoviensis* was pre-grown in mineral nitrite medium. Single-cell k_[heme_ *_c_*_]_ and growth were followed with and without a substrate switch to formate, and we analyzed whether the whole *N. moscoviensis* population adapted to formate utilization or only a small sub-population responded to the new substrate and continued to assimilate carbon.

Consistent with previous results (Koch et al., 2015), *N. moscoviensis* cells that did not experience a substrate switch continued to consume nitrite and to grow after re-incubation in fresh nitrite medium (Fig. 5A-D). This was also evident at the single-cell level, where f_cell_[heme *c*] increased with time and a large fraction of cells showed a complete red-shift of the v_15_ peak (i.e., f_cell_[heme *c*] ≈ 1) after 118 hours of incubation (Fig. 5C). Almost all cells showed carbon assimilation activity, with median k_[heme_ *_c_*_]_ values across the different incubation periods ranging between 0.018 h^-1^ and 0.021 h^-1^ (Fig. 5D). This corresponds to heme *c*-based doubling times between 33 h and 38.5 h. No significant increase in k_[heme_ *_c_*_]_ was observed between time points 22 h and 46 h (p = 0.204) or between 46 h and 70 h (p = 0.070), but there was a slight, significant increase in k_[heme_ *_c_*_]_ between 22 h and 70 h (p = 0.0017, modeled mean 0.01892±0.00040 h^-1^ at 22 h vs. 0.02164±0.00061 h^-1^ at 70 h). Maximum specific growth rates calculated using cell counts in the exponential phase (22 to 118 h, Fig. 5B) were only about half as high as k_[heme_ *_c_*_]_ and varied between 0.0097 h^-1^ and 0.0124 h^-1^, corresponding to doubling times between 56 and 72 h (also see discussion below).

**Fig. 5.**
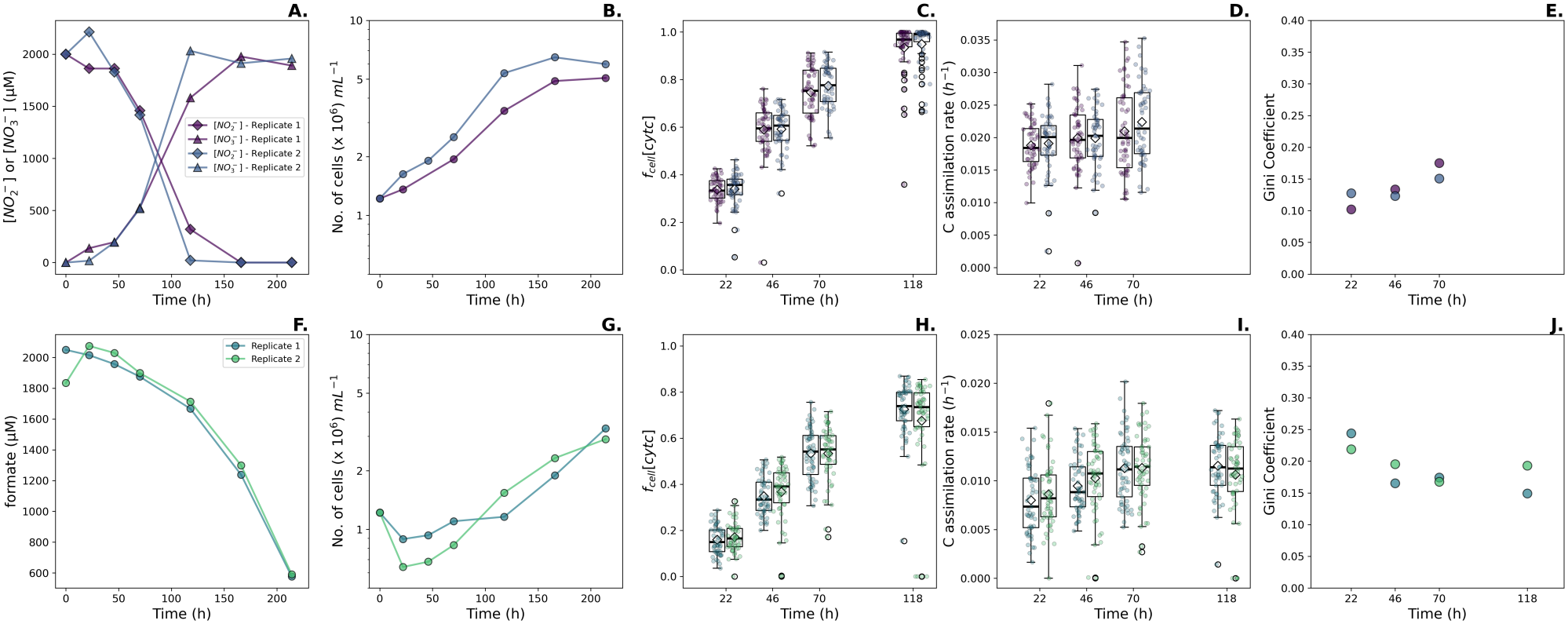
Response of *N. moscoviensis* to either nitrite or formate as the sole energy source. Substrate consumption of **A)** nitrite and **F)** formate. Consumption of nitrite led to the near-stoichiometric formation of nitrate. Cell density of *N. moscoviensis* grown on **B)** nitrite and **G)** formate. Box plots showing the intensity ratio of the heme *c*-associated ν_15_ Raman peak in single cells grown on **C)** nitrite or **H)** formate. Box plots showing k_[heme_ *_c_*_]_ of single cells grown on **D)** nitrite or **I)** formate. Note the difference in the y-axis between panels D and I. For all box plots, each data point shows the peak intensity ratio or k_[heme_ *_c_*_]_ of a single cell. White diamonds and black horizontal lines show the mean and median values, respectively. The dynamics of anabolic heterogeneity as defined by the Gini coefficient as a function of time for cells grown on **E)** nitrite or **J)** formate. The results from two biological replicates are shown for both incubation experiments and all analyses.

The *N. moscoviensis* cultures that were subjected to the substrate switch from nitrite to formate consumed formate (Fig. 5F) and also grew (Fig 5G-I), albeit slower than when using nitrite. These results are also consistent with previous data (Koch et al., 2015), suggesting that *N. moscoviensis* grew more efficiently using nitrite than formate under the applied incubation conditions. After 22 h of incubation, almost all measured cells showed red-shifted ν_15_ heme *c* peaks (Fig. 5H), with median k_[heme_ *_c_*_]_ values between 0.0073 and 0.0082 h^-1^, corresponding to doubling times ranging from 85 to 95 h (Fig. 5I). Median k_[heme_ *_c_*_]_ values increased to 0.0088 to 0.0108 h^-1^ (corresponding to a doubling time of 64 to 79 h) after 46 hours, which further increased to 0.012 to 0.015 h^-1^ (doubling time: 46 to 58 h) after 70 hours of incubation. At 118 h, k_[heme_ *_c_*_]_ seemed to be stabilized, with a similar median k_[heme_ *_c_*_]_ between 0.0112 and 0.0114 h^-1^ (doubling time: 50 to 58 h, Fig. 5I). This gradual increase followed by stabilization of k_[heme_ *_c_*_]_ was corroborated by the statistical analysis (see Supplementary Information), which showed a significant increase in the modeled k_[heme_ *_c_*_]_ values between 22 h and 46 h (p = 0.004), between 46 h and 70 h (p = 0.008), but not between 70 h and 118 h (p = 0.629). We interpret the increase of k_[heme_ *_c_*_]_ during the first 70 h as an ongoing adaptation to formate utilization. However, at all analyzed time points, k_[heme_ *_c_*_]_ was significantly lower compared to cells grown on nitrite as the substrate (estimated k_[heme_ *_c_*_]_ difference: ∼0.01 h^-1^, p < 0.00001 for all comparisons, see Supplementary Information).

Cell counts revealed a decrease in cell density at 22 h compared to time point zero in the formate-fed cultures (Fig. 5G), suggesting cell lysis of a part of the population directly after the substrate switch to formate. Cell death cannot be measured with single-cell SIP technologies, including Raman microspectroscopy. Hence, cell quantification and single-cell SIP analyses yielded complementary data that informed on different aspects of population dynamics. As the incubation continued, both formate-fed replicate cultures showed a similar increase in growth according to the cell counts (Fig. 5G). Maximum specific growth rates in the exponential phase could be estimated by linear regression between 118 h and 214 h for one replicate, and between 70 h and 166 h for the other replicate (Fig. 5G). They varied between 0.0107 h^-1^ and 0.0109 h^-1^, corresponding to doubling times of 64 to 65 h. Thus, as already observed for the incubations with nitrite, maximum specific growth rates as calculated using cells counts in the exponential phase where lower than k_[heme c]_.

A part of this difference could potentially be explained by a bias in cell number quantification. Methods to measure and compare cell growth in microbial cultures across samples, such as optical density, quantitative PCR, and flow cytometry, require homogeneous sampling, which is difficult to achieve if the cells flocculate or grow in biofilms. Additionally, the per-sample accuracy of flow cytometric cell counts can be affected by cell clustering. *N. moscoviensis* has been observed to form cell aggregates (Ehrich et al., 1995). Although flocs visible to the naked eye were not found in any of our incubation setups, formation of smaller cell clusters could have affected the flow cytometry measurements. Therefore, the flow cytometry data were carefully inspected for signs of cell doublet or triplet formation. Cell clustering was minimal in all measured samples (Fig. S8) and is unlikely to have contributed significantly to the differences between growth rates inferred from flow cytometry-based cell quantification and k_[heme_ *_c_*_]_. It is more probable that most of the discrepancy was due to the different metrics compared: f_cell_[heme *c*] and k_[heme_ *_c_*_]_ reflect the apparent net carbon assimilation activity related to heme *c*, which includes active heme *c* turnover (degradation followed by re-synthesis) that can occur even in non-growing cells (Reddien, 2024). In contrast, flow cytometry measures growth in terms of the change in total cell numbers, which is the sum of cell division and cell death, and includes the measurement of non-viable cells. If growth is expressed in terms of cell division, and considering that C assimilation is a prerequisite for growth and occurs in both dividing and non-dividing cells, we assume that k_[heme_ *_c_*_]_ here might reflect an upper boundary for the growth rates. However, in instances where heme *c* synthesis is decoupled from growth, for instance due to heme *c* recycling or (proto)heme scavenging, k_[heme_ *_c_*_]_ could also underestimate actual growth.

### Dynamics of anabolic heterogeneity in *N. moscoviensis*

A prominent observation from single-cell based studies is a high variation in anabolic activity among individual cells, even within clonal populations, under non-limiting nutrient conditions (e.g., Calabrese et al., 2019; Kopf et al., 2015; Levin and Wang, 2026; Musat et al., 2008; Schreiber and Ackermann, 2020). Such anabolic heterogeneity can give adaptive advantages in fluctuating environments, allowing for a rapid adaptation of subpopulations to changing environmental conditions (Calabrese et al., 2021; Kopf et al., 2015; Musat et al., 2008; Schreiber and Ackermann, 2020). A closer look at the single-cell distribution of k_[heme_ *_c_*_]_ of the *N. moscoviensis* cells grown on nitrite increased in spread as a function of time (Fig. 5D). The opposite pattern was observed for the populations using formate as substrate (Fig. 5I). These trends indicated that anabolic heterogeneity increased with time in the incubations with nitrite, whereas it decreased in the incubations with formate. Note that we did not include time points where cells where label-saturated cells where found (e.g., timepoint 118 h for nitrite, Fig. 5C), as this would mask heterogeneity.

To quantify anabolic heterogeneity, we used the Gini coefficient (Arandia-Gorostidi et al., 2023; Gini, 1912) and the heterogeneity coefficient (HC, Calabrese et al., 2019). The Gini coefficient measures the inequality of the activity distribution within a population, ranging from 0 for identical assimilation rates across all cells to values approaching 1 when most assimilation activity is concentrated in a small fraction of the population. HC quantifies relative dispersion of activity around the population median using the 16th and 84th percentiles. Both coefficients were calculated separately for each treatment and sampling time to assess differences in metabolic heterogeneity between growth conditions and over time. Overall, anabolic heterogeneity was lower in *N. moscoviensis* populations grown on nitrite compared to populations using formate as substrate (Fig. 5E, Fig. 5J, Fig. S9, Table S2). For cells grown on nitrite, an increase in anabolic heterogeneity was observed over time (Fig. 5E, Fig. S9A, Table S2), whereas for formate, anabolic heterogeneity decreased with time (Fig. 5J, Fig. S9B, Table S2). The observed dynamics gained further support from statistical analysis (see Supplementary Information), where the coefficient of variation of the modeled k_[heme_ *_c_*_]_ values (CV_model_) can be considered as a third indicator of anabolic heterogeneity. CV_model_ values depicted the same opposing trajectories between the nitrite and formate incubations (Fig. S10, Table S2).

Our observations are consistent with the concept that anabolic heterogeneity reflects both the current metabolic state and the metabolic history of a microbial population (Calabrese et al., 2021). One could expect that after the substrate switch from nitrite to formate, only a fraction of the *N. moscoviensis* cells will start to actively use the new substrate, whereas a variable number of cells will show only limited metabolic activity or even die (Fig. 5G). This initial state is characterized by a relatively high anabolic heterogeneity. When more cells adapt to utilizing formate during the incubation, anabolic heterogeneity will decrease. The Gini and HC coefficients for the formate-fed cultures were initially higher and decreased gradually with time (Fig. 5J, Fig. S9B). This is consistent with adaptation to formate utilization by a large fraction of the population that survived the initial decrease in cell density. However, selective loss of less-adapted cells may also have contributed to the observed changes in metabolic heterogeneity.

In contrast, one would expect that in incubations with the same substrate as before (here: nitrite), most *N. moscoviensis* cells will already be well adapted and metabolically active, and anabolic heterogeneity is low. Consistently, for the nitrite-fed cultures, low Gini and HC coefficients were obtained that slightly increased towards the end of the monitored period (Fig. 5E, Fig. S9A). Theoretically, the anabolic heterogeneity of a well-adapted population may increase when limiting conditions occur, like in the stationary phase of a batch culture (Calabrese et al., 2021). At 70 h the nitrite concentration in the cultures was still high and above the apparent *K*_m_ value of *N. moscoviensis* for nitrite (9 µM; Nowka et al., 2015) and thus saturating (Fig. 5A). However, the observed increase in nitrate (Fig. 5A), or a depletion of medium components not measured here, might have influenced metabolic activity, leading to more variation in activity among cells and slightly increasing anabolic heterogeneity.

## Conclusions and outlook

In this study, we used SIP-Raman microspectroscopy to identify microbial cells that actively synthesized heme *c* using ^13^C tracing (Fig. 1-4). This approach was feasible for the tested chemolithoautotrophic species, which were naturally rich in *c*-type cytochromes, if the degree of ^13^C labeling in the incubation medium was sufficiently high (Fig. 3, 4, S4). Additionally, we demonstrated the application of Raman-based ^13^C detection in heme *c* to quantitatively analyze single-cell activity (Fig. 4), and we showed the conversion of heme *c*-associated Raman peak ratios to heme *c*-based apparent carbon assimilation rates (Fig. 5). An adequate experimental set-up for quantitative single-cell analysis by this technique requires both a constant and high degree of labeling, which might be difficult to achieve in natural settings. However, the method is straightforward to use with model systems where the ^13^C content of the medium can be adjusted, such as microbial isolates, enrichment cultures, or defined communities. For these set-ups, we recommend a ^13^C at% that is as high as possible to aid accurate peak deconvolution. Within a defined community, SIP-Raman analysis of cells rich in heme *c* can be combined with other Raman-based methods to measure single-cell activity, such as those developed for phototrophs rich in carotenoids (Li et al., 2012; Taylor et al., 2017b; Weng et al., 2023) and heterotrophs (Weber et al., 2021). It is thus possible to investigate single-cell activities in communities that use different modes of energy conservation using SIP-Raman microspectroscopy. Since the method is non-destructive, it can be coupled to other techniques, such as fluorescence *in situ* hybridization (FISH) or single-cell sequencing after Raman sorting (Alcolombri et al., 2022; Caro et al., 2024; Huang et al., 2007; Lee et al., 2021; Riva et al., 2023; Yue et al., 2026). Raman analysis of the characteristic RR heme *c* bands has also been performed on more complex systems. For instance, the presence of chemolithoautotrophic nitrifiers, anaerobic ammonium oxidizers, or species capable of extracellular electron transfer in biofilms were mapped by heme *c* Raman band analysis (Pätzold et al., 2008, 2006). Additionally, Raman mapping of heme *c* is not restricted to prokaryotes. The distribution of cyt. *c* has been used to identify mitochondria in eukaryotic cells (Dodo et al., 2022; Palonpon et al., 2013) and to study mitochondrial apoptosis (Okada et al., 2012). While we did not address such applications here, future studies may test whether incubating complex microbial samples or eukaryotic cells with ^13^C-labeled substrates combined with Raman analysis can provide additional layers of information on heme *c* turnover, carbon assimilation rates, and anabolic heterogeneity. Overall, this quantitative SIP-Raman approach is a promising tool to investigate single-cell activity and anabolic heterogeneity in heme *c*-rich microbial cells, and it represents a more widely accessible alternative to NanoSIMS.

## Supporting information

Supplementary datasets used to generate the figures

Images that show the peak fitting on heme c peaks

Images that show the peak fitting on phenylalanine peaks

## Acknowledgements

We would like to thank Marc Mussman for help with the cell count analysis and advice on how to detect multiplets, Margarete Watzka for help with the DIC measurements, Songcan Chen for providing the *Desulfurivibrio alkaliphilus* culture, Lubos Polerecky for adding the option to correct for the quasi-simultaneous arrival (QSA) effect in Look@NanoSIMS, and Stephanie Imminger for the help with the laser dissection microscope. N.M.J.G. was supported by the European Molecular Biology Organization (EMBO), Postdoctoral Fellowship grant EMBO ALTF 102-2023. N.M.J.G., W.W., S.A.-A., M.W., and H.D. were supported by the Austrian Science Fund (FWF) Cluster of Excellence “Microbiomes drive Planetary Health” (10.55776; COE 7).

## Data Availability

All Raman data will be deposited on the open-access ‘MicrobioRaman’ repository (Lee et al., 2024, https://www.ebi.ac.uk/biostudies/MicrobioRaman/studies). All other datasets used are available in the SI Appendix. Scripts used for data analysis and to make the figures will be published under https://github.com/ngeerlings/heme_c.

## Author contributions

N.M.J.G. (conceptualization, data curation, formal analysis, funding acquisition, software coding, investigation, methodology, project administration, supervision, data visualization, writing-original draft, writing-review & editing); A.S. (investigation, methodology, writing-review & editing); T.W. (investigation, data visualization, formal analysis); M.F. (investigation, data visualization, formal analysis); S.V.A. (investigation, data visualization, formal analysis); M.C.S. (investigation, formal analysis); A.L. (investigation); M.M. (formal analysis); M.P. (investigation); W.W. (investigation); L.S. (investigation, formal analysis); S.T. (investigation); S.A-A. (investigation); M.W. (funding acquisition, project administration, resources); H.D. (conceptualization, funding acquisition, project administration, resources, supervision, writing-review & editing). All authors contributed to the article and approved the submitted version.

## References

1. Adar, F., Dixit, S., Erecinska, M., 1981. Resonance Raman spectra of cytochromes c and b in Paracoccus denitrificans membranes: evidence for heme-heme interactions. Biochemistry 20, 7528–7531. 10.1021/bi00529a030

2. Alcolombri, U., Pioli, R., Stocker, R., Berry, D., 2022. Single-cell stable isotope probing in microbial ecology. ISME COMMUN. 2, 55. 10.1038/s43705-022-00142-3

3. Angel, R., Panhölzl, C., Gabriel, R., Herbold, C., Wanek, W., Richter, A., Eichorst, S.A., Woebken, D., 2018. Application of stable-isotope labelling techniques for the detection of active diazotrophs. Environmental Microbiology 20, 44–61. 10.1111/1462-2920.13954

4. Arandia-Gorostidi, N., Parada, A.E., Dekas, A.E., 2023. Single-cell view of deep-sea microbial activity and intracommunity heterogeneity. The ISME Journal 17, 59–69. 10.1038/s41396-022-01324-6

5. Argade, P.V., Ching, Y.C., Rousseau, D.L., 1986. Resonance Raman spectral isolation of the a and a3 chromophores in cytochrome oxidase. Biophysical Journal 50, 613– 620. 10.1016/S0006-3495(86)83500-7

6. Berry, D., Mader, E., Lee, T.K., Woebken, D., Wang, Y., Zhu, D., Palatinszky, M., Schintlmeister, A., Schmid, M.C., Hanson, B.T., Shterzer, N., Mizrahi, I., Rauch, I., Decker, T., Bocklitz, T., Popp, J., Gibson, C.M., Fowler, P.W., Huang, W.E., Wagner, M., 2015. Tracking heavy water (D _2_ O) incorporation for identifying and sorting active microbial cells. Proc. Natl. Acad. Sci. U.S.A. 112. 10.1073/pnas.1420406112

7. Bertini, I., Cavallaro, G., Rosato, A., 2006. Cytochrome *c* : Occurrence and Functions. Chem. Rev. 106, 90–115. 10.1021/cr050241v

8. Bjerg, J.T., Boschker, H.T.S., Larsen, S., Berry, D., Schmid, M., Millo, D., Tataru, P., Meysman, F.J.R., Wagner, M., Nielsen, L.P., Schramm, A., 2018. Long-distance electron transport in individual, living cable bacteria. Proc. Natl. Acad. Sci. U.S.A. 115, 5786–5791. 10.1073/pnas.1800367115

9. Bontognali, T.R.R., Sessions, A.L., Allwood, A.C., Fischer, W.W., Grotzinger, J.P., Summons, R.E., Eiler, J.M., 2012. Sulfur isotopes of organic matter preserved in 3.45-billion-year-old stromatolites reveal microbial metabolism. Proc. Natl. Acad. Sci. U.S.A. 109, 15146–15151. 10.1073/pnas.1207491109

10. Calabrese, F., Stryhanyuk, H., Moraru, C., Schlömann, M., Wick, L.Y., Richnow, H.H., Musat, F., Musat, N., 2021. Metabolic history and metabolic fitness as drivers of anabolic heterogeneity in isogenic microbial populations. Environmental Microbiology 23, 6764–6776. 10.1111/1462-2920.15756

11. Calabrese, F., Voloshynovska, I., Musat, F., Thullner, M., Schlömann, M., Richnow, H.H., Lambrecht, J., Müller, S., Wick, L.Y., Musat, N., Stryhanyuk, H., 2019. Quantitation and Comparison of Phenotypic Heterogeneity Among Single Cells of Monoclonal Microbial Populations. Front. Microbiol. 10, 2814. 10.3389/fmicb.2019.02814

12. Caro, T.A., Kashyap, S., Brown, G., Chen, C., Kopf, S.H., Templeton, A.S., 2024. Quantitative measurement of microbial growth rate with Raman microspectroscopy. FEMS Microbiology Ecology 100. 10.1093/femsec/fiae110

13. Champion, P.M., Gunsalus, I.C., Wagner, G.C., 1978. Resonance Raman investigations of cytochrome P450CAM from Pseudomonas putida. J. Am. Chem. Soc. 100, 3743– 3751. 10.1021/ja00480a015

14. Chen, S.-C., Li, X.-M., Battisti, N., Guan, G., Montoya, M.A., Osvatic, J., Pjevac, P., Pollak, S., Richter, A., Schintlmeister, A., Wanek, W., Mussmann, M., Loy, A., 2025. Microbial iron oxide respiration coupled to sulfide oxidation. Nature. 10.1038/s41586-025-09467-0

15. Cui, D., Kong, L., Wang, Y., Zhu, Y., Zhang, C., 2022. In situ identification of environmental microorganisms with Raman spectroscopy. Environmental Science and Ecotechnology 11, 100187. 10.1016/j.ese.2022.100187

16. Cui, L., Yang, K., Li, H.-Z., Zhang, H., Su, J.-Q., Paraskevaidi, M., Martin, F.L., Ren, B., Zhu, Y.-G., 2018. Functional Single-Cell Approach to Probing Nitrogen-Fixing Bacteria in Soil Communities by Resonance Raman Spectroscopy with ^15^ N _2_ Labeling. Anal. Chem. 90, 5082–5089. 10.1021/acs.analchem.7b05080

17. Daims, H., Lebedeva, E.V., Pjevac, P., Han, P., Herbold, C., Albertsen, M., Jehmlich, N., Palatinszky, M., Vierheilig, J., Bulaev, A., Kirkegaard, R.H., von Bergen, M., Rattei, T., Bendinger, B., Nielsen, P.H., Wagner, M., 2015. Complete nitrification by Nitrospira bacteria. Nature 528, 504–509. 10.1038/nature16461

18. Dodo, K., Fujita, K., Sodeoka, M., 2022. Raman Spectroscopy for Chemical Biology Research. J. Am. Chem. Soc. 144, 19651–19667. 10.1021/jacs.2c05359

19. Ehrich, S., Behrens, D., Lebedeva, E., Ludwig, W., Bock, E., 1995. A new obligately chemolithoautotrophic, nitrite-oxidizing bacterium, Nitrospira moscoviensis sp. nov. and its phylogenetic relationship.

20. Eichorst, S.A., Strasser, F., Woyke, T., Schintlmeister, A., Wagner, M., Woebken, D., 2015. Advancements in the application of NanoSIMS and Raman microspectroscopy to investigate the activity of microbial cells in soils. FEMS Microbiology Ecology 91, fiv106. 10.1093/femsec/fiv106

21. Fang, S., Wu, S., Chen, Z., He, C., Lin, L.L., Ye, J., 2024. Recent progress and applications of Raman spectrum denoising algorithms in chemical and biological analyses: A review. TrAC Trends in Analytical Chemistry 172, 117578. 10.1016/j.trac.2024.117578

22. Gan, F., Ruan, G., Mo, J., 2006. Baseline correction by improved iterative polynomial fitting with automatic threshold. Chemometrics and Intelligent Laboratory Systems 82, 59–65. 10.1016/j.chemolab.2005.08.009

23. Ge, X., Pereira, F.C., Mitteregger, M., Berry, D., Zhang, M., Hausmann, B., Zhang, J., Schintlmeister, A., Wagner, M., Cheng, J.-X., 2022. SRS-FISH: A high-throughput platform linking microbiome metabolism to identity at the single-cell level. Proc. Natl. Acad. Sci. U.S.A. 119, e2203519119. 10.1073/pnas.2203519119

24. Georgiev, D., Pedersen, S.V., Xie, R., Fernández-Galiana, Á., Stevens, M.M., Barahona, M., 2024. RamanSPy: An Open-Source Python Package for Integrative Raman Spectroscopy Data Analysis. Anal. Chem. 96, 8492–8500. 10.1021/acs.analchem.4c00383

25. Gini, C., 1912. Variabilita e mutabilita : contributo allo studio delle distribuzioni e delle relazioni statistiche.

26. Griess-Romijn van Eck, E., 1966. Physiological and chemical tests for drinking water. NEN 1056 IV-2. Nederlands Normalisatie Instituut, Rijswijk, The Netherlands (1966).

27. Gromski, P.S., Muhamadali, H., Ellis, D.I., Xu, Y., Correa, E., Turner, M.L., Goodacre, R., 2015. A tutorial review: Metabolomics and partial least squares-discriminant analysis – a marriage of convenience or a shotgun wedding. Analytica Chimica Acta 879, 10–23. 10.1016/j.aca.2015.02.012

28. Hauri, E.H., Papineau, D., Wang, J., Hillion, F., 2016. High-precision analysis of multiple sulfur isotopes using NanoSIMS. Chemical Geology 420, 148–161. 10.1016/j.chemgeo.2015.11.013

29. Hu, S., Morris, I.K., Singh, J.P., Smith, K.M., Spiro, T.G., 1993. Complete assignment of cytochrome c resonance Raman spectra via enzymic reconstitution with isotopically labeled hemes. J. Am. Chem. Soc. 115, 12446–12458. 10.1021/ja00079a028

30. Huang, W.E., Griffiths, R.I., Thompson, I.P., Bailey, M.J., Whiteley, A.S., 2004. Raman Microscopic Analysis of Single Microbial Cells. Anal. Chem. 76, 4452–4458. 10.1021/ac049753k

31. Huang, W.E., Stoecker, K., Griffiths, R., Newbold, L., Daims, H., Whiteley, A.S., Wagner, M., 2007. Raman-FISH: combining stable-isotope Raman spectroscopy and fluorescence *in situ* hybridization for the single cell analysis of identity and function. Environmental Microbiology 9, 1878–1889. 10.1111/j.1462-2920.2007.01352.x

32. Ivleva, N.P., Kubryk, P., Niessner, R., 2017. Raman microspectroscopy, surface-enhanced Raman scattering microspectroscopy, and stable-isotope Raman microspectroscopy for biofilm characterization. Anal Bioanal Chem 409, 4353–4375. 10.1007/s00216-017-0303-0

33. Klotz, M.G., Schmid, M.C., Strous, M., Op Den Camp, H.J.M., Jetten, M.S.M., Hooper, A.B., 2008. Evolution of an octahaem cytochrome *c* protein family that is key to aerobic and anaerobic ammonia oxidation by bacteria. Environmental Microbiology 10, 3150–3163. 10.1111/j.1462-2920.2008.01733.x

34. Koch, H., Lücker, S., Albertsen, M., Kitzinger, K., Herbold, C., Spieck, E., Nielsen, P.H., Wagner, M., Daims, H., 2015. Expanded metabolic versatility of ubiquitous nitrite-oxidizing bacteria from the genus *Nitrospira*. Proc. Natl. Acad. Sci. U.S.A. 112, 11371–11376. 10.1073/pnas.1506533112

35. Kopf, S.H., McGlynn, S.E., Green-Saxena, A., Guan, Y., Newman, D.K., Orphan, V.J., 2015. Heavy water and ^15^ N labelling with NanoSIMS analysis reveals growth rate-dependent metabolic heterogeneity in chemostats: NanoSIMS analysis of metabolic diversity in chemostats. Environ Microbiol 17, 2542–2556. 10.1111/1462-2920.12752

36. Kubryk, P., Kölschbach, J.S., Marozava, S., Lueders, T., Meckenstock, R.U., Niessner, R., Ivleva, N.P., 2015. Exploring the Potential of Stable Isotope (Resonance) Raman Microspectroscopy and Surface-Enhanced Raman Scattering for the Analysis of Microorganisms at Single Cell Level. Anal. Chem. 87, 6622–6630. 10.1021/acs.analchem.5b00673

37. Lee, K.S., Landry, Z., Athar, A., Alcolombri, U., Pramoj Na Ayutthaya, P., Berry, D., De Bettignies, P., Cheng, J.-X., Csucs, G., Cui, L., Deckert, V., Dieing, T., Dionne, J., Doskocil, O., D’Souza, G., García-Timermans, C., Gierlinger, N., Goda, K., Hatzenpichler, R., Henshaw, R.J., Huang, W.E., Iermak, I., Ivleva, N.P., Kneipp, J., Kubryk, P., Küsel, K., Lee, T.K., Lee, S.S., Ma, B., Martínez-Pérez, C., Matousek, P., Meckenstock, R.U., Min, W., Mojzeš, P., Müller, O., Kumar, N., Nielsen, P.H., Notingher, I., Palatinszky, M., Pereira, F.C., Pezzotti, G., Pilat, Z., Plesinger, F., Popp, J., Probst, A.J., Riva, A., Saleh, Amr.A.E., Samek, O., Sapers, H.M., Schubert, O.T., Stubbusch, A.K.M., Tadesse, L.F., Taylor, G.T., Wagner, M., Wang, J., Yin, H., Yue, Y., Zenobi, R., Zini, J., Sarkans, U., Stocker, R., 2024. MicrobioRaman: an open-access web repository for microbiological Raman spectroscopy data. Nat Microbiol 9, 1152–1156. 10.1038/s41564-024-01656-3

38. Lee, K.S., Landry, Z., Pereira, F.C., Wagner, M., Berry, D., Huang, W.E., Taylor, G.T., Kneipp, J., Popp, J., Zhang, M., Cheng, J.-X., Stocker, R., 2021. Raman microspectroscopy for microbiology. Nat Rev Methods Primers 1, 80. 10.1038/s43586-021-00075-6

39. Lee, K.S., Palatinszky, M., Pereira, F.C., Nguyen, J., Fernandez, V.I., Mueller, A.J., Menolascina, F., Daims, H., Berry, D., Wagner, M., Stocker, R., 2019. An automated Raman-based platform for the sorting of live cells by functional properties. Nat Microbiol 4, 1035–1048. 10.1038/s41564-019-0394-9

40. Legin, A.A., Schintlmeister, A., Sommerfeld, N.S., Eckhard, M., Theiner, S., Reipert, S., Strohhofer, D., Jakupec, M.A., Galanski, M.S., Wagner, M., Keppler, B.K., 2021. Nano-scale imaging of dual stable isotope labeled oxaliplatin in human colon cancer cells reveals the nucleolus as a putative node for therapeutic effect. Nanoscale Adv. 3, 249–262. 10.1039/D0NA00685H

41. Lester, W., Sun, S.H., Seber, A., 1960. Observations on the influence of deuterium on bacterial growth. Annals of the New York Academy of Sciences 84, 667–677. 10.1111/j.1749-6632.1960.tb39099.x

42. Levin, P.A., Wang, J.D., 2026. Bacterial growth rate in populations and single cells. Nat Microbiol. 10.1038/s41564-026-02449-6

43. Li, M., Canniffe, D.P., Jackson, P.J., Davison, P.A., FitzGerald, S., Dickman, M.J., Burgess, J.G., Hunter, C.N., Huang, W.E., 2012. Rapid resonance Raman microspectroscopy to probe carbon dioxide fixation by single cells in microbial communities. ISME J 6, 875–885. 10.1038/ismej.2011.150

44. Li, M., Huang, W.E., Gibson, C.M., Fowler, P.W., Jousset, A., 2013. Stable Isotope Probing and Raman Spectroscopy for Monitoring Carbon Flow in a Food Chain and Revealing Metabolic Pathway. Anal. Chem. 85, 1642–1649. 10.1021/ac302910x

45. Lieber, C.A., Mahadevan-Jansen, A., 2003. Automated Method for Subtraction of Fluorescence from Biological Raman Spectra. Appl Spectrosc 57, 1363–1367. 10.1366/000370203322554518

46. Markovsky, I., Van Huffel, S., 2007. Overview of total least-squares methods. Signal Processing 87, 2283–2302. 10.1016/j.sigpro.2007.04.004

47. Meyer, N.R., Fortney, J.L., Dekas, A.E., 2021. NanoSIMS sample preparation decreases isotope enrichment: magnitude, variability and implications for single-cell rates of microbial activity. Environmental Microbiology 23, 81–98. 10.1111/1462-2920.15264

48. Miranda, K.M., Espey, M.G., Wink, D.A., 2001. A Rapid, Simple Spectrophotometric Method for Simultaneous Detection of Nitrate and Nitrite. Nitric Oxide 5, 62–71. 10.1006/niox.2000.0319

49. Muhamadali, H., Chisanga, M., Subaihi, A., Goodacre, R., 2015. Combining Raman and FT-IR Spectroscopy with Quantitative Isotopic Labeling for Differentiation of *E. coli* Cells at Community and Single Cell Levels. Anal. Chem. 87, 4578–4586. 10.1021/acs.analchem.5b00892

50. Musat, N., Halm, H., Winterholler, B., Hoppe, P., Peduzzi, S., Hillion, F., Horreard, F., Amann, R., Jørgensen, B.B., Kuypers, M.M.M., 2008. A single-cell view on the ecophysiology of anaerobic phototrophic bacteria. Proc. Natl. Acad. Sci. U.S.A. 105, 17861–17866. 10.1073/pnas.0809329105

51. Musat, N., Musat, F., Weber, P.K., Pett-Ridge, J., 2016. Tracking microbial interactions with NanoSIMS. Current Opinion in Biotechnology 41, 114–121. 10.1016/j.copbio.2016.06.007

52. Musat, N., Stryhanyuk, H., Bombach, P., Adrian, L., Audinot, J.-N., Richnow, H.H., 2014. The effect of FISH and CARD-FISH on the isotopic composition of 13C-and 15N-labeled Pseudomonas putida cells measured by nanoSIMS. Systematic and Applied Microbiology 37, 267–276. 10.1016/j.syapm.2014.02.002

53. Nowka, B., Daims, H., Spieck, E., 2015. Comparison of Oxidation Kinetics of Nitrite-Oxidizing Bacteria: Nitrite Availability as a Key Factor in Niche Differentiation. Appl Environ Microbiol 81, 745–753. 10.1128/AEM.02734-14

54. Okada, M., Smith, N.I., Palonpon, A.F., Endo, H., Kawata, S., Sodeoka, M., Fujita, K., 2012. Label-free Raman observation of cytochrome c dynamics during apoptosis. Proc. Natl. Acad. Sci. U.S.A. 109, 28–32. 10.1073/pnas.1107524108

55. Palonpon, A.F., Sodeoka, M., Fujita, K., 2013. Molecular imaging of live cells by Raman microscopy. Current Opinion in Chemical Biology 17, 708–715. 10.1016/j.cbpa.2013.05.021

56. Pätzold, R., Keuntje, M., Anders-von Ahlften, A., 2006. A new approach to non-destructive analysis of biofilms by confocal Raman microscopy. Anal Bioanal Chem 386, 286–292. 10.1007/s00216-006-0663-3

57. Pätzold, R., Keuntje, M., Theophile, K., Müller, J., Mielcarek, E., Ngezahayo, A., Anders-von Ahlften, A., 2008. In situ mapping of nitrifiers and anammox bacteria in microbial aggregates by means of confocal resonance Raman microscopy. Journal of Microbiological Methods 72, 241–248. 10.1016/j.mimet.2007.12.003

58. Pinheiro, J., Bates, D., R Core Team, 1999. nlme: Linear and Nonlinear Mixed Effects Models. 10.32614/CRAN.package.nlme

59. Polerecky, L., Adam, B., Milucka, J., Musat, N., Vagner, T., Kuypers, M.M.M., 2012. Look@NanoSIMS -a tool for the analysis of nanoSIMS data in environmental microbiology: Look@NanoSIMS. Environmental Microbiology 14, 1009–1023. 10.1111/j.1462-2920.2011.02681.x

60. Polerecky, L., Eichner, M., Masuda, T., Zavřel, T., Rabouille, S., Campbell, D.A., Halsey, K., 2021. Calculation and Interpretation of Substrate Assimilation Rates in Microbial Cells Based on Isotopic Composition Data Obtained by nanoSIMS. Front. Microbiol. 12, 621634. 10.3389/fmicb.2021.621634

61. Poole, R.K., Baines, B.S., Hubbard, J.A.M., Hughes, M.N., Campbell, N.J., 1982. Resonance Raman spectroscopy of an oxygenated intermediate species of cytochrome oxidase *d* from *Escherichia coli*. FEBS Letters 150, 147–150. 10.1016/0014-5793(82)81323-9

62. Reddien, P.W., 2024. The purpose and ubiquity of turnover. Cell 187, 2657–2681. 10.1016/j.cell.2024.04.034

63. Riva, A., Rasoulimehrabani, H., Cruz-Rubio, J.M., Schnorr, S.L., Von Baeckmann, C., Inan, D., Nikolov, G., Herbold, C.W., Hausmann, B., Pjevac, P., Schintlmeister, A., Spittler, A., Palatinszky, M., Kadunic, A., Hieger, N., Del Favero, G., Von Bergen, M., Jehmlich, N., Watzka, M., Lee, K.S., Wiesenbauer, J., Khadem, S., Viernstein, H., Stocker, R., Wagner, M., Kaiser, C., Richter, A., Kleitz, F., Berry, D., 2023. Identification of inulin-responsive bacteria in the gut microbiota via multi-modal activity-based sorting. Nat Commun 14, 8210. 10.1038/s41467-023-43448-z

64. Robertson, J.G., 2013. Quantifying Resolving Power in Astronomical Spectra. Publ. Astron. Soc. Aust. 30, e048. 10.1017/pasa.2013.26

65. Schaible, G.A., Cliff, J.B., Crandall, J.A., Bougoure, J.J., Mathuri, M.N., Sessions, A.L., Atwood, J., Hatzenpichler, R., 2025. Comparing Raman and NanoSIMS for heavy water labeling of single cells. Microbiology Spectrum 13. 10.1128/spectrum.01659-24

66. Schreiber, F., Ackermann, M., 2020. Environmental drivers of metabolic heterogeneity in clonal microbial populations. Current Opinion in Biotechnology 62, 202–211. 10.1016/j.copbio.2019.11.018

67. Spiro, T.G., Strekas, T.C., 1974. Resonance Raman spectra of heme proteins. Effects of oxidation and spin state. J. Am. Chem. Soc. 96, 338–345. 10.1021/ja00809a004

68. Spiro, T.G., Strekas, T.C., 1972. Resonance Raman Spectra of Hemoglobin and Cytochrome *c:* Inverse Polarization and Vibronic Scattering. Proc. Natl. Acad. Sci. U.S.A. 69, 2622–2626. 10.1073/pnas.69.9.2622

69. Stryhanyuk, H., Calabrese, F., Kümmel, S., Musat, F., Richnow, H.H., Musat, N., 2018. Calculation of Single Cell Assimilation Rates From SIP-NanoSIMS-Derived Isotope Ratios: A Comprehensive Approach. Frontiers in Microbiology 9.

70. Sun, Y., Li, S., Si, Y., Niu, Y., Yang, J., Liu, Y., Dong, L., Zhu, P., Dai, J., Yang, F., 2024. Dual-Stable-Isotope-Probed Raman microspectroscopy reveals the metabolic dynamic of Streptococcus mutans. Spectrochimica Acta Part A: Molecular and Biomolecular Spectroscopy 304, 123318. 10.1016/j.saa.2023.123318

71. Taylor, G.T., Li, Z.-Q. “Emma,” Suter, E.A., Chow, S., 2017a. Modified Filter-Transfer-Freeze (“FTF”) Technique for Raman Microspectroscopic Analysis of Single Cells. protocols.io. 10.17504/protocols.io.ikqccvw

72. Taylor, G.T., Suter, E.A., Li, Z.Q., Chow, S., Stinton, D., Zaliznyak, T., Beaupré, S.R., 2017b. Single-Cell Growth Rates in Photoautotrophic Populations Measured by Stable Isotope Probing and Resonance Raman Microspectrometry. Front. Microbiol. 8, 1449. 10.3389/fmicb.2017.01449

73. Tuschel, D., 2021. Peak Shape and Closely Spaced Peak Convolution in Raman Spectra. Spectroscopy 10–14. 10.56530/spectroscopy.ba4682f3

74. Virdis, B., Harnisch, F., Batstone, D.J., Rabaey, K., Donose, B.C., 2012. Non-invasive characterization of electrochemically active microbial biofilms using confocal Raman microscopy. Energy Environ. Sci. 5, 7017. 10.1039/c2ee03374g

75. Virtanen, P., Gommers, R., Oliphant, T.E., Haberland, M., Reddy, T., Cournapeau, D., Burovski, E., Peterson, P., Weckesser, W., Bright, J., Van Der Walt, S.J., Brett, M., Wilson, J., Millman, K.J., Mayorov, N., Nelson, A.R.J., Jones, E., Kern, R., Larson, E., Carey, C.J., Polat, İ., Feng, Y., Moore, E.W., VanderPlas, J., Laxalde, D., Perktold, J., Cimrman, R., Henriksen, I., Quintero, E.A., Harris, C.R., Archibald, A.M., Ribeiro, A.H., Pedregosa, F., Van Mulbregt, P., SciPy 1.0 Contributors, Vijaykumar, A., Bardelli, A.P., Rothberg, A., Hilboll, A., Kloeckner, A., Scopatz, A., Lee, A., Rokem, A., Woods, C.N., Fulton, C., Masson, C., Häggström, C., Fitzgerald, C., Nicholson, D.A., Hagen, D.R., Pasechnik, D.V., Olivetti, E., Martin, E., Wieser, E., Silva, F., Lenders, F., Wilhelm, F., Young, G., Price, G.A., Ingold, G.-L., Allen, G.E., Lee, G.R., Audren, H., Probst, I., Dietrich, J.P., Silterra, J., Webber, J.T., Slavič, J., Nothman, J., Buchner, J., Kulick, J., Schönberger, J.L., De Miranda Cardoso, J.V., Reimer, J., Harrington, J., Rodríguez, J.L.C., Nunez-Iglesias, J., Kuczynski, J., Tritz, K., Thoma, M., Newville, M., Kümmerer, M., Bolingbroke, M., Tartre, M., Pak, M., Smith, N.J., Nowaczyk, N., Shebanov, N., Pavlyk, O., Brodtkorb, P.A., Lee, P., McGibbon, R.T., Feldbauer, R., Lewis, S., Tygier, S., Sievert, S., Vigna, S., Peterson, S., More, S., Pudlik, T., Oshima, T., Pingel, T.J., Robitaille, T.P., Spura, T., Jones, T.R., Cera, T., Leslie, T., Zito, T., Krauss, T., Upadhyay, U., Halchenko, Y.O., Vázquez-Baeza, Y., 2020. SciPy 1.0: fundamental algorithms for scientific computing in Python. Nat Methods 17, 261–272. 10.1038/s41592-019-0686-2

76. Wagner, M., 2009. Single-Cell Ecophysiology of Microbes as Revealed by Raman Microspectroscopy or Secondary Ion Mass Spectrometry Imaging. Annu. Rev. Microbiol. 63, 411–429. 10.1146/annurev.micro.091208.073233

77. Wang, Y., Huang, W.E., Cui, L., Wagner, M., 2016. Single cell stable isotope probing in microbiology using Raman microspectroscopy. Current Opinion in Biotechnology 41, 34–42. 10.1016/j.copbio.2016.04.018

78. Weber, F., Zaliznyak, T., Edgcomb, V.P., Taylor, G.T., 2021. Using Stable Isotope Probing and Raman Microspectroscopy To Measure Growth Rates of Heterotrophic Bacteria. Appl Environ Microbiol 87, e01460–21. 10.1128/AEM.01460-21

79. Weng, J., Müller, K., Morgaienko, O., Elsner, M., Ivleva, N.P., 2023. Multi-element stable isotope Raman microspectroscopy of bacterial carotenoids unravels rare signal shift patterns and single-cell phenotypic heterogeneity. Analyst 148, 128–136. 10.1039/D2AN01603F

80. Yue, X.-L., Wu, Y.-H., Zheng, D.-Q., Sun, C., Xu, L., Cui, L., Xu, X.-W., 2026. 13C-labeled single-cell Raman sorting reveals sulfur-driven dark carbon fixation in coastal sediments. ISME Communications 6, ycag073. 10.1093/ismeco/ycag073

81. Zuur, A.F., Ieno, E.N., Walker, N., Saveliev, A.A., Smith, G.M., 2009. Mixed effects models and extensions in ecology with R, Statistics for Biology and Health. Springer New York, New York, NY. 10.1007/978-0-387-87458-6

