## Supplementary figures and tables for "Quantitative Single-Cell Stable Isotope Probing of microorganisms using Heme *c*-Based Resonance Raman Microspectroscopy"

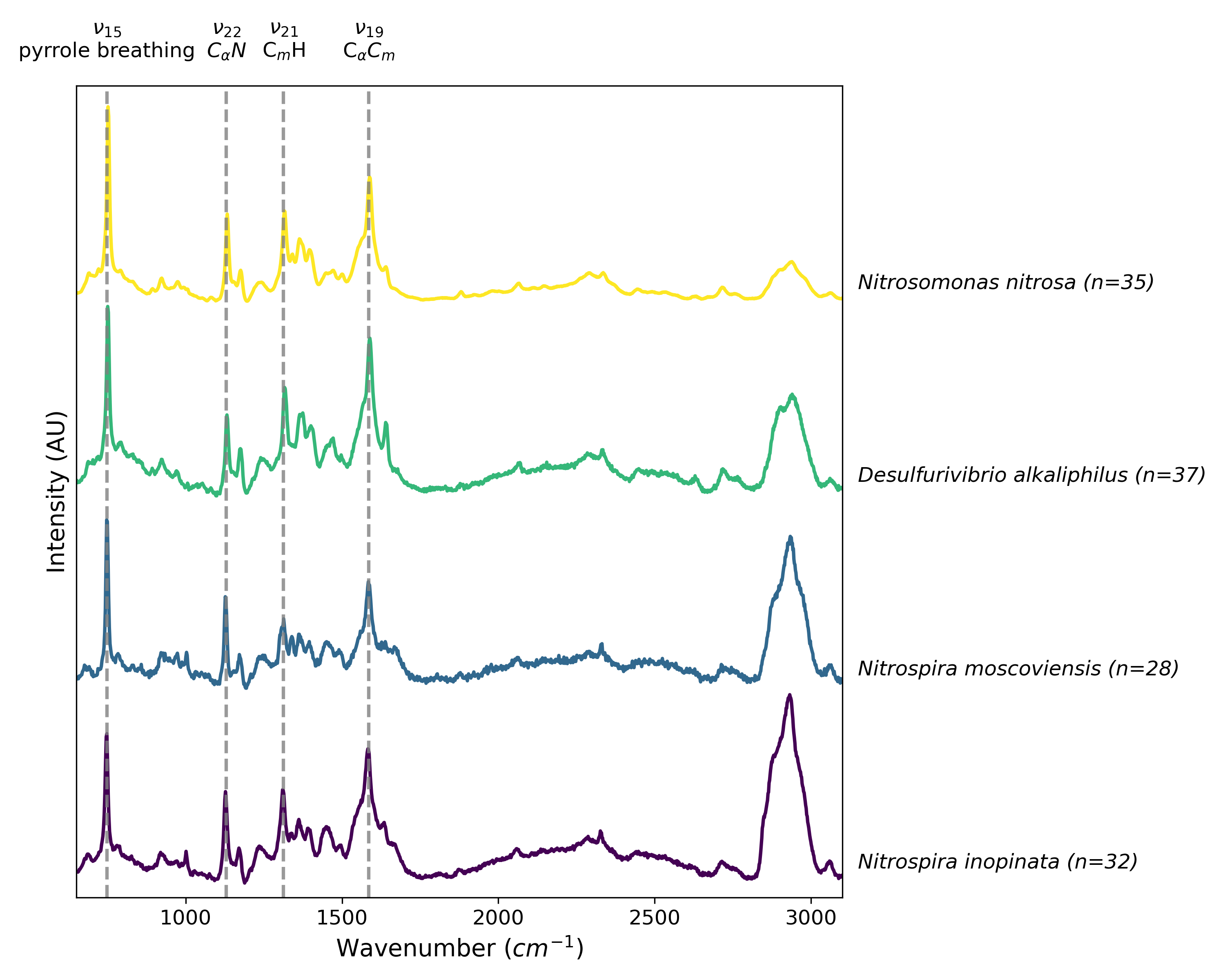

**Figure S1**: Averaged Raman spectra from four different chemolithoautotrophic species. The gray dotted lines mark the position of the four main heme *c* peaks. Note that the wavenumber position of these peaks varies slightly between the different species. The usually featureless “silent” region between wavenumbers 1800 cm^-1^ and 2800 cm^-1^ showed several low-intensity peaks most likely related to heme *c* vibrational modes.

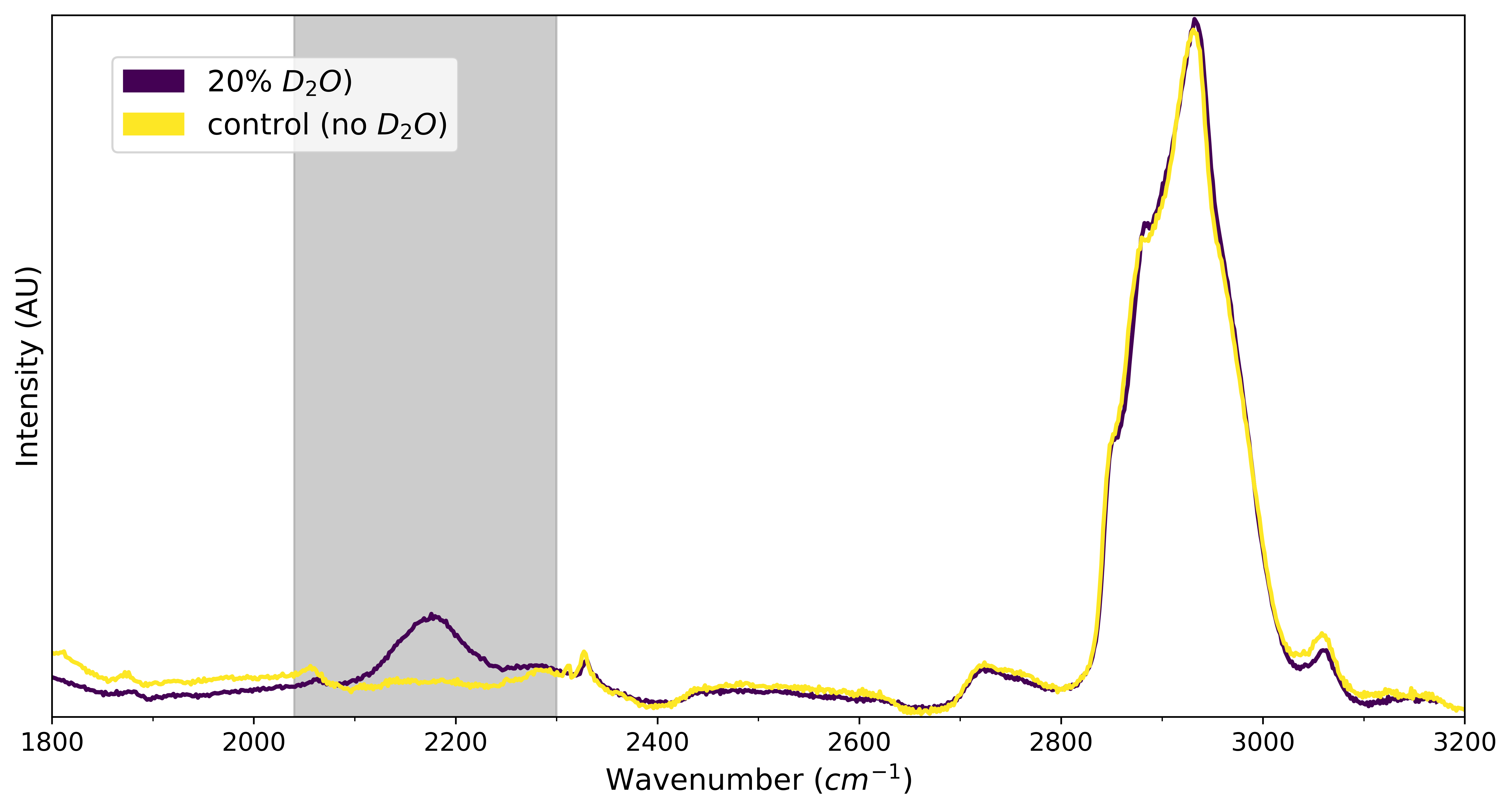

**Figure S2**: Averaged Raman spectra of the silent region of *N. inopinata* cells cultivated in unlabeled media and media containing 20% heavy water. The characteristic C-D region is shaded in gray. The corresponding fingerprint region is shown in main text Figure 1.

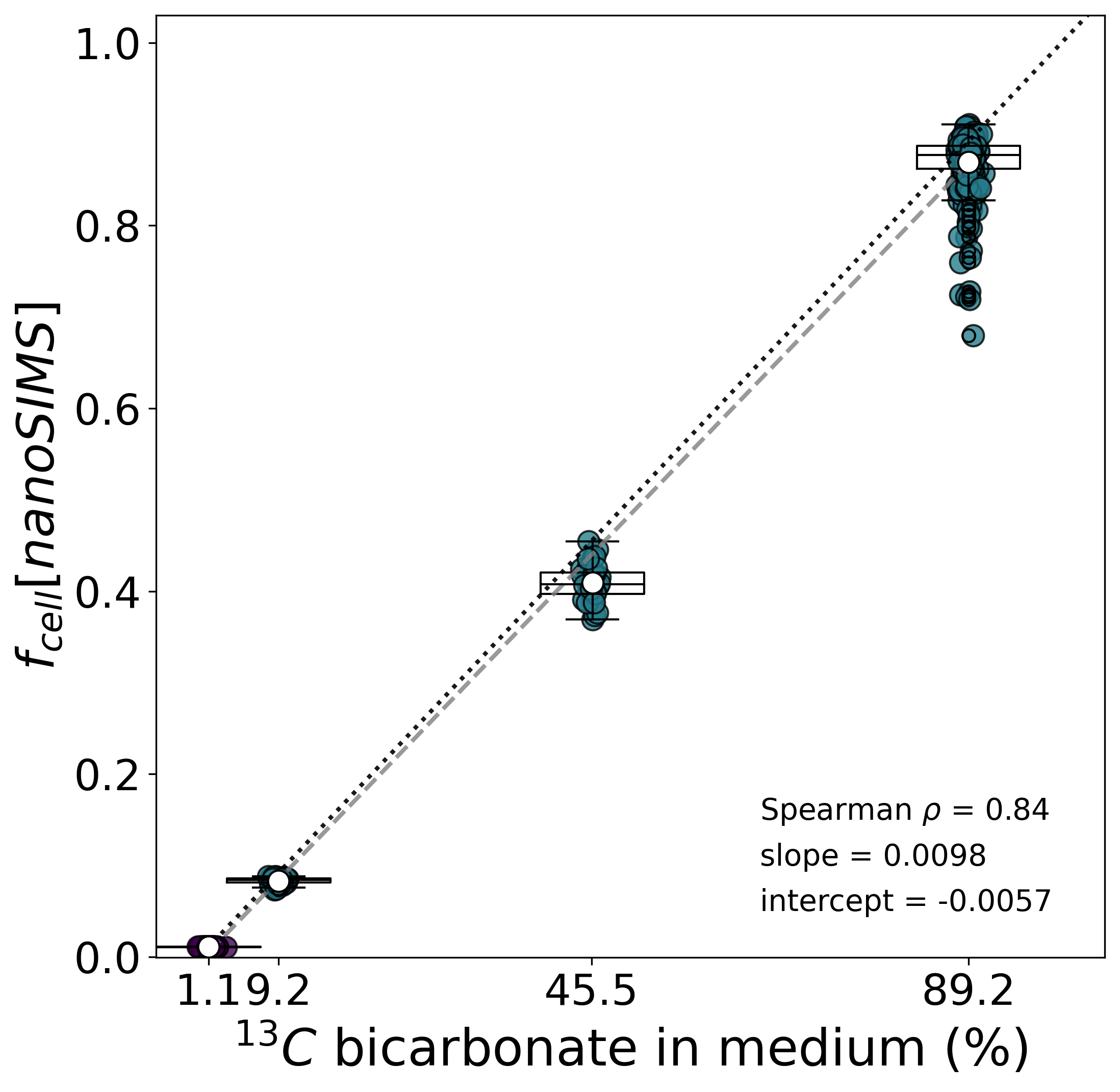

**Figure S3**: Relationship between the total cellular ^13^C content of isotopically equilibrated *N. inopinata* cells, as measured by NanoSIMS, and the ^13^C content of the incubation media. Each data point represents a single cell. Boxplots show the median and the upper and lower quartiles, open white circles show the mean values of the NanoSIMS measurements. The black dotted line shows the theoretically ideal line with a slope of 0.01, while the grey dashed line shows the linear fit based on the data (Spearman ρ = 0.92, slope = 0.0098).

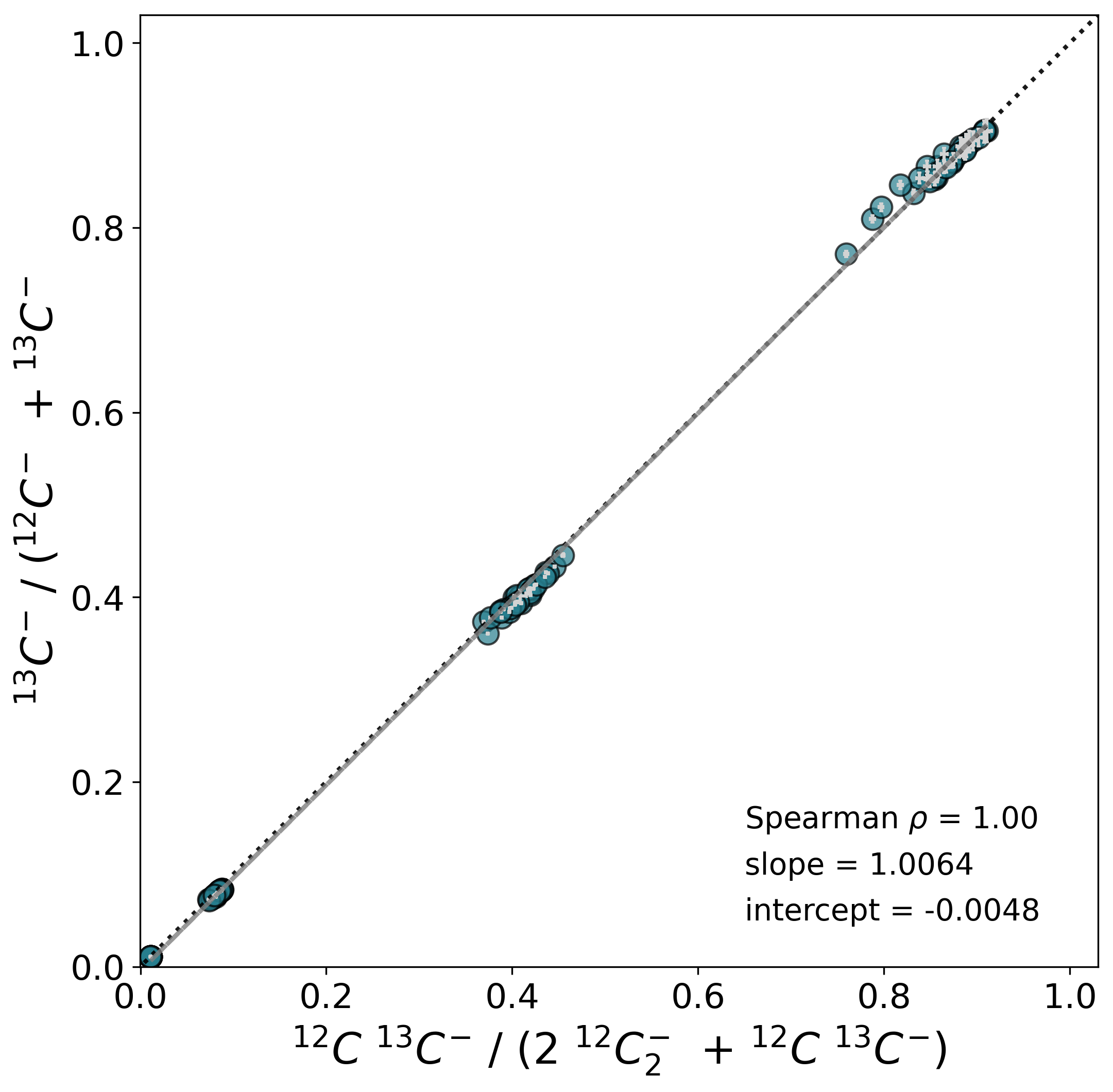

**Figure S4**: Correlation between the ^13^C atom fraction as calculated using molecular ions [f_cell_ = ^12^C^13^C^-^/(2^12^C_2_^-^ + ^12^C^13^C^-^)] and atomic ions [f_cell_ = ^13^C^-^/(^12^C^-^ + ^13^C^-^)]. The black dotted line shows the 1:1 line, the grey dashed line shows the line obtained from linear regression (Spearman ρ = 1.00, slope = 1.0064, intercept = -0.0048. Each data point represents a single cell, the Poisson measurement errors are shown as error bars (all smaller than the data point symbols).

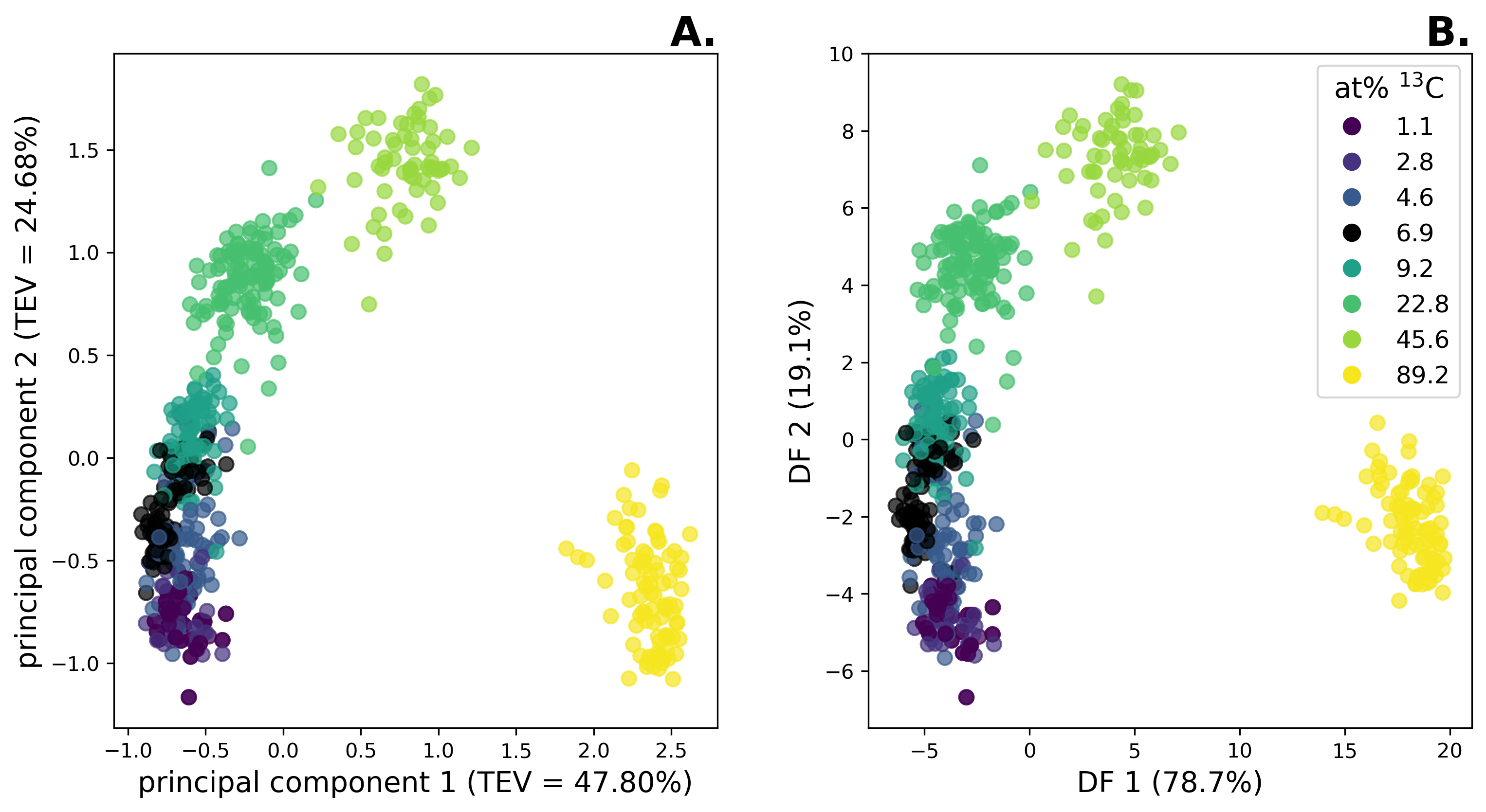

**Figure S5**: **(A)** Principal component (PC) analysis scores plot (first and second dimension) of the Raman spectral region between 680 cm -1 to 800 cm^-1^ of individual *N. inopinata* cells grown in medium with different at% of ^13^C-bicarbonate. TEV = Total Explained Variance. **(B)** Principal component discriminant function analysis (PC-DFA) scores plot of the Raman spectral region between 680 cm -1 to 800 cm^-1^ of individual *N. inopinata* cells. DF = Discriminant Function.

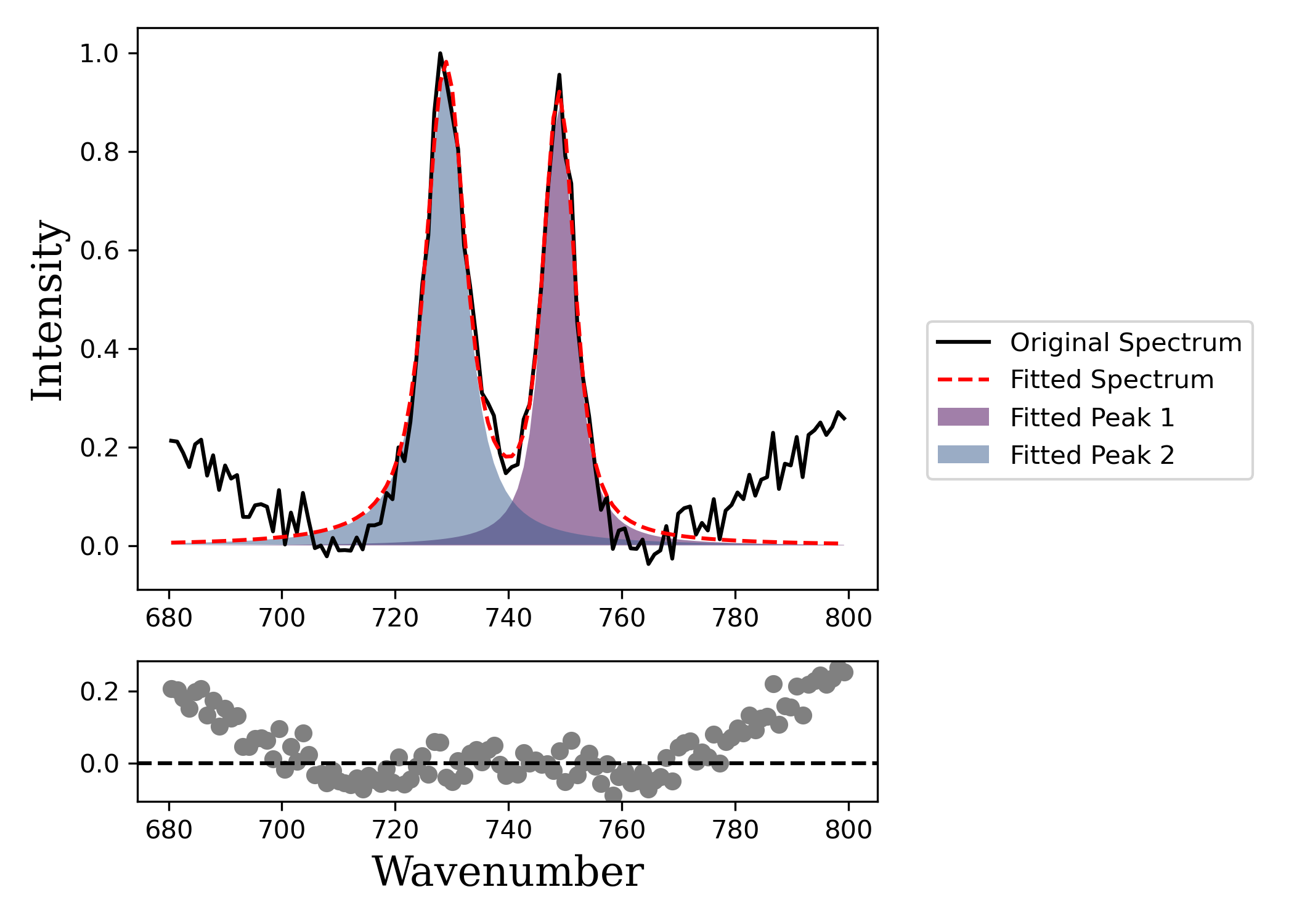

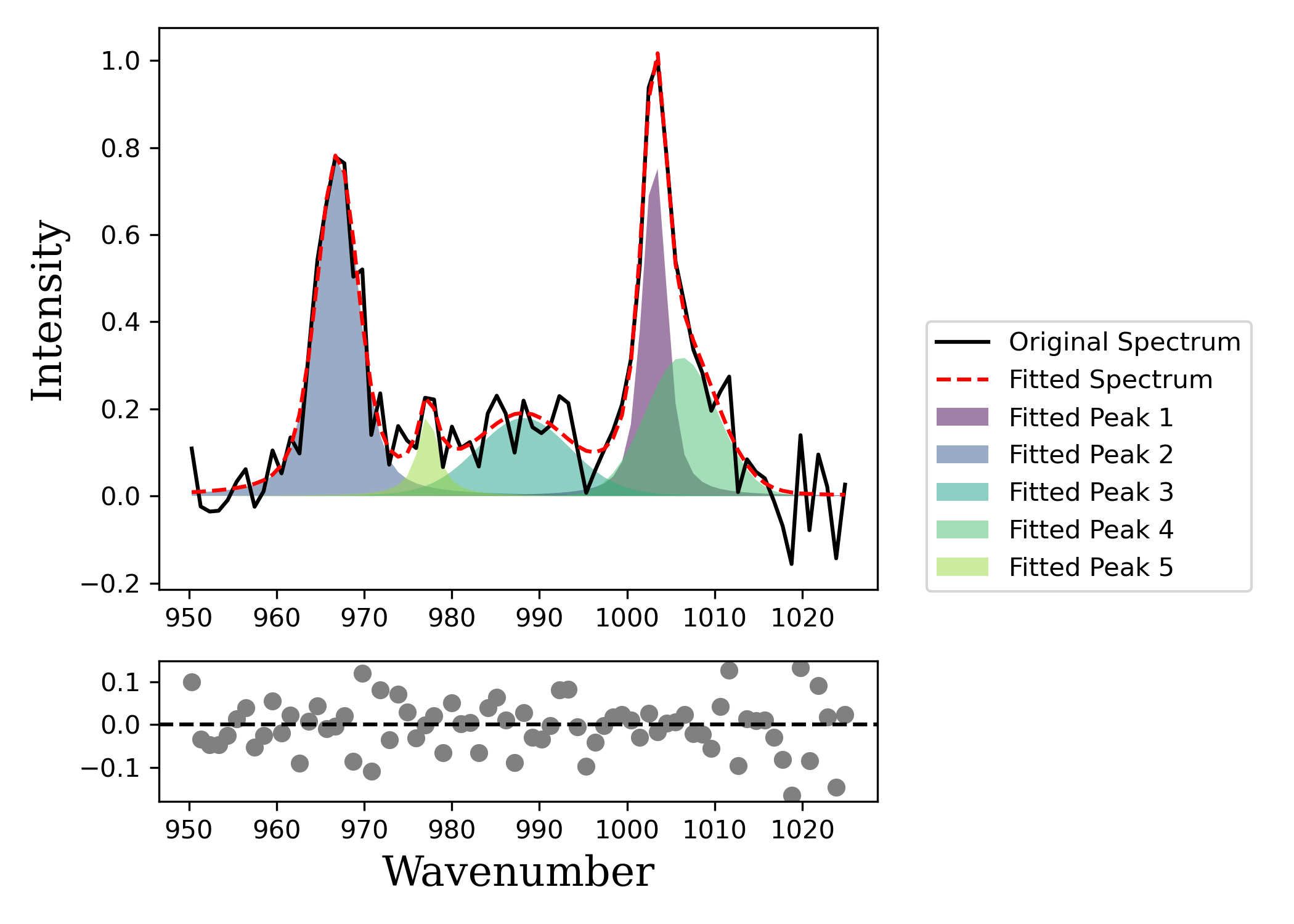

**A.**

**B.**

**Figure S6**: Representative single cell spectra of *Nitrosomonas nitrosa* showing shifted peaks from cells incubated in 89.2% ^13^C displaying **A)** the spectral region between 680 cm^-1^ and 800 cm^-1^ for the heme *c* peaks, and **B)** the spectral region between 950 and 1030 cm^-1^ for the phenylalanine peaks. In both panels, the original spectrum is shown as a black line, the fitted spectrum as a red dotted line, and individual peak fits are filled with different colors. Residuals (the difference between the measured and the fitted Raman intensity at a given wavenumber) are shown below the spectra as gray dots. In panel A, peak 1 (purple) represents the unlabeled heme c peak (748 cm^-1^), peak 2 (blue) represents the labeled peak (728 cm^-1^). For the phenylalanine area (panel B), five peaks were fitted to improve the goodness of fit. Peak 1 (purple) represents the unshifted phenylalanine peak (1003 cm^-1^), and peak 2 (blue) represents the shifted peak (967 cm^-1^). Details on spectra acquisition and peak deconvolution can be found in the methods.

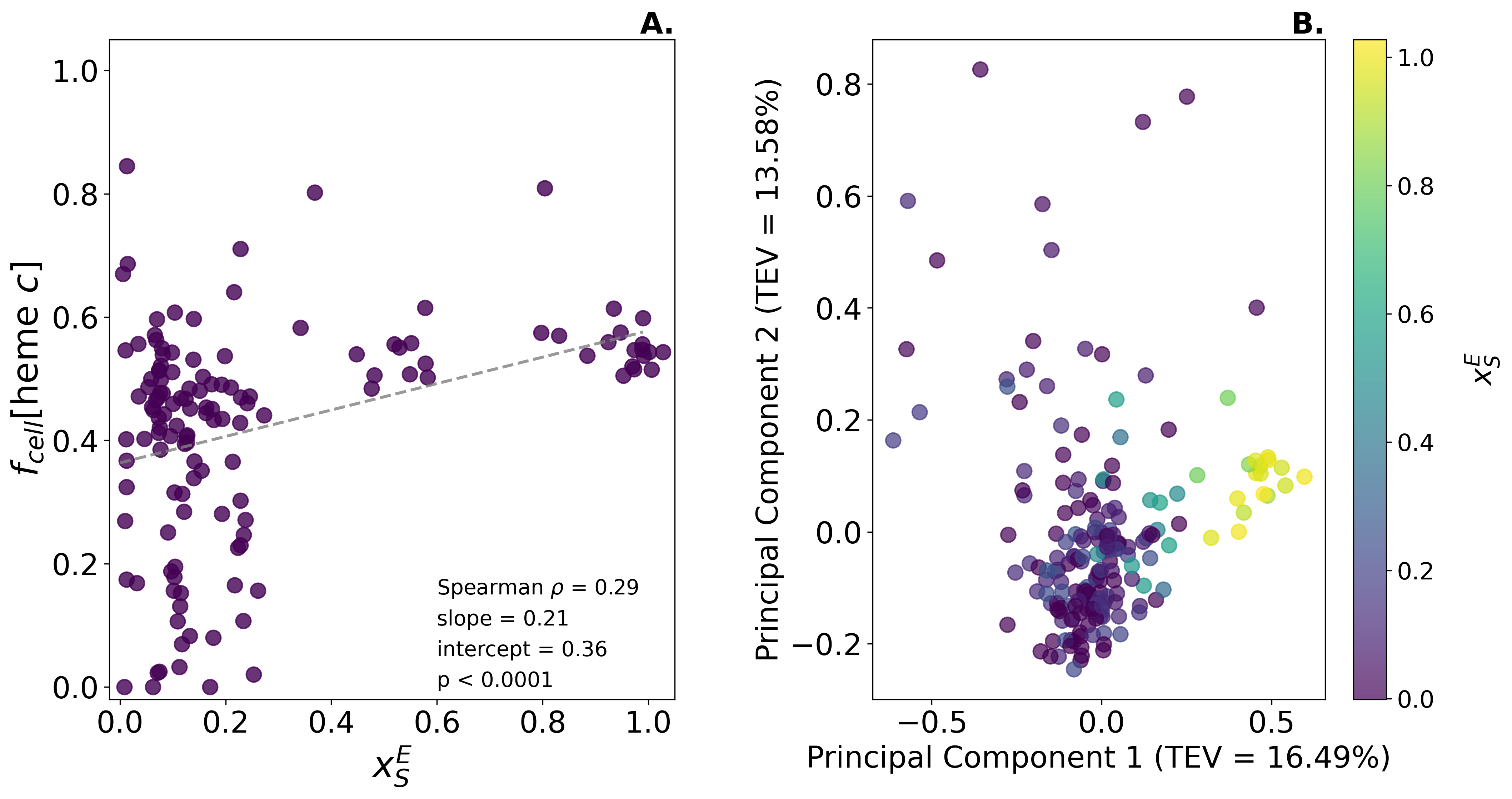

**Figure S7: A)** Correlation of fcell[heme *c*] with XSE for *N. nitrosa* cells incubated in medium containing 6.8 at% ^13^C-bicarbonate. The grey dashed line shows the linear fit (Spearman ρ = 0.29, slope = 0.21, p < 0.0001). Each data point represents a single cell. **B)** Principal component analysis of Raman spectra from individual cells over the wavenumber range from 680 to 800 cm^-1^. Colors indicate the xSE value as determined by NanoSIMS.

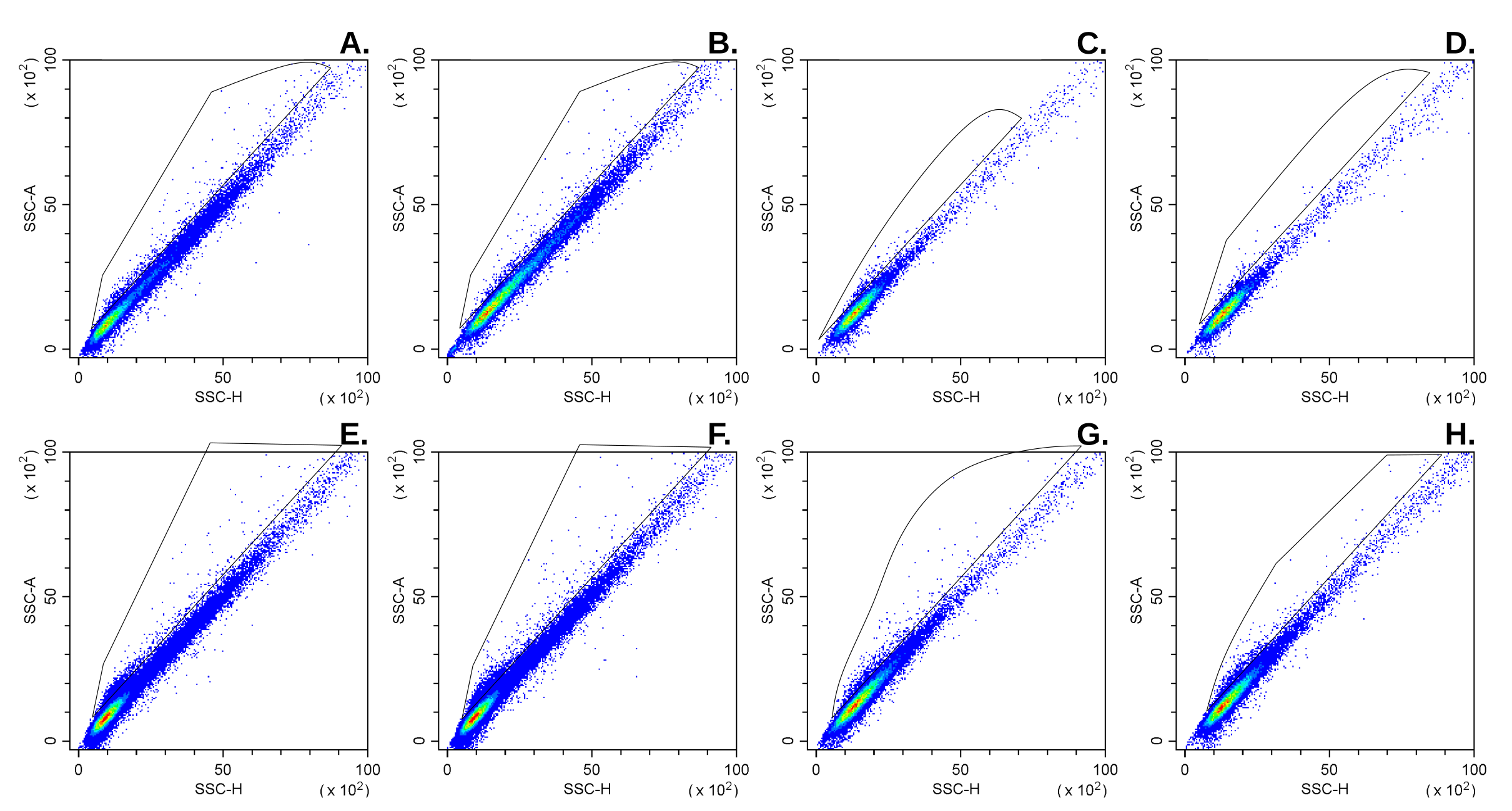

**Figure S8**: Representative images showing scatter plots of the side scatter height (SSC-H) versus the area (SSC-A) of *N. moscoviensis* cells quantified by flow cytometry. The color scale reflects the amount of cells measured, with red representing the largest and blue the smallest numbers. Very few cell doublets or multiplets were observed. Cells were retrieved from **A, B)** incubation with nitrite after 22 h; **C, D)** incubation with formate after of 22 h; **E, F)** incubation with nitrite after 166 h; **G, H)** incubation with formate after 166 h. Multiplets are indicated by black boxes. Data from two biological replicates per incubation condition are shown.

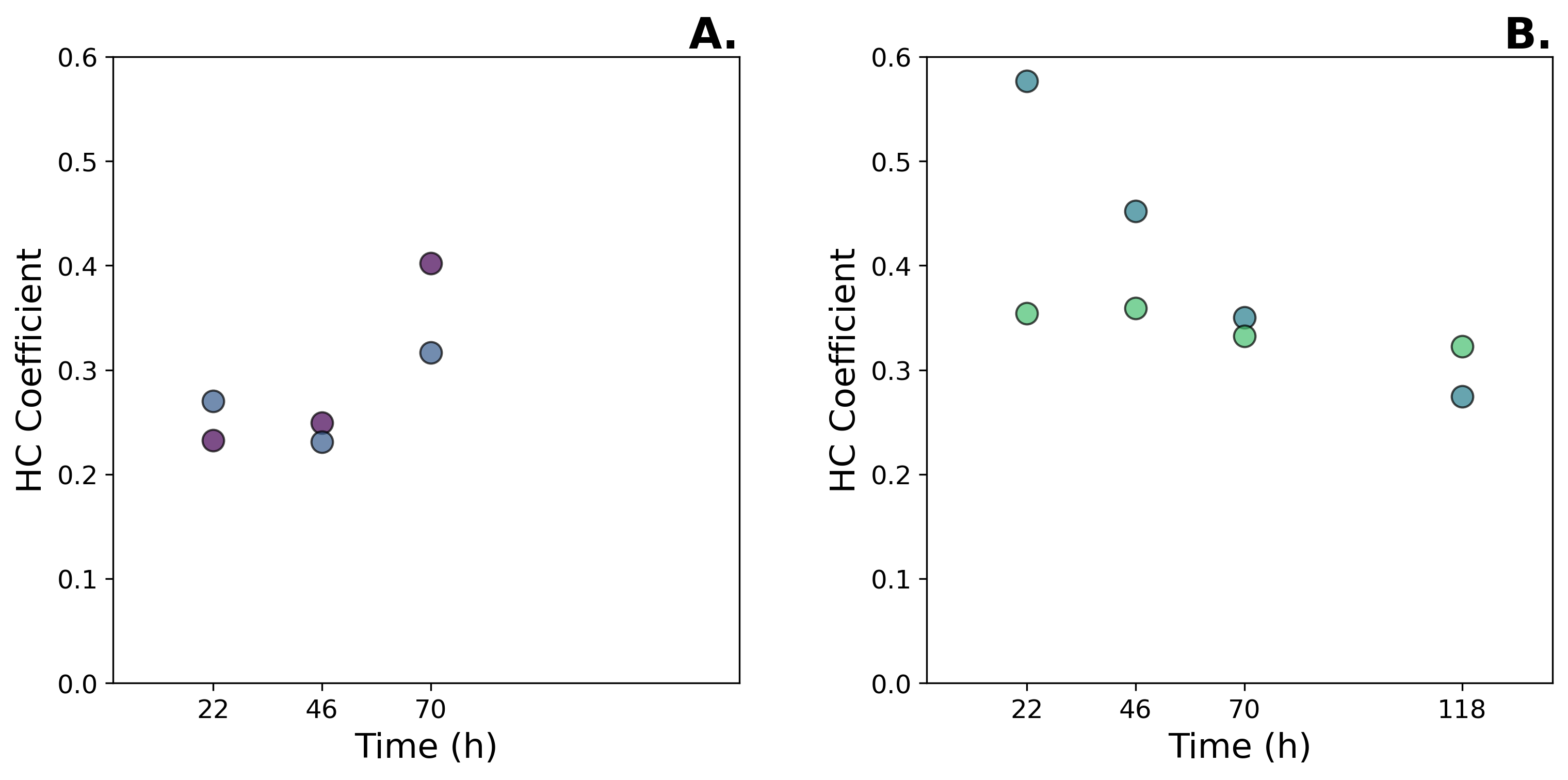

**Figure S9**: The dynamics of anabolic heterogeneity in *N. moscoviensis* cultures as a function of time as determined by the heterogeneity coefficient for cells incubated with **A)** nitrite or **B)** formate as the substrate.

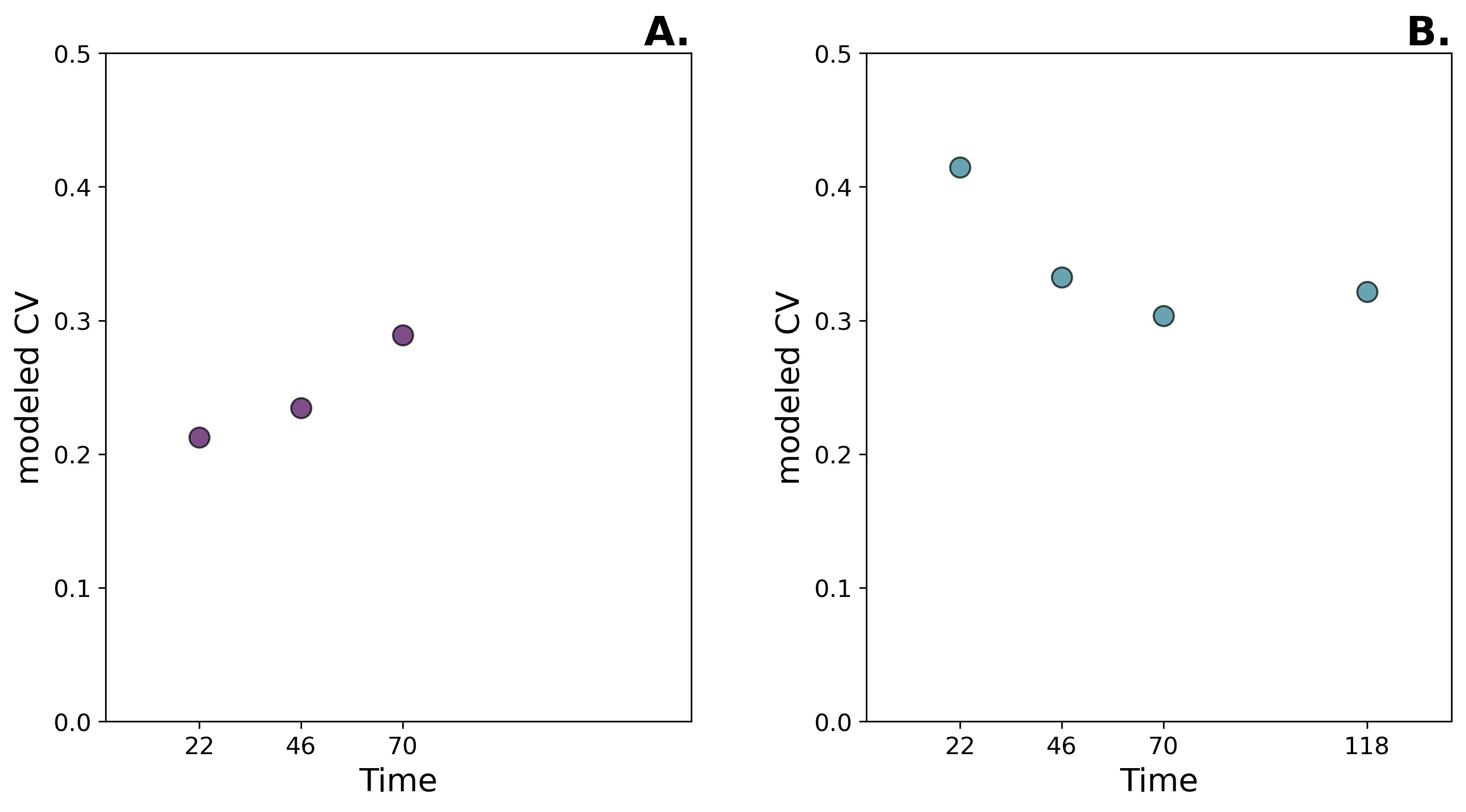

**Figure S10**: The modeled coefficient of variation for single-cell k_[heme_ *_c_*_]_ values in *N. moscoviensis* cultures as a function of time using output from the generalized least squares model (see Supplementary Information). Plots show the dynamics of anabolic heterogeneity for cells incubated with **A)** nitrite or **B)** formate as the substrate.

**Supplementary Table 1.** ^13^C content of *N. inopinata* cells as measured by NanoSIMS analysis. The cells were incubated in media with different at% ^13^C. The last column shows the numbers of cells analyzed.

|  | NanoSIMS ^13^C measurements (at%) | | | |
| --- | --- | --- | --- | --- |
| **Medium ^13^C (at%)** | **Mean** | **SD** | **Median** | **Depletion** |
| 1.1 | 1.09 | 0.01 | 1.09 | 0.91 |
| 9.2 | 8.32 | 0.35 | 8.41 | 0.88 |
| 45.5 | 40.82 | 2.08 | 40.65 | 4.68 |
| 89.2 | 86.94 | 2.92 | 87.7 | 2.26 |

**Supplementary Table S2:** Different metrics of anabolic heterogeneity in the analyzed *N. moscoviensis* populations per treatment, timepoint, and replicate. HC: heterogeneity coefficient. Modeled CV: modeled coefficient of variation.

| **Treatment** | **Time (h)** | **replicate** | **Gini coefficient** | **HC** | **Modeled CV** |
| --- | --- | --- | --- | --- | --- |
| Nitrite | 22 | 1 | 0.102 | 0.233 | 0.212 |
|  |  | 2 | 0.127 | 0.270 |  |
|  | 46 | 1 | 0.134 | 0.249 | 0.234 |
|  |  | 2 | 0.123 | 0.231 |  |
|  | 70 | 1 | 0.175 | 0.402 | 0.289 |
|  |  | 2 | 0.151 | 0.316 |  |
| Formate | 22 | 1 | 0.244 | 0.577 | 0.415 |
|  |  | 2 | 0.219 | 0.354 |  |
|  | 46 | 1 | 0.165 | 0.452 | 0.332 |
|  |  | 2 | 0.195 | 0.359 |  |
|  | 70 | 1 | 0.174 | 0.350 | 0.304 |
|  |  | 2 | 0.168 | 0.332 |  |
|  | 118 | 1 | 0.149 | 0.274 | 0.321 |
|  |  | 2 | 0.193 | 0.322 |  |
