## Supplementary methods & Fig. S11-S16 for "Quantitative Single-Cell Stable Isotope Probing of microorganisms using Heme *c*-Based Resonance Raman Microspectroscopy"

Supplementary Information

### 1 Statistical analysis

To assess the variance between the nitrite and formate incubations of *N. moscoviensis*, and to check if there is a significant difference between the heme *c* based apparant carbon assimilation rates ($k_{[\text{heme } c]}$) measured at the different time points, a mixed effect model was built. This was done because the data showed non-normal distributions, variances were unequal, and measurements were not independent from each other. We could not treat each single-cell analysis as an independent observation; cells retrieved from the same bottle at the same time point were not independent measurements, and neither were cells retrieved from the same bottle at different time points.

A mixed model allowed us to distinguish between what we wanted to investigate (the effect of time and treatment), but included an investigation into the effects of a random component and/or allowed for the implementation of a variable variance structure (Zuur et al. 2009). To gradually build the model, the R package nlme (Pinheiro et al. 2026) was used. Here we outline the step-by-step selection process to get to a model that best fitted the variance, along with the resulting figures and the code whereas the biological significance of these data is discussed in the main text. The description starts with data exploration followed by the actual data analysis using a step-up approach (Zuur et al. 2009).

Because of the uneven experiment design (three timepoints for the nitrite incubation, four timepoints for the formate incubation), an extra column was added to the dataframe that incorporates the treatment x time effect.

#### 1.1 Data exploration

##### 1.1.1 Check for outliers

In order to check for outliers, a Cleveland dotplot was produced, which also indicated the spread of the data. Each row of dots was a combination of incubation bottle and timepoint.

The dotplots showed a different spread between the different replicates at the different timepoint, which appeared to correspond mainly with the treatment. The incubations with nitrite (RM-01 and RM-03) showed a higher $k_{[\text{heme } c]}$ and a higher spread when compared to the incubations with formate (RM-07 and

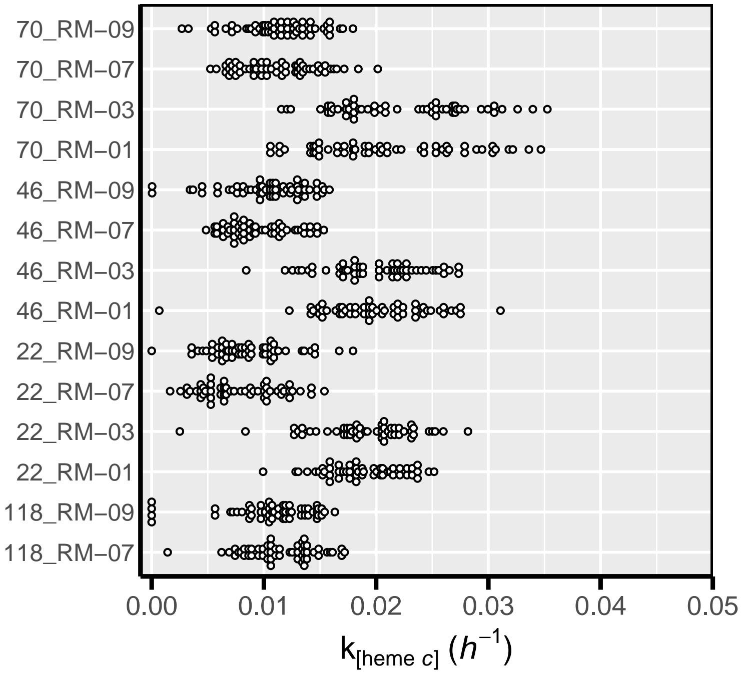

Figure S11: Cleveland dot plots grouped per replicate, timepoint, and treatment. Numbers before the RM identifiers are hours of incubation. RM-01 and RM-03 represent biological duplicates that were incubated with nitrite, whereas RM-07 and RM-09 represent biological duplicates that were incubated with formate.

RM-09), which hinted towards heteroscedacity (unequal variances). No outliers were removed. Numbers before the RM identifiers are hours of incubation. RM-01 and RM-03, and RM-07 and RM-09 are biological duplicates.

#### 1.1.2 Homogeneity of variance

Subsequently, we assessed whether or not the variance was homogeneous. The $k_{[\text{heme } c]}$ was grouped per timepoint within each replicate in boxplots. Since two of the replicates were biological duplicates, the replicates were grouped according to their labelling period (Figure S12). The boxplots indicate a diffferent variation between the treatments (nitrite and formate) and between some of the timepoints (e.g., nitrite at 22h vs nitrite at 70h). Boxplots of the fitted values versus the residuals (Figure S13) values confirmed this observation.

In conclusion, variances were unequal for both treatments (formate, nitrite) and for time.

#### 1.1.3 Normal Distribution

None of the data grouped per treatment and time showed a normal distribution, which was not problematic in the context of a mixed model (Zuur et al. 2009). None of the treatments contained clearly inactive and active subpopulations.

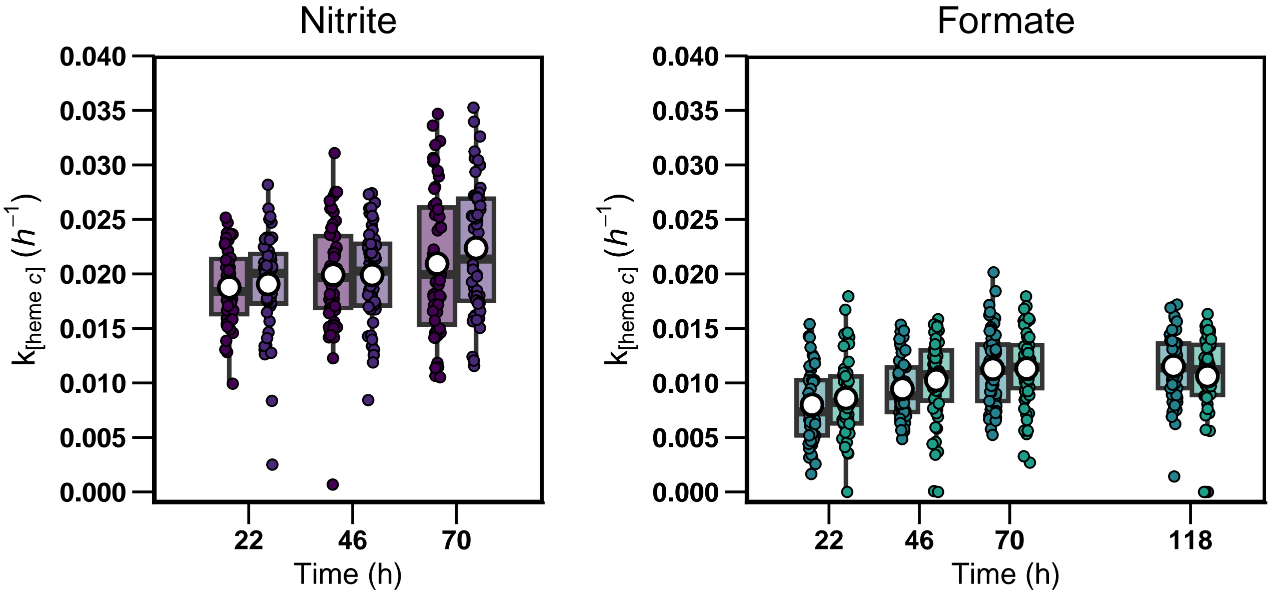

Figure S12: Boxplots of $k_{[hemec]}$ of *N. moscoviensis* in (A) the nitrite incubation and (B) the formate incubation. Each data point represents the heme *c*-based apparent carbon assimilation rates within an individual cell. White circles and horizontal lines show the mean and median rates, respectively.

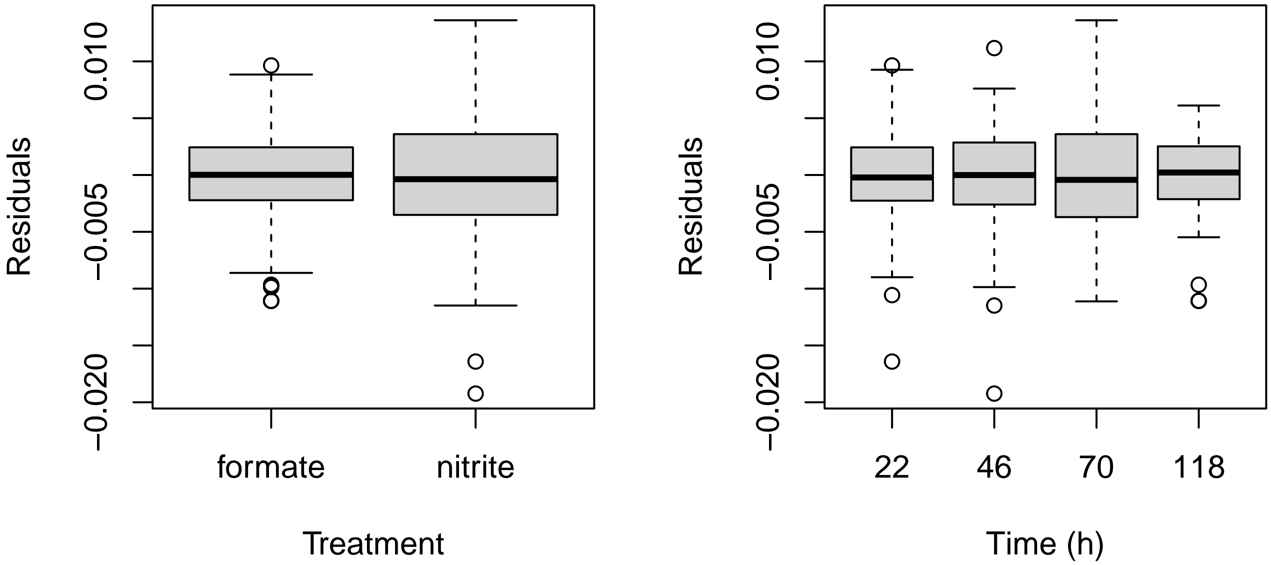

Figure S13: Boxplots of the fitted $k_{[hemec]}$ values versus the residuals grouped per (A) treatment and (B) timepoint

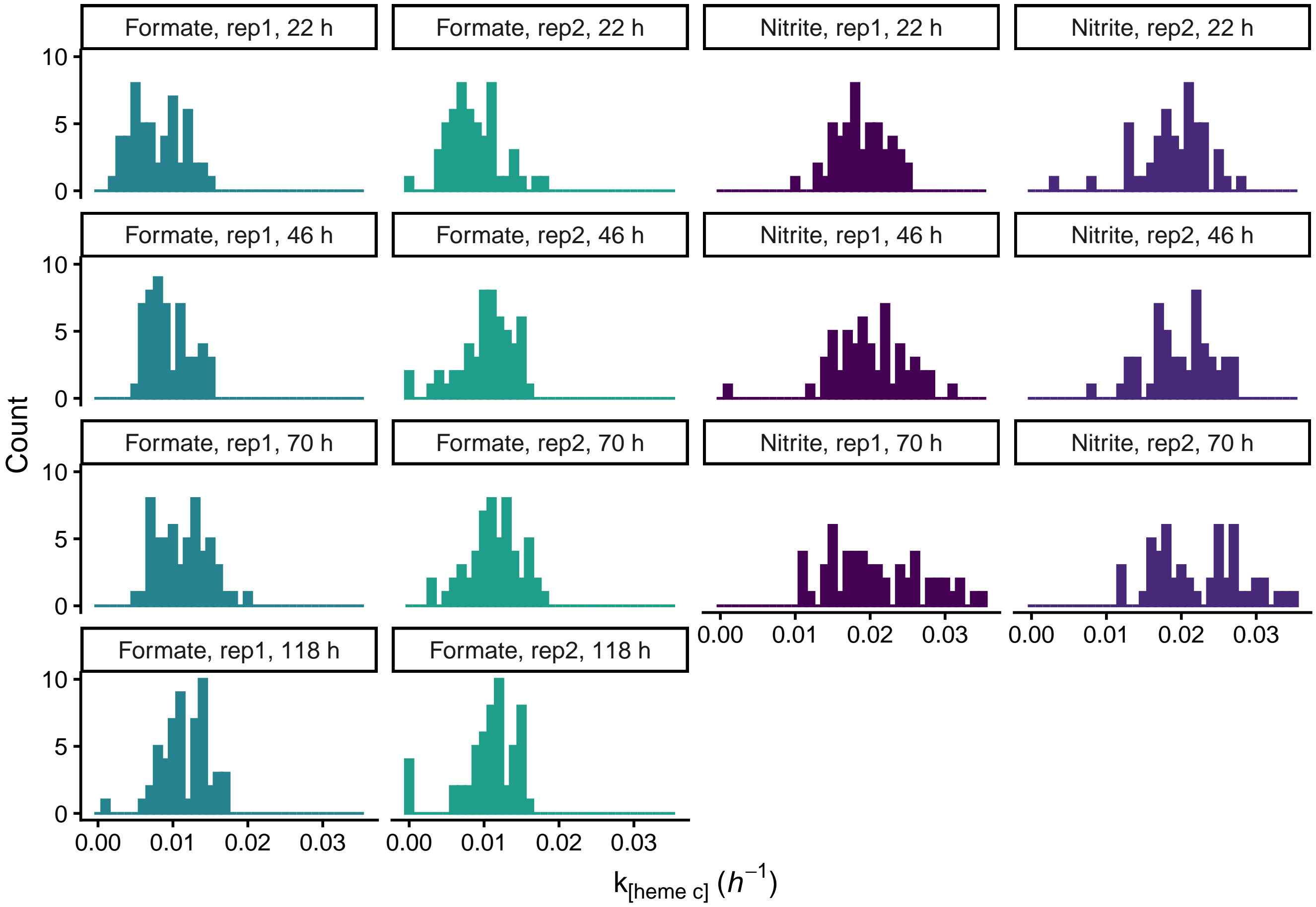

Figure S14: Histograms of the $k_{[heme c]}$ values. Each bin had a size of 0.001 $h^{-1}$. Distributions were split out per treatment, replicate, and timepoint. The data displayed a non-normal distribution

### 1.2 Selection the most suitable model

A mixed model can include fixed and random components, but once it includes random components, it is referred to as a linear mixed model (Zuur et al. 2009). Here, a generalized least squares (GLS) model was built first, which only included the fixed components. Their interaction was excluded because there were three levels of time in the nitrite incubation (22h, 46h, 70h), and four in the formate incubation (22h, 46h, 70h, 118h). Adaptation of this model determined the optimal random structure and the optimal variance structure. Afterwards, the importance of each fixed component and its interactions was determined.

Models were compared using the Akaike Information criterium (AIC), which is a measurement of both the model fit and the model complexity, and quantifies the relative proximity to reality amongst different models. The lower the AIC, the better the fit of the model (Zuur et al. (2009)).

The model selection, which is used to investigate the effect of the treatment and time on $k_{[\text{heme } c]}$, starts with a GLS that only included fixed effects, in this case treatment, time, and the interaction between treatment and time.

#### 1.2.1 A simple starting model

Because of the uneven experiment design (three timepoints for the nitrite incubation, four timepoints for the formate incubation), an extra column termed “group” was added to the dataframe that incorporates the treatment x timepoint effect. To predict $k_{[\text{heme } c]}$ as a function of group, a generalized least squares linear model (A0) was chosen as a starting model.

```
A0 <- gls(C_assimilation_rate ~ group, data = df4)
```

#### 1.2.2 The ideal random structure

To asses whether the model could be improved by adding a random structure, the GLS model (A0) was compared with a linear mixed model (B0) that included the replicate bottle as a random component. Note that each treatment had a replicate bottle, and samples were retrieved from each of these bottles at the different timepoints. So in total, there were four replicates.

```
B0 <- lme(C_assimilation_rate ~ group, data = df4, method = "REML", random = ~1 | replicate)
```

Table S3: Akaike Information Criterion values and degrees of freedom from models A0 and B0

| | degrees of freedom | AIC |
|---|:---:|:---:|
| A0 | 8 | -6015 |
| B0 | 9 | -6013 |

To assess which model gave the better fit, the GLS model (A0) was compored to the linear mixed model that included a random structure (B0). This was done by comparing the Akaike Information Criterion (AIC), which weights both the model fit and complexity in a single metric. The AIC of model A0 (-6015) is lower than the AIC for model B0 (-6013). Therefore, we continued without any random effects to look for the ideal variance structure.

#### 1.2.3 The ideal variance structure

The boxplots (Figure S13) indicated that the variance was unequal between the treatments and between the different timepoints. Therefore, three competing models (C1 to C3) were built that allowed variance to to vary as a function of these fixed variables:

1. Variance is variable between the two treatments
2. Variance is variable between the different time points
3. Variance is variable between each combination of treatment and time points, which would allow for six different variances.

These models were compared against the GLS model (A0) using the AIC.

```r
vs1 <- varIdent(form= ~ 1|treatment)
vs2 <- varIdent(form = ~1|time)
vs3 <- varIdent(form = ~1|group)

C1 <- gls(
  C_assimilation_rate ~ 1 + group, data = df4, weights = vs1, method = "REML")

C2 <- gls(
  C_assimilation_rate ~ 1 + group, data = df4, weights = vs2, method = "REML")

C3 <- gls(
  C_assimilation_rate ~ 1 + group, data = df4, weights = vs3, method = "REML")
```

Table S4: Comparison between the models A0, C1, C2, and C3

| | Degrees of freedom | AIC |
|---|---|---|
| A0 | 8 | -6015 |
| C1 | 9 | -6071 |
| C2 | 11 | -6036 |
| C3 | 14 | -6083 |

Including a variance term improved the model. The AIC was lowest for the model that uses one variance term per combination of treatment and time (C3; AUC = -6083). To check whether the model had improved significantly, the model without a variance structure (A0) was compared to the multiple variance model with the lowest AIC (C3). The models were compared by an ANOVA, and the likelihood ratio (L.Ratio) and p-value were used to assess the significance of the model improvement.

Table S5: Comparison between model A0 and C3

| Model | df | AIC | logLik | Test | L.Ratio | p-value |
|---|---|---|---|---|---|---|
| 1 | 8 | -6015 | 3016 | | NA | NA |
| 2 | 14 | -6083 | 3055 | 1 vs 2 | 80 | 4.23092e-15 |

The model without a variance structure (A0) was significantly improved by introducing a multiple variance structure as shown by the log likelihood ratio (L.ratio = 79.6). The p-value needed to be corrected because we were “testing on the boundary”. This correction consisted of dividing the p-value obtained from the $\chi^2$ distribution by two, following the approach for variance-component testing (Zuur et al. 2009). After this p-correction, the difference between the two models was still significant ($p < 0.00001$).

#### 1.2.4 The ideal fixed effect structure

Since the addition of a random component had not improved the model, and since the inclusion of a fixed variance structure did improve the model, we continued with this model (C3) to find the ideal fixed effects structure. That means, to find the optimal model in terms of the explanatory variables treatment and timepoint. The “ML” method was chosen to compare log likelihood ratios (Zuur et al. (2009)).

To assess the best fixed structure, we did not include the interaction component at first (D0). Then each term was subsequently dropped (D1 and D2) and all models were compared to the model with all fixed effects.

```r
C3 <- gls(
  C_assimilation_rate ~ 1 + group, data = df4, weights = vs3, method = "ML")

D0 <- gls(
  C_assimilation_rate ~ 1 + treatment+time, data = df4, weights = vs3, method = "ML")

D1 <- gls(
  C_assimilation_rate ~ 1 + treatment, data = df4, weights = vs3, method = "ML")

D2 <- gls(
  C_assimilation_rate ~ 1 + time, data = df4, weights = vs3, method = "ML")
```

Table S6: Comparison between models C3, D0, D1, and D2

| | degrees of freedom | AIC |
|---|---|---|
| C3 | 14 | -6180 |
| D0 | 12 | -6183 |
| D1 | 9 | -6129 |
| D2 | 11 | -5669 |

The model that included both treatment and timepoint had the lowest AIC (D0: -6183), but that value was only slightly lower that the AIC that included the interaction too (C3; -6180). To assess the significance of each term, the model with all fixed terms included (C3) was compared to the model without the interaction (D0), without the labeling period component (D1), and the model without treatment (D2).

Table S7: Comparison between model C3 and D0

| Model | df | AIC | logLik | Test | L.Ratio | p-value |
|---|---|---|---|---|---|---|
| 1 | 14 | -6180 | 3104 | | NA | NA |
| 2 | 12 | -6183 | 3104 | 1 vs 2 | 1 | 0.745 |

Excluding the interaction term did not significantly improve the model (L.Ratio = 1, $p = 0.745$). However, we kept it in, because it facilitated the interpretation with the uneven experimental design.

Inspection of the residuals showed that the variances between treatements were now equal. The residuals of time points 22 h, 46 h, and 70 h were also equal, whereas the modeled variances of the timepoint at 118 h were lower (Figure S15) due to the unbalanced design. Therefore, the model was considered to be valid.

### 1.3 Model output

The best model included both fixed effect “treatment” and “timepoint”, as well as their interaction, had no random structure (i.e, it was not a mixed model) and the variance was allowed to vary between each combination of treatment and timepoint (i.e. a random variance structure).

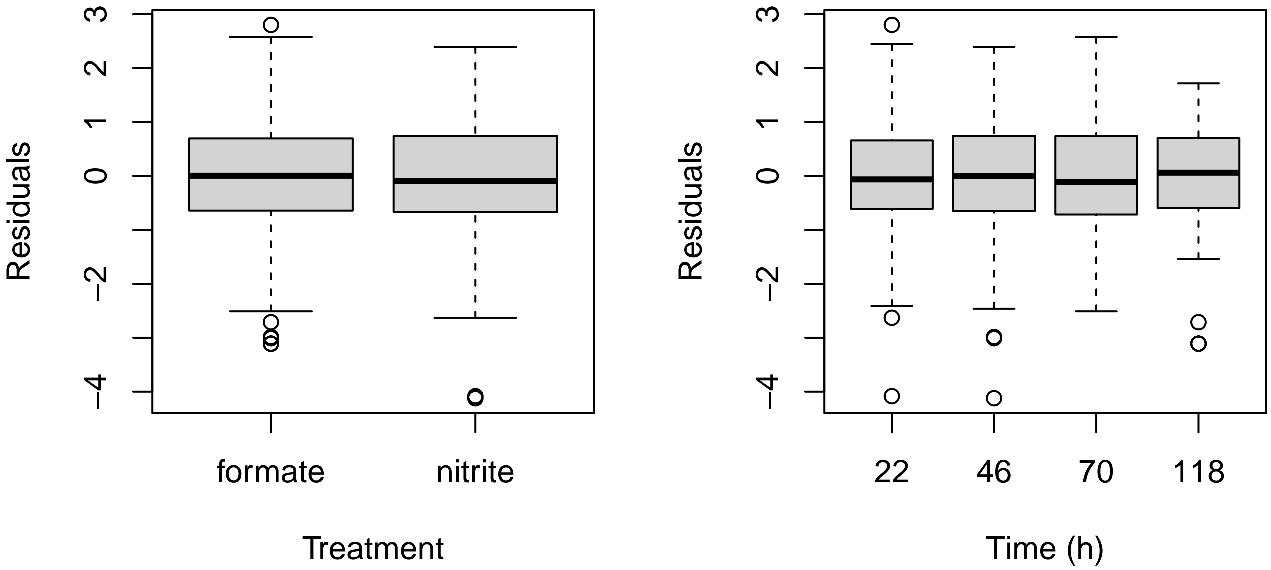

Figure S15: Boxplots of the modeled fitted values versus the residuals grouped per (A) treatment and (B) time period

This model was used to investigate which biologically relevant groups (i.e., combinations of treatment and time periods) could considered to be statistically different. To avoid family-wise error rates while retaining sufficient statistical power, the Holm p-adjustment was used (Holm 1979). A difference was considered significant if $p < 0.01$.

Table S8: Pairwise comparisons between all the different combinations. SE = Standard Error, df = degrees of freedom.

| Comparison | Estimate | SE | df | p.value |
|---|---|---|---|---|
| formate.22 - nitrite.22 | -0.0106 | 0.000519 | 195 | 0.00000 |
| formate.22 - formate.46 | -0.0016 | 0.000457 | 214 | 0.00448 |
| formate.22 - nitrite.46 | -0.0116 | 0.000561 | 194 | 0.00000 |
| formate.22 - formate.70 | -0.0030 | 0.000463 | 218 | 0.00000 |
| formate.22 - nitrite.70 | -0.0133 | 0.000690 | 165 | 0.00000 |
| formate.22 - formate.118 | -0.0028 | 0.000475 | 215 | 0.00000 |
| nitrite.22 - formate.46 | 0.0091 | 0.000507 | 192 | 0.00000 |
| nitrite.22 - nitrite.46 | -0.0010 | 0.000602 | 205 | 0.20428 |
| nitrite.22 - formate.70 | 0.0076 | 0.000512 | 197 | 0.00000 |
| nitrite.22 - nitrite.70 | -0.0027 | 0.000724 | 181 | 0.00168 |
| nitrite.22 - formate.118 | 0.0078 | 0.000523 | 202 | 0.00000 |
| formate.46 - nitrite.46 | -0.0100 | 0.000550 | 190 | 0.00000 |
| formate.46 - formate.70 | -0.0014 | 0.000450 | 220 | 0.00807 |
| formate.46 - nitrite.70 | -0.0118 | 0.000681 | 160 | 0.00000 |
| formate.46 - formate.118 | -0.0012 | 0.000462 | 215 | 0.03785 |
| nitrite.46 - formate.70 | 0.0086 | 0.000555 | 194 | 0.00000 |
| nitrite.46 - nitrite.70 | -0.0017 | 0.000754 | 196 | 0.06977 |
| nitrite.46 - formate.118 | 0.0088 | 0.000565 | 197 | 0.00000 |
| formate.70 - nitrite.70 | -0.0103 | 0.000685 | 163 | 0.00000 |
| formate.70 - formate.118 | 0.0002 | 0.000468 | 219 | 0.62863 |
| nitrite.70 - formate.118 | 0.0106 | 0.000693 | 167 | 0.00000 |

Table S9: Model-adjusted means with residual standard error and coefficient of variation by group. SE = Standard Error, residual SD = estimated standard deviation within each group, CV = coeffient of variation

| Treatment | Time (h) | predicted mean | SE | residual SD | CV |
|---|---|---|---|---|---|
| formate | 22 | 0.00830 | 0.000333 | 0.00344 | 0.415 |
| formate | 46 | 0.00987 | 0.000314 | 0.00328 | 0.332 |
| formate | 70 | 0.01130 | 0.000323 | 0.00343 | 0.304 |
| formate | 118 | 0.01108 | 0.000340 | 0.00356 | 0.321 |
| nitrite | 22 | 0.01892 | 0.000398 | 0.00402 | 0.212 |
| nitrite | 46 | 0.01991 | 0.000451 | 0.00467 | 0.234 |
| nitrite | 70 | 0.02164 | 0.000605 | 0.00625 | 0.289 |

Inspection of the model showed the modeled values for the nitrite incubations at each point in time to be significantly higher than those for the formate incubations at the corresponding timepoints, which was also reflected in a high absolute t.ratio, which is defined as estimate/SE (Table S6, difference: $\sim 0.01$, $p < 0.0001$ for all comparisons).

For the nitrite incubations, there was no significant difference between the 22 h and the 46 h timepoints ($p = 0.2043$), and between the 46 h and 70 h timepoints ($p = 0.0698$). There was a significant difference between the 22 h and 70 h timepoints ($p = 0.0017$), where the modeled $k_{[\text{heme } c]}$ were higher after 70 h than after 22 h. For the formate incubations, the modeled values for $k_{[\text{heme } c]}$ increased as a function of time, but stabilized after 70 h. This was also shown by the pairwise comparisons, where there was a significant difference between the 22 h and the 46 h time point ($p = 0.0045$), between the 46 h and the 70 h time point (p = 0.0081), but not between the 70 h and the 118 h time point (p = 0.6286). The residual variance was consistent across time.

#### 1.3.1 modeled coefficient of variation as a quantification for anabolic heterogeneity

Since the coefficient of variation (CV) is a commonly used marked for anabolic heterogeneity, the coefficient of variation of the modeled values ($CV_{model}$) can also be considered a measure of the (modeled) anabolic heterogeneity. $CV_{model}$ was calculated as follows:

$$CV_{model} = \frac{\sigma_{\text{model}}}{\mu_{\text{model}}}$$

where $\sigma_{\text{model}}$ refers to the modeled standard deviation and $\mu_{\text{model}}$ refers to the modeled mean.

Overall, the $CV_{model}$ values showed that the anabolic heterogeneity was lower in the nitrite incubations than in the formate incubations. Furthermore, it showed an opposing trajectory between the two treatments (Fig. S16). For nitrite, it started low at 22 h ($CV_{model}$ = 0.212), but increased with time ($CV_{model}$ = 0. 234 at 46 h, $CV_{model}$ = 0.289 at 70 h). For the formate incubation, the variation started at a relatively high value ($CV_{model}$ = 0.415 at t = 22 h), and then decreased as a function of time ($CV_{model}$ = 0.332, at 46 h, $CV_{model}$ = 0. 343 at 70 h, and $CV_{model}$ = 0.321 at 118 h).

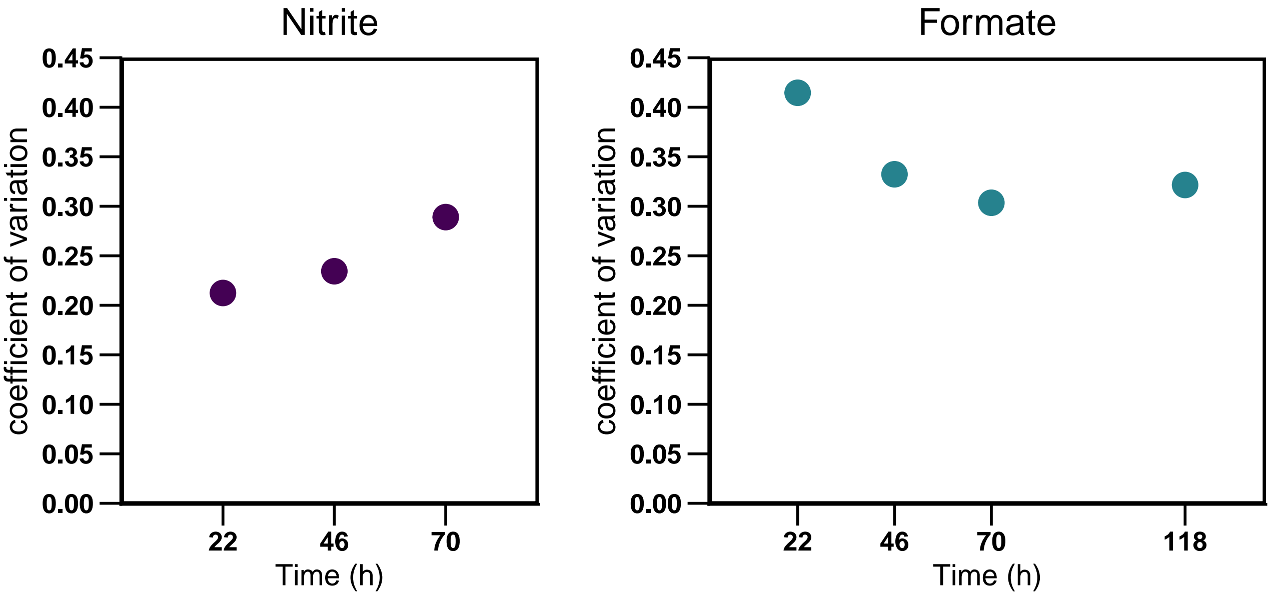

Figure S16: Modeled coefficients of variation in the (A) nitrite and (B) formate incubations

Holm, Sture. 1979. “A Simple Sequentially Rejective Multiple Test Procedure.” *Scandinavian Journal of Statistics* 6 (2): 65–70. http://www.jstor.org/stable/4615733.

Pinheiro, José, Douglas Bates, and R Core Team. 2026. *Nlme: Linear and Nonlinear Mixed Effects Models*. https://svn.r-project.org/R-packages/trunk/nlme/.

Zuur, Alain F., Elena N. Ieno, Neil Walker, Anatoly A. Saveliev, and Graham M. Smith. 2009. *Mixed Effects Models and Extensions in Ecology with R*. Statistics for Biology and Health. Springer New York. https://doi.org/10.1007/978-0-387-87458-6.
