## Supplementary material for "Quantitative Single-Cell Stable Isotope Probing of microorganisms using Heme *c*-Based Resonance Raman Microspectroscopy": Images that show the peak fitting on heme c peaks

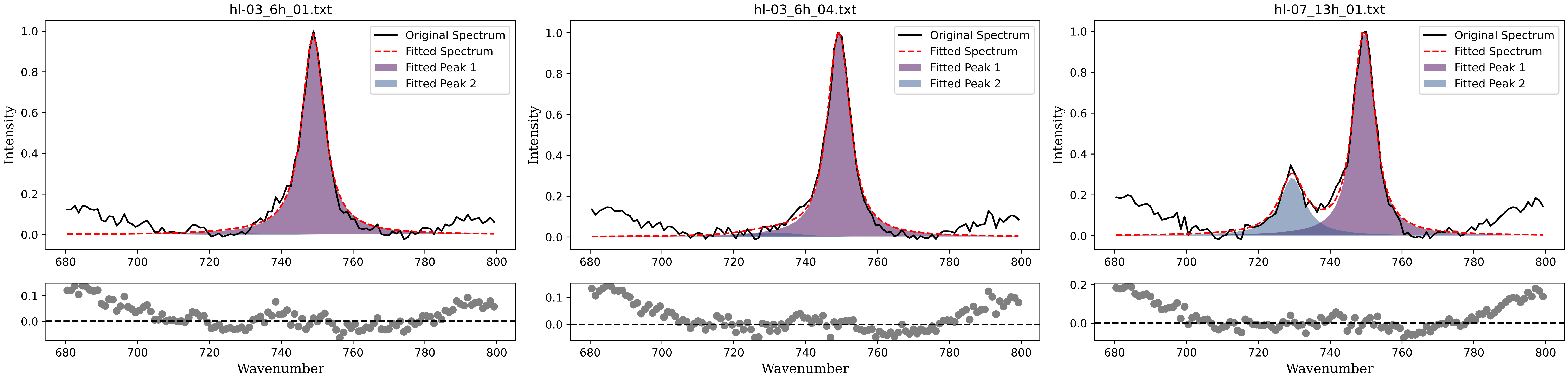

hl-03_6h_01.txt
Intensity
1.0
0.8
0.6
0.4
0.2
0.0
Original Spectrum
Fitted Spectrum
Fitted Peak 1
Fitted Peak 2
680 700 720 740 760 780 800
0.1
0.0
680 700 720 740 760 780 800
Wavenumber
hl-03_6h_04.txt
Intensity
1.0
0.8
0.6
0.4
0.2
0.0
Original Spectrum
Fitted Spectrum
Fitted Peak 1
Fitted Peak 2
680 700 720 740 760 780 800
0.1
0.0
680 700 720 740 760 780 800
Wavenumber
hl-07_13h_01.txt
Intensity
1.0
0.8
0.6
0.4
0.2
0.0
Original Spectrum
Fitted Spectrum
Fitted Peak 1
Fitted Peak 2
680 700 720 740 760 780 800
0.2
0.0
680 700 720 740 760 780 800
Wavenumber

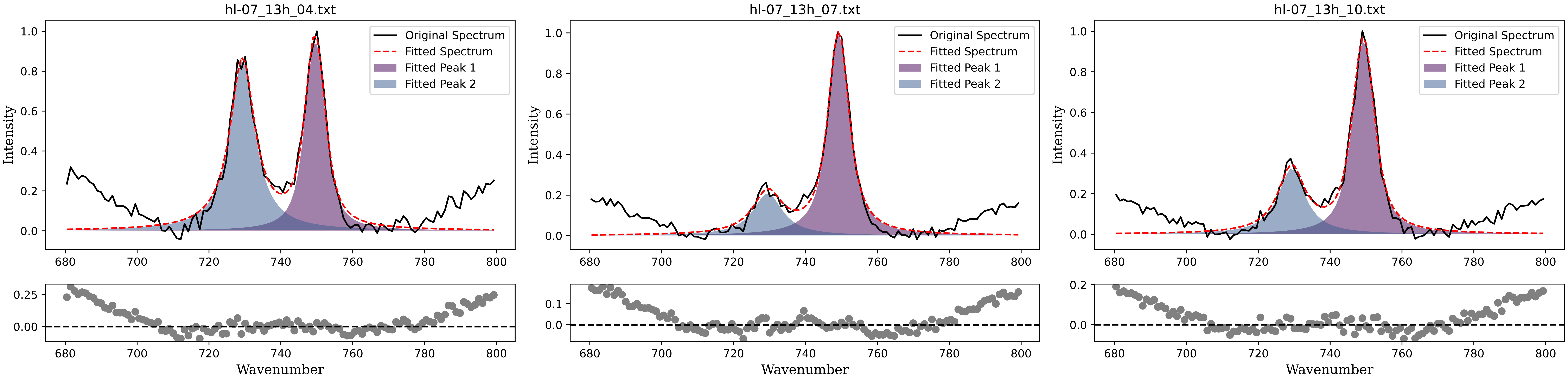

hl-07_13h_04.txt
Original Spectrum
Fitted Spectrum
Fitted Peak 1
Fitted Peak 2
Intensity
0.0 0.2 0.4 0.6 0.8 1.0
680 700 720 740 760 780 800
0.00 0.25
680 700 720 740 760 780 800
Wavenumber
hl-07_13h_07.txt
Original Spectrum
Fitted Spectrum
Fitted Peak 1
Fitted Peak 2
Intensity
0.0 0.2 0.4 0.6 0.8 1.0
680 700 720 740 760 780 800
0.0 0.1
680 700 720 740 760 780 800
Wavenumber
hl-07_13h_10.txt
Original Spectrum
Fitted Spectrum
Fitted Peak 1
Fitted Peak 2
Intensity
0.0 0.2 0.4 0.6 0.8 1.0
680 700 720 740 760 780 800
0.0 0.2
680 700 720 740 760 780 800
Wavenumber

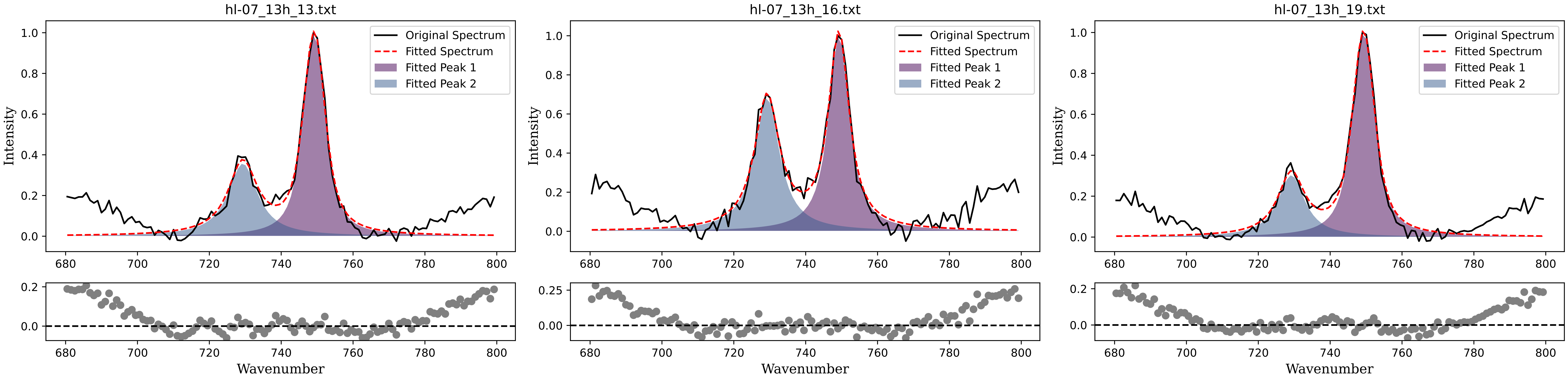

hl-07_13h_13.txt
Original Spectrum
Fitted Spectrum
Fitted Peak 1
Fitted Peak 2
Intensity
0.0
0.2
0.4
0.6
0.8
1.0
680
700
720
740
760
780
800
0.0
0.2
680
700
720
740
760
780
800
Wavenumber
hl-07_13h_16.txt
Original Spectrum
Fitted Spectrum
Fitted Peak 1
Fitted Peak 2
Intensity
0.0
0.2
0.4
0.6
0.8
1.0
680
700
720
740
760
780
800
0.00
0.25
680
700
720
740
760
780
800
Wavenumber
hl-07_13h_19.txt
Original Spectrum
Fitted Spectrum
Fitted Peak 1
Fitted Peak 2
Intensity
0.0
0.2
0.4
0.6
0.8
1.0
680
700
720
740
760
780
800
0.0
0.2
680
700
720
740
760
780
800
Wavenumber

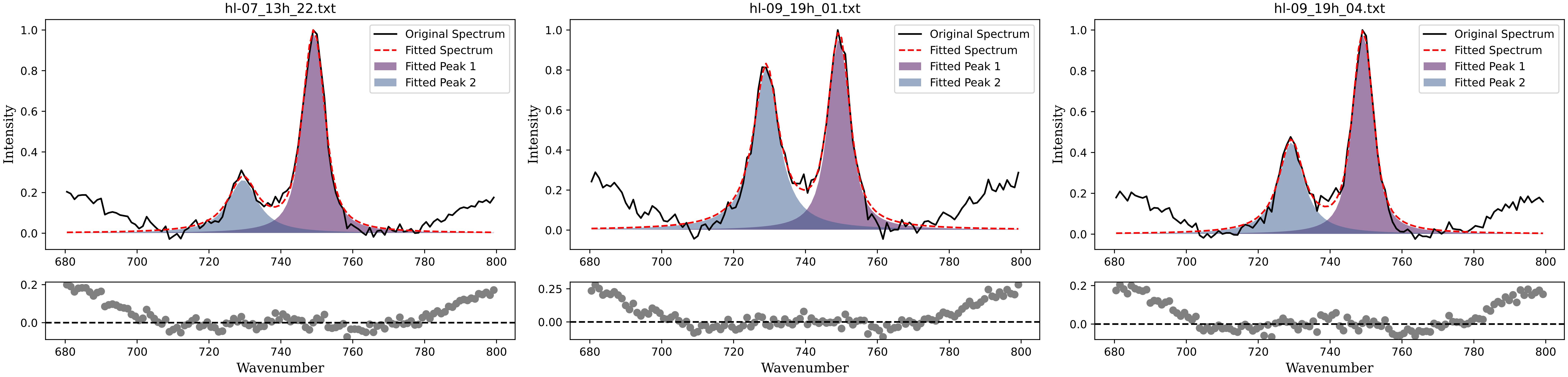

hl-07_13h_22.txt
Intensity
1.0
0.8
0.6
0.4
0.2
0.0
680 700 720 740 760 780 800
Original Spectrum
Fitted Spectrum
Fitted Peak 1
Fitted Peak 2
0.2
0.0
680 700 720 740 760 780 800
Wavenumber
hl-09_19h_01.txt
Intensity
1.0
0.8
0.6
0.4
0.2
0.0
680 700 720 740 760 780 800
Original Spectrum
Fitted Spectrum
Fitted Peak 1
Fitted Peak 2
0.25
0.00
680 700 720 740 760 780 800
Wavenumber
hl-09_19h_04.txt
Intensity
1.0
0.8
0.6
0.4
0.2
0.0
680 700 720 740 760 780 800
Original Spectrum
Fitted Spectrum
Fitted Peak 1
Fitted Peak 2
0.2
0.0
680 700 720 740 760 780 800
Wavenumber

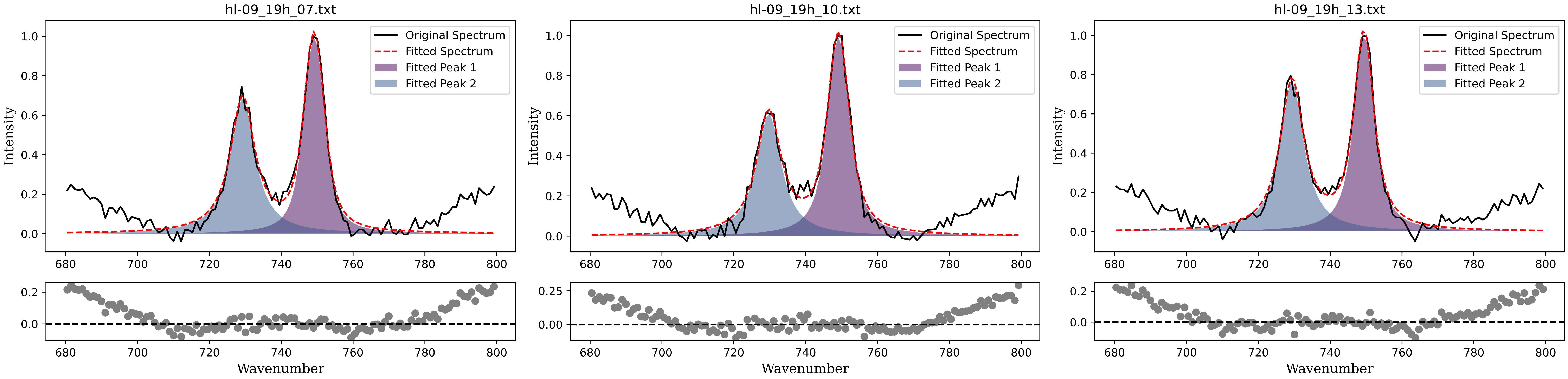

hl-09_19h_07.txt
Original Spectrum
Fitted Spectrum
Fitted Peak 1
Fitted Peak 2
Intensity
1.0
0.8
0.6
0.4
0.2
0.0
680 700 720 740 760 780 800
0.2
0.0
680 700 720 740 760 780 800
Wavenumber
hl-09_19h_10.txt
Original Spectrum
Fitted Spectrum
Fitted Peak 1
Fitted Peak 2
Intensity
1.0
0.8
0.6
0.4
0.2
0.0
680 700 720 740 760 780 800
0.25
0.00
680 700 720 740 760 780 800
Wavenumber
hl-09_19h_13.txt
Original Spectrum
Fitted Spectrum
Fitted Peak 1
Fitted Peak 2
Intensity
1.0
0.8
0.6
0.4
0.2
0.0
680 700 720 740 760 780 800
0.2
0.0
680 700 720 740 760 780 800
Wavenumber

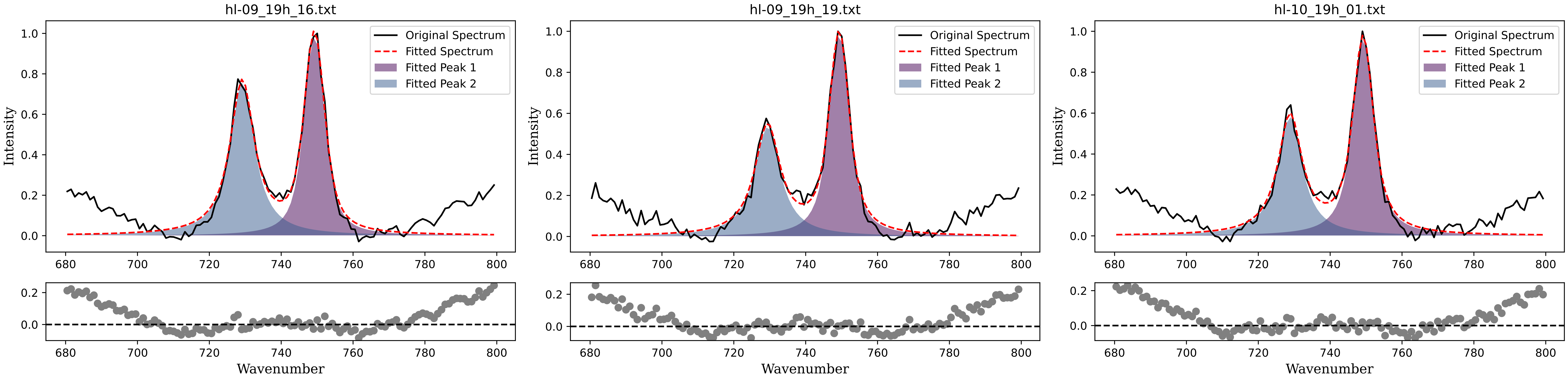

hl-09_19h_16.txt
Intensity
1.0
0.8
0.6
0.4
0.2
0.0
Original Spectrum
Fitted Spectrum
Fitted Peak 1
Fitted Peak 2
680 700 720 740 760 780 800
0.2
0.0
680 700 720 740 760 780 800
Wavenumber
hl-09_19h_19.txt
Intensity
1.0
0.8
0.6
0.4
0.2
0.0
Original Spectrum
Fitted Spectrum
Fitted Peak 1
Fitted Peak 2
680 700 720 740 760 780 800
0.2
0.0
680 700 720 740 760 780 800
Wavenumber
hl-10_19h_01.txt
Intensity
1.0
0.8
0.6
0.4
0.2
0.0
Original Spectrum
Fitted Spectrum
Fitted Peak 1
Fitted Peak 2
680 700 720 740 760 780 800
0.2
0.0
680 700 720 740 760 780 800
Wavenumber

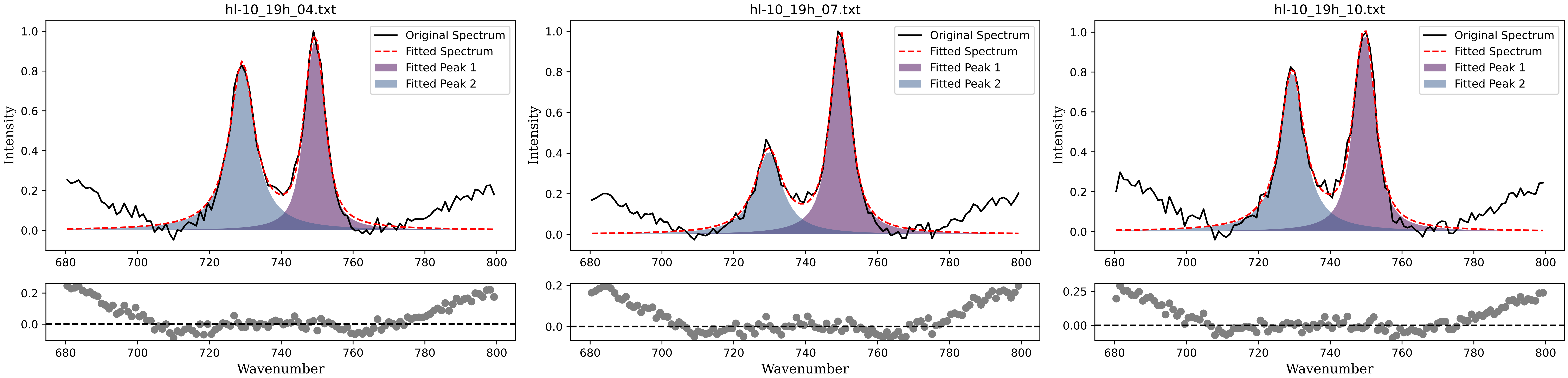

hl-10_19h_04.txt
Intensity
1.0
0.8
0.6
0.4
0.2
0.0
Original Spectrum
Fitted Spectrum
Fitted Peak 1
Fitted Peak 2
680 700 720 740 760 780 800
0.2
0.0
680 700 720 740 760 780 800
Wavenumber
hl-10_19h_07.txt
Intensity
1.0
0.8
0.6
0.4
0.2
0.0
Original Spectrum
Fitted Spectrum
Fitted Peak 1
Fitted Peak 2
680 700 720 740 760 780 800
0.2
0.0
680 700 720 740 760 780 800
Wavenumber
hl-10_19h_10.txt
Intensity
1.0
0.8
0.6
0.4
0.2
0.0
Original Spectrum
Fitted Spectrum
Fitted Peak 1
Fitted Peak 2
680 700 720 740 760 780 800
0.25
0.00
680 700 720 740 760 780 800
Wavenumber

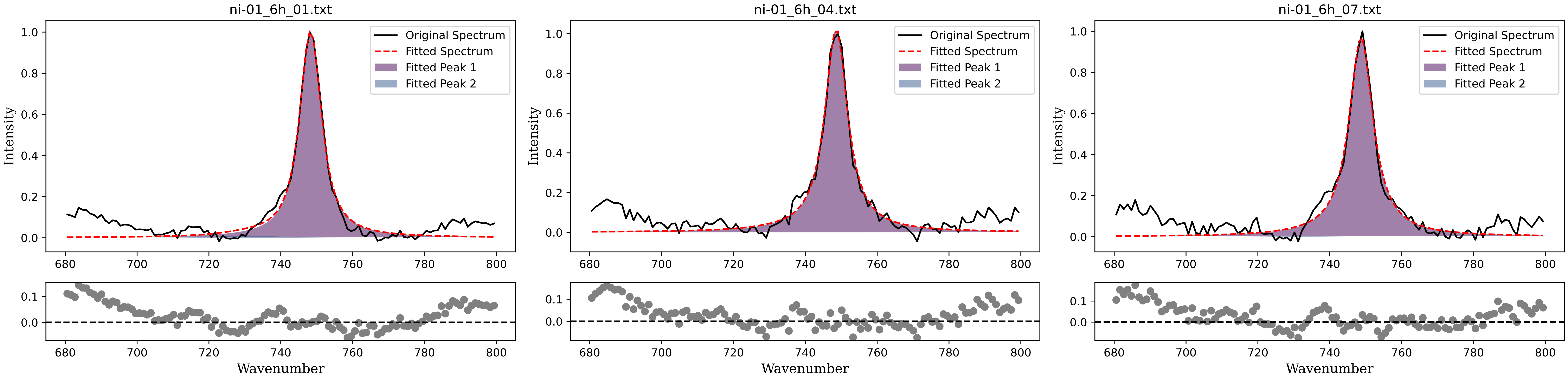

ni-01_6h_01.txt
Original Spectrum
Fitted Spectrum
Fitted Peak 1
Fitted Peak 2
Intensity
0.0 0.2 0.4 0.6 0.8 1.0
680 700 720 740 760 780 800
0.0 0.1
680 700 720 740 760 780 800
Wavenumber
ni-01_6h_04.txt
Original Spectrum
Fitted Spectrum
Fitted Peak 1
Fitted Peak 2
Intensity
0.0 0.2 0.4 0.6 0.8 1.0
680 700 720 740 760 780 800
0.0 0.1
680 700 720 740 760 780 800
Wavenumber
ni-01_6h_07.txt
Original Spectrum
Fitted Spectrum
Fitted Peak 1
Fitted Peak 2
Intensity
0.0 0.2 0.4 0.6 0.8 1.0
680 700 720 740 760 780 800
0.0 0.1
680 700 720 740 760 780 800
Wavenumber

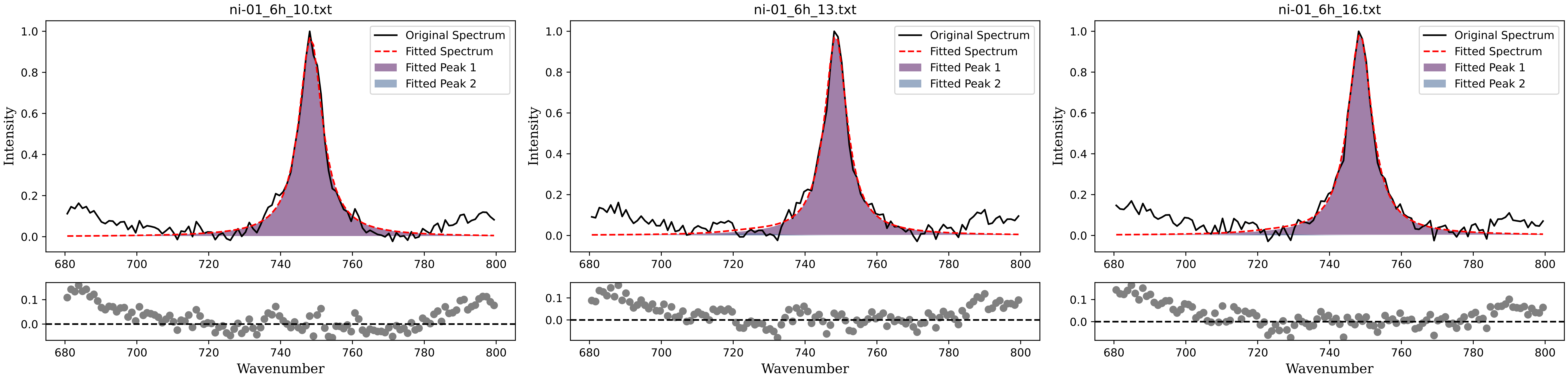

ni-01_6h_10.txt
Intensity
1.0
0.8
0.6
0.4
0.2
0.0
Original Spectrum
Fitted Spectrum
Fitted Peak 1
Fitted Peak 2
680 700 720 740 760 780 800
0.1
0.0
680 700 720 740 760 780 800
Wavenumber
ni-01_6h_13.txt
Intensity
1.0
0.8
0.6
0.4
0.2
0.0
Original Spectrum
Fitted Spectrum
Fitted Peak 1
Fitted Peak 2
680 700 720 740 760 780 800
0.1
0.0
680 700 720 740 760 780 800
Wavenumber
ni-01_6h_16.txt
Intensity
1.0
0.8
0.6
0.4
0.2
0.0
Original Spectrum
Fitted Spectrum
Fitted Peak 1
Fitted Peak 2
680 700 720 740 760 780 800
0.1
0.0
680 700 720 740 760 780 800
Wavenumber

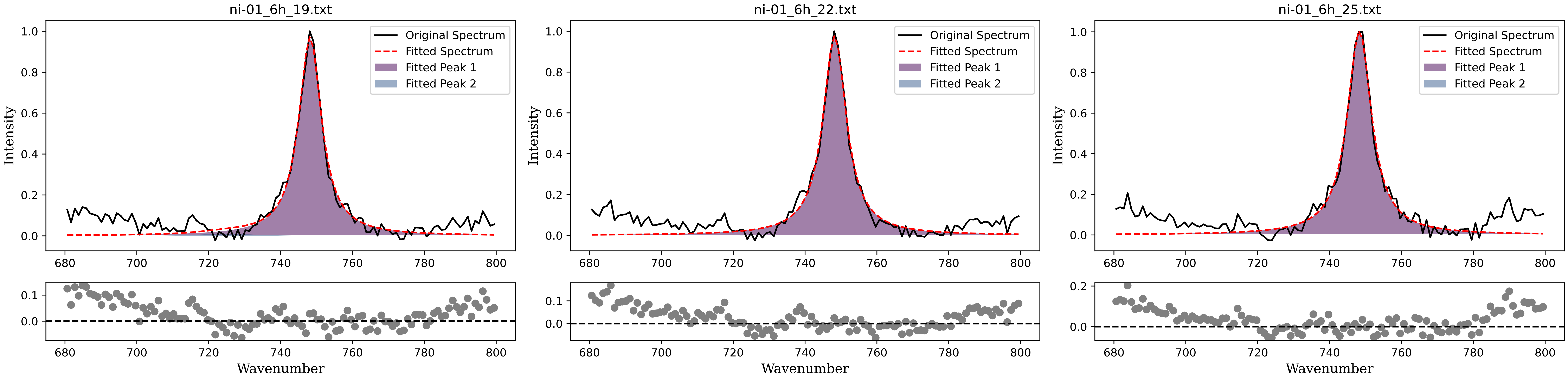

ni-01_6h_19.txt
Original Spectrum
Fitted Spectrum
Fitted Peak 1
Fitted Peak 2
Intensity
1.0
0.8
0.6
0.4
0.2
0.0
680 700 720 740 760 780 800
0.1
0.0
680 700 720 740 760 780 800
Wavenumber
ni-01_6h_22.txt
Original Spectrum
Fitted Spectrum
Fitted Peak 1
Fitted Peak 2
Intensity
1.0
0.8
0.6
0.4
0.2
0.0
680 700 720 740 760 780 800
0.1
0.0
680 700 720 740 760 780 800
Wavenumber
ni-01_6h_25.txt
Original Spectrum
Fitted Spectrum
Fitted Peak 1
Fitted Peak 2
Intensity
1.0
0.8
0.6
0.4
0.2
0.0
680 700 720 740 760 780 800
0.2
0.0
680 700 720 740 760 780 800
Wavenumber

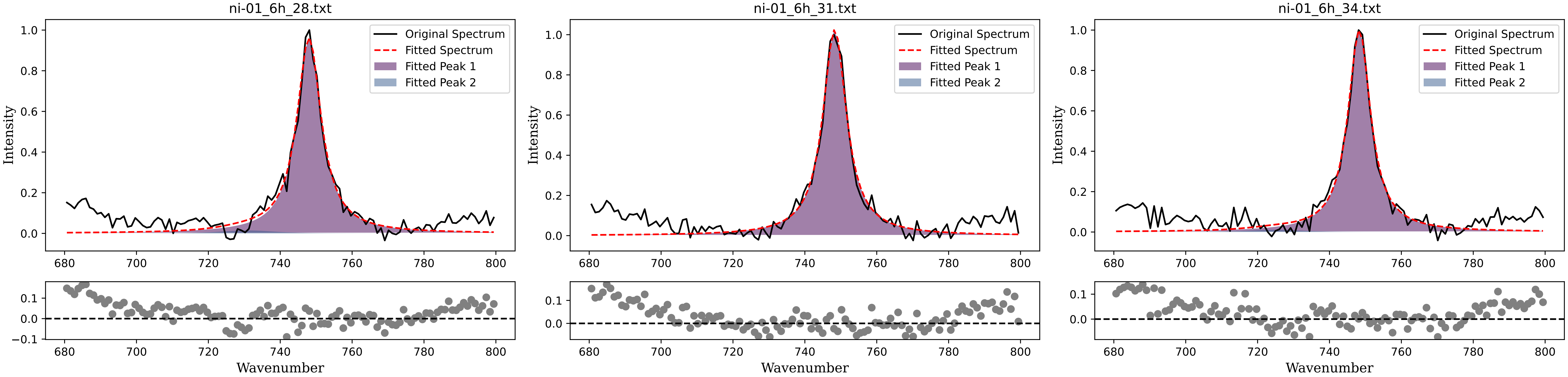

ni-01_6h_28.txt
Intensity
0.0 0.2 0.4 0.6 0.8 1.0
680 700 720 740 760 780 800
Original Spectrum
Fitted Spectrum
Fitted Peak 1
Fitted Peak 2
−0.1 0.0 0.1
680 700 720 740 760 780 800
Wavenumber
ni-01_6h_31.txt
Intensity
0.0 0.2 0.4 0.6 0.8 1.0
680 700 720 740 760 780 800
Original Spectrum
Fitted Spectrum
Fitted Peak 1
Fitted Peak 2
0.0 0.1
680 700 720 740 760 780 800
Wavenumber
ni-01_6h_34.txt
Intensity
0.0 0.2 0.4 0.6 0.8 1.0
680 700 720 740 760 780 800
Original Spectrum
Fitted Spectrum
Fitted Peak 1
Fitted Peak 2
0.0 0.1
680 700 720 740 760 780 800
Wavenumber

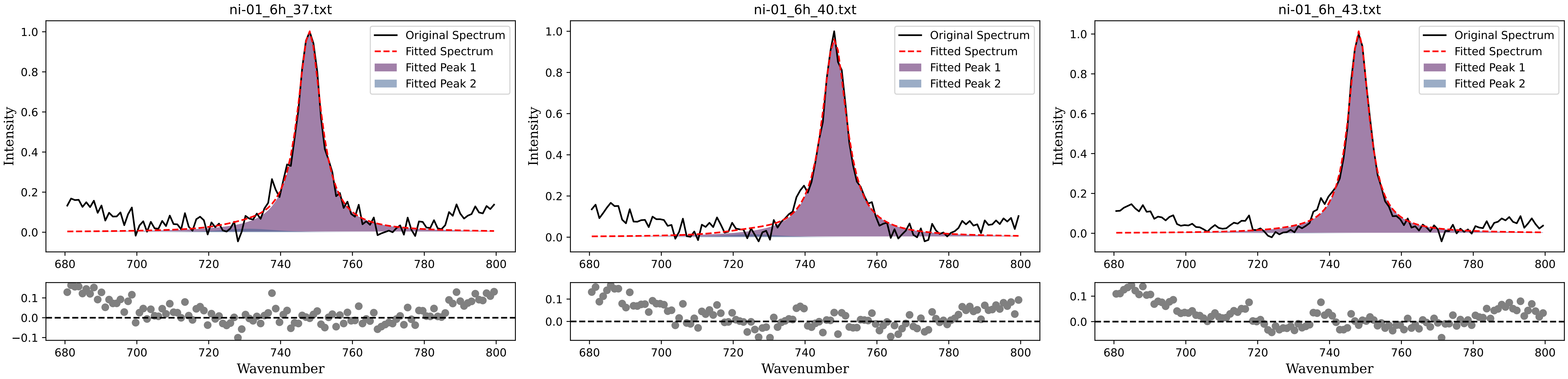

ni-01_6h_37.txt
Intensity
1.0
0.8
0.6
0.4
0.2
0.0
680 700 720 740 760 780 800
Original Spectrum
Fitted Spectrum
Fitted Peak 1
Fitted Peak 2
0.1
0.0
−0.1
680 700 720 740 760 780 800
Wavenumber
ni-01_6h_40.txt
Intensity
1.0
0.8
0.6
0.4
0.2
0.0
680 700 720 740 760 780 800
Original Spectrum
Fitted Spectrum
Fitted Peak 1
Fitted Peak 2
0.1
0.0
680 700 720 740 760 780 800
Wavenumber
ni-01_6h_43.txt
Intensity
1.0
0.8
0.6
0.4
0.2
0.0
680 700 720 740 760 780 800
Original Spectrum
Fitted Spectrum
Fitted Peak 1
Fitted Peak 2
0.1
0.0
680 700 720 740 760 780 800
Wavenumber

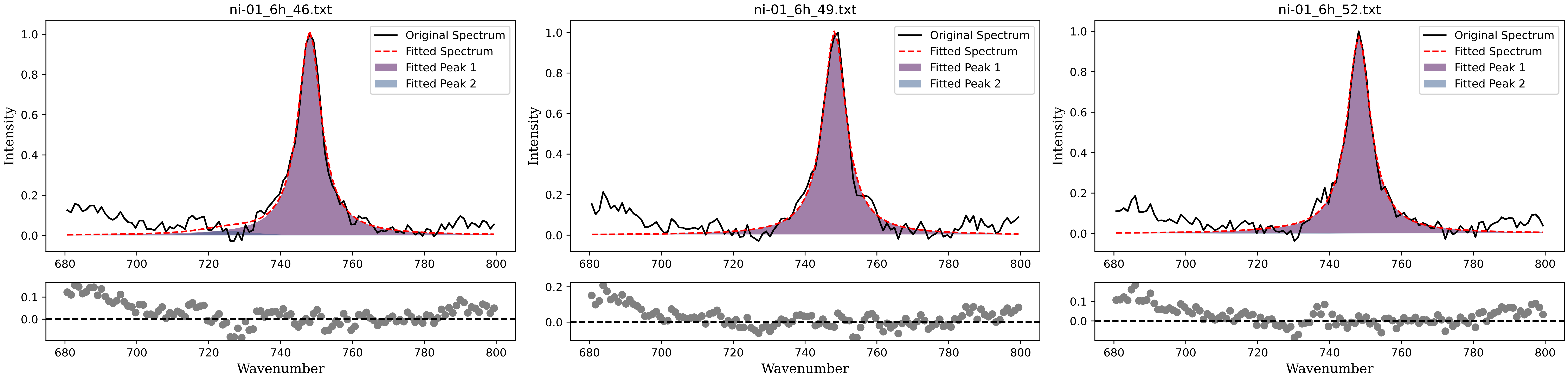

ni-01_6h_46.txt
Original Spectrum
Fitted Spectrum
Fitted Peak 1
Fitted Peak 2
Intensity
1.0
0.8
0.6
0.4
0.2
0.0
680 700 720 740 760 780 800
0.1
0.0
680 700 720 740 760 780 800
Wavenumber
ni-01_6h_49.txt
Original Spectrum
Fitted Spectrum
Fitted Peak 1
Fitted Peak 2
Intensity
1.0
0.8
0.6
0.4
0.2
0.0
680 700 720 740 760 780 800
0.2
0.0
680 700 720 740 760 780 800
Wavenumber
ni-01_6h_52.txt
Original Spectrum
Fitted Spectrum
Fitted Peak 1
Fitted Peak 2
Intensity
1.0
0.8
0.6
0.4
0.2
0.0
680 700 720 740 760 780 800
0.1
0.0
680 700 720 740 760 780 800
Wavenumber

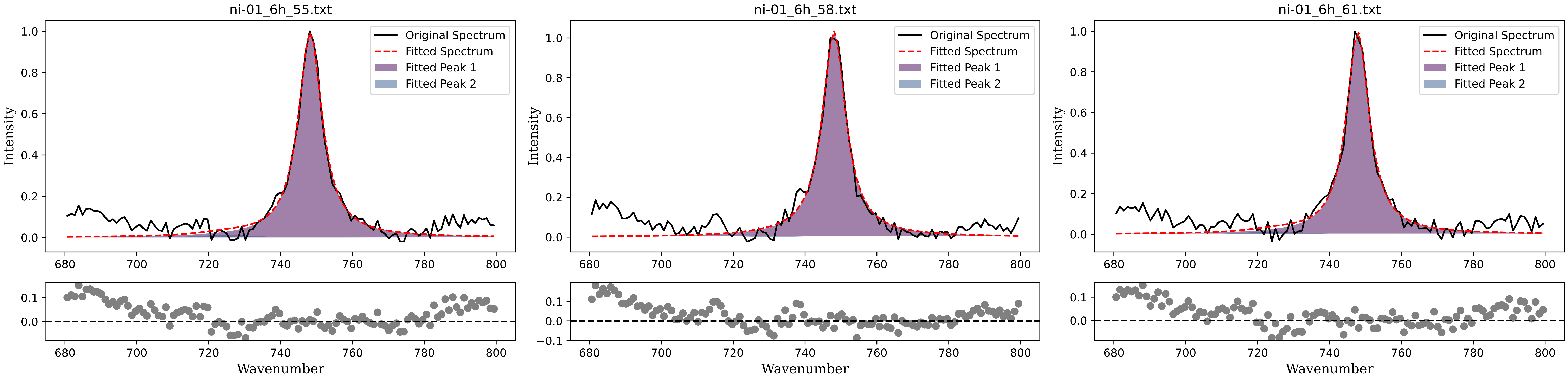

ni-01_6h_55.txt
Intensity
1.0
0.8
0.6
0.4
0.2
0.0
Original Spectrum
Fitted Spectrum
Fitted Peak 1
Fitted Peak 2
680 700 720 740 760 780 800
0.1
0.0
680 700 720 740 760 780 800
Wavenumber
ni-01_6h_58.txt
Intensity
1.0
0.8
0.6
0.4
0.2
0.0
Original Spectrum
Fitted Spectrum
Fitted Peak 1
Fitted Peak 2
680 700 720 740 760 780 800
0.1
0.0
−0.1
680 700 720 740 760 780 800
Wavenumber
ni-01_6h_61.txt
Intensity
1.0
0.8
0.6
0.4
0.2
0.0
Original Spectrum
Fitted Spectrum
Fitted Peak 1
Fitted Peak 2
680 700 720 740 760 780 800
0.1
0.0
680 700 720 740 760 780 800
Wavenumber

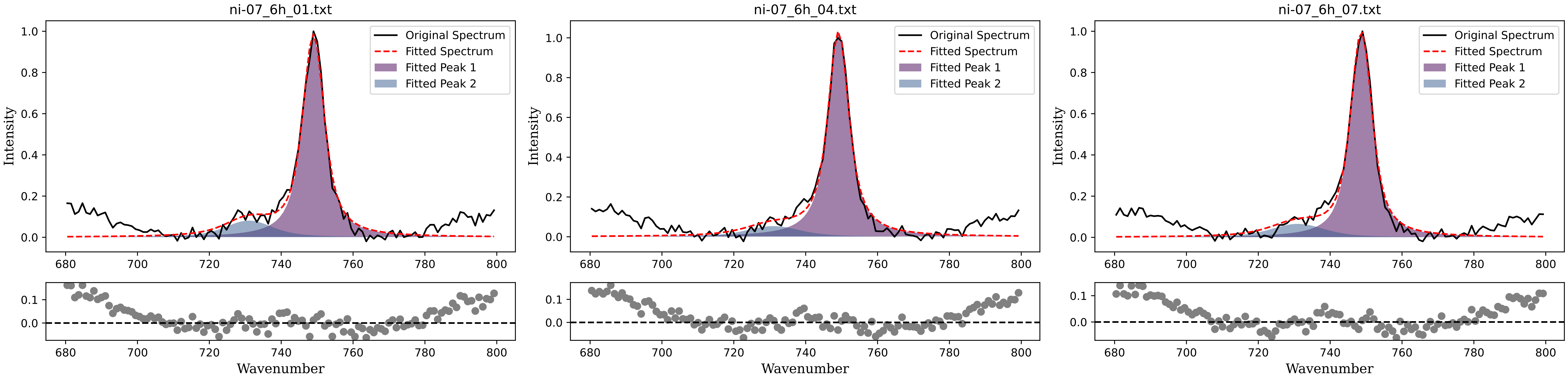

ni-07_6h_01.txt
Intensity
1.0
0.8
0.6
0.4
0.2
0.0
680 700 720 740 760 780 800
Original Spectrum
Fitted Spectrum
Fitted Peak 1
Fitted Peak 2
0.1
0.0
680 700 720 740 760 780 800
Wavenumber
ni-07_6h_04.txt
Intensity
1.0
0.8
0.6
0.4
0.2
0.0
680 700 720 740 760 780 800
Original Spectrum
Fitted Spectrum
Fitted Peak 1
Fitted Peak 2
0.1
0.0
680 700 720 740 760 780 800
Wavenumber
ni-07_6h_07.txt
Intensity
1.0
0.8
0.6
0.4
0.2
0.0
680 700 720 740 760 780 800
Original Spectrum
Fitted Spectrum
Fitted Peak 1
Fitted Peak 2
0.1
0.0
680 700 720 740 760 780 800
Wavenumber

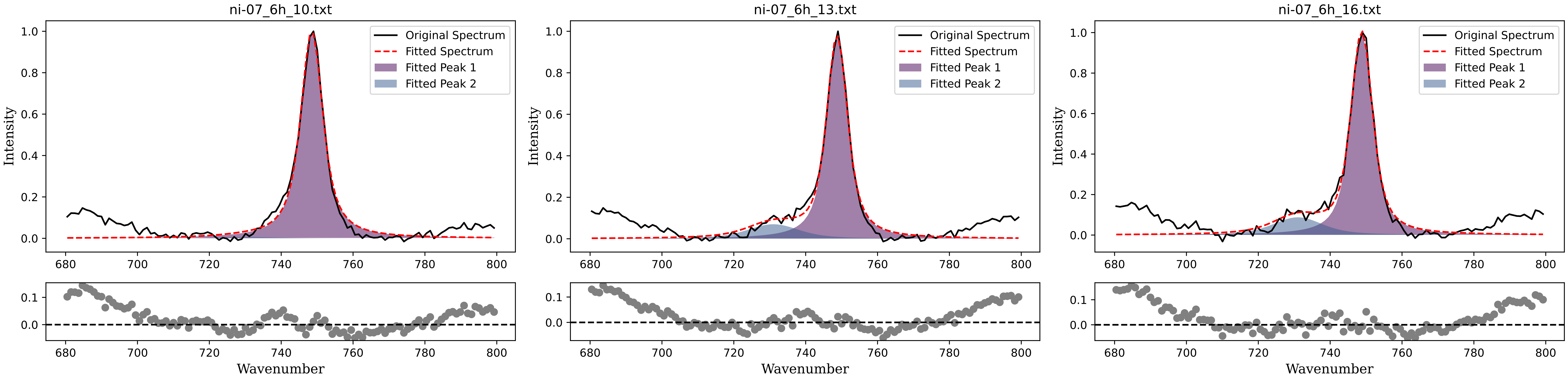

ni-07_6h_10.txt
Intensity
1.0
0.8
0.6
0.4
0.2
0.0
Original Spectrum
Fitted Spectrum
Fitted Peak 1
Fitted Peak 2
680 700 720 740 760 780 800
0.1
0.0
680 700 720 740 760 780 800
Wavenumber
ni-07_6h_13.txt
Intensity
1.0
0.8
0.6
0.4
0.2
0.0
Original Spectrum
Fitted Spectrum
Fitted Peak 1
Fitted Peak 2
680 700 720 740 760 780 800
0.1
0.0
680 700 720 740 760 780 800
Wavenumber
ni-07_6h_16.txt
Intensity
1.0
0.8
0.6
0.4
0.2
0.0
Original Spectrum
Fitted Spectrum
Fitted Peak 1
Fitted Peak 2
680 700 720 740 760 780 800
0.1
0.0
680 700 720 740 760 780 800
Wavenumber

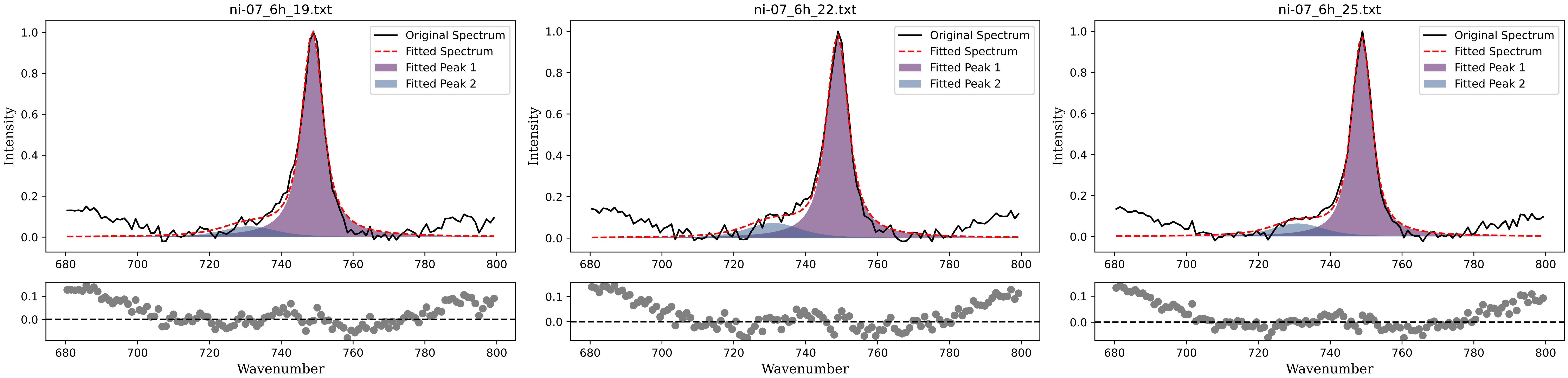

ni-07_6h_19.txt
Intensity
1.0
0.8
0.6
0.4
0.2
0.0
Original Spectrum
Fitted Spectrum
Fitted Peak 1
Fitted Peak 2
680 700 720 740 760 780 800
0.1
0.0
680 700 720 740 760 780 800
Wavenumber
ni-07_6h_22.txt
Intensity
1.0
0.8
0.6
0.4
0.2
0.0
Original Spectrum
Fitted Spectrum
Fitted Peak 1
Fitted Peak 2
680 700 720 740 760 780 800
0.1
0.0
680 700 720 740 760 780 800
Wavenumber
ni-07_6h_25.txt
Intensity
1.0
0.8
0.6
0.4
0.2
0.0
Original Spectrum
Fitted Spectrum
Fitted Peak 1
Fitted Peak 2
680 700 720 740 760 780 800
0.1
0.0
680 700 720 740 760 780 800
Wavenumber

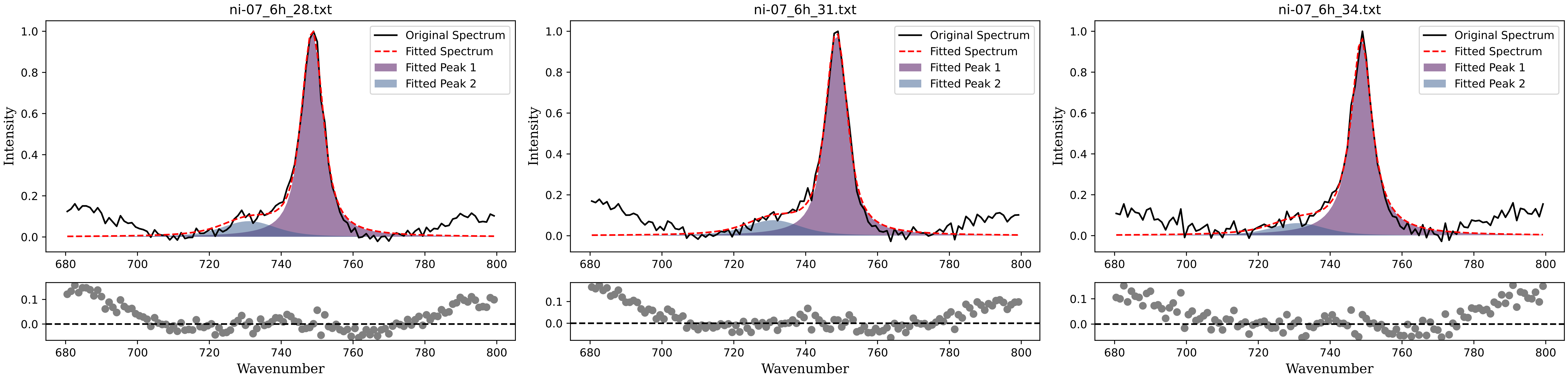


ni-07_6h_28.txt
Intensity
1.0
0.8
0.6
0.4
0.2
0.0
Original Spectrum
Fitted Spectrum
Fitted Peak 1
Fitted Peak 2
680 700 720 740 760 780 800
0.1
0.0
680 700 720 740 760 780 800
Wavenumber
ni-07_6h_31.txt
Intensity
1.0
0.8
0.6
0.4
0.2
0.0
Original Spectrum
Fitted Spectrum
Fitted Peak 1
Fitted Peak 2
680 700 720 740 760 780 800
0.1
0.0
680 700 720 740 760 780 800
Wavenumber
ni-07_6h_34.txt
Intensity
1.0
0.8
0.6
0.4
0.2
0.0
Original Spectrum
Fitted Spectrum
Fitted Peak 1
Fitted Peak 2
680 700 720 740 760 780 800
0.1
0.0
680 700 720 740 760 780 800
Wavenumber

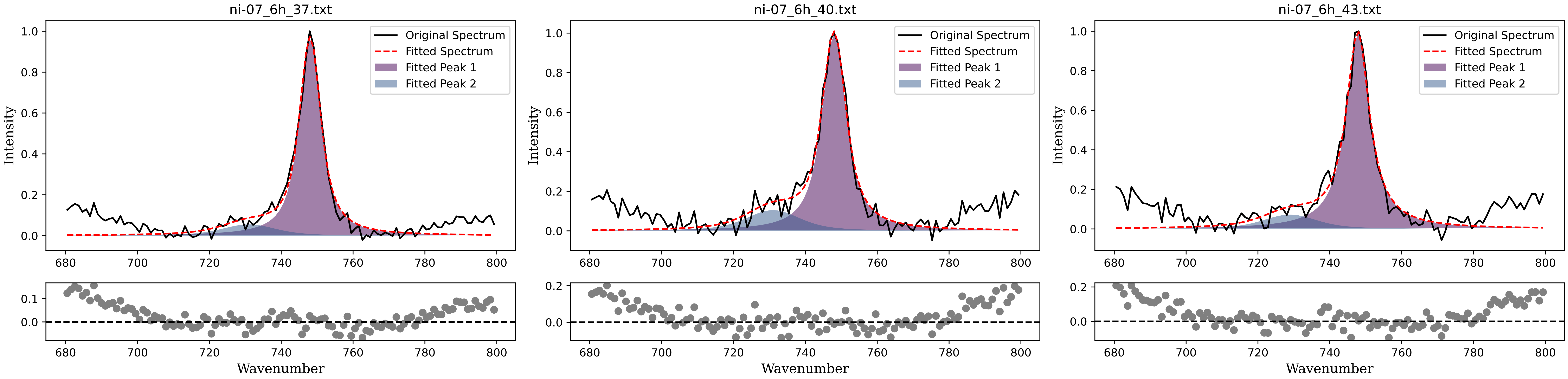

ni-07_6h_37.txt
Original Spectrum
Fitted Spectrum
Fitted Peak 1
Fitted Peak 2
Intensity
0.0 0.2 0.4 0.6 0.8 1.0
680 700 720 740 760 780 800
0.0 0.1
680 700 720 740 760 780 800
Wavenumber
ni-07_6h_40.txt
Original Spectrum
Fitted Spectrum
Fitted Peak 1
Fitted Peak 2
Intensity
0.0 0.2 0.4 0.6 0.8 1.0
680 700 720 740 760 780 800
0.0 0.2
680 700 720 740 760 780 800
Wavenumber
ni-07_6h_43.txt
Original Spectrum
Fitted Spectrum
Fitted Peak 1
Fitted Peak 2
Intensity
0.0 0.2 0.4 0.6 0.8 1.0
680 700 720 740 760 780 800
0.0 0.2
680 700 720 740 760 780 800
Wavenumber

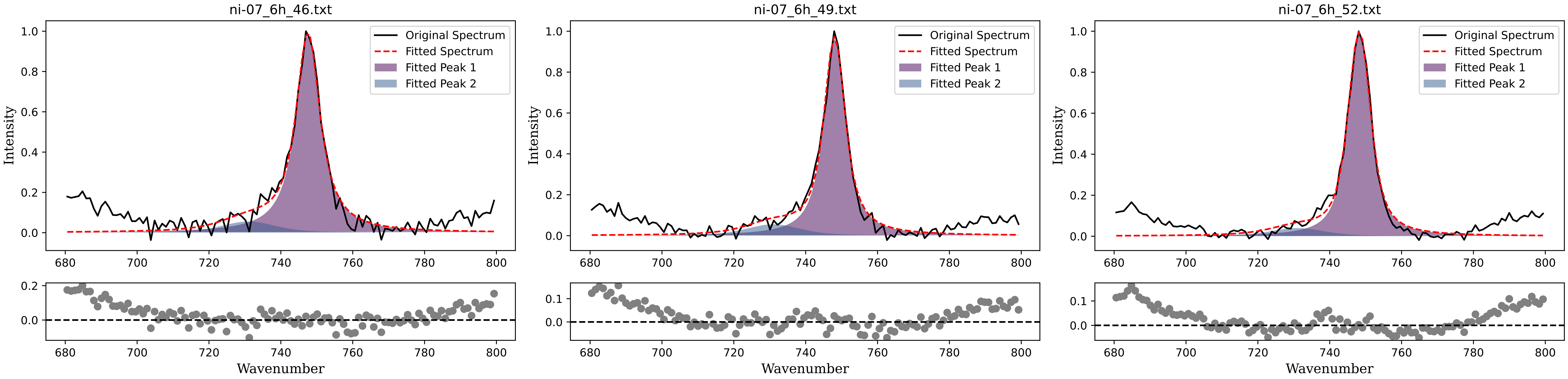

ni-07_6h_46.txt
Original Spectrum
Fitted Spectrum
Fitted Peak 1
Fitted Peak 2
Intensity
1.0
0.8
0.6
0.4
0.2
0.0
680 700 720 740 760 780 800
0.2
0.0
680 700 720 740 760 780 800
Wavenumber
ni-07_6h_49.txt
Original Spectrum
Fitted Spectrum
Fitted Peak 1
Fitted Peak 2
Intensity
1.0
0.8
0.6
0.4
0.2
0.0
680 700 720 740 760 780 800
0.1
0.0
680 700 720 740 760 780 800
Wavenumber
ni-07_6h_52.txt
Original Spectrum
Fitted Spectrum
Fitted Peak 1
Fitted Peak 2
Intensity
1.0
0.8
0.6
0.4
0.2
0.0
680 700 720 740 760 780 800
0.1
0.0
680 700 720 740 760 780 800
Wavenumber

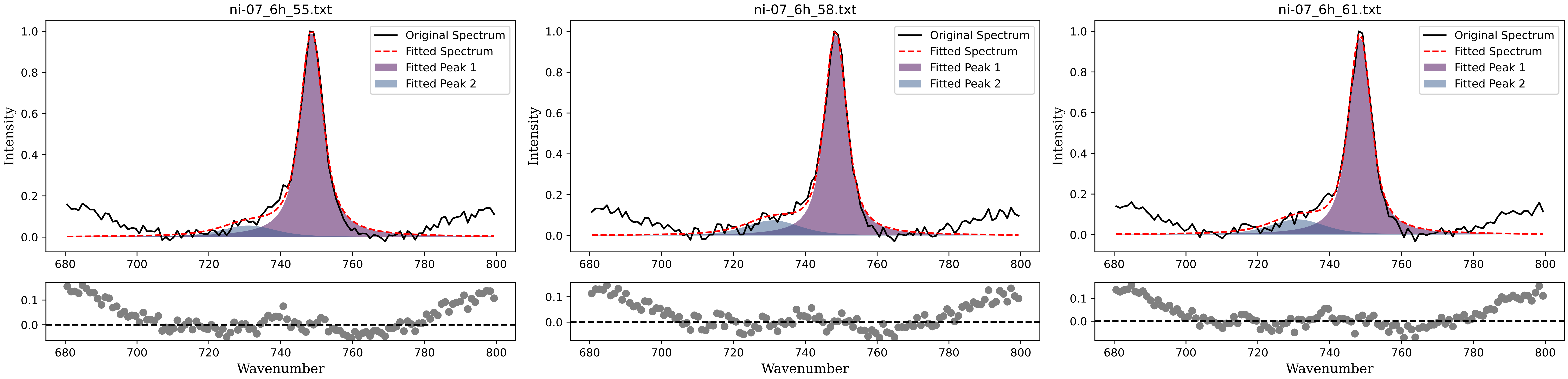

ni-07_6h_55.txt
Intensity
1.0
0.8
0.6
0.4
0.2
0.0
Original Spectrum
Fitted Spectrum
Fitted Peak 1
Fitted Peak 2
680 700 720 740 760 780 800
0.1
0.0
680 700 720 740 760 780 800
Wavenumber
ni-07_6h_58.txt
Intensity
1.0
0.8
0.6
0.4
0.2
0.0
Original Spectrum
Fitted Spectrum
Fitted Peak 1
Fitted Peak 2
680 700 720 740 760 780 800
0.1
0.0
680 700 720 740 760 780 800
Wavenumber
ni-07_6h_61.txt
Intensity
1.0
0.8
0.6
0.4
0.2
0.0
Original Spectrum
Fitted Spectrum
Fitted Peak 1
Fitted Peak 2
680 700 720 740 760 780 800
0.1
0.0
680 700 720 740 760 780 800
Wavenumber

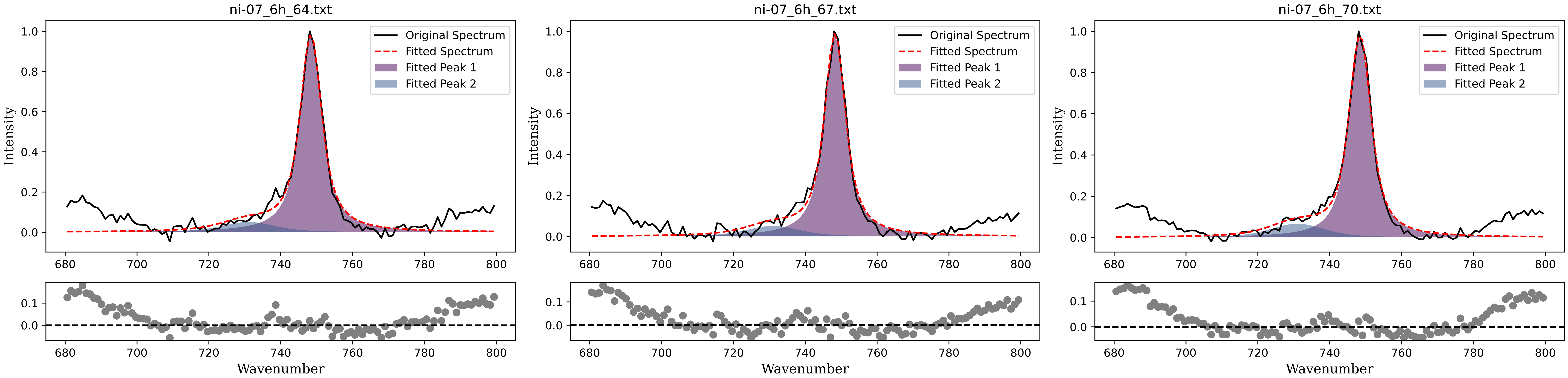

ni-07_6h_64.txt
Original Spectrum
Fitted Spectrum
Fitted Peak 1
Fitted Peak 2
Intensity
1.0
0.8
0.6
0.4
0.2
0.0
680 700 720 740 760 780 800
0.1
0.0
680 700 720 740 760 780 800
Wavenumber
ni-07_6h_67.txt
Original Spectrum
Fitted Spectrum
Fitted Peak 1
Fitted Peak 2
Intensity
1.0
0.8
0.6
0.4
0.2
0.0
680 700 720 740 760 780 800
0.1
0.0
680 700 720 740 760 780 800
Wavenumber
ni-07_6h_70.txt
Original Spectrum
Fitted Spectrum
Fitted Peak 1
Fitted Peak 2
Intensity
1.0
0.8
0.6
0.4
0.2
0.0
680 700 720 740 760 780 800
0.1
0.0
680 700 720 740 760 780 800
Wavenumber

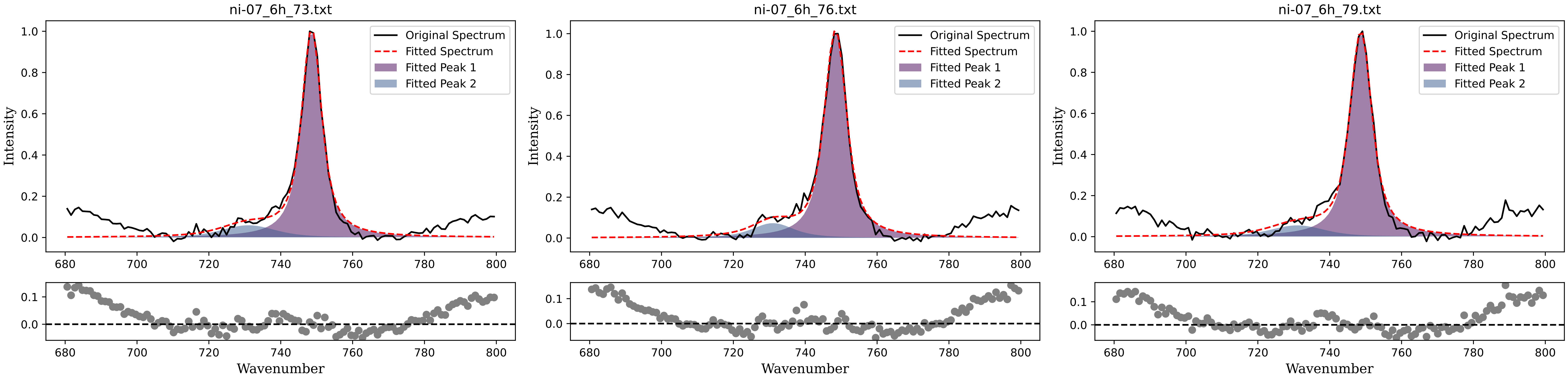

ni-07_6h_73.txt
Intensity
1.0
0.8
0.6
0.4
0.2
0.0
Original Spectrum
Fitted Spectrum
Fitted Peak 1
Fitted Peak 2
680 700 720 740 760 780 800
0.1
0.0
680 700 720 740 760 780 800
Wavenumber
ni-07_6h_76.txt
Intensity
1.0
0.8
0.6
0.4
0.2
0.0
Original Spectrum
Fitted Spectrum
Fitted Peak 1
Fitted Peak 2
680 700 720 740 760 780 800
0.1
0.0
680 700 720 740 760 780 800
Wavenumber
ni-07_6h_79.txt
Intensity
1.0
0.8
0.6
0.4
0.2
0.0
Original Spectrum
Fitted Spectrum
Fitted Peak 1
Fitted Peak 2
680 700 720 740 760 780 800
0.1
0.0
680 700 720 740 760 780 800
Wavenumber

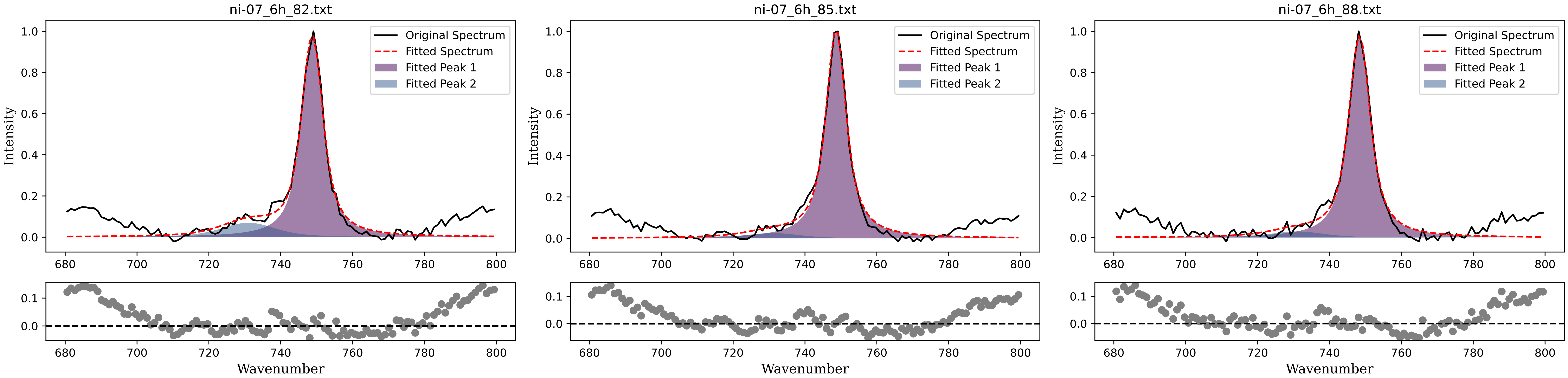

ni-07_6h_82.txt
Intensity
1.0
0.8
0.6
0.4
0.2
0.0
Original Spectrum
Fitted Spectrum
Fitted Peak 1
Fitted Peak 2
680 700 720 740 760 780 800
0.1
0.0
680 700 720 740 760 780 800
Wavenumber
ni-07_6h_85.txt
Intensity
1.0
0.8
0.6
0.4
0.2
0.0
Original Spectrum
Fitted Spectrum
Fitted Peak 1
Fitted Peak 2
680 700 720 740 760 780 800
0.1
0.0
680 700 720 740 760 780 800
Wavenumber
ni-07_6h_88.txt
Intensity
1.0
0.8
0.6
0.4
0.2
0.0
Original Spectrum
Fitted Spectrum
Fitted Peak 1
Fitted Peak 2
680 700 720 740 760 780 800
0.1
0.0
680 700 720 740 760 780 800
Wavenumber

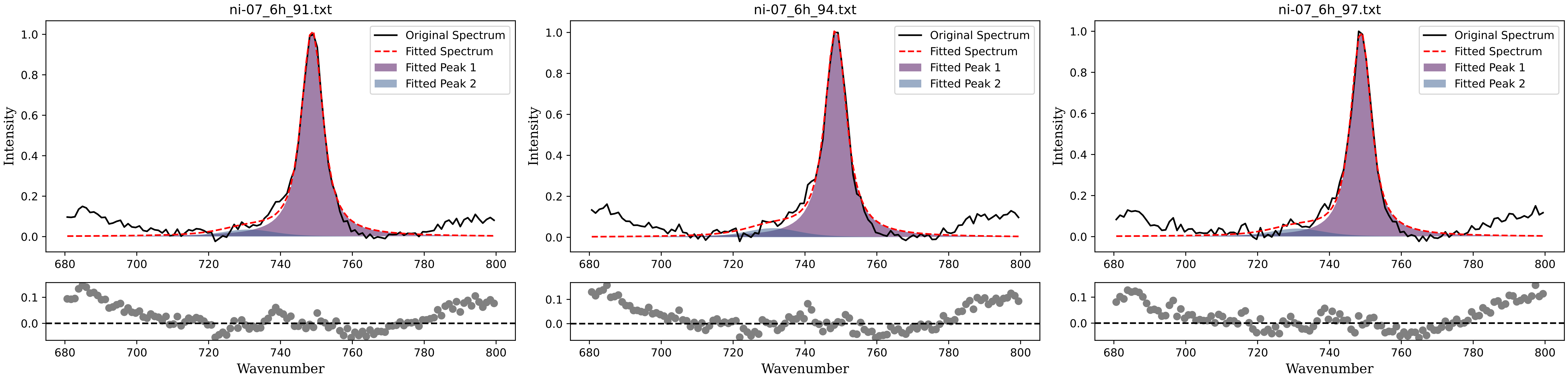

ni-07_6h_91.txt
Original Spectrum
Fitted Spectrum
Fitted Peak 1
Fitted Peak 2
Intensity
0.0 0.2 0.4 0.6 0.8 1.0
680 700 720 740 760 780 800
0.0 0.1
680 700 720 740 760 780 800
Wavenumber
ni-07_6h_94.txt
Original Spectrum
Fitted Spectrum
Fitted Peak 1
Fitted Peak 2
Intensity
0.0 0.2 0.4 0.6 0.8 1.0
680 700 720 740 760 780 800
0.0 0.1
680 700 720 740 760 780 800
Wavenumber
ni-07_6h_97.txt
Original Spectrum
Fitted Spectrum
Fitted Peak 1
Fitted Peak 2
Intensity
0.0 0.2 0.4 0.6 0.8 1.0
680 700 720 740 760 780 800
0.0 0.1
680 700 720 740 760 780 800
Wavenumber

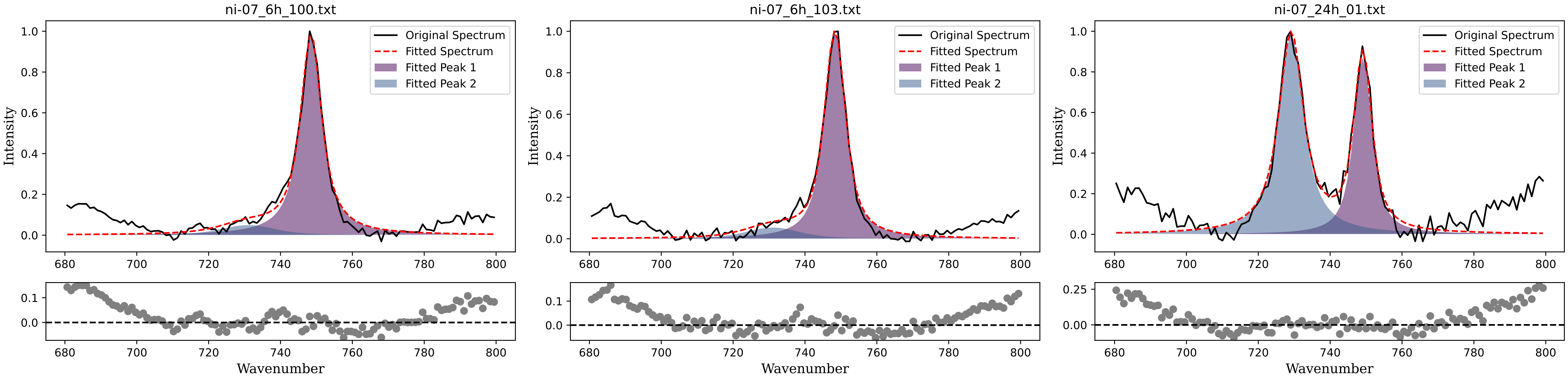

ni-07_6h_100.txt
Intensity
1.0
0.8
0.6
0.4
0.2
0.0
Original Spectrum
Fitted Spectrum
Fitted Peak 1
Fitted Peak 2
680 700 720 740 760 780 800
0.1
0.0
680 700 720 740 760 780 800
Wavenumber
ni-07_6h_103.txt
Intensity
1.0
0.8
0.6
0.4
0.2
0.0
Original Spectrum
Fitted Spectrum
Fitted Peak 1
Fitted Peak 2
680 700 720 740 760 780 800
0.1
0.0
680 700 720 740 760 780 800
Wavenumber
ni-07_24h_01.txt
Intensity
1.0
0.8
0.6
0.4
0.2
0.0
Original Spectrum
Fitted Spectrum
Fitted Peak 1
Fitted Peak 2
680 700 720 740 760 780 800
0.25
0.00
680 700 720 740 760 780 800
Wavenumber

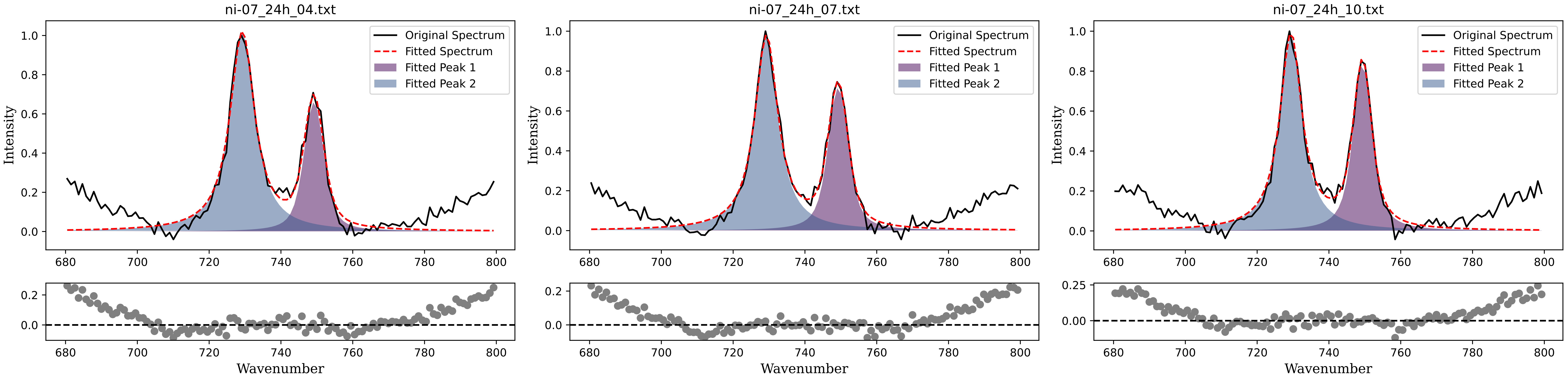

ni-07_24h_04.txt
Original Spectrum
Fitted Spectrum
Fitted Peak 1
Fitted Peak 2
Intensity
1.0
0.8
0.6
0.4
0.2
0.0
680 700 720 740 760 780 800
0.2
0.0
680 700 720 740 760 780 800
Wavenumber
ni-07_24h_07.txt
Original Spectrum
Fitted Spectrum
Fitted Peak 1
Fitted Peak 2
Intensity
1.0
0.8
0.6
0.4
0.2
0.0
680 700 720 740 760 780 800
0.2
0.0
680 700 720 740 760 780 800
Wavenumber
ni-07_24h_10.txt
Original Spectrum
Fitted Spectrum
Fitted Peak 1
Fitted Peak 2
Intensity
1.0
0.8
0.6
0.4
0.2
0.0
680 700 720 740 760 780 800
0.25
0.00
680 700 720 740 760 780 800
Wavenumber

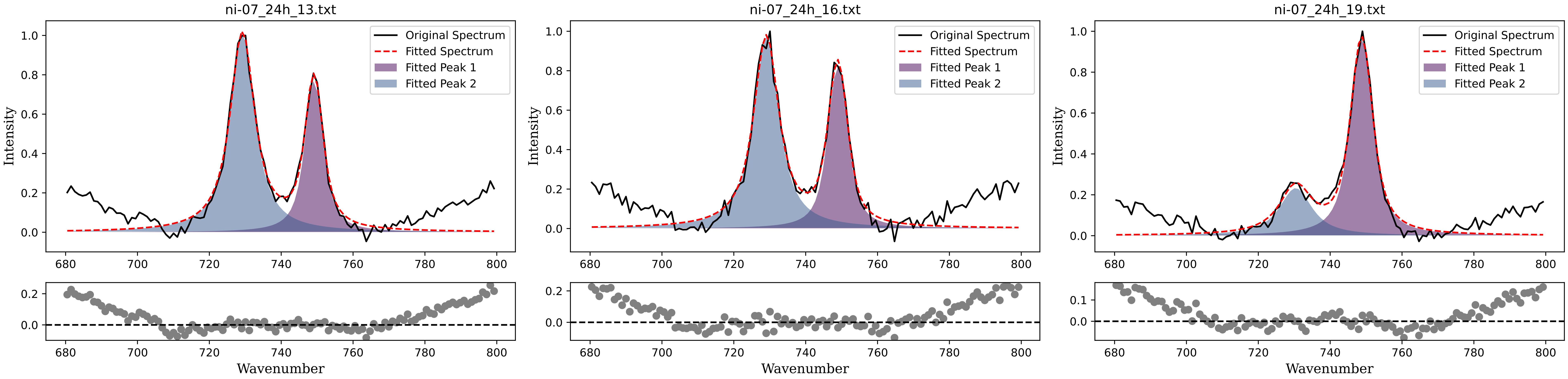

ni-07_24h_13.txt
Intensity
1.0
0.8
0.6
0.4
0.2
0.0
680 700 720 740 760 780 800
Original Spectrum
Fitted Spectrum
Fitted Peak 1
Fitted Peak 2
0.2
0.0
680 700 720 740 760 780 800
Wavenumber
ni-07_24h_16.txt
Intensity
1.0
0.8
0.6
0.4
0.2
0.0
680 700 720 740 760 780 800
Original Spectrum
Fitted Spectrum
Fitted Peak 1
Fitted Peak 2
0.2
0.0
680 700 720 740 760 780 800
Wavenumber
ni-07_24h_19.txt
Intensity
1.0
0.8
0.6
0.4
0.2
0.0
680 700 720 740 760 780 800
Original Spectrum
Fitted Spectrum
Fitted Peak 1
Fitted Peak 2
0.1
0.0
680 700 720 740 760 780 800
Wavenumber

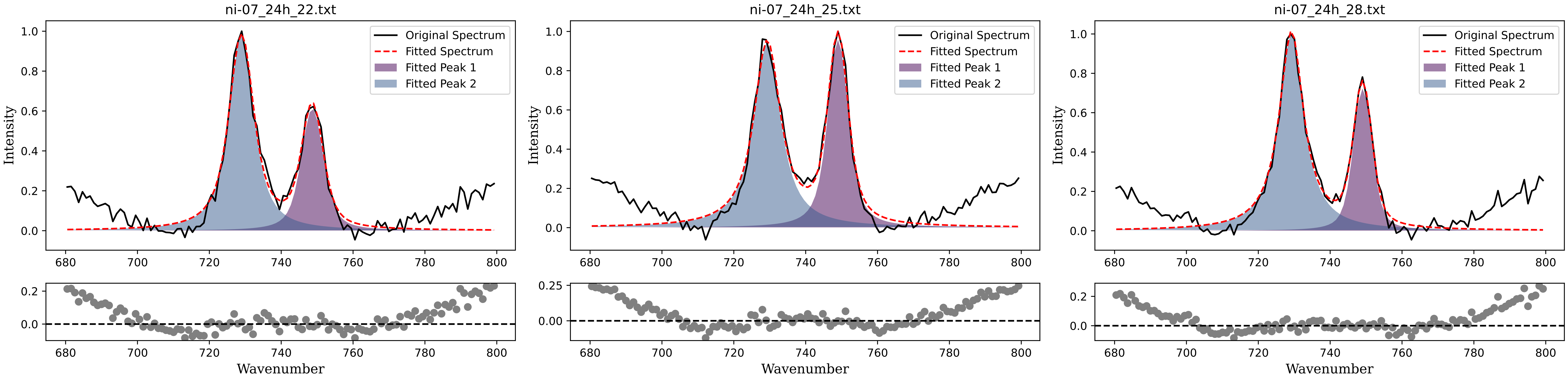

ni-07_24h_22.txt
Intensity
1.0
0.8
0.6
0.4
0.2
0.0
Original Spectrum
Fitted Spectrum
Fitted Peak 1
Fitted Peak 2
680 700 720 740 760 780 800
0.2
0.0
680 700 720 740 760 780 800
Wavenumber
ni-07_24h_25.txt
Intensity
1.0
0.8
0.6
0.4
0.2
0.0
Original Spectrum
Fitted Spectrum
Fitted Peak 1
Fitted Peak 2
680 700 720 740 760 780 800
0.25
0.00
680 700 720 740 760 780 800
Wavenumber
ni-07_24h_28.txt
Intensity
1.0
0.8
0.6
0.4
0.2
0.0
Original Spectrum
Fitted Spectrum
Fitted Peak 1
Fitted Peak 2
680 700 720 740 760 780 800
0.2
0.0
680 700 720 740 760 780 800
Wavenumber

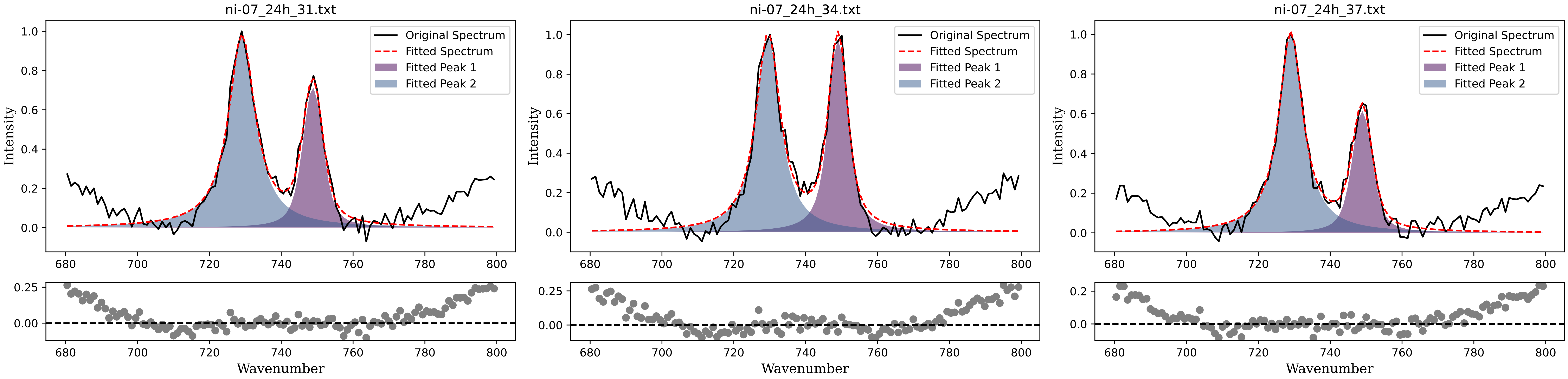

ni-07_24h_31.txt
Intensity
1.0
0.8
0.6
0.4
0.2
0.0
680 700 720 740 760 780 800
Original Spectrum
Fitted Spectrum
Fitted Peak 1
Fitted Peak 2
0.25
0.00
680 700 720 740 760 780 800
Wavenumber
ni-07_24h_34.txt
Intensity
1.0
0.8
0.6
0.4
0.2
0.0
680 700 720 740 760 780 800
Original Spectrum
Fitted Spectrum
Fitted Peak 1
Fitted Peak 2
0.25
0.00
680 700 720 740 760 780 800
Wavenumber
ni-07_24h_37.txt
Intensity
1.0
0.8
0.6
0.4
0.2
0.0
680 700 720 740 760 780 800
Original Spectrum
Fitted Spectrum
Fitted Peak 1
Fitted Peak 2
0.2
0.0
680 700 720 740 760 780 800
Wavenumber

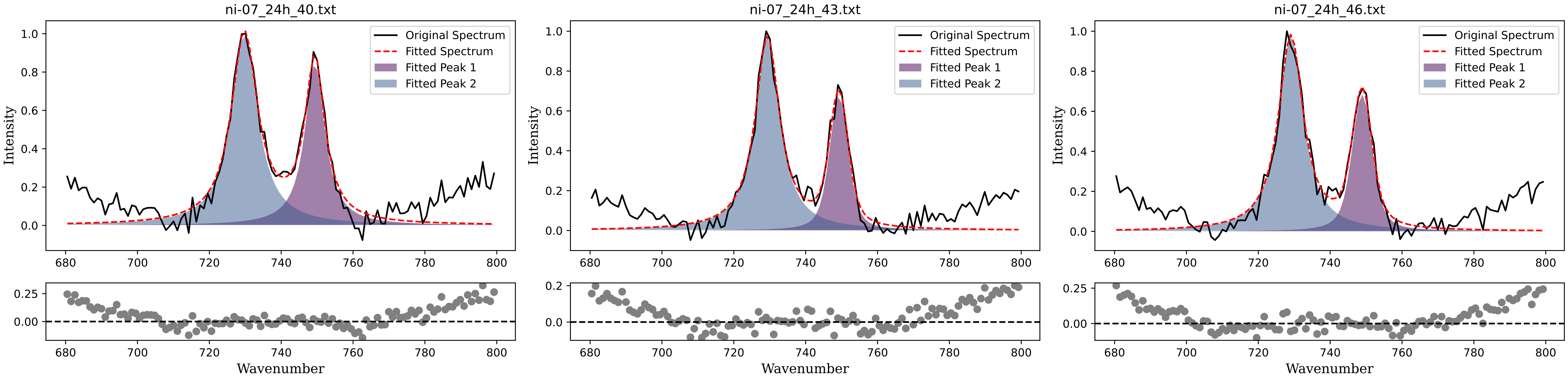

ni-07_24h_40.txt
Intensity
1.0
0.8
0.6
0.4
0.2
0.0
Original Spectrum
Fitted Spectrum
Fitted Peak 1
Fitted Peak 2
680 700 720 740 760 780 800
0.25
0.00
680 700 720 740 760 780 800
Wavenumber
ni-07_24h_43.txt
Intensity
1.0
0.8
0.6
0.4
0.2
0.0
Original Spectrum
Fitted Spectrum
Fitted Peak 1
Fitted Peak 2
680 700 720 740 760 780 800
0.2
0.0
680 700 720 740 760 780 800
Wavenumber
ni-07_24h_46.txt
Intensity
1.0
0.8
0.6
0.4
0.2
0.0
Original Spectrum
Fitted Spectrum
Fitted Peak 1
Fitted Peak 2
680 700 720 740 760 780 800
0.25
0.00
680 700 720 740 760 780 800
Wavenumber

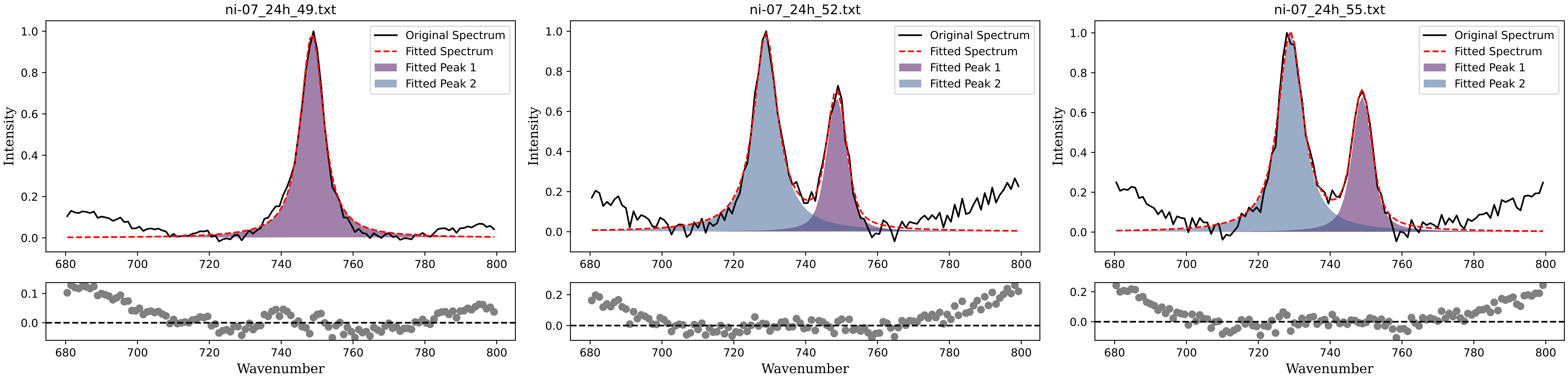

ni-07_24h_49.txt
Original Spectrum
Fitted Spectrum
Fitted Peak 1
Fitted Peak 2
Intensity
1.0
0.8
0.6
0.4
0.2
0.0
680 700 720 740 760 780 800
0.1
0.0
680 700 720 740 760 780 800
Wavenumber
ni-07_24h_52.txt
Original Spectrum
Fitted Spectrum
Fitted Peak 1
Fitted Peak 2
Intensity
1.0
0.8
0.6
0.4
0.2
0.0
680 700 720 740 760 780 800
0.2
0.0
680 700 720 740 760 780 800
Wavenumber
ni-07_24h_55.txt
Original Spectrum
Fitted Spectrum
Fitted Peak 1
Fitted Peak 2
Intensity
1.0
0.8
0.6
0.4
0.2
0.0
680 700 720 740 760 780 800
0.2
0.0
680 700 720 740 760 780 800
Wavenumber

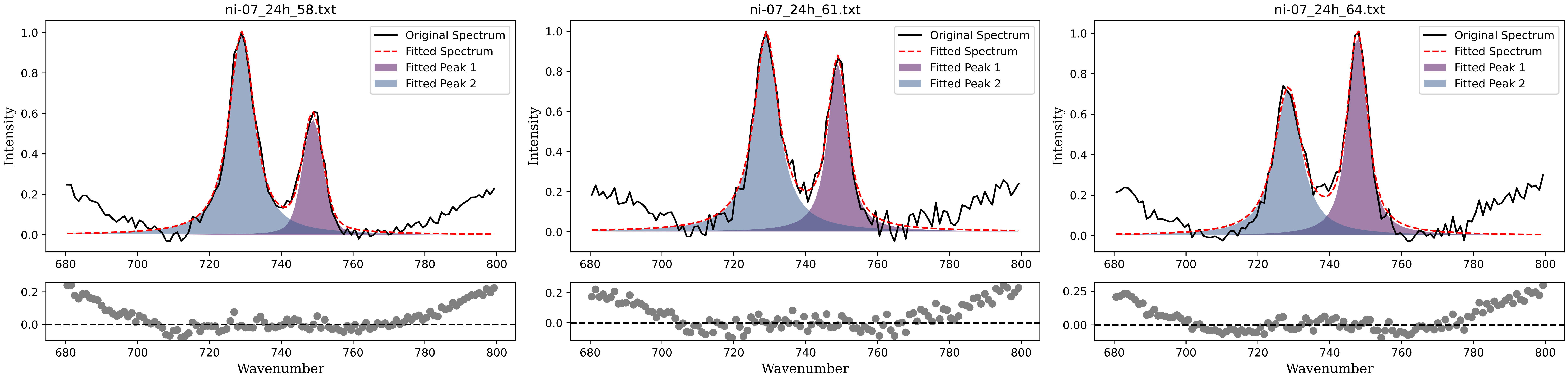

ni-07_24h_58.txt
Intensity
1.0
0.8
0.6
0.4
0.2
0.0
Original Spectrum
Fitted Spectrum
Fitted Peak 1
Fitted Peak 2
680 700 720 740 760 780 800
0.2
0.0
680 700 720 740 760 780 800
Wavenumber
ni-07_24h_61.txt
Intensity
1.0
0.8
0.6
0.4
0.2
0.0
Original Spectrum
Fitted Spectrum
Fitted Peak 1
Fitted Peak 2
680 700 720 740 760 780 800
0.2
0.0
680 700 720 740 760 780 800
Wavenumber
ni-07_24h_64.txt
Intensity
1.0
0.8
0.6
0.4
0.2
0.0
Original Spectrum
Fitted Spectrum
Fitted Peak 1
Fitted Peak 2
680 700 720 740 760 780 800
0.25
0.00
680 700 720 740 760 780 800
Wavenumber

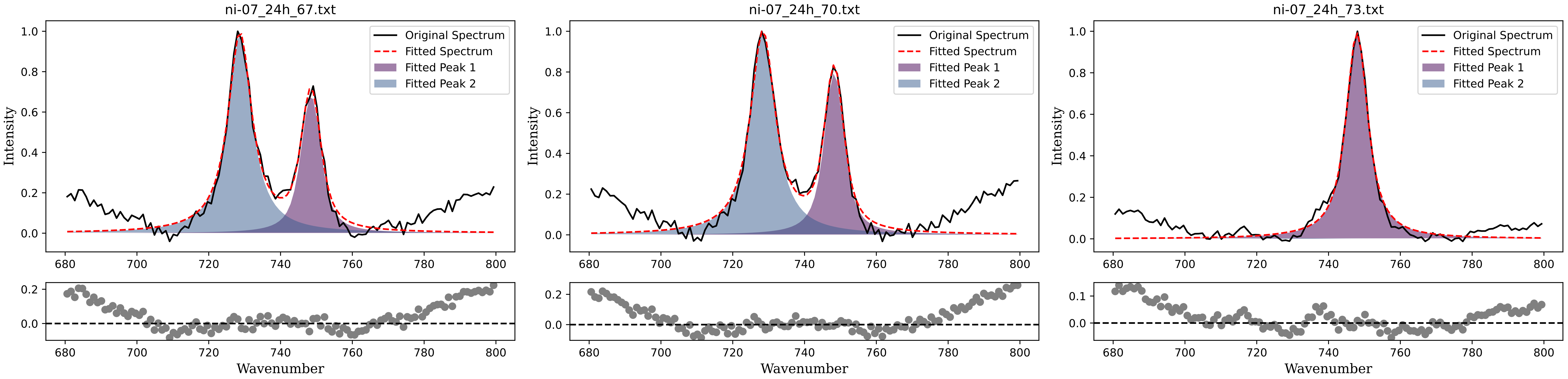

ni-07_24h_67.txt
Original Spectrum
Fitted Spectrum
Fitted Peak 1
Fitted Peak 2
Intensity
1.0
0.8
0.6
0.4
0.2
0.0
680 700 720 740 760 780 800
0.2
0.0
680 700 720 740 760 780 800
Wavenumber
ni-07_24h_70.txt
Original Spectrum
Fitted Spectrum
Fitted Peak 1
Fitted Peak 2
Intensity
1.0
0.8
0.6
0.4
0.2
0.0
680 700 720 740 760 780 800
0.2
0.0
680 700 720 740 760 780 800
Wavenumber
ni-07_24h_73.txt
Original Spectrum
Fitted Spectrum
Fitted Peak 1
Fitted Peak 2
Intensity
1.0
0.8
0.6
0.4
0.2
0.0
680 700 720 740 760 780 800
0.1
0.0
680 700 720 740 760 780 800
Wavenumber

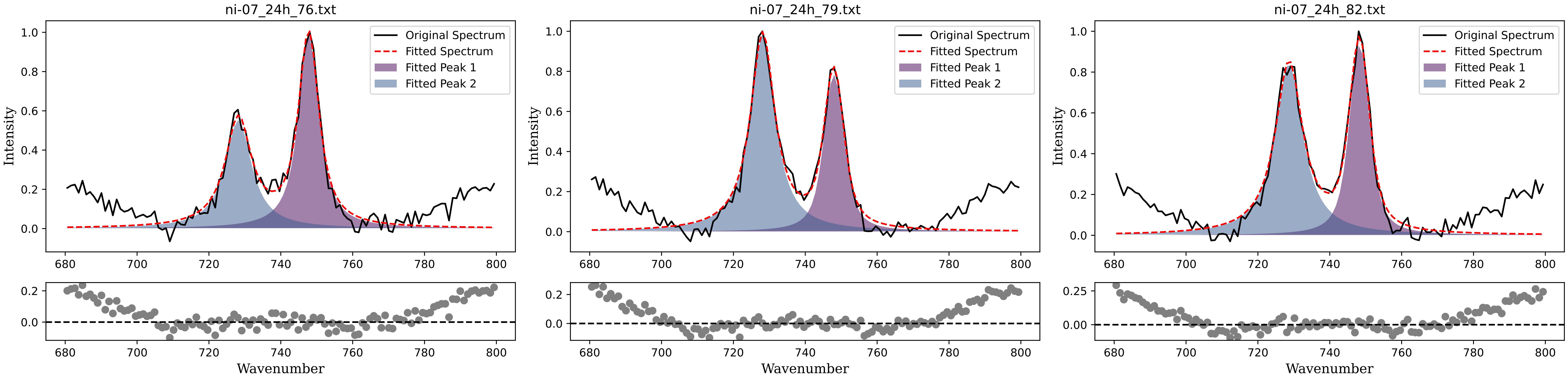

ni-07_24h_76.txt
Original Spectrum
Fitted Spectrum
Fitted Peak 1
Fitted Peak 2
Intensity
1.0
0.8
0.6
0.4
0.2
0.0
680 700 720 740 760 780 800
0.2
0.0
680 700 720 740 760 780 800
Wavenumber
ni-07_24h_79.txt
Original Spectrum
Fitted Spectrum
Fitted Peak 1
Fitted Peak 2
Intensity
1.0
0.8
0.6
0.4
0.2
0.0
680 700 720 740 760 780 800
0.2
0.0
680 700 720 740 760 780 800
Wavenumber
ni-07_24h_82.txt
Original Spectrum
Fitted Spectrum
Fitted Peak 1
Fitted Peak 2
Intensity
1.0
0.8
0.6
0.4
0.2
0.0
680 700 720 740 760 780 800
0.25
0.00
680 700 720 740 760 780 800
Wavenumber

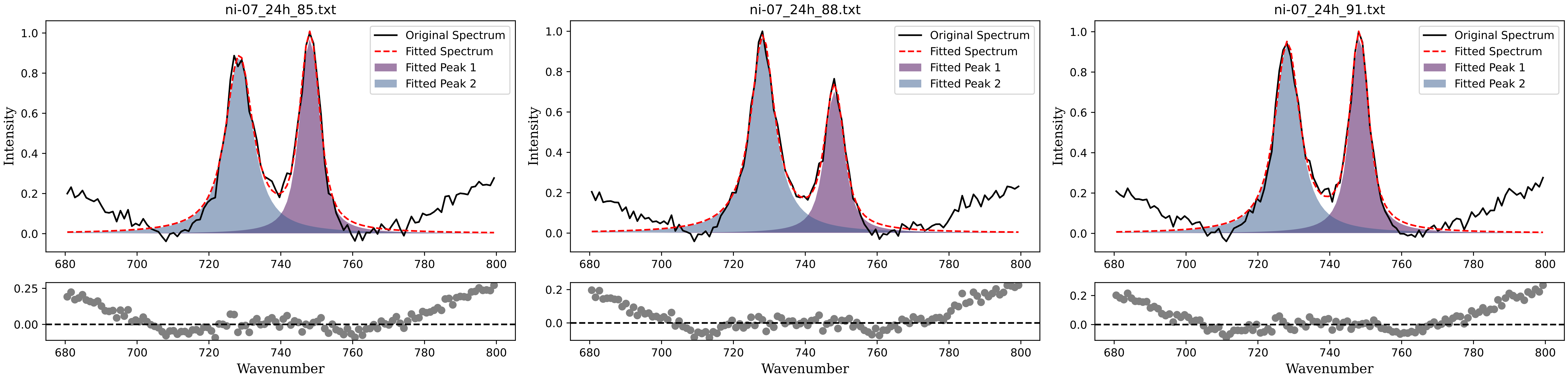

ni-07_24h_85.txt
Intensity
1.0
0.8
0.6
0.4
0.2
0.0
Original Spectrum
Fitted Spectrum
Fitted Peak 1
Fitted Peak 2
680 700 720 740 760 780 800
0.25
0.00
680 700 720 740 760 780 800
Wavenumber
ni-07_24h_88.txt
Intensity
1.0
0.8
0.6
0.4
0.2
0.0
Original Spectrum
Fitted Spectrum
Fitted Peak 1
Fitted Peak 2
680 700 720 740 760 780 800
0.2
0.0
680 700 720 740 760 780 800
Wavenumber
ni-07_24h_91.txt
Intensity
1.0
0.8
0.6
0.4
0.2
0.0
Original Spectrum
Fitted Spectrum
Fitted Peak 1
Fitted Peak 2
680 700 720 740 760 780 800
0.2
0.0
680 700 720 740 760 780 800
Wavenumber

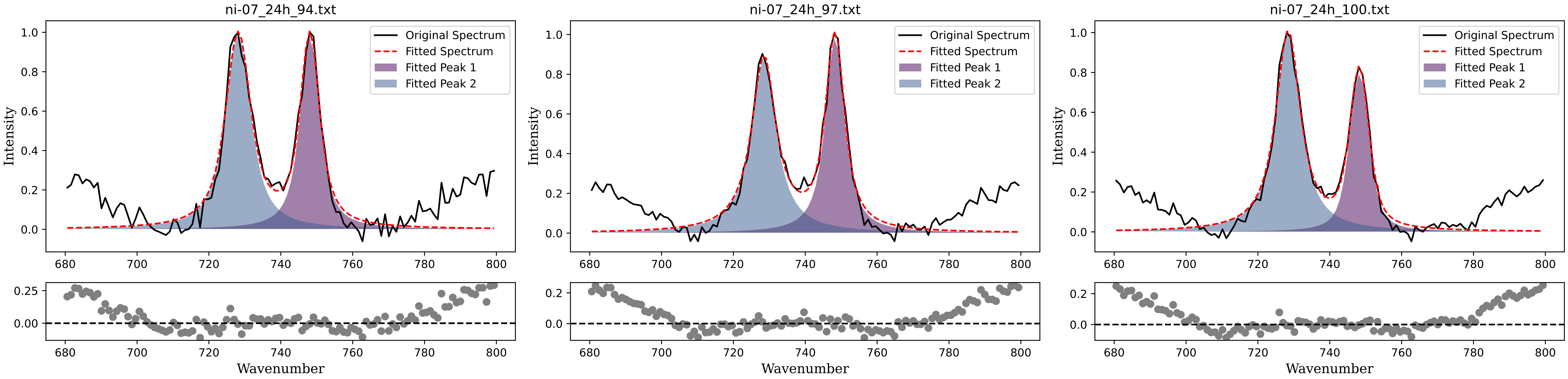

ni-07_24h_94.txt
Intensity
0.0
0.2
0.4
0.6
0.8
1.0
680
700
720
740
760
780
800
Original Spectrum
Fitted Spectrum
Fitted Peak 1
Fitted Peak 2
0.00
0.25
680
700
720
740
760
780
800
Wavenumber
ni-07_24h_97.txt
Intensity
0.0
0.2
0.4
0.6
0.8
1.0
680
700
720
740
760
780
800
Original Spectrum
Fitted Spectrum
Fitted Peak 1
Fitted Peak 2
0.0
0.2
680
700
720
740
760
780
800
Wavenumber
ni-07_24h_100.txt
Intensity
0.0
0.2
0.4
0.6
0.8
1.0
680
700
720
740
760
780
800
Original Spectrum
Fitted Spectrum
Fitted Peak 1
Fitted Peak 2
0.0
0.2
680
700
720
740
760
780
800
Wavenumber

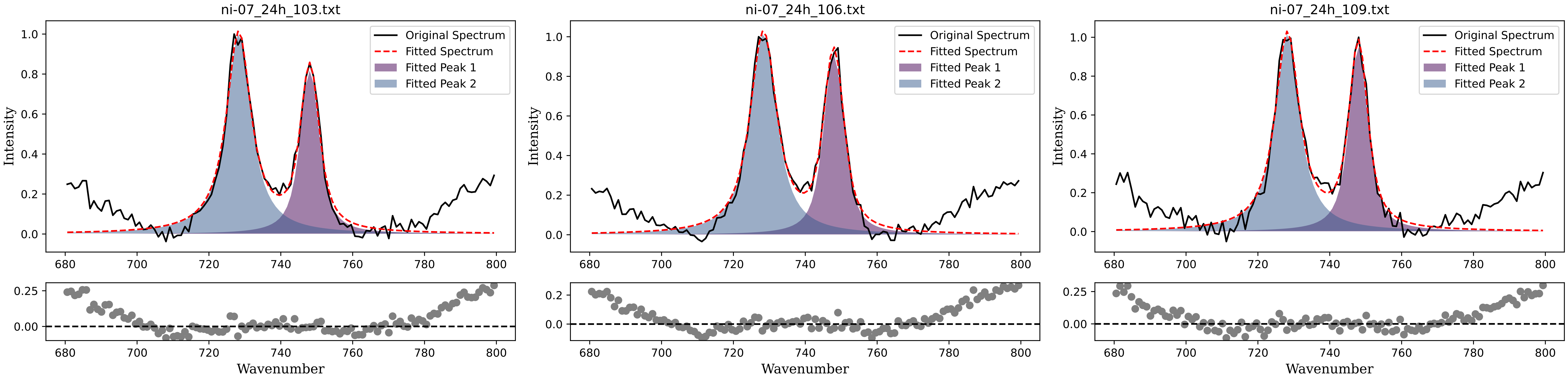

ni-07_24h_103.txt
Intensity
1.0
0.8
0.6
0.4
0.2
0.0
Original Spectrum
Fitted Spectrum
Fitted Peak 1
Fitted Peak 2
680 700 720 740 760 780 800
0.25
0.00
680 700 720 740 760 780 800
Wavenumber
ni-07_24h_106.txt
Intensity
1.0
0.8
0.6
0.4
0.2
0.0
Original Spectrum
Fitted Spectrum
Fitted Peak 1
Fitted Peak 2
680 700 720 740 760 780 800
0.2
0.0
680 700 720 740 760 780 800
Wavenumber
ni-07_24h_109.txt
Intensity
1.0
0.8
0.6
0.4
0.2
0.0
Original Spectrum
Fitted Spectrum
Fitted Peak 1
Fitted Peak 2
680 700 720 740 760 780 800
0.25
0.00
680 700 720 740 760 780 800
Wavenumber

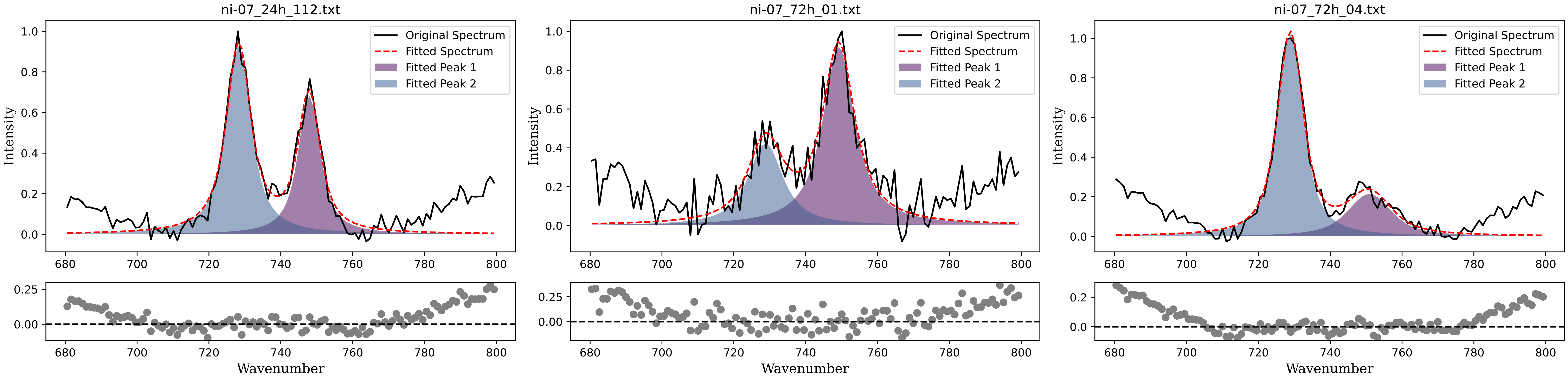

ni-07_24h_112.txt
Original Spectrum
Fitted Spectrum
Fitted Peak 1
Fitted Peak 2
Intensity
1.0
0.8
0.6
0.4
0.2
0.0
680 700 720 740 760 780 800
0.25
0.00
680 700 720 740 760 780 800
Wavenumber
ni-07_72h_01.txt
Original Spectrum
Fitted Spectrum
Fitted Peak 1
Fitted Peak 2
Intensity
1.0
0.8
0.6
0.4
0.2
0.0
680 700 720 740 760 780 800
0.25
0.00
680 700 720 740 760 780 800
Wavenumber
ni-07_72h_04.txt
Original Spectrum
Fitted Spectrum
Fitted Peak 1
Fitted Peak 2
Intensity
1.0
0.8
0.6
0.4
0.2
0.0
680 700 720 740 760 780 800
0.2
0.0
680 700 720 740 760 780 800
Wavenumber

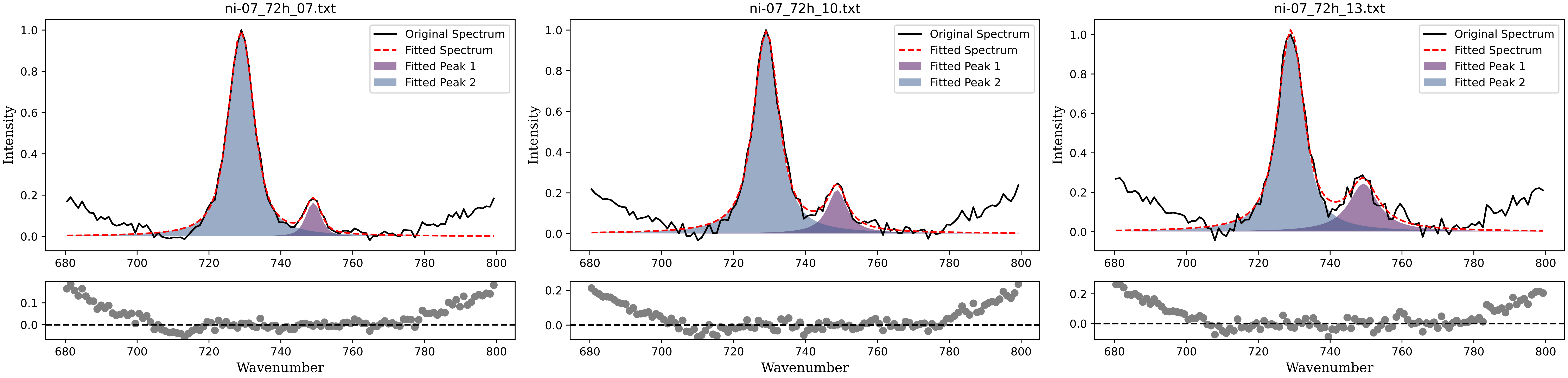

ni-07_72h_07.txt
Intensity
1.0
0.8
0.6
0.4
0.2
0.0
Original Spectrum
Fitted Spectrum
Fitted Peak 1
Fitted Peak 2
680 700 720 740 760 780 800
0.1
0.0
680 700 720 740 760 780 800
Wavenumber
ni-07_72h_10.txt
Intensity
1.0
0.8
0.6
0.4
0.2
0.0
Original Spectrum
Fitted Spectrum
Fitted Peak 1
Fitted Peak 2
680 700 720 740 760 780 800
0.2
0.0
680 700 720 740 760 780 800
Wavenumber
ni-07_72h_13.txt
Intensity
1.0
0.8
0.6
0.4
0.2
0.0
Original Spectrum
Fitted Spectrum
Fitted Peak 1
Fitted Peak 2
680 700 720 740 760 780 800
0.2
0.0
680 700 720 740 760 780 800
Wavenumber

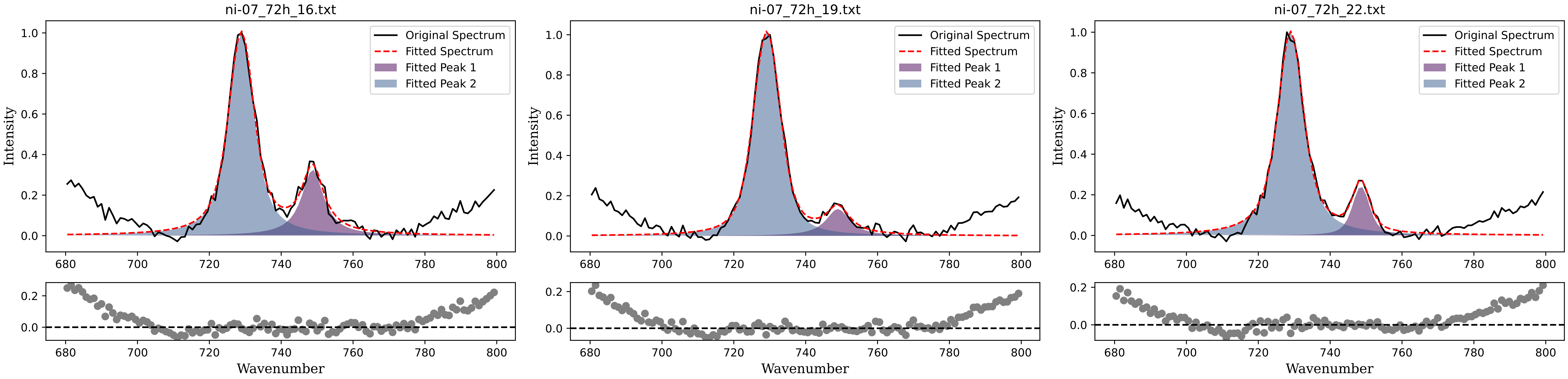


ni-07_72h_16.txt
Intensity
1.0
0.8
0.6
0.4
0.2
0.0
Original Spectrum
Fitted Spectrum
Fitted Peak 1
Fitted Peak 2
680 700 720 740 760 780 800
0.2
0.0
680 700 720 740 760 780 800
Wavenumber
ni-07_72h_19.txt
Intensity
1.0
0.8
0.6
0.4
0.2
0.0
Original Spectrum
Fitted Spectrum
Fitted Peak 1
Fitted Peak 2
680 700 720 740 760 780 800
0.2
0.0
680 700 720 740 760 780 800
Wavenumber
ni-07_72h_22.txt
Intensity
1.0
0.8
0.6
0.4
0.2
0.0
Original Spectrum
Fitted Spectrum
Fitted Peak 1
Fitted Peak 2
680 700 720 740 760 780 800
0.2
0.0
680 700 720 740 760 780 800
Wavenumber

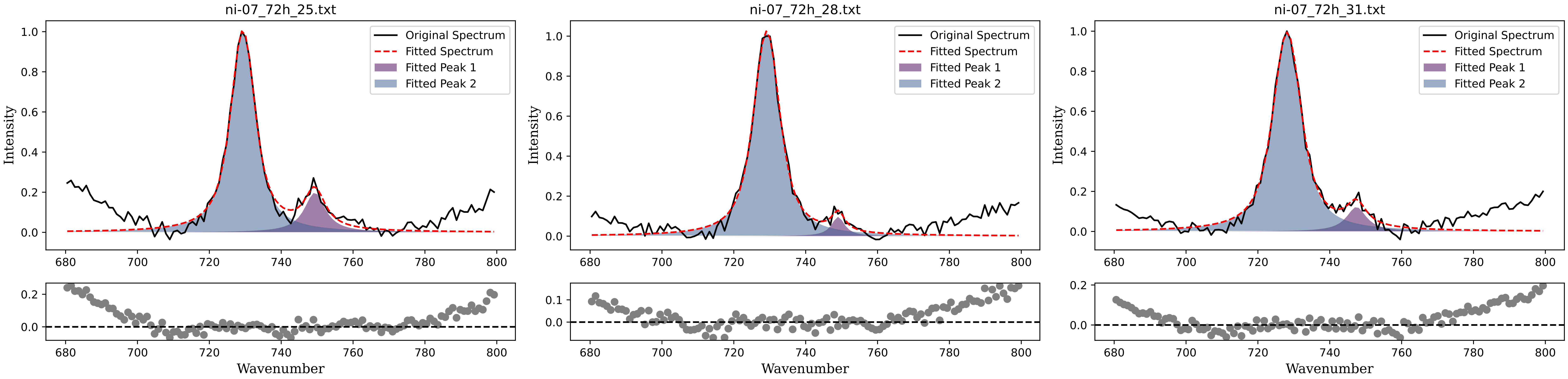

ni-07_72h_25.txt
Intensity
1.0
0.8
0.6
0.4
0.2
0.0
Original Spectrum
Fitted Spectrum
Fitted Peak 1
Fitted Peak 2
680 700 720 740 760 780 800
0.2
0.0
680 700 720 740 760 780 800
Wavenumber
ni-07_72h_28.txt
Intensity
1.0
0.8
0.6
0.4
0.2
0.0
Original Spectrum
Fitted Spectrum
Fitted Peak 1
Fitted Peak 2
680 700 720 740 760 780 800
0.1
0.0
680 700 720 740 760 780 800
Wavenumber
ni-07_72h_31.txt
Intensity
1.0
0.8
0.6
0.4
0.2
0.0
Original Spectrum
Fitted Spectrum
Fitted Peak 1
Fitted Peak 2
680 700 720 740 760 780 800
0.2
0.0
680 700 720 740 760 780 800
Wavenumber

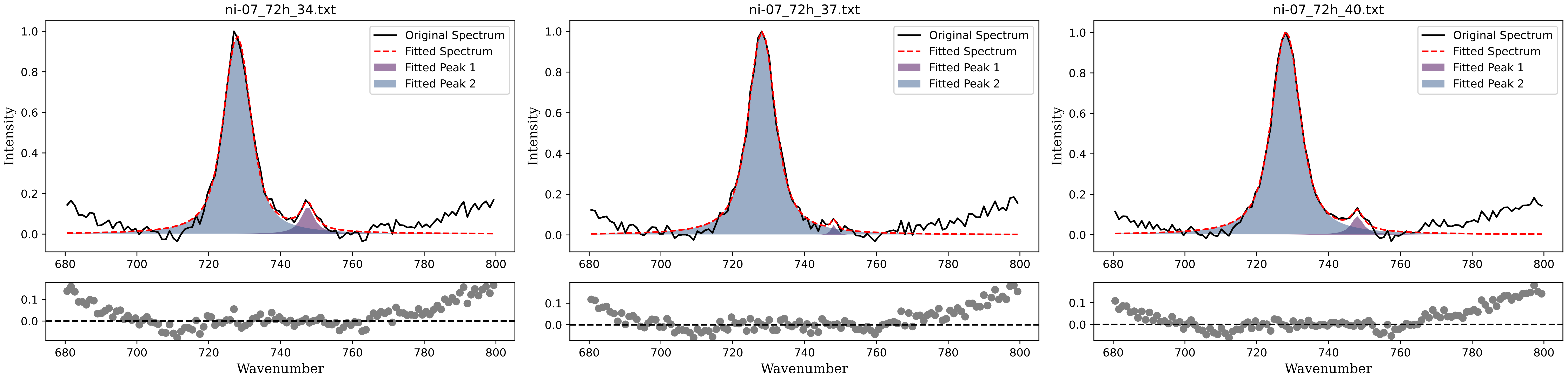

ni-07_72h_34.txt
Original Spectrum
Fitted Spectrum
Fitted Peak 1
Fitted Peak 2
Intensity
0.0
0.2
0.4
0.6
0.8
1.0
680
700
720
740
760
780
800
0.0
0.1
680
700
720
740
760
780
800
Wavenumber
ni-07_72h_37.txt
Original Spectrum
Fitted Spectrum
Fitted Peak 1
Fitted Peak 2
Intensity
0.0
0.2
0.4
0.6
0.8
1.0
680
700
720
740
760
780
800
0.0
0.1
680
700
720
740
760
780
800
Wavenumber
ni-07_72h_40.txt
Original Spectrum
Fitted Spectrum
Fitted Peak 1
Fitted Peak 2
Intensity
0.0
0.2
0.4
0.6
0.8
1.0
680
700
720
740
760
780
800
0.0
0.1
680
700
720
740
760
780
800
Wavenumber

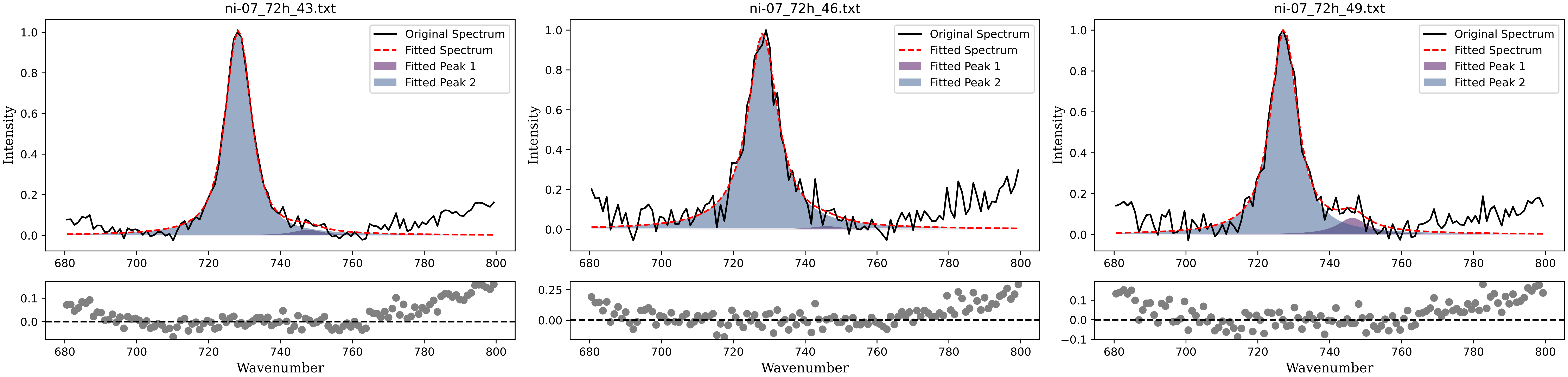

ni-07_72h_43.txt
Original Spectrum
Fitted Spectrum
Fitted Peak 1
Fitted Peak 2
Intensity
0.0 0.2 0.4 0.6 0.8 1.0
680 700 720 740 760 780 800
0.0 0.1
680 700 720 740 760 780 800
Wavenumber
ni-07_72h_46.txt
Original Spectrum
Fitted Spectrum
Fitted Peak 1
Fitted Peak 2
Intensity
0.0 0.2 0.4 0.6 0.8 1.0
680 700 720 740 760 780 800
0.00 0.25
680 700 720 740 760 780 800
Wavenumber
ni-07_72h_49.txt
Original Spectrum
Fitted Spectrum
Fitted Peak 1
Fitted Peak 2
Intensity
0.0 0.2 0.4 0.6 0.8 1.0
680 700 720 740 760 780 800
−0.1 0.0 0.1
680 700 720 740 760 780 800
Wavenumber

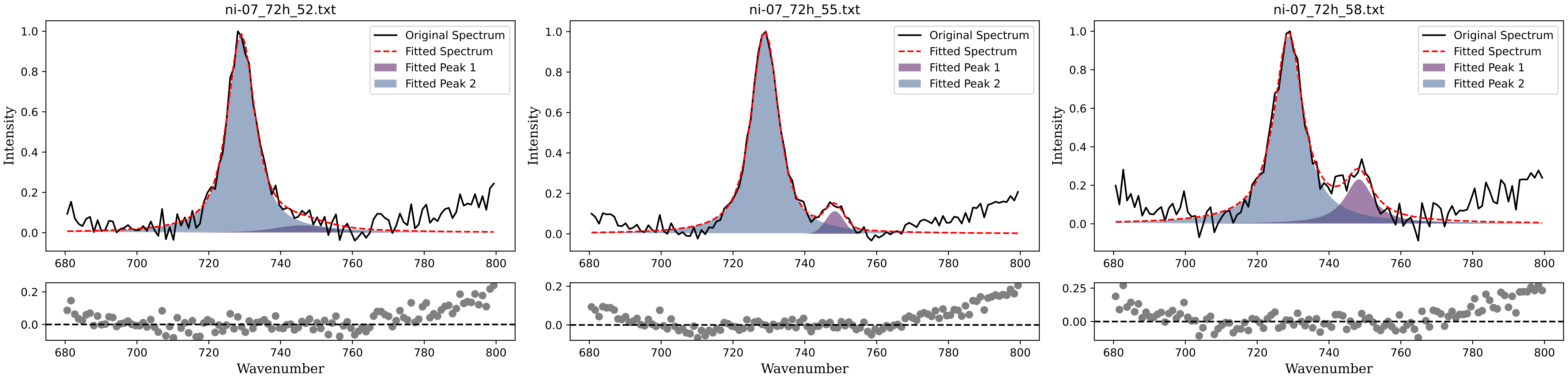

ni-07_72h_52.txt
Intensity
1.0
0.8
0.6
0.4
0.2
0.0
680 700 720 740 760 780 800
Original Spectrum
Fitted Spectrum
Fitted Peak 1
Fitted Peak 2
0.2
0.0
680 700 720 740 760 780 800
Wavenumber
ni-07_72h_55.txt
Intensity
1.0
0.8
0.6
0.4
0.2
0.0
680 700 720 740 760 780 800
Original Spectrum
Fitted Spectrum
Fitted Peak 1
Fitted Peak 2
0.2
0.0
680 700 720 740 760 780 800
Wavenumber
ni-07_72h_58.txt
Intensity
1.0
0.8
0.6
0.4
0.2
0.0
680 700 720 740 760 780 800
Original Spectrum
Fitted Spectrum
Fitted Peak 1
Fitted Peak 2
0.25
0.00
680 700 720 740 760 780 800
Wavenumber

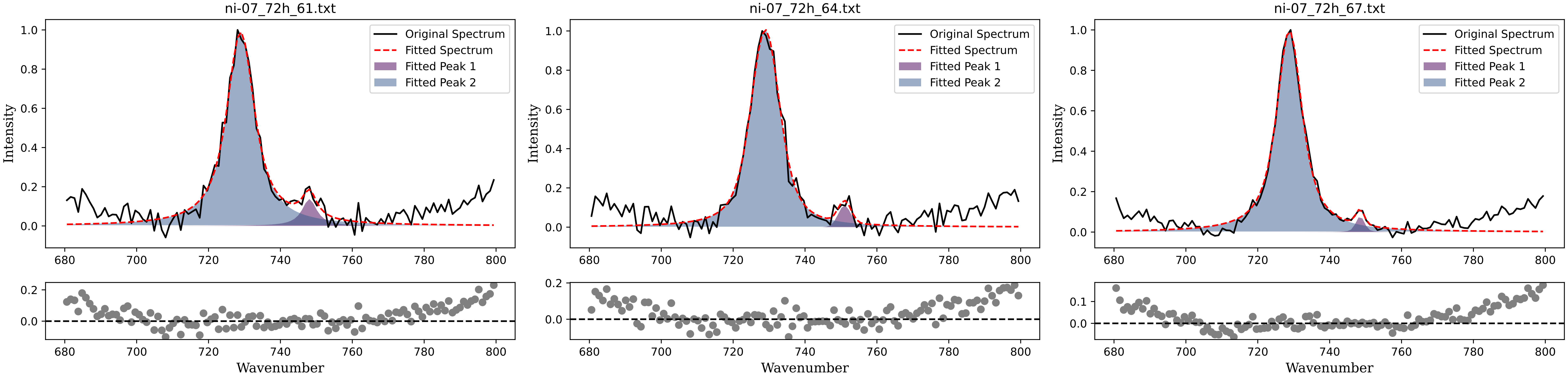

ni-07_72h_61.txt
Original Spectrum
Fitted Spectrum
Fitted Peak 1
Fitted Peak 2
Intensity
1.0
0.8
0.6
0.4
0.2
0.0
680 700 720 740 760 780 800
0.2
0.0
680 700 720 740 760 780 800
Wavenumber
ni-07_72h_64.txt
Original Spectrum
Fitted Spectrum
Fitted Peak 1
Fitted Peak 2
Intensity
1.0
0.8
0.6
0.4
0.2
0.0
680 700 720 740 760 780 800
0.2
0.0
680 700 720 740 760 780 800
Wavenumber
ni-07_72h_67.txt
Original Spectrum
Fitted Spectrum
Fitted Peak 1
Fitted Peak 2
Intensity
1.0
0.8
0.6
0.4
0.2
0.0
680 700 720 740 760 780 800
0.1
0.0
680 700 720 740 760 780 800
Wavenumber

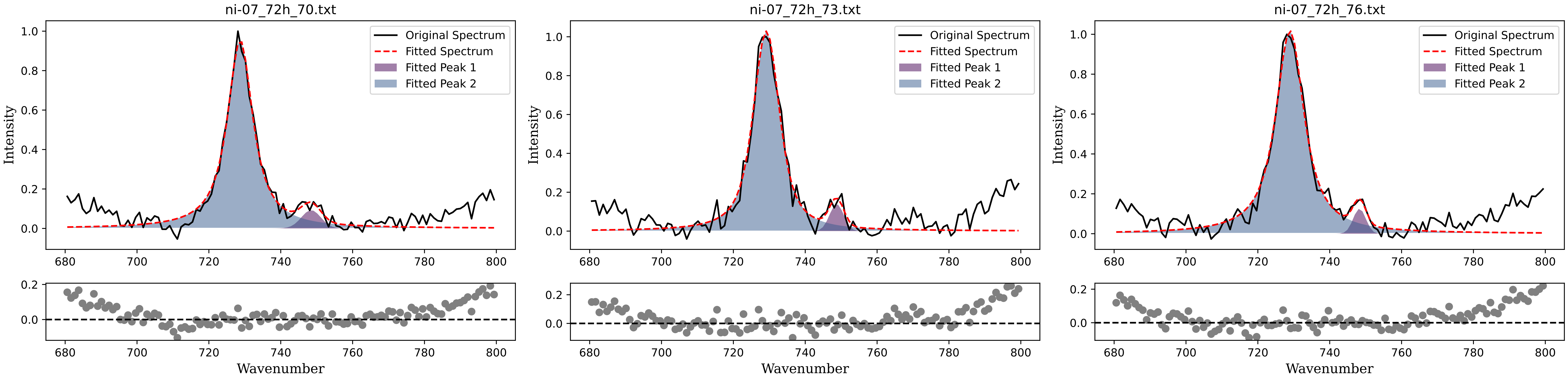

ni-07_72h_70.txt
Intensity
Original Spectrum
Fitted Spectrum
Fitted Peak 1
Fitted Peak 2
1.0
0.8
0.6
0.4
0.2
0.0
680 700 720 740 760 780 800
0.2
0.0
680 700 720 740 760 780 800
Wavenumber
ni-07_72h_73.txt
Intensity
Original Spectrum
Fitted Spectrum
Fitted Peak 1
Fitted Peak 2
1.0
0.8
0.6
0.4
0.2
0.0
680 700 720 740 760 780 800
0.2
0.0
680 700 720 740 760 780 800
Wavenumber
ni-07_72h_76.txt
Intensity
Original Spectrum
Fitted Spectrum
Fitted Peak 1
Fitted Peak 2
1.0
0.8
0.6
0.4
0.2
0.0
680 700 720 740 760 780 800
0.2
0.0
680 700 720 740 760 780 800
Wavenumber

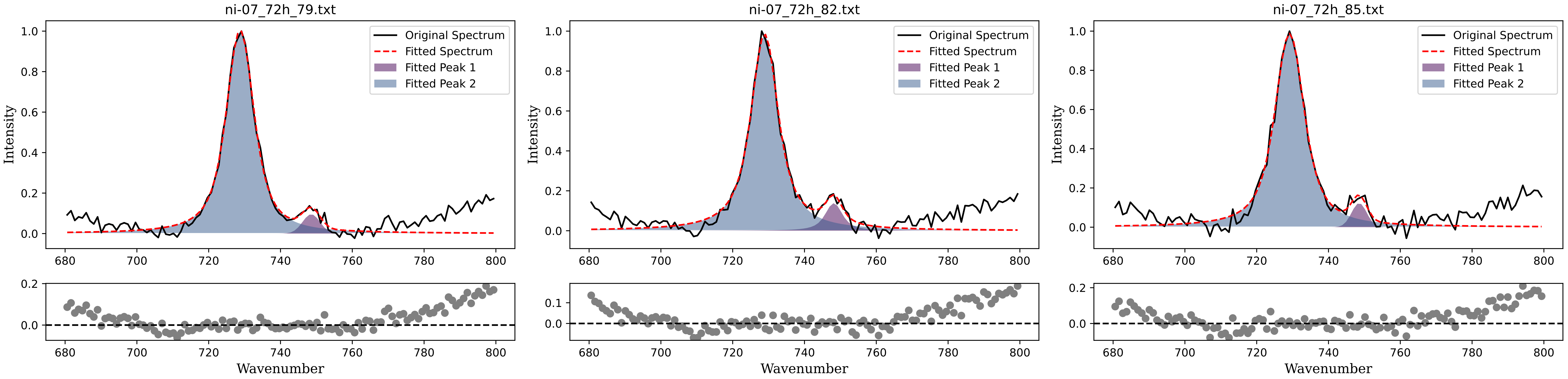

ni-07_72h_79.txt
Original Spectrum
Fitted Spectrum
Fitted Peak 1
Fitted Peak 2
Intensity
1.0
0.8
0.6
0.4
0.2
0.0
680 700 720 740 760 780 800
0.2
0.0
680 700 720 740 760 780 800
Wavenumber
ni-07_72h_82.txt
Original Spectrum
Fitted Spectrum
Fitted Peak 1
Fitted Peak 2
Intensity
1.0
0.8
0.6
0.4
0.2
0.0
680 700 720 740 760 780 800
0.1
0.0
680 700 720 740 760 780 800
Wavenumber
ni-07_72h_85.txt
Original Spectrum
Fitted Spectrum
Fitted Peak 1
Fitted Peak 2
Intensity
1.0
0.8
0.6
0.4
0.2
0.0
680 700 720 740 760 780 800
0.2
0.0
680 700 720 740 760 780 800
Wavenumber

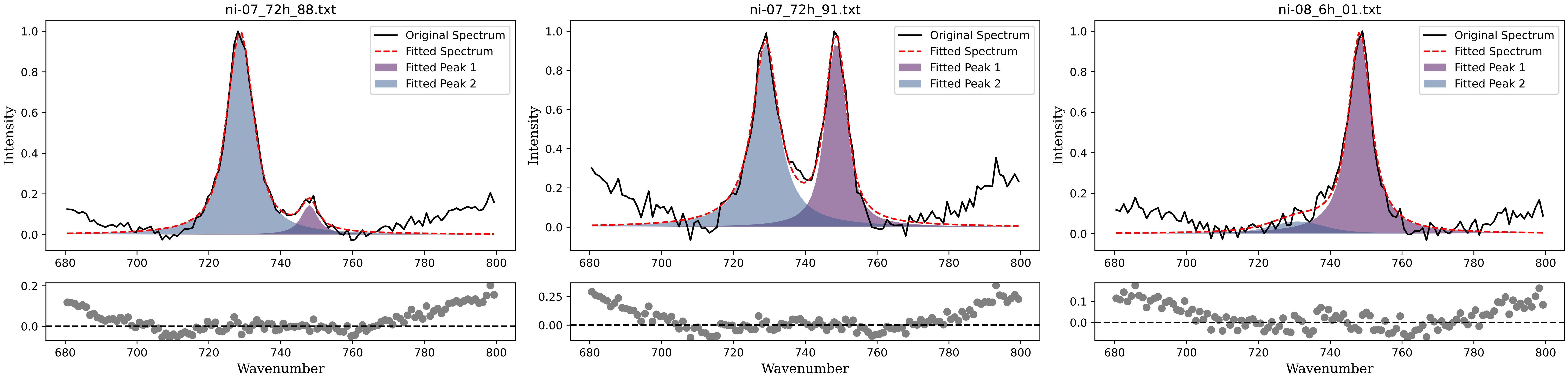

ni-07_72h_88.txt
Original Spectrum
Fitted Spectrum
Fitted Peak 1
Fitted Peak 2
Intensity
1.0
0.8
0.6
0.4
0.2
0.0
680 700 720 740 760 780 800
0.2
0.0
680 700 720 740 760 780 800
Wavenumber
ni-07_72h_91.txt
Original Spectrum
Fitted Spectrum
Fitted Peak 1
Fitted Peak 2
Intensity
1.0
0.8
0.6
0.4
0.2
0.0
680 700 720 740 760 780 800
0.25
0.00
680 700 720 740 760 780 800
Wavenumber
ni-08_6h_01.txt
Original Spectrum
Fitted Spectrum
Fitted Peak 1
Fitted Peak 2
Intensity
1.0
0.8
0.6
0.4
0.2
0.0
680 700 720 740 760 780 800
0.1
0.0
680 700 720 740 760 780 800
Wavenumber

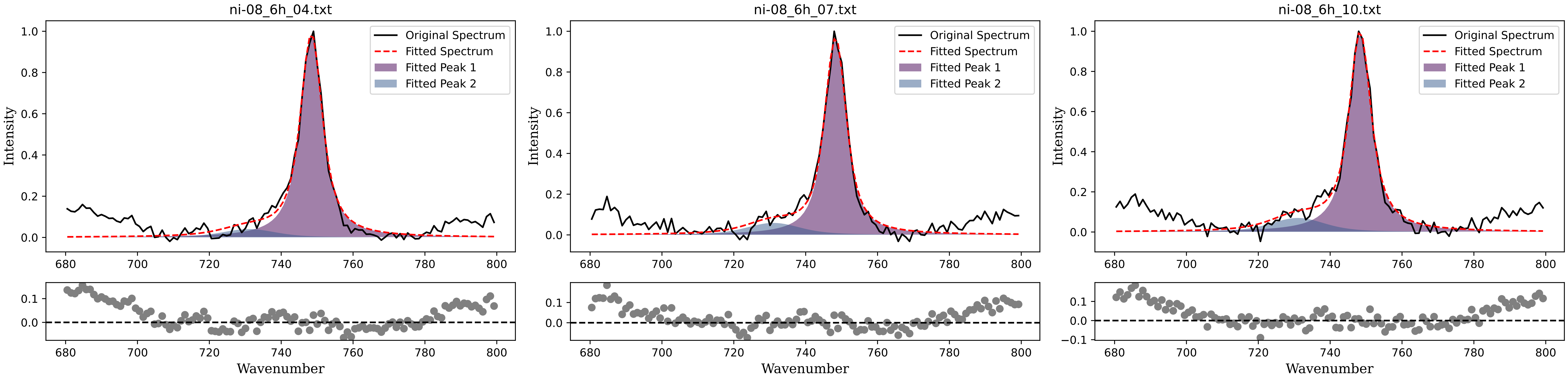

ni-08_6h_04.txt
Intensity
1.0
0.8
0.6
0.4
0.2
0.0
Original Spectrum
Fitted Spectrum
Fitted Peak 1
Fitted Peak 2
680 700 720 740 760 780 800
0.1
0.0
680 700 720 740 760 780 800
Wavenumber
ni-08_6h_07.txt
Intensity
1.0
0.8
0.6
0.4
0.2
0.0
Original Spectrum
Fitted Spectrum
Fitted Peak 1
Fitted Peak 2
680 700 720 740 760 780 800
0.1
0.0
680 700 720 740 760 780 800
Wavenumber
ni-08_6h_10.txt
Intensity
1.0
0.8
0.6
0.4
0.2
0.0
Original Spectrum
Fitted Spectrum
Fitted Peak 1
Fitted Peak 2
680 700 720 740 760 780 800
0.1
0.0
−0.1
680 700 720 740 760 780 800
Wavenumber

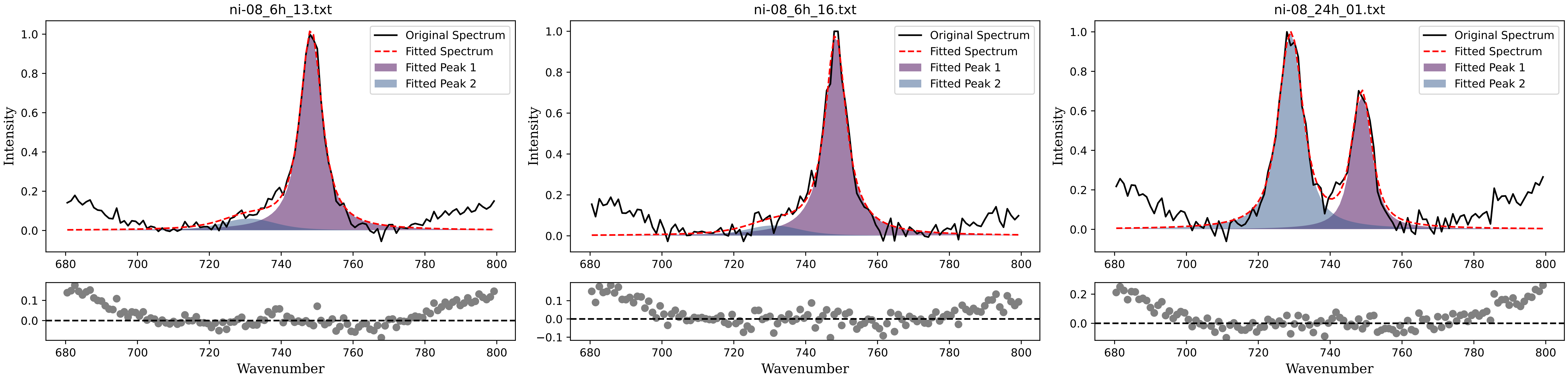

ni-08_6h_13.txt
Intensity
1.0
0.8
0.6
0.4
0.2
0.0
Original Spectrum
Fitted Spectrum
Fitted Peak 1
Fitted Peak 2
680 700 720 740 760 780 800
0.1
0.0
680 700 720 740 760 780 800
Wavenumber
ni-08_6h_16.txt
Intensity
1.0
0.8
0.6
0.4
0.2
0.0
Original Spectrum
Fitted Spectrum
Fitted Peak 1
Fitted Peak 2
680 700 720 740 760 780 800
0.1
0.0
−0.1
680 700 720 740 760 780 800
Wavenumber
ni-08_24h_01.txt
Intensity
1.0
0.8
0.6
0.4
0.2
0.0
Original Spectrum
Fitted Spectrum
Fitted Peak 1
Fitted Peak 2
680 700 720 740 760 780 800
0.2
0.0
680 700 720 740 760 780 800
Wavenumber

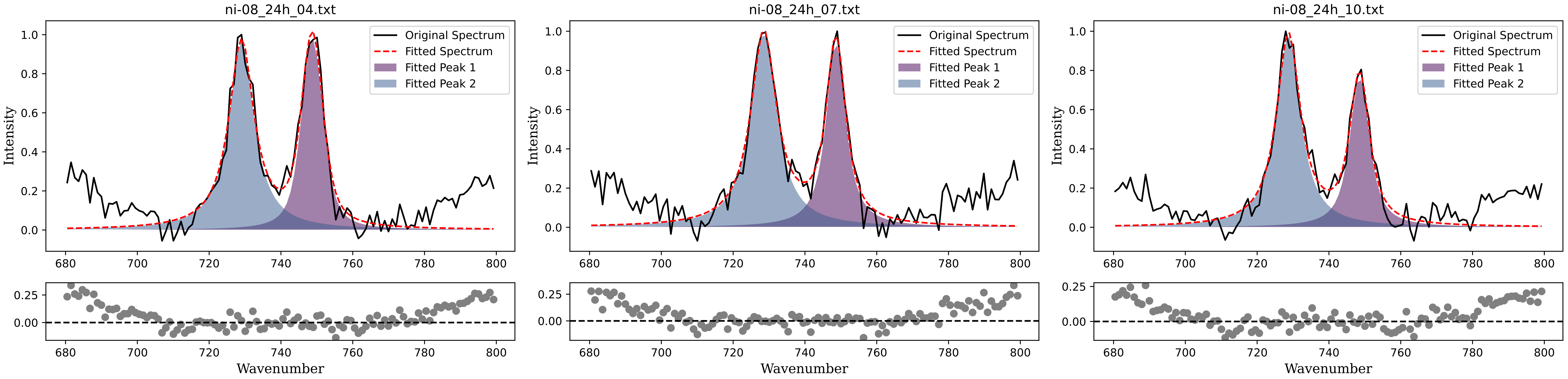

ni-08_24h_04.txt
Original Spectrum
Fitted Spectrum
Fitted Peak 1
Fitted Peak 2
Intensity
1.0
0.8
0.6
0.4
0.2
0.0
680 700 720 740 760 780 800
0.25
0.00
680 700 720 740 760 780 800
Wavenumber
ni-08_24h_07.txt
Original Spectrum
Fitted Spectrum
Fitted Peak 1
Fitted Peak 2
Intensity
1.0
0.8
0.6
0.4
0.2
0.0
680 700 720 740 760 780 800
0.25
0.00
680 700 720 740 760 780 800
Wavenumber
ni-08_24h_10.txt
Original Spectrum
Fitted Spectrum
Fitted Peak 1
Fitted Peak 2
Intensity
1.0
0.8
0.6
0.4
0.2
0.0
680 700 720 740 760 780 800
0.25
0.00
680 700 720 740 760 780 800
Wavenumber

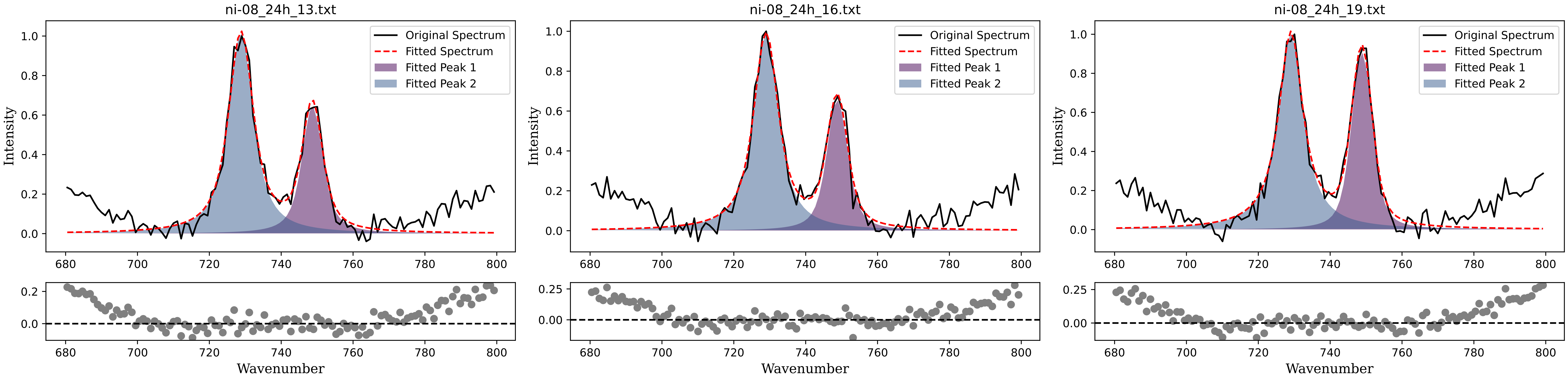

ni-08_24h_13.txt
Intensity
1.0
0.8
0.6
0.4
0.2
0.0
Original Spectrum
Fitted Spectrum
Fitted Peak 1
Fitted Peak 2
680 700 720 740 760 780 800
0.2
0.0
680 700 720 740 760 780 800
Wavenumber
ni-08_24h_16.txt
Intensity
1.0
0.8
0.6
0.4
0.2
0.0
Original Spectrum
Fitted Spectrum
Fitted Peak 1
Fitted Peak 2
680 700 720 740 760 780 800
0.25
0.00
680 700 720 740 760 780 800
Wavenumber
ni-08_24h_19.txt
Intensity
1.0
0.8
0.6
0.4
0.2
0.0
Original Spectrum
Fitted Spectrum
Fitted Peak 1
Fitted Peak 2
680 700 720 740 760 780 800
0.25
0.00
680 700 720 740 760 780 800
Wavenumber

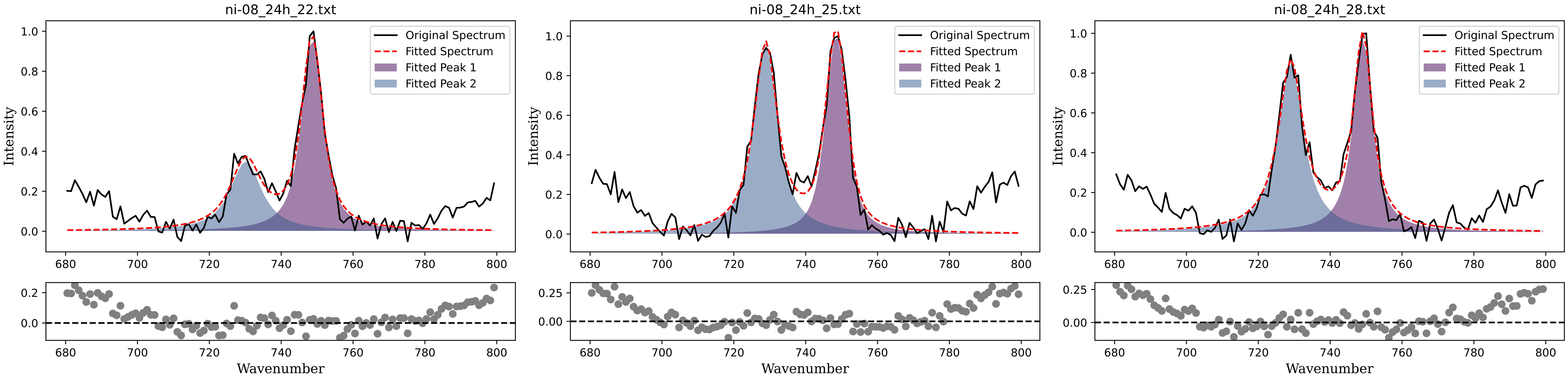

ni-08_24h_22.txt
Intensity
1.0
0.8
0.6
0.4
0.2
0.0
Original Spectrum
Fitted Spectrum
Fitted Peak 1
Fitted Peak 2
680 700 720 740 760 780 800
0.2
0.0
680 700 720 740 760 780 800
Wavenumber
ni-08_24h_25.txt
Intensity
1.0
0.8
0.6
0.4
0.2
0.0
Original Spectrum
Fitted Spectrum
Fitted Peak 1
Fitted Peak 2
680 700 720 740 760 780 800
0.25
0.00
680 700 720 740 760 780 800
Wavenumber
ni-08_24h_28.txt
Intensity
1.0
0.8
0.6
0.4
0.2
0.0
Original Spectrum
Fitted Spectrum
Fitted Peak 1
Fitted Peak 2
680 700 720 740 760 780 800
0.25
0.00
680 700 720 740 760 780 800
Wavenumber

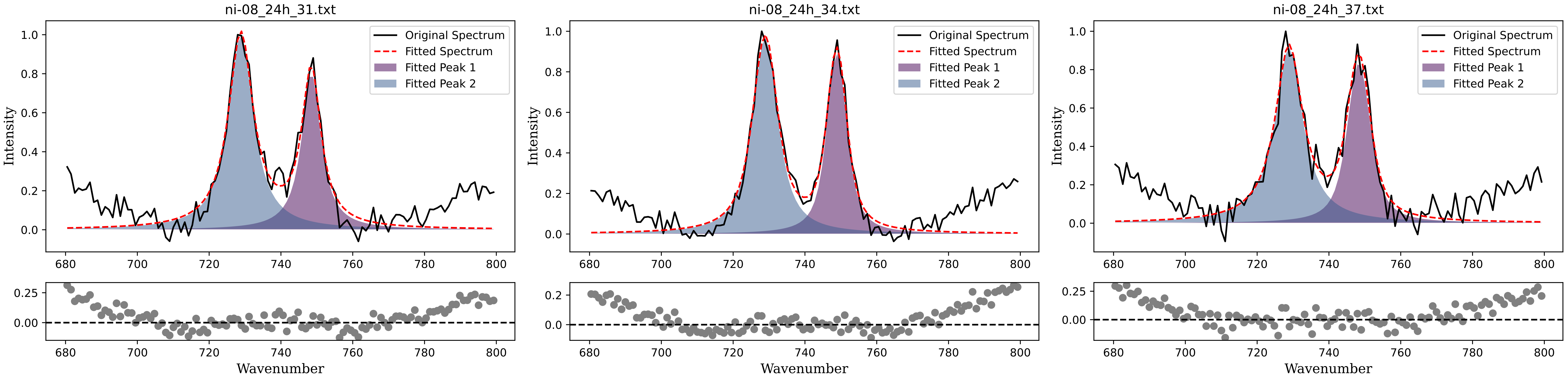

ni-08_24h_31.txt
Intensity
1.0
0.8
0.6
0.4
0.2
0.0
680 700 720 740 760 780 800
Original Spectrum
Fitted Spectrum
Fitted Peak 1
Fitted Peak 2
0.25
0.00
680 700 720 740 760 780 800
Wavenumber
ni-08_24h_34.txt
Intensity
1.0
0.8
0.6
0.4
0.2
0.0
680 700 720 740 760 780 800
Original Spectrum
Fitted Spectrum
Fitted Peak 1
Fitted Peak 2
0.2
0.0
680 700 720 740 760 780 800
Wavenumber
ni-08_24h_37.txt
Intensity
1.0
0.8
0.6
0.4
0.2
0.0
680 700 720 740 760 780 800
Original Spectrum
Fitted Spectrum
Fitted Peak 1
Fitted Peak 2
0.25
0.00
680 700 720 740 760 780 800
Wavenumber

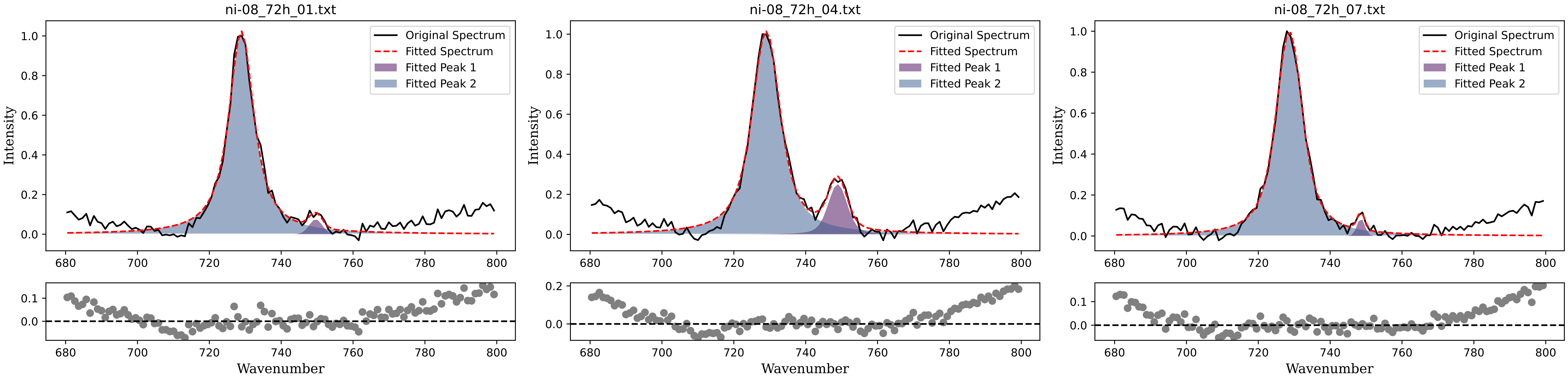

ni-08_72h_01.txt
Intensity
1.0
0.8
0.6
0.4
0.2
0.0
Original Spectrum
Fitted Spectrum
Fitted Peak 1
Fitted Peak 2
680 700 720 740 760 780 800
0.1
0.0
680 700 720 740 760 780 800
Wavenumber
ni-08_72h_04.txt
Intensity
1.0
0.8
0.6
0.4
0.2
0.0
Original Spectrum
Fitted Spectrum
Fitted Peak 1
Fitted Peak 2
680 700 720 740 760 780 800
0.2
0.0
680 700 720 740 760 780 800
Wavenumber
ni-08_72h_07.txt
Intensity
1.0
0.8
0.6
0.4
0.2
0.0
Original Spectrum
Fitted Spectrum
Fitted Peak 1
Fitted Peak 2
680 700 720 740 760 780 800
0.1
0.0
680 700 720 740 760 780 800
Wavenumber

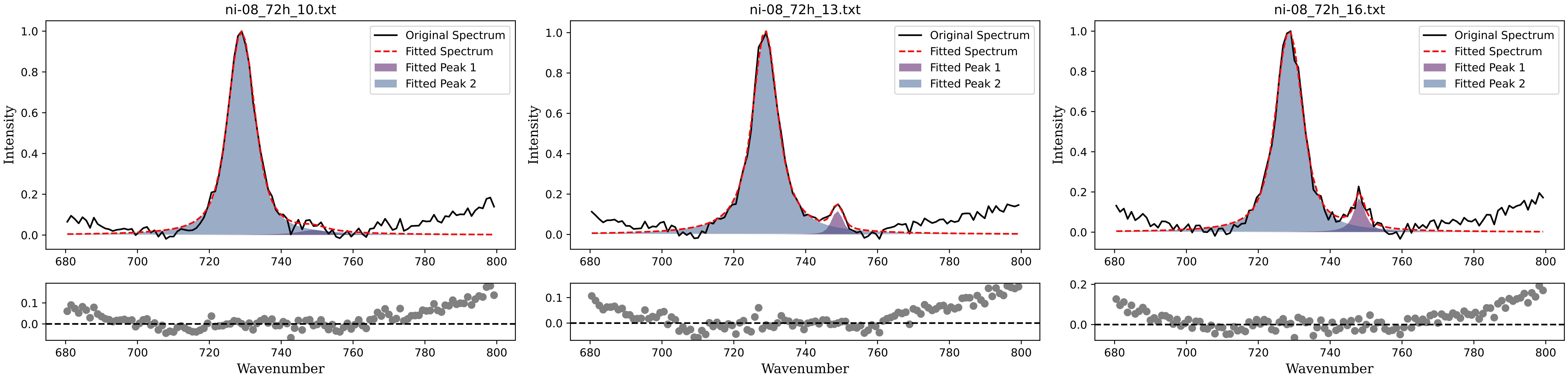


ni-08_72h_10.txt
Original Spectrum
Fitted Spectrum
Fitted Peak 1
Fitted Peak 2
Intensity
0.0
0.2
0.4
0.6
0.8
1.0
680
700
720
740
760
780
800
0.0
0.1
680
700
720
740
760
780
800
Wavenumber
ni-08_72h_13.txt
Original Spectrum
Fitted Spectrum
Fitted Peak 1
Fitted Peak 2
Intensity
0.0
0.2
0.4
0.6
0.8
1.0
680
700
720
740
760
780
800
0.0
0.1
680
700
720
740
760
780
800
Wavenumber
ni-08_72h_16.txt
Original Spectrum
Fitted Spectrum
Fitted Peak 1
Fitted Peak 2
Intensity
0.0
0.2
0.4
0.6
0.8
1.0
680
700
720
740
760
780
800
0.0
0.2
680
700
720
740
760
780
800
Wavenumber

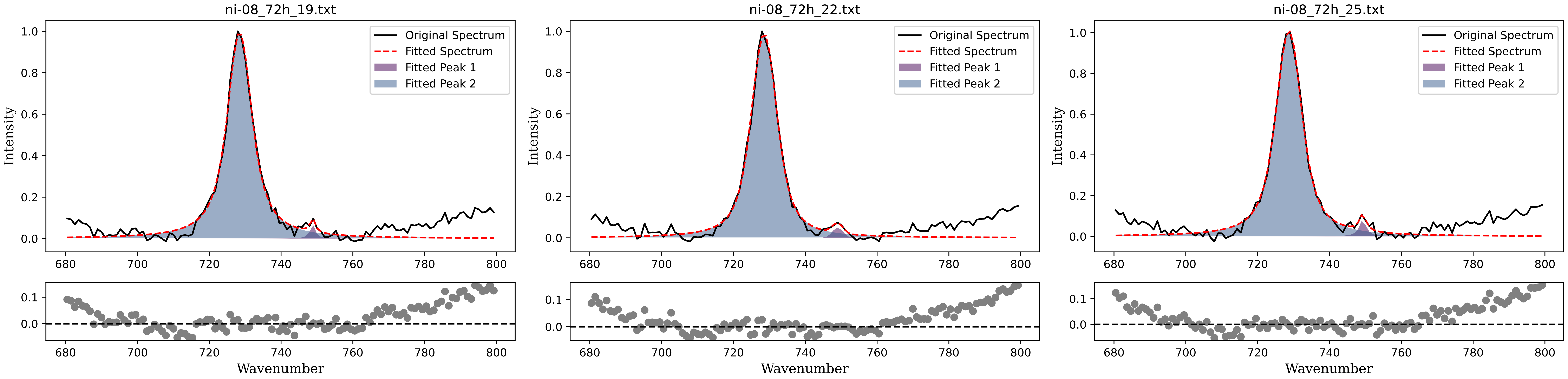


ni-08_72h_19.txt
Intensity
1.0
0.8
0.6
0.4
0.2
0.0
680 700 720 740 760 780 800
Original Spectrum
Fitted Spectrum
Fitted Peak 1
Fitted Peak 2
0.1
0.0
680 700 720 740 760 780 800
Wavenumber
ni-08_72h_22.txt
Intensity
1.0
0.8
0.6
0.4
0.2
0.0
680 700 720 740 760 780 800
Original Spectrum
Fitted Spectrum
Fitted Peak 1
Fitted Peak 2
0.1
0.0
680 700 720 740 760 780 800
Wavenumber
ni-08_72h_25.txt
Intensity
1.0
0.8
0.6
0.4
0.2
0.0
680 700 720 740 760 780 800
Original Spectrum
Fitted Spectrum
Fitted Peak 1
Fitted Peak 2
0.1
0.0
680 700 720 740 760 780 800
Wavenumber

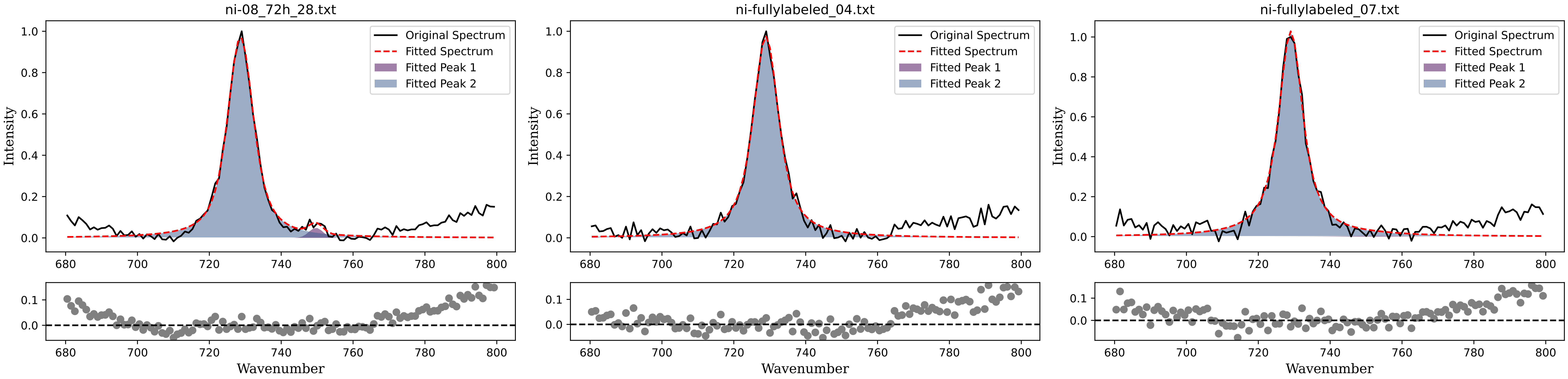

ni-08_72h_28.txt
Intensity
1.0
0.8
0.6
0.4
0.2
0.0
Original Spectrum
Fitted Spectrum
Fitted Peak 1
Fitted Peak 2
680 700 720 740 760 780 800
0.1
0.0
680 700 720 740 760 780 800
Wavenumber
ni-fullylabeled_04.txt
Intensity
1.0
0.8
0.6
0.4
0.2
0.0
Original Spectrum
Fitted Spectrum
Fitted Peak 1
Fitted Peak 2
680 700 720 740 760 780 800
0.1
0.0
680 700 720 740 760 780 800
Wavenumber
ni-fullylabeled_07.txt
Intensity
1.0
0.8
0.6
0.4
0.2
0.0
Original Spectrum
Fitted Spectrum
Fitted Peak 1
Fitted Peak 2
680 700 720 740 760 780 800
0.1
0.0
680 700 720 740 760 780 800
Wavenumber

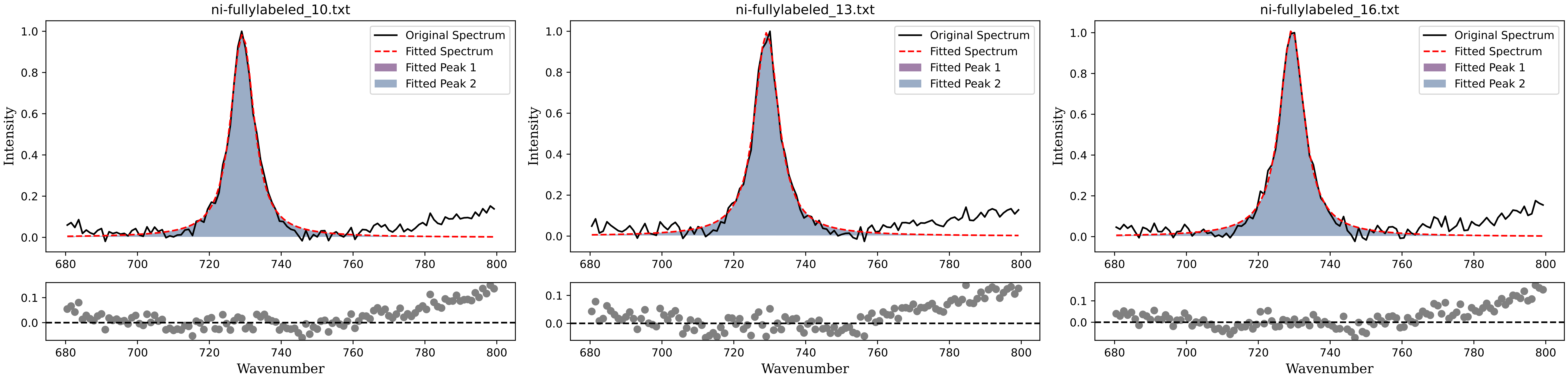

ni-fullylabeled_10.txt
Intensity
1.0
0.8
0.6
0.4
0.2
0.0
680 700 720 740 760 780 800
Original Spectrum
Fitted Spectrum
Fitted Peak 1
Fitted Peak 2
0.1
0.0
680 700 720 740 760 780 800
Wavenumber
ni-fullylabeled_13.txt
Intensity
1.0
0.8
0.6
0.4
0.2
0.0
680 700 720 740 760 780 800
Original Spectrum
Fitted Spectrum
Fitted Peak 1
Fitted Peak 2
0.1
0.0
680 700 720 740 760 780 800
Wavenumber
ni-fullylabeled_16.txt
Intensity
1.0
0.8
0.6
0.4
0.2
0.0
680 700 720 740 760 780 800
Original Spectrum
Fitted Spectrum
Fitted Peak 1
Fitted Peak 2
0.1
0.0
680 700 720 740 760 780 800
Wavenumber

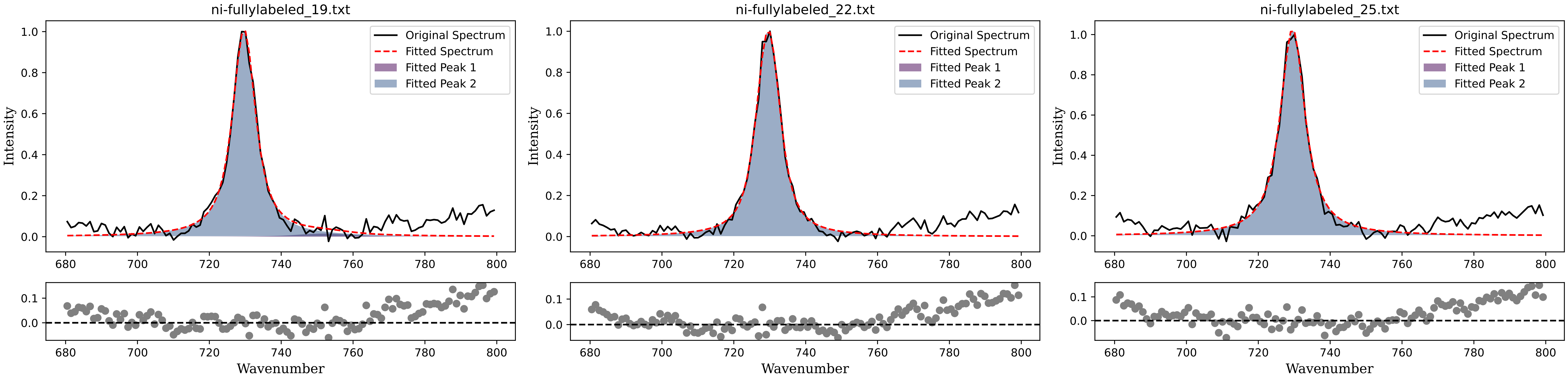

ni-fullylabeled_19.txt
Original Spectrum
Fitted Spectrum
Fitted Peak 1
Fitted Peak 2
Intensity
0.0 0.2 0.4 0.6 0.8 1.0
680 700 720 740 760 780 800
0.0 0.1
680 700 720 740 760 780 800
Wavenumber
ni-fullylabeled_22.txt
Original Spectrum
Fitted Spectrum
Fitted Peak 1
Fitted Peak 2
Intensity
0.0 0.2 0.4 0.6 0.8 1.0
680 700 720 740 760 780 800
0.0 0.1
680 700 720 740 760 780 800
Wavenumber
ni-fullylabeled_25.txt
Original Spectrum
Fitted Spectrum
Fitted Peak 1
Fitted Peak 2
Intensity
0.0 0.2 0.4 0.6 0.8 1.0
680 700 720 740 760 780 800
0.0 0.1
680 700 720 740 760 780 800
Wavenumber

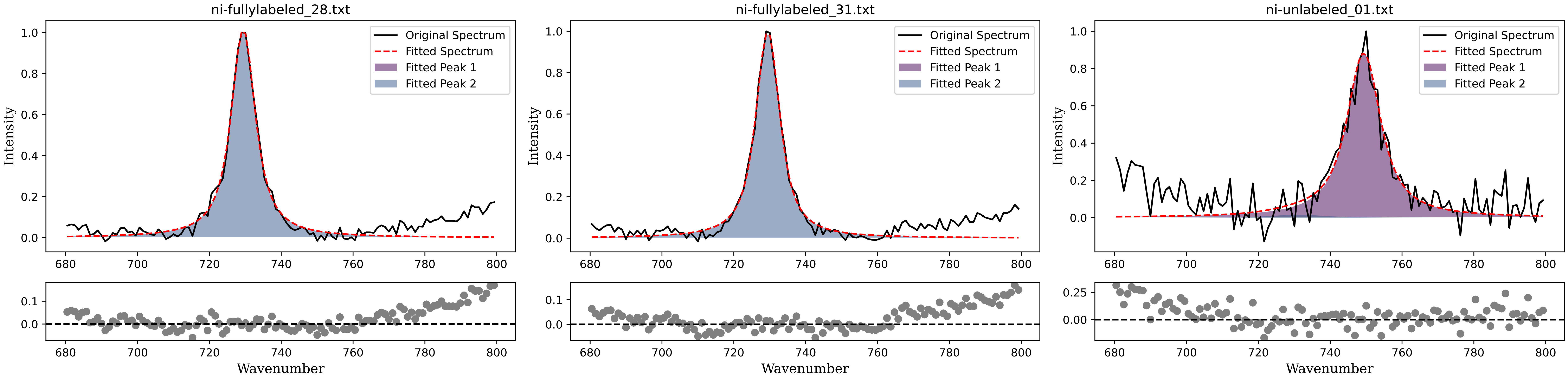

ni-fullylabeled_28.txt
Original Spectrum
Fitted Spectrum
Fitted Peak 1
Fitted Peak 2
Intensity
1.0
0.8
0.6
0.4
0.2
0.0
680 700 720 740 760 780 800
0.1
0.0
680 700 720 740 760 780 800
Wavenumber
ni-fullylabeled_31.txt
Original Spectrum
Fitted Spectrum
Fitted Peak 1
Fitted Peak 2
Intensity
1.0
0.8
0.6
0.4
0.2
0.0
680 700 720 740 760 780 800
0.1
0.0
680 700 720 740 760 780 800
Wavenumber
ni-unlabeled_01.txt
Original Spectrum
Fitted Spectrum
Fitted Peak 1
Fitted Peak 2
Intensity
1.0
0.8
0.6
0.4
0.2
0.0
680 700 720 740 760 780 800
0.25
0.00
680 700 720 740 760 780 800
Wavenumber

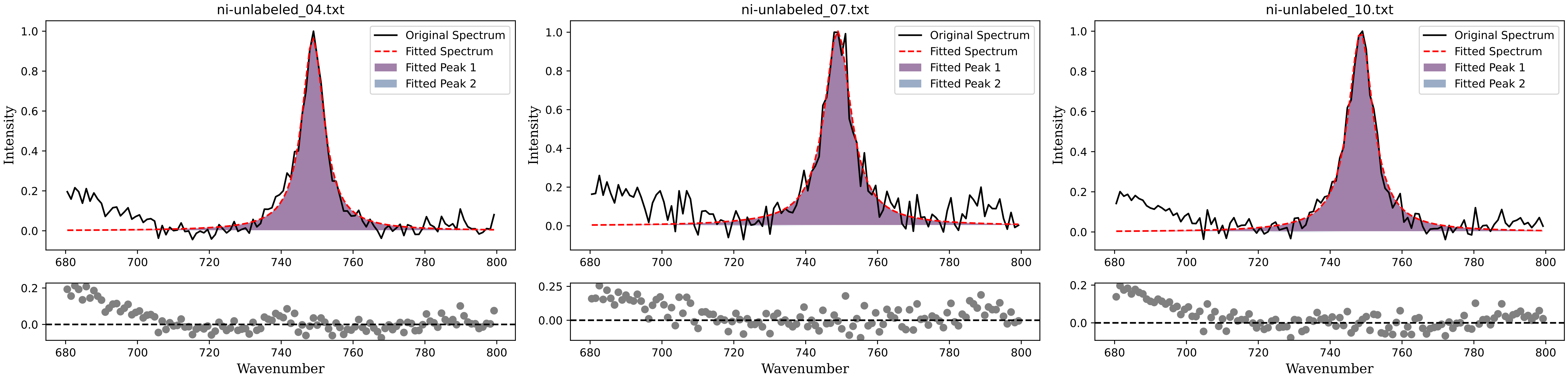

ni-unlabeled_04.txt
Intensity
1.0
0.8
0.6
0.4
0.2
0.0
Original Spectrum
Fitted Spectrum
Fitted Peak 1
Fitted Peak 2
680
700
720
740
760
780
800
0.2
0.0
680
700
720
740
760
780
800
Wavenumber
ni-unlabeled_07.txt
Intensity
1.0
0.8
0.6
0.4
0.2
0.0
Original Spectrum
Fitted Spectrum
Fitted Peak 1
Fitted Peak 2
680
700
720
740
760
780
800
0.25
0.00
680
700
720
740
760
780
800
Wavenumber
ni-unlabeled_10.txt
Intensity
1.0
0.8
0.6
0.4
0.2
0.0
Original Spectrum
Fitted Spectrum
Fitted Peak 1
Fitted Peak 2
680
700
720
740
760
780
800
0.2
0.0
680
700
720
740
760
780
800
Wavenumber

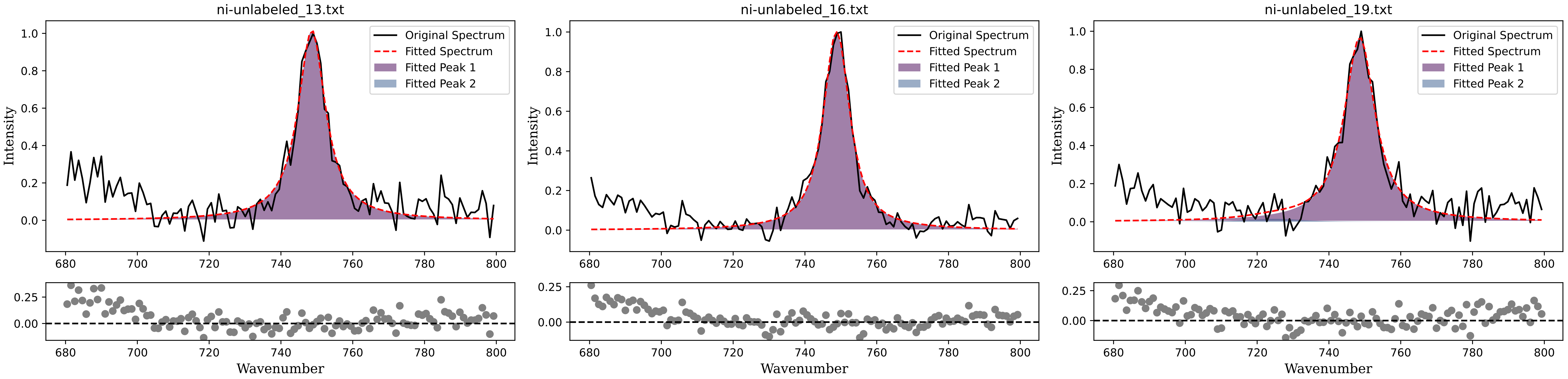


ni-unlabeled_13.txt
Intensity
1.0
0.8
0.6
0.4
0.2
0.0
Original Spectrum
Fitted Spectrum
Fitted Peak 1
Fitted Peak 2
680 700 720 740 760 780 800
0.25
0.00
680 700 720 740 760 780 800
Wavenumber
ni-unlabeled_16.txt
Intensity
1.0
0.8
0.6
0.4
0.2
0.0
Original Spectrum
Fitted Spectrum
Fitted Peak 1
Fitted Peak 2
680 700 720 740 760 780 800
0.25
0.00
680 700 720 740 760 780 800
Wavenumber
ni-unlabeled_19.txt
Intensity
1.0
0.8
0.6
0.4
0.2
0.0
Original Spectrum
Fitted Spectrum
Fitted Peak 1
Fitted Peak 2
680 700 720 740 760 780 800
0.25
0.00
680 700 720 740 760 780 800
Wavenumber

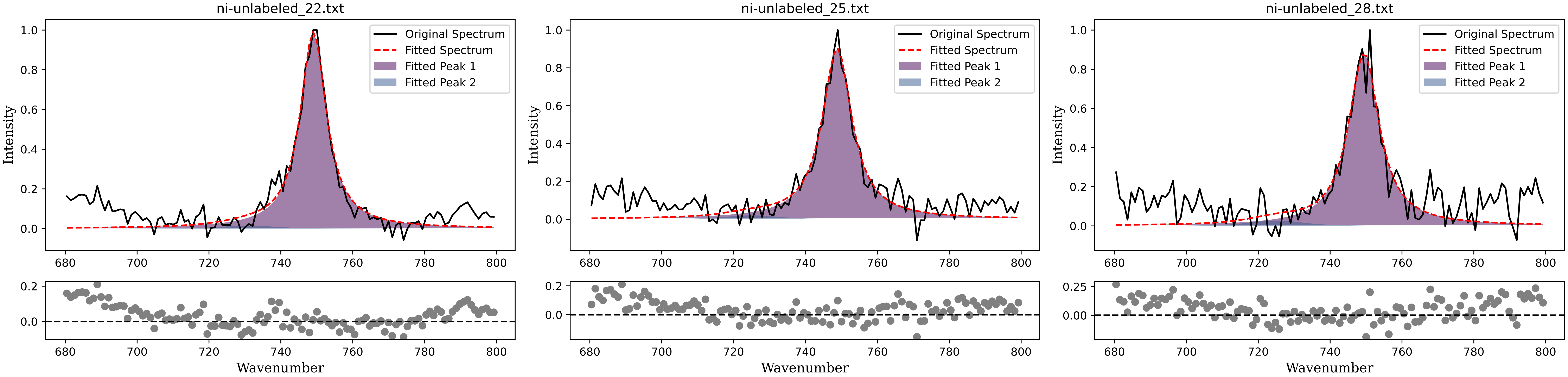

ni-unlabeled_22.txt
Original Spectrum
Fitted Spectrum
Fitted Peak 1
Fitted Peak 2
Intensity
1.0
0.8
0.6
0.4
0.2
0.0
680 700 720 740 760 780 800
0.2
0.0
680 700 720 740 760 780 800
Wavenumber
ni-unlabeled_25.txt
Original Spectrum
Fitted Spectrum
Fitted Peak 1
Fitted Peak 2
Intensity
1.0
0.8
0.6
0.4
0.2
0.0
680 700 720 740 760 780 800
0.2
0.0
680 700 720 740 760 780 800
Wavenumber
ni-unlabeled_28.txt
Original Spectrum
Fitted Spectrum
Fitted Peak 1
Fitted Peak 2
Intensity
1.0
0.8
0.6
0.4
0.2
0.0
680 700 720 740 760 780 800
0.25
0.00
680 700 720 740 760 780 800
Wavenumber

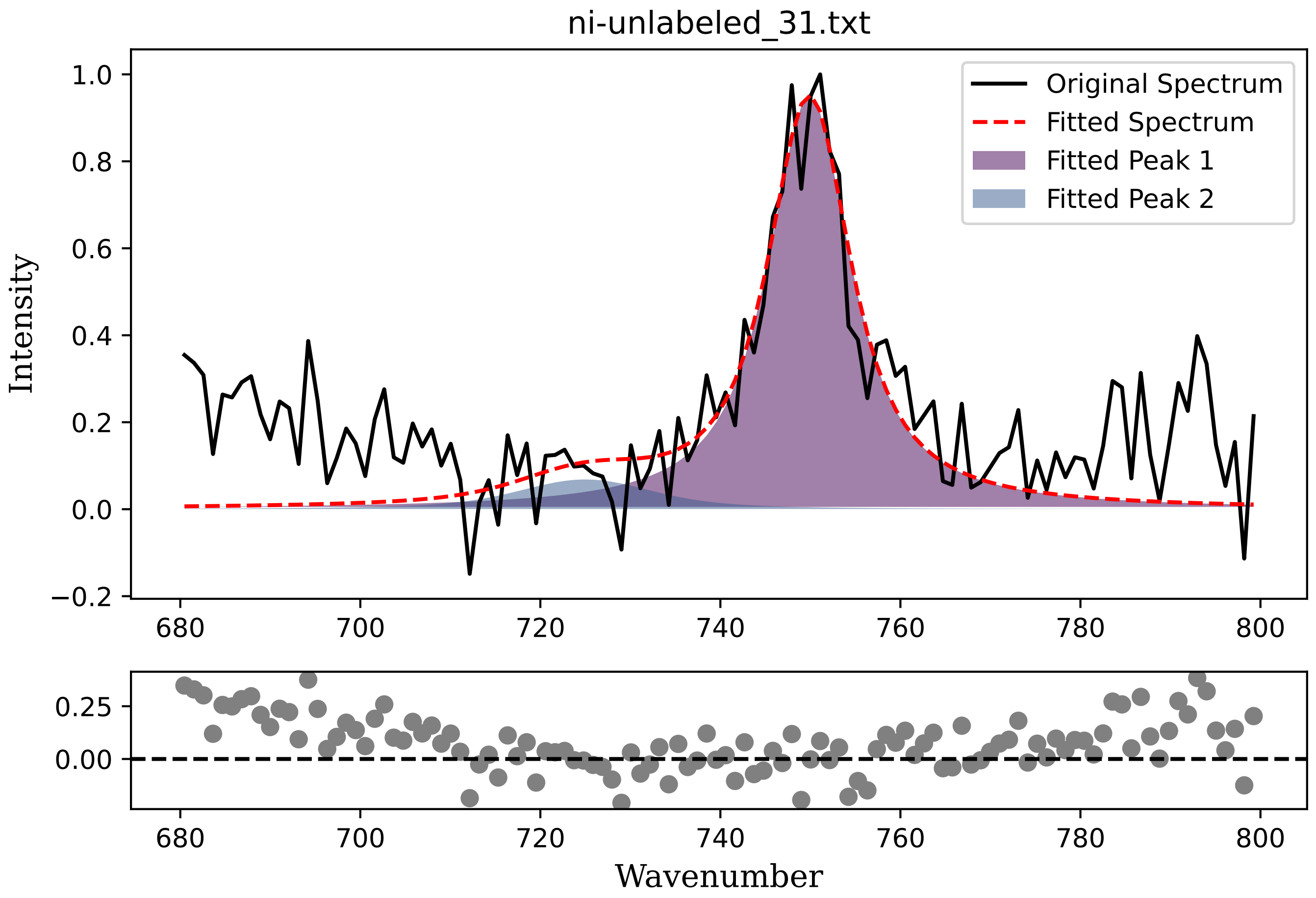

ni-unlabeled_31.txt
Intensity
1.0
0.8
0.6
0.4
0.2
0.0
−0.2
Original Spectrum
Fitted Spectrum
Fitted Peak 1
Fitted Peak 2
680 700 720 740 760 780 800
0.25
0.00
680 700 720 740 760 780 800
Wavenumber
