## Supplementary material for "Quantitative Single-Cell Stable Isotope Probing of microorganisms using Heme *c*-Based Resonance Raman Microspectroscopy": Images that show the peak fitting on phenylalanine peaks

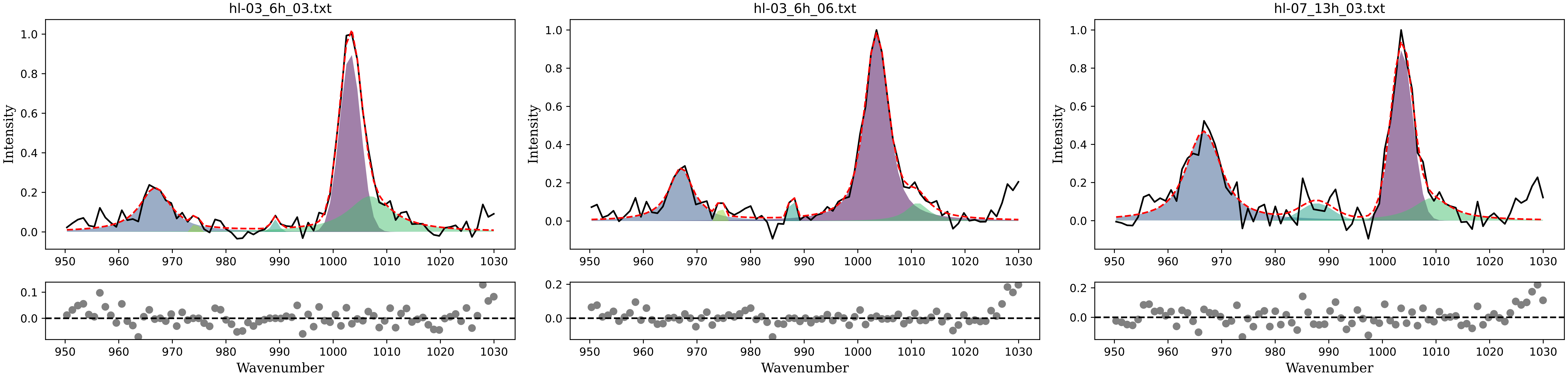

hl-03_6h_03.txt
Intensity
1.0
0.8
0.6
0.4
0.2
0.0
950 960 970 980 990 1000 1010 1020 1030
0.1
0.0
950 960 970 980 990 1000 1010 1020 1030
Wavenumber
hl-03_6h_06.txt
Intensity
1.0
0.8
0.6
0.4
0.2
0.0
950 960 970 980 990 1000 1010 1020 1030
0.2
0.0
950 960 970 980 990 1000 1010 1020 1030
Wavenumber
hl-07_13h_03.txt
Intensity
1.0
0.8
0.6
0.4
0.2
0.0
950 960 970 980 990 1000 1010 1020 1030
0.2
0.0
950 960 970 980 990 1000 1010 1020 1030
Wavenumber

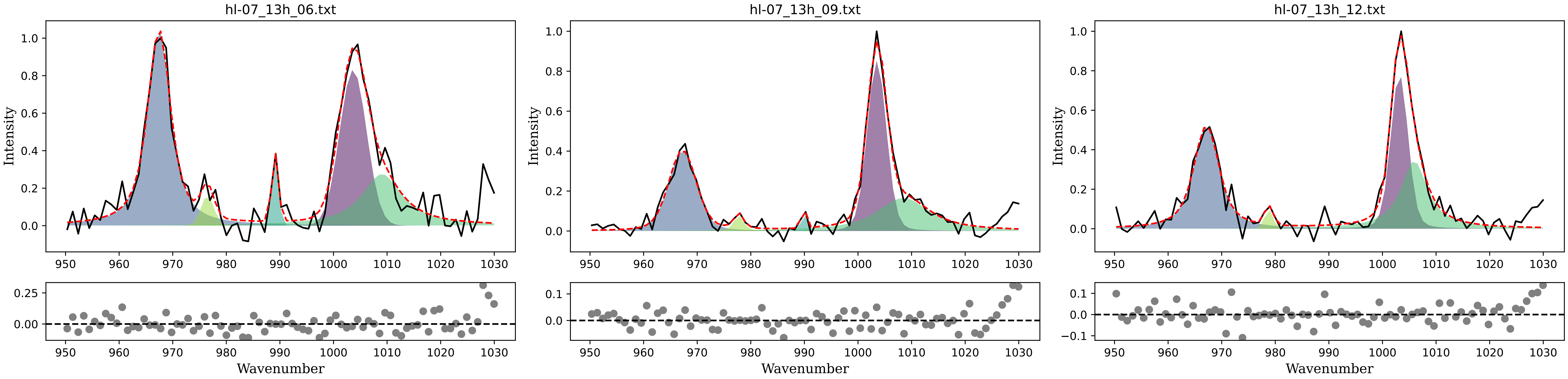

hl-07_13h_06.txt
Intensity
1.0
0.8
0.6
0.4
0.2
0.0
950 960 970 980 990 1000 1010 1020 1030
0.25
0.00
950 960 970 980 990 1000 1010 1020 1030
Wavenumber
hl-07_13h_09.txt
Intensity
1.0
0.8
0.6
0.4
0.2
0.0
950 960 970 980 990 1000 1010 1020 1030
0.1
0.0
950 960 970 980 990 1000 1010 1020 1030
Wavenumber
hl-07_13h_12.txt
Intensity
1.0
0.8
0.6
0.4
0.2
0.0
950 960 970 980 990 1000 1010 1020 1030
0.1
0.0
−0.1
950 960 970 980 990 1000 1010 1020 1030
Wavenumber

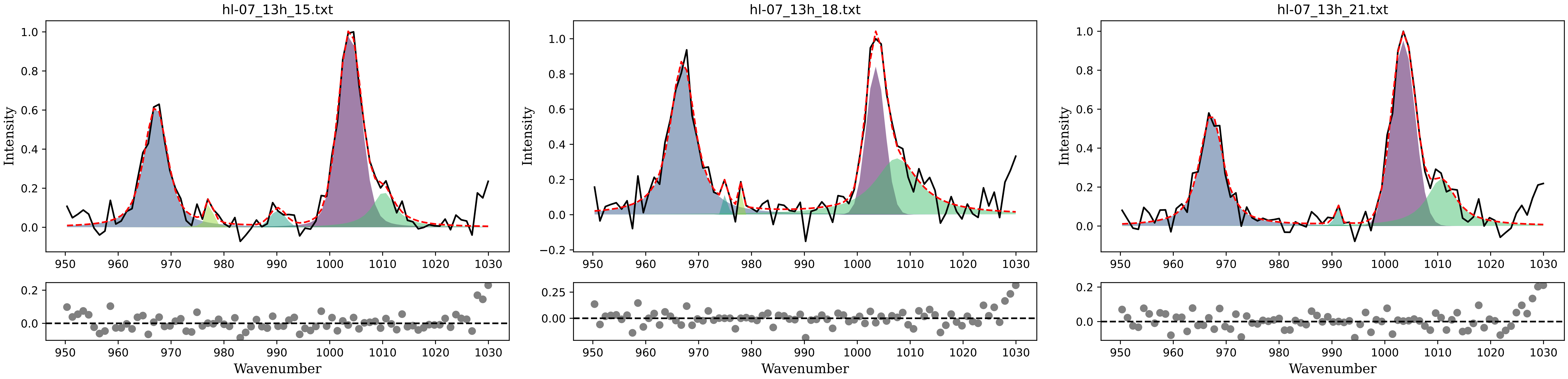

hl-07_13h_15.txt
Intensity
1.0
0.8
0.6
0.4
0.2
0.0
950 960 970 980 990 1000 1010 1020 1030
0.2
0.0
950 960 970 980 990 1000 1010 1020 1030
Wavenumber
hl-07_13h_18.txt
Intensity
1.0
0.8
0.6
0.4
0.2
0.0
−0.2
950 960 970 980 990 1000 1010 1020 1030
0.25
0.00
950 960 970 980 990 1000 1010 1020 1030
Wavenumber
hl-07_13h_21.txt
Intensity
1.0
0.8
0.6
0.4
0.2
0.0
950 960 970 980 990 1000 1010 1020 1030
0.2
0.0
950 960 970 980 990 1000 1010 1020 1030
Wavenumber

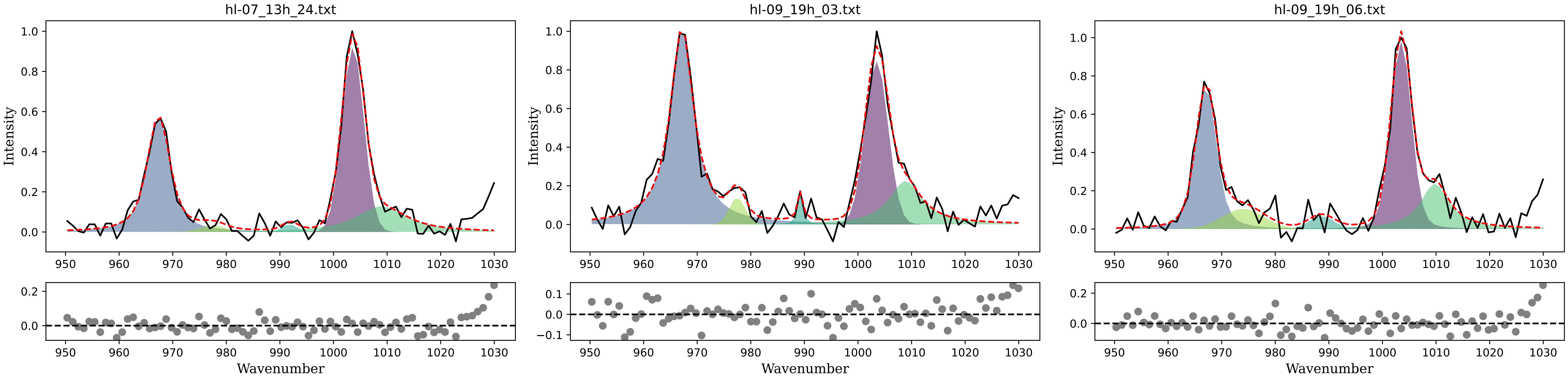

hl-07_13h_24.txt
Intensity
0.0 0.2 0.4 0.6 0.8 1.0
950 960 970 980 990 1000 1010 1020 1030
0.0 0.2
950 960 970 980 990 1000 1010 1020 1030
Wavenumber
hl-09_19h_03.txt
Intensity
0.0 0.2 0.4 0.6 0.8 1.0
950 960 970 980 990 1000 1010 1020 1030
−0.1 0.0 0.1
950 960 970 980 990 1000 1010 1020 1030
Wavenumber
hl-09_19h_06.txt
Intensity
0.0 0.2 0.4 0.6 0.8 1.0
950 960 970 980 990 1000 1010 1020 1030
0.0 0.2
950 960 970 980 990 1000 1010 1020 1030
Wavenumber

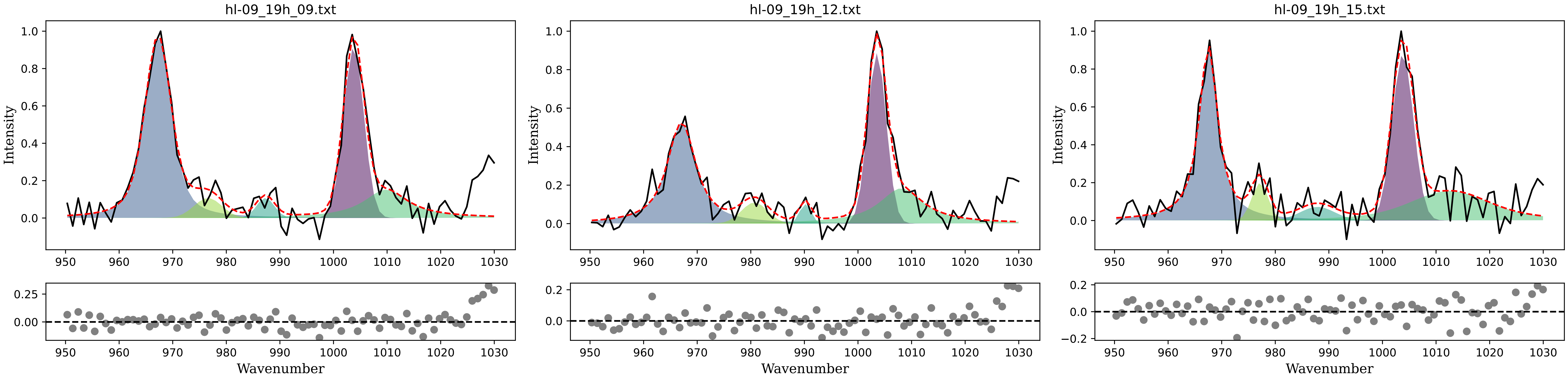

hl-09_19h_09.txt
Intensity
1.0
0.8
0.6
0.4
0.2
0.0
950 960 970 980 990 1000 1010 1020 1030
0.25
0.00
950 960 970 980 990 1000 1010 1020 1030
Wavenumber
hl-09_19h_12.txt
Intensity
1.0
0.8
0.6
0.4
0.2
0.0
950 960 970 980 990 1000 1010 1020 1030
0.2
0.0
950 960 970 980 990 1000 1010 1020 1030
Wavenumber
hl-09_19h_15.txt
Intensity
1.0
0.8
0.6
0.4
0.2
0.0
950 960 970 980 990 1000 1010 1020 1030
0.2
0.0
−0.2
950 960 970 980 990 1000 1010 1020 1030
Wavenumber

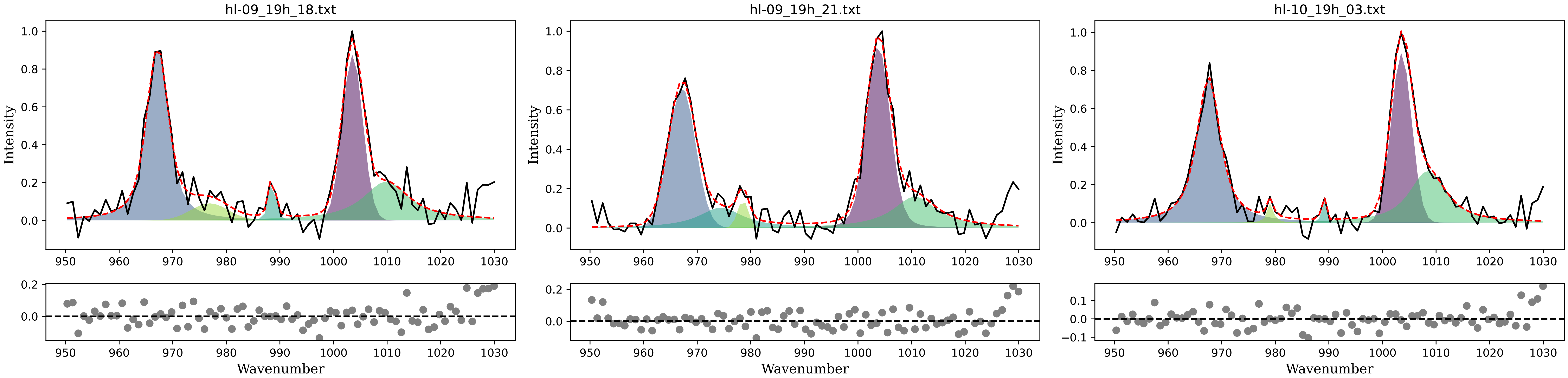

hl-09_19h_18.txt
Intensity
0.0 0.2 0.4 0.6 0.8 1.0
950 960 970 980 990 1000 1010 1020 1030
0.0 0.2
950 960 970 980 990 1000 1010 1020 1030
Wavenumber
hl-09_19h_21.txt
Intensity
0.0 0.2 0.4 0.6 0.8 1.0
950 960 970 980 990 1000 1010 1020 1030
0.0 0.2
950 960 970 980 990 1000 1010 1020 1030
Wavenumber
hl-10_19h_03.txt
Intensity
0.0 0.2 0.4 0.6 0.8 1.0
950 960 970 980 990 1000 1010 1020 1030
−0.1 0.0 0.1
950 960 970 980 990 1000 1010 1020 1030
Wavenumber

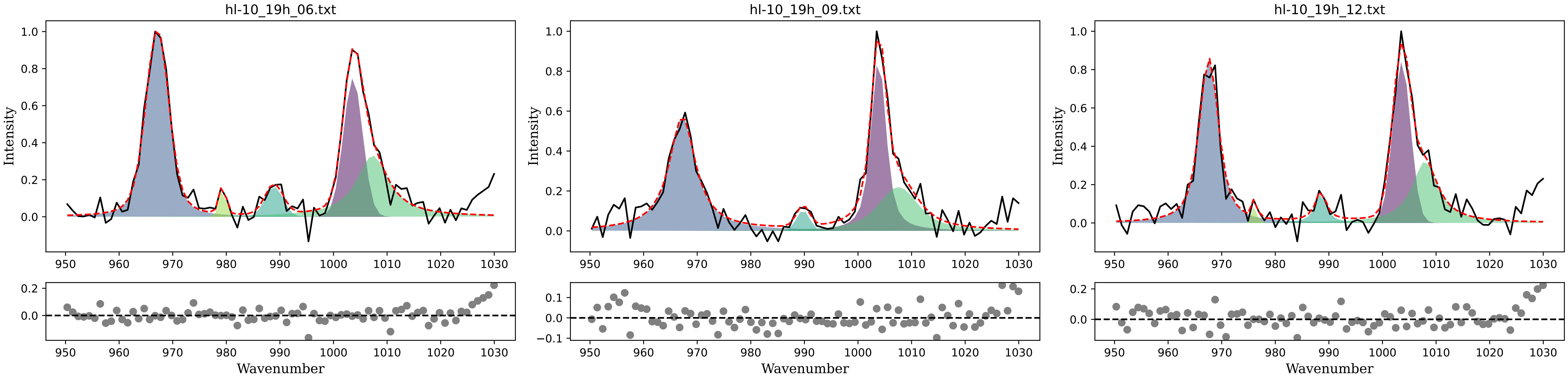

hl-10_19h_06.txt
Intensity
1.0
0.8
0.6
0.4
0.2
0.0
950 960 970 980 990 1000 1010 1020 1030
0.2
0.0
950 960 970 980 990 1000 1010 1020 1030
Wavenumber
hl-10_19h_09.txt
Intensity
1.0
0.8
0.6
0.4
0.2
0.0
950 960 970 980 990 1000 1010 1020 1030
0.1
0.0
−0.1
950 960 970 980 990 1000 1010 1020 1030
Wavenumber
hl-10_19h_12.txt
Intensity
1.0
0.8
0.6
0.4
0.2
0.0
950 960 970 980 990 1000 1010 1020 1030
0.2
0.0
950 960 970 980 990 1000 1010 1020 1030
Wavenumber

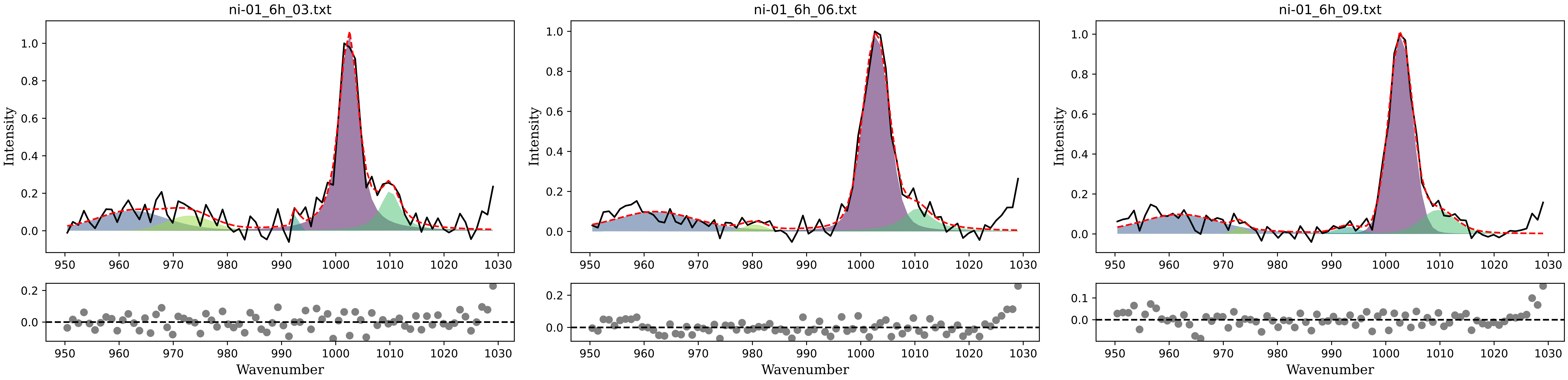

ni-01_6h_03.txt
Intensity
0.0 0.2 0.4 0.6 0.8 1.0
950 960 970 980 990 1000 1010 1020 1030
0.0 0.2
950 960 970 980 990 1000 1010 1020 1030
Wavenumber
ni-01_6h_06.txt
Intensity
0.0 0.2 0.4 0.6 0.8 1.0
950 960 970 980 990 1000 1010 1020 1030
0.0 0.2
950 960 970 980 990 1000 1010 1020 1030
Wavenumber
ni-01_6h_09.txt
Intensity
0.0 0.2 0.4 0.6 0.8 1.0
950 960 970 980 990 1000 1010 1020 1030
0.0 0.1
950 960 970 980 990 1000 1010 1020 1030
Wavenumber

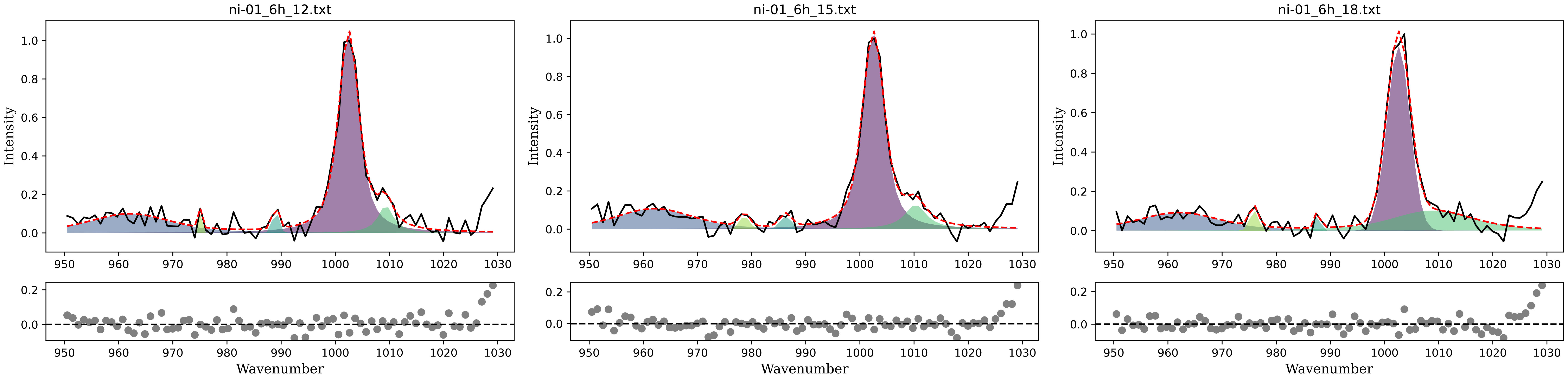

ni-01_6h_12.txt
Intensity
1.0
0.8
0.6
0.4
0.2
0.0
950 960 970 980 990 1000 1010 1020 1030
0.2
0.0
950 960 970 980 990 1000 1010 1020 1030
Wavenumber
ni-01_6h_15.txt
Intensity
1.0
0.8
0.6
0.4
0.2
0.0
950 960 970 980 990 1000 1010 1020 1030
0.2
0.0
950 960 970 980 990 1000 1010 1020 1030
Wavenumber
ni-01_6h_18.txt
Intensity
1.0
0.8
0.6
0.4
0.2
0.0
950 960 970 980 990 1000 1010 1020 1030
0.2
0.0
950 960 970 980 990 1000 1010 1020 1030
Wavenumber

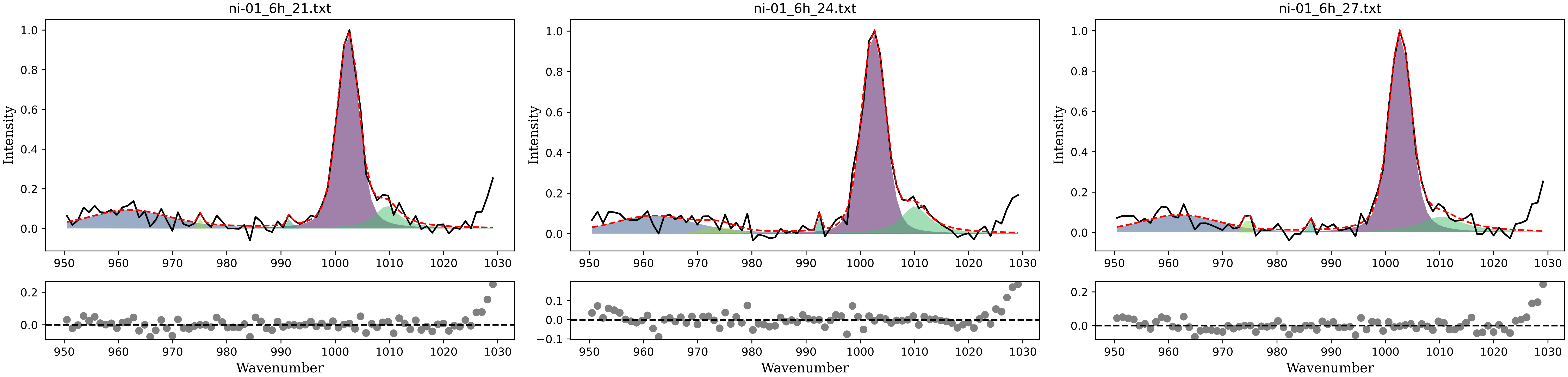

ni-01_6h_21.txt
Intensity
1.0
0.8
0.6
0.4
0.2
0.0
950 960 970 980 990 1000 1010 1020 1030
0.2
0.0
950 960 970 980 990 1000 1010 1020 1030
Wavenumber
ni-01_6h_24.txt
Intensity
1.0
0.8
0.6
0.4
0.2
0.0
950 960 970 980 990 1000 1010 1020 1030
0.1
0.0
−0.1
950 960 970 980 990 1000 1010 1020 1030
Wavenumber
ni-01_6h_27.txt
Intensity
1.0
0.8
0.6
0.4
0.2
0.0
950 960 970 980 990 1000 1010 1020 1030
0.2
0.0
950 960 970 980 990 1000 1010 1020 1030
Wavenumber

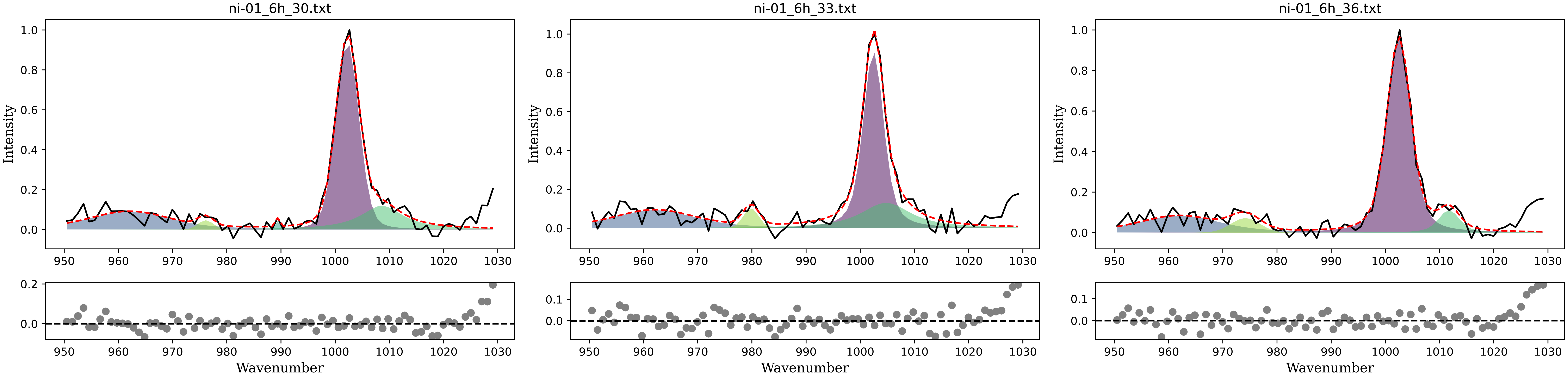

ni-01_6h_30.txt
Intensity
1.0
0.8
0.6
0.4
0.2
0.0
950 960 970 980 990 1000 1010 1020 1030
0.2
0.0
950 960 970 980 990 1000 1010 1020 1030
Wavenumber
ni-01_6h_33.txt
Intensity
1.0
0.8
0.6
0.4
0.2
0.0
950 960 970 980 990 1000 1010 1020 1030
0.1
0.0
950 960 970 980 990 1000 1010 1020 1030
Wavenumber
ni-01_6h_36.txt
Intensity
1.0
0.8
0.6
0.4
0.2
0.0
950 960 970 980 990 1000 1010 1020 1030
0.1
0.0
950 960 970 980 990 1000 1010 1020 1030
Wavenumber

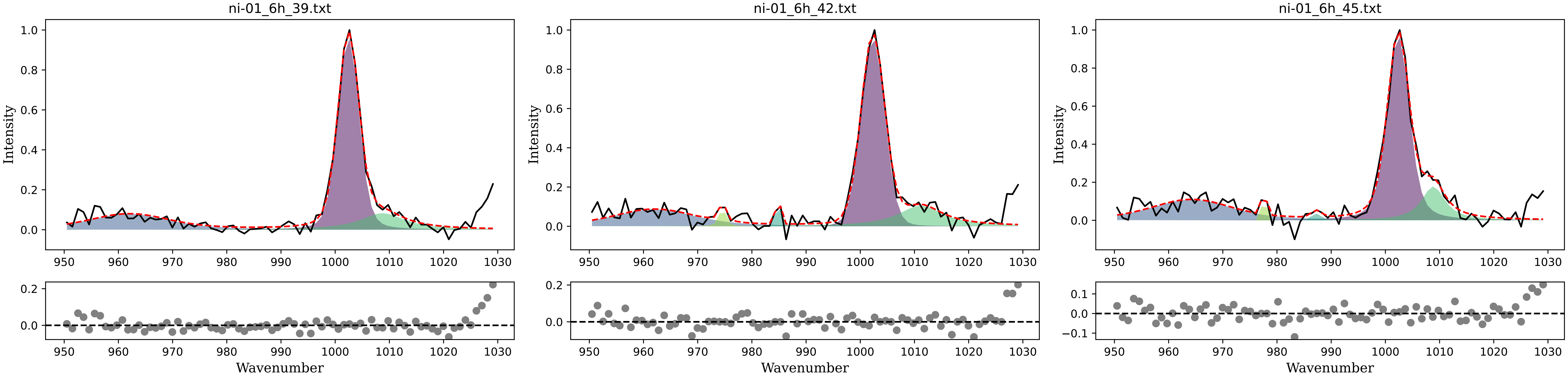

ni-01_6h_39.txt
Intensity
1.0
0.8
0.6
0.4
0.2
0.0
950 960 970 980 990 1000 1010 1020 1030
0.2
0.0
950 960 970 980 990 1000 1010 1020 1030
Wavenumber
ni-01_6h_42.txt
Intensity
1.0
0.8
0.6
0.4
0.2
0.0
950 960 970 980 990 1000 1010 1020 1030
0.2
0.0
950 960 970 980 990 1000 1010 1020 1030
Wavenumber
ni-01_6h_45.txt
Intensity
1.0
0.8
0.6
0.4
0.2
0.0
950 960 970 980 990 1000 1010 1020 1030
0.1
0.0
−0.1
950 960 970 980 990 1000 1010 1020 1030
Wavenumber

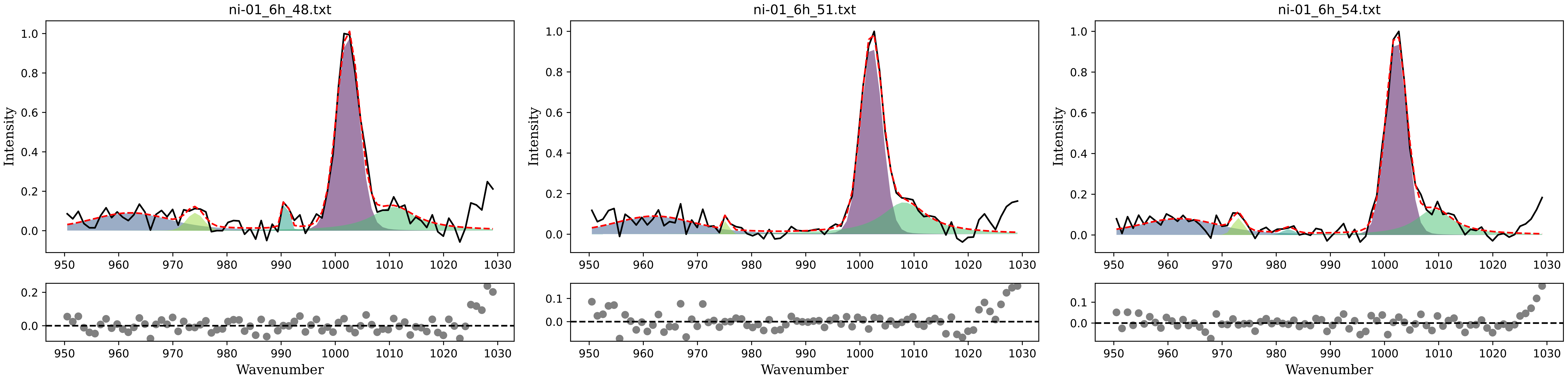

ni-01_6h_48.txt
Intensity
1.0
0.8
0.6
0.4
0.2
0.0
950 960 970 980 990 1000 1010 1020 1030
0.2
0.0
950 960 970 980 990 1000 1010 1020 1030
Wavenumber
ni-01_6h_51.txt
Intensity
1.0
0.8
0.6
0.4
0.2
0.0
950 960 970 980 990 1000 1010 1020 1030
0.1
0.0
950 960 970 980 990 1000 1010 1020 1030
Wavenumber
ni-01_6h_54.txt
Intensity
1.0
0.8
0.6
0.4
0.2
0.0
950 960 970 980 990 1000 1010 1020 1030
0.1
0.0
950 960 970 980 990 1000 1010 1020 1030
Wavenumber

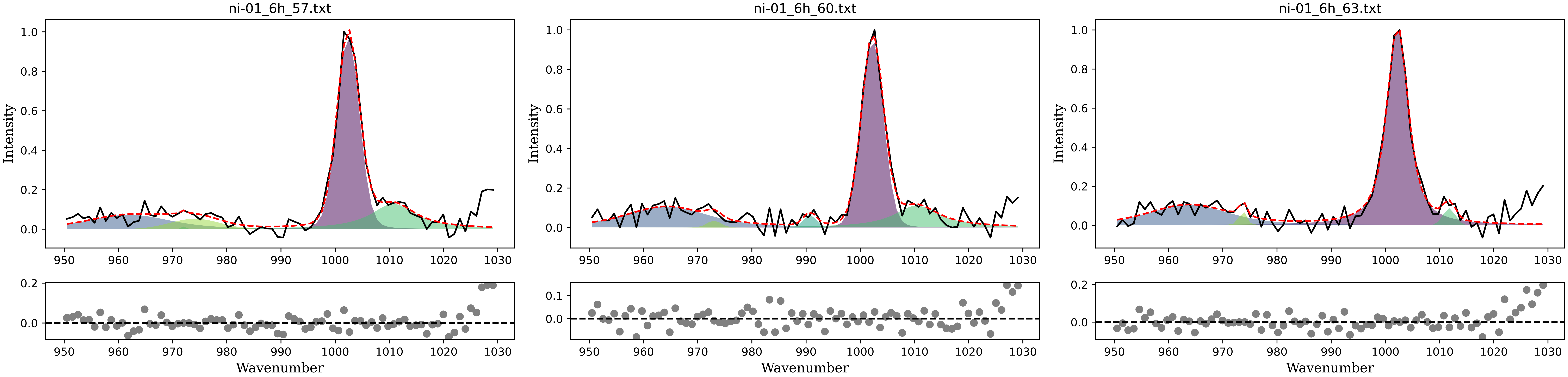

ni-01_6h_57.txt
Intensity
1.0
0.8
0.6
0.4
0.2
0.0
950 960 970 980 990 1000 1010 1020 1030
0.2
0.0
950 960 970 980 990 1000 1010 1020 1030
Wavenumber
ni-01_6h_60.txt
Intensity
1.0
0.8
0.6
0.4
0.2
0.0
950 960 970 980 990 1000 1010 1020 1030
0.1
0.0
950 960 970 980 990 1000 1010 1020 1030
Wavenumber
ni-01_6h_63.txt
Intensity
1.0
0.8
0.6
0.4
0.2
0.0
950 960 970 980 990 1000 1010 1020 1030
0.2
0.0
950 960 970 980 990 1000 1010 1020 1030
Wavenumber

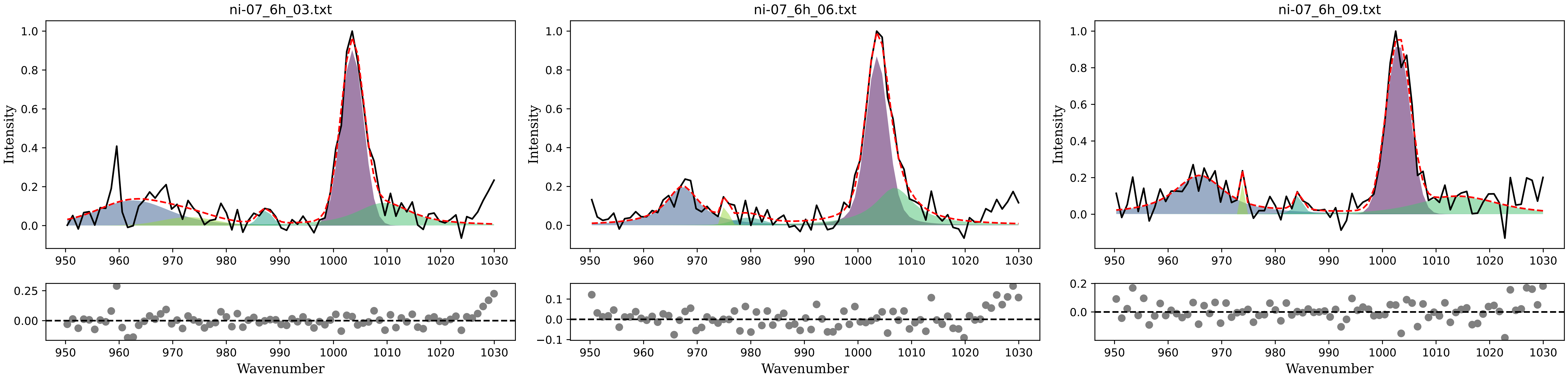

ni-07_6h_03.txt
Intensity
1.0
0.8
0.6
0.4
0.2
0.0
950 960 970 980 990 1000 1010 1020 1030
0.25
0.00
950 960 970 980 990 1000 1010 1020 1030
Wavenumber
ni-07_6h_06.txt
Intensity
1.0
0.8
0.6
0.4
0.2
0.0
950 960 970 980 990 1000 1010 1020 1030
0.1
0.0
−0.1
950 960 970 980 990 1000 1010 1020 1030
Wavenumber
ni-07_6h_09.txt
Intensity
1.0
0.8
0.6
0.4
0.2
0.0
950 960 970 980 990 1000 1010 1020 1030
0.2
0.0
950 960 970 980 990 1000 1010 1020 1030
Wavenumber

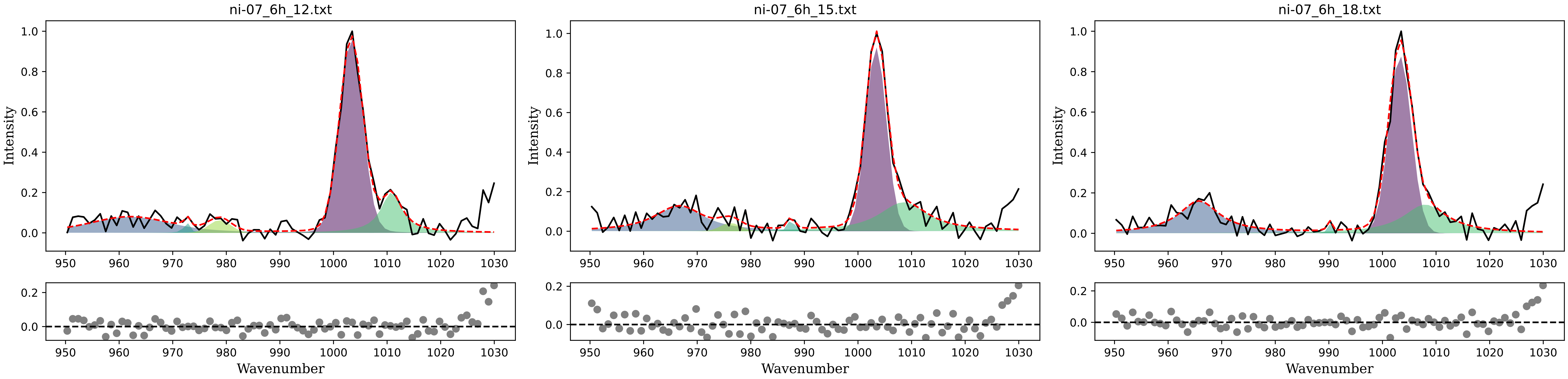

ni-07_6h_12.txt
Intensity
1.0
0.8
0.6
0.4
0.2
0.0
950 960 970 980 990 1000 1010 1020 1030
0.2
0.0
950 960 970 980 990 1000 1010 1020 1030
Wavenumber
ni-07_6h_15.txt
Intensity
1.0
0.8
0.6
0.4
0.2
0.0
950 960 970 980 990 1000 1010 1020 1030
0.2
0.0
950 960 970 980 990 1000 1010 1020 1030
Wavenumber
ni-07_6h_18.txt
Intensity
1.0
0.8
0.6
0.4
0.2
0.0
950 960 970 980 990 1000 1010 1020 1030
0.2
0.0
950 960 970 980 990 1000 1010 1020 1030
Wavenumber

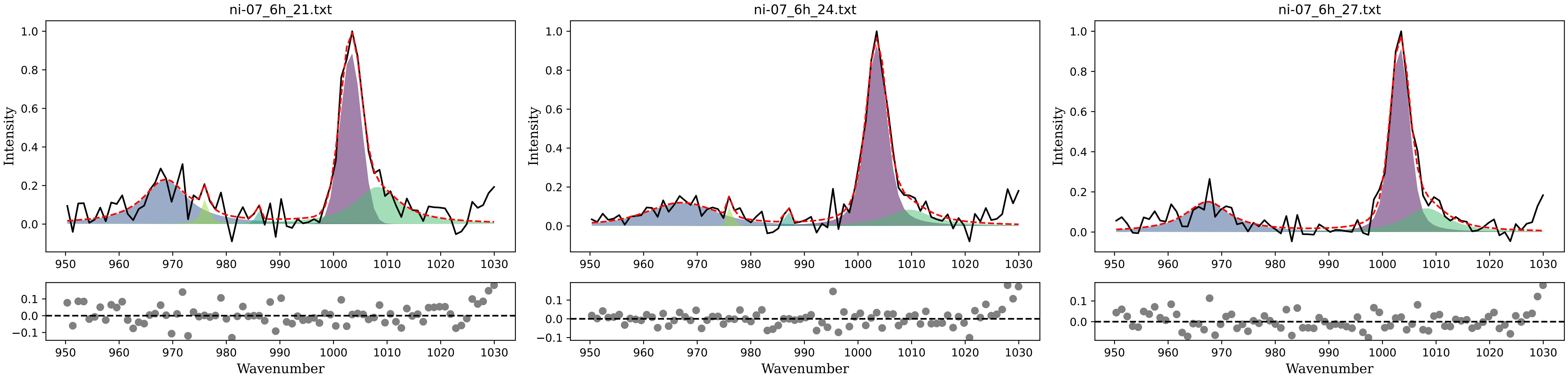

ni-07_6h_21.txt
Intensity
1.0
0.8
0.6
0.4
0.2
0.0
950 960 970 980 990 1000 1010 1020 1030
0.1
0.0
−0.1
950 960 970 980 990 1000 1010 1020 1030
Wavenumber
ni-07_6h_24.txt
Intensity
1.0
0.8
0.6
0.4
0.2
0.0
950 960 970 980 990 1000 1010 1020 1030
0.1
0.0
−0.1
950 960 970 980 990 1000 1010 1020 1030
Wavenumber
ni-07_6h_27.txt
Intensity
1.0
0.8
0.6
0.4
0.2
0.0
950 960 970 980 990 1000 1010 1020 1030
0.1
0.0
950 960 970 980 990 1000 1010 1020 1030
Wavenumber

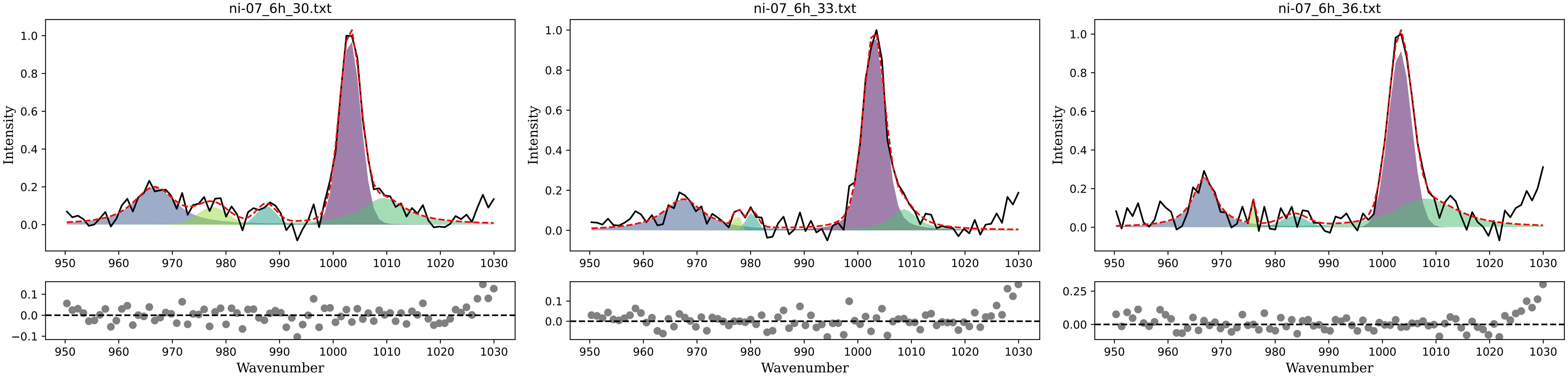

ni-07_6h_30.txt
Intensity
1.0
0.8
0.6
0.4
0.2
0.0
950 960 970 980 990 1000 1010 1020 1030
0.1
0.0
−0.1
950 960 970 980 990 1000 1010 1020 1030
Wavenumber
ni-07_6h_33.txt
Intensity
1.0
0.8
0.6
0.4
0.2
0.0
950 960 970 980 990 1000 1010 1020 1030
0.1
0.0
950 960 970 980 990 1000 1010 1020 1030
Wavenumber
ni-07_6h_36.txt
Intensity
1.0
0.8
0.6
0.4
0.2
0.0
950 960 970 980 990 1000 1010 1020 1030
0.25
0.00
950 960 970 980 990 1000 1010 1020 1030
Wavenumber

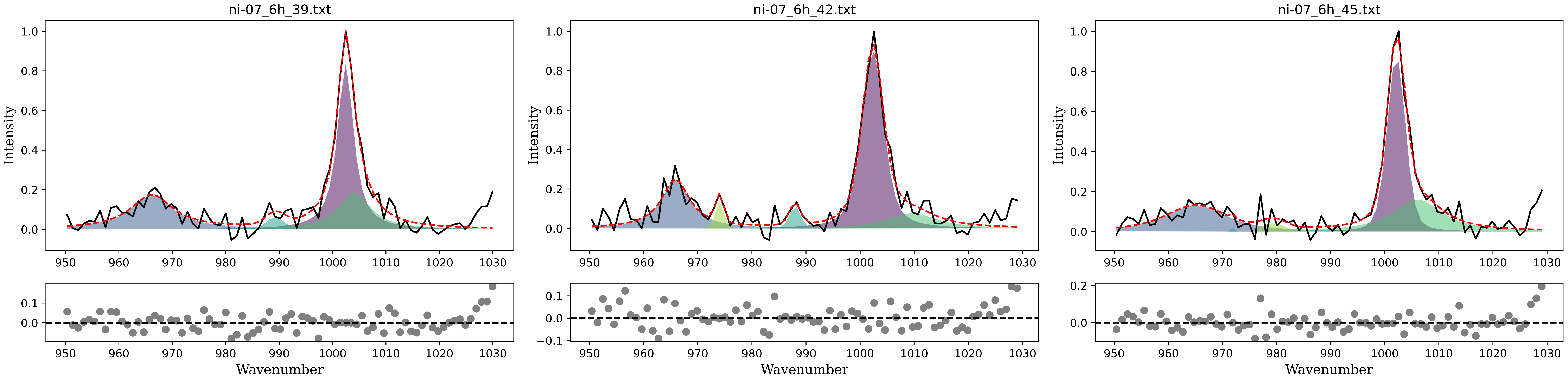

ni-07_6h_39.txt
Intensity
1.0
0.8
0.6
0.4
0.2
0.0
950 960 970 980 990 1000 1010 1020 1030
0.1
0.0
950 960 970 980 990 1000 1010 1020 1030
Wavenumber
ni-07_6h_42.txt
Intensity
1.0
0.8
0.6
0.4
0.2
0.0
950 960 970 980 990 1000 1010 1020 1030
0.1
0.0
−0.1
950 960 970 980 990 1000 1010 1020 1030
Wavenumber
ni-07_6h_45.txt
Intensity
1.0
0.8
0.6
0.4
0.2
0.0
950 960 970 980 990 1000 1010 1020 1030
0.2
0.0
950 960 970 980 990 1000 1010 1020 1030
Wavenumber

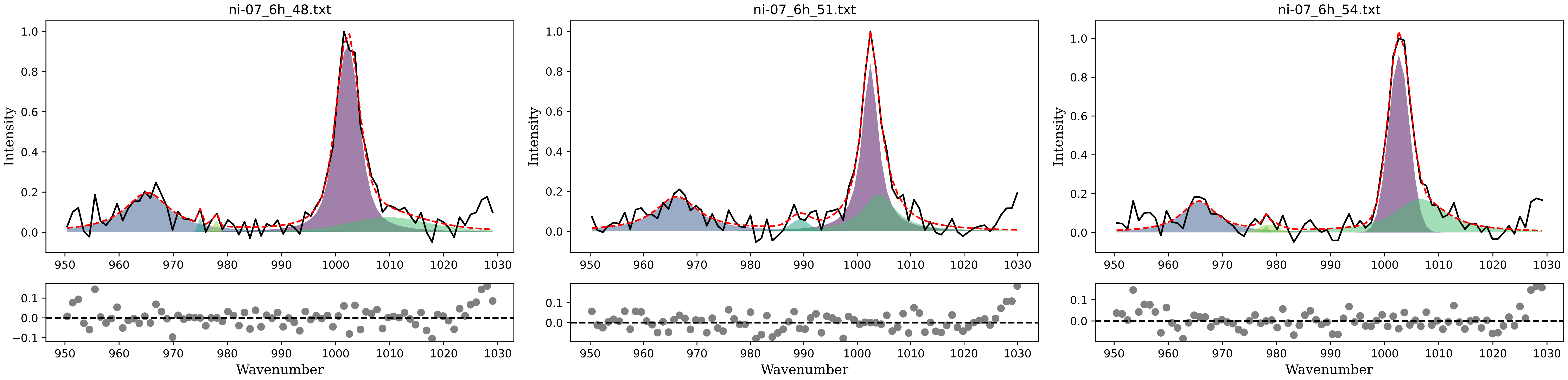

ni-07_6h_48.txt
Intensity
1.0
0.8
0.6
0.4
0.2
0.0
950 960 970 980 990 1000 1010 1020 1030
0.1
0.0
−0.1
950 960 970 980 990 1000 1010 1020 1030
Wavenumber
ni-07_6h_51.txt
Intensity
1.0
0.8
0.6
0.4
0.2
0.0
950 960 970 980 990 1000 1010 1020 1030
0.1
0.0
950 960 970 980 990 1000 1010 1020 1030
Wavenumber
ni-07_6h_54.txt
Intensity
1.0
0.8
0.6
0.4
0.2
0.0
950 960 970 980 990 1000 1010 1020 1030
0.1
0.0
950 960 970 980 990 1000 1010 1020 1030
Wavenumber

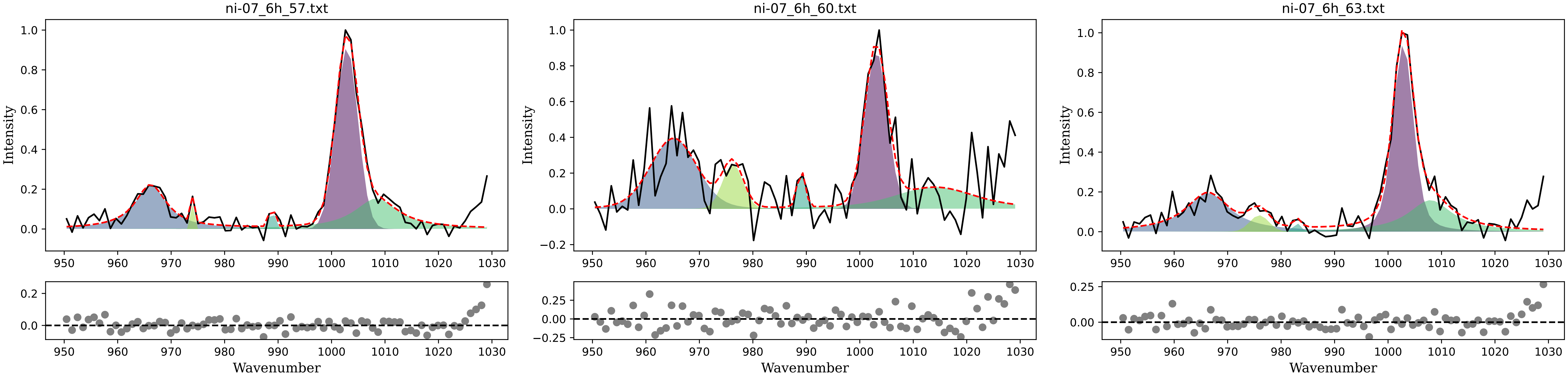

ni-07_6h_57.txt
Intensity
1.0
0.8
0.6
0.4
0.2
0.0
950 960 970 980 990 1000 1010 1020 1030
0.2
0.0
950 960 970 980 990 1000 1010 1020 1030
Wavenumber
ni-07_6h_60.txt
Intensity
1.0
0.8
0.6
0.4
0.2
0.0
−0.2
950 960 970 980 990 1000 1010 1020 1030
0.25
0.00
−0.25
950 960 970 980 990 1000 1010 1020 1030
Wavenumber
ni-07_6h_63.txt
Intensity
1.0
0.8
0.6
0.4
0.2
0.0
950 960 970 980 990 1000 1010 1020 1030
0.25
0.00
950 960 970 980 990 1000 1010 1020 1030
Wavenumber

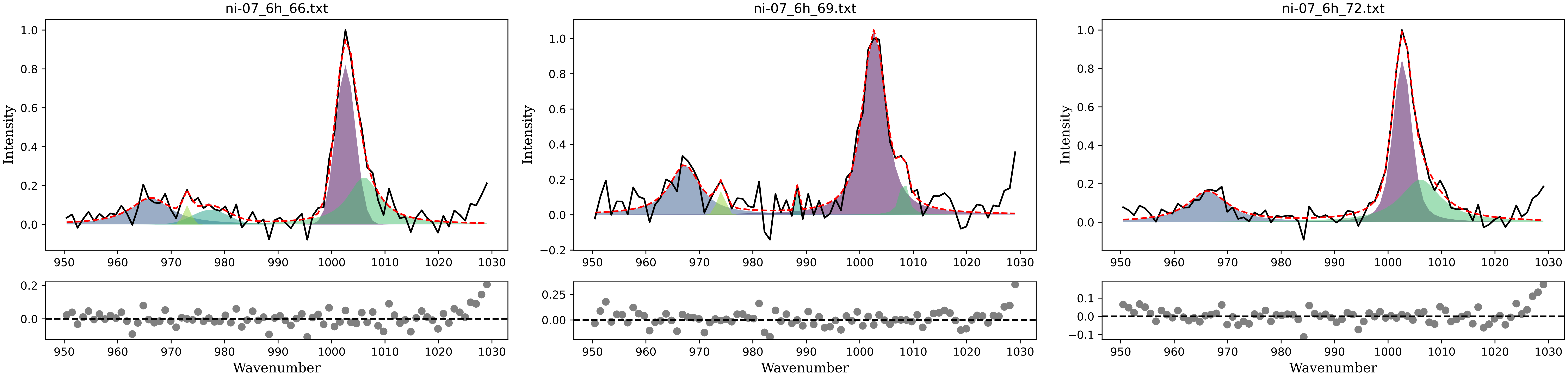

ni-07_6h_66.txt
Intensity
1.0
0.8
0.6
0.4
0.2
0.0
950 960 970 980 990 1000 1010 1020 1030
0.2
0.0
950 960 970 980 990 1000 1010 1020 1030
Wavenumber
ni-07_6h_69.txt
Intensity
1.0
0.8
0.6
0.4
0.2
0.0
−0.2
950 960 970 980 990 1000 1010 1020 1030
0.25
0.00
950 960 970 980 990 1000 1010 1020 1030
Wavenumber
ni-07_6h_72.txt
Intensity
1.0
0.8
0.6
0.4
0.2
0.0
950 960 970 980 990 1000 1010 1020 1030
0.1
0.0
−0.1
950 960 970 980 990 1000 1010 1020 1030
Wavenumber

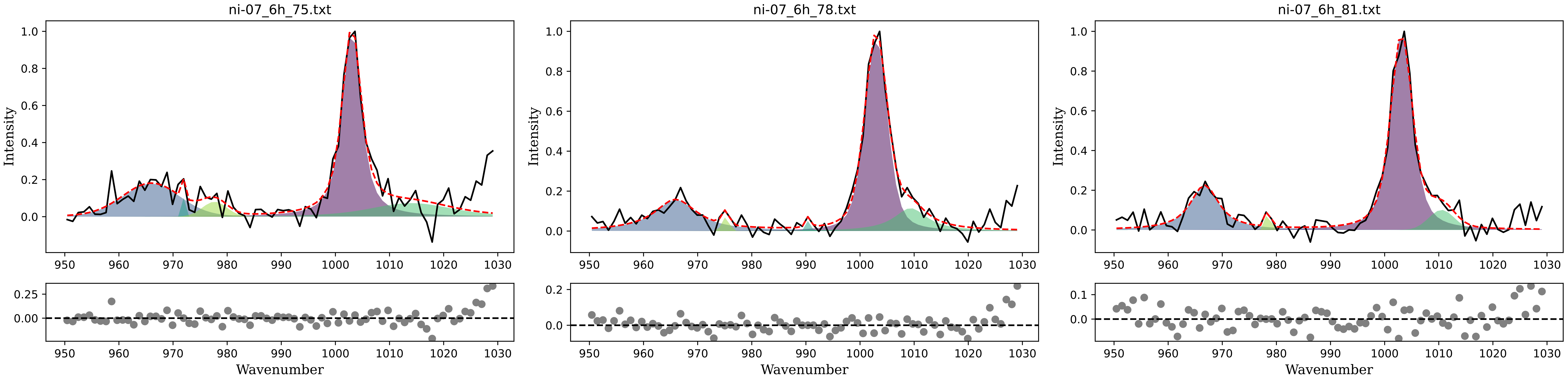

ni-07_6h_75.txt
Intensity
1.0
0.8
0.6
0.4
0.2
0.0
950 960 970 980 990 1000 1010 1020 1030
0.25
0.00
950 960 970 980 990 1000 1010 1020 1030
Wavenumber
ni-07_6h_78.txt
Intensity
1.0
0.8
0.6
0.4
0.2
0.0
950 960 970 980 990 1000 1010 1020 1030
0.2
0.0
950 960 970 980 990 1000 1010 1020 1030
Wavenumber
ni-07_6h_81.txt
Intensity
1.0
0.8
0.6
0.4
0.2
0.0
950 960 970 980 990 1000 1010 1020 1030
0.1
0.0
950 960 970 980 990 1000 1010 1020 1030
Wavenumber

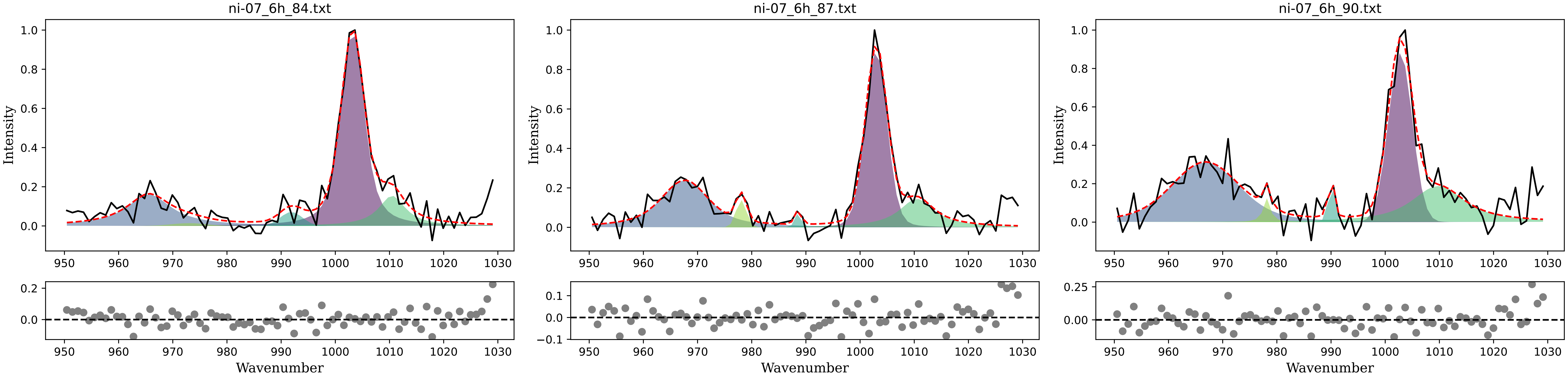

ni-07_6h_84.txt
Intensity
1.0
0.8
0.6
0.4
0.2
0.0
950 960 970 980 990 1000 1010 1020 1030
0.2
0.0
950 960 970 980 990 1000 1010 1020 1030
Wavenumber
ni-07_6h_87.txt
Intensity
1.0
0.8
0.6
0.4
0.2
0.0
950 960 970 980 990 1000 1010 1020 1030
0.1
0.0
−0.1
950 960 970 980 990 1000 1010 1020 1030
Wavenumber
ni-07_6h_90.txt
Intensity
1.0
0.8
0.6
0.4
0.2
0.0
950 960 970 980 990 1000 1010 1020 1030
0.25
0.00
950 960 970 980 990 1000 1010 1020 1030
Wavenumber

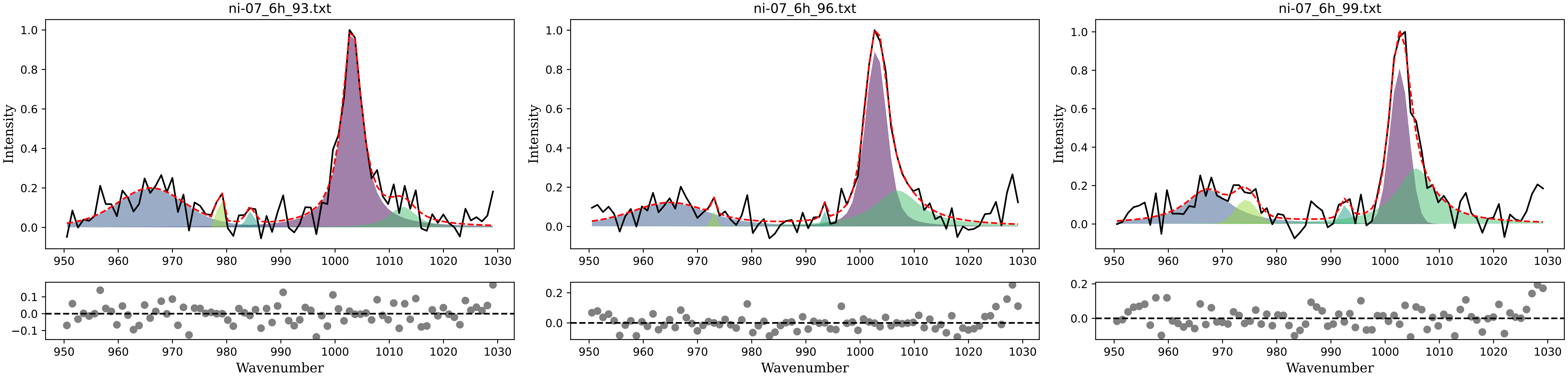

ni-07_6h_93.txt
Intensity
1.0
0.8
0.6
0.4
0.2
0.0
950 960 970 980 990 1000 1010 1020 1030
0.1
0.0
−0.1
950 960 970 980 990 1000 1010 1020 1030
Wavenumber
ni-07_6h_96.txt
Intensity
1.0
0.8
0.6
0.4
0.2
0.0
950 960 970 980 990 1000 1010 1020 1030
0.2
0.0
950 960 970 980 990 1000 1010 1020 1030
Wavenumber
ni-07_6h_99.txt
Intensity
1.0
0.8
0.6
0.4
0.2
0.0
950 960 970 980 990 1000 1010 1020 1030
0.2
0.0
950 960 970 980 990 1000 1010 1020 1030
Wavenumber

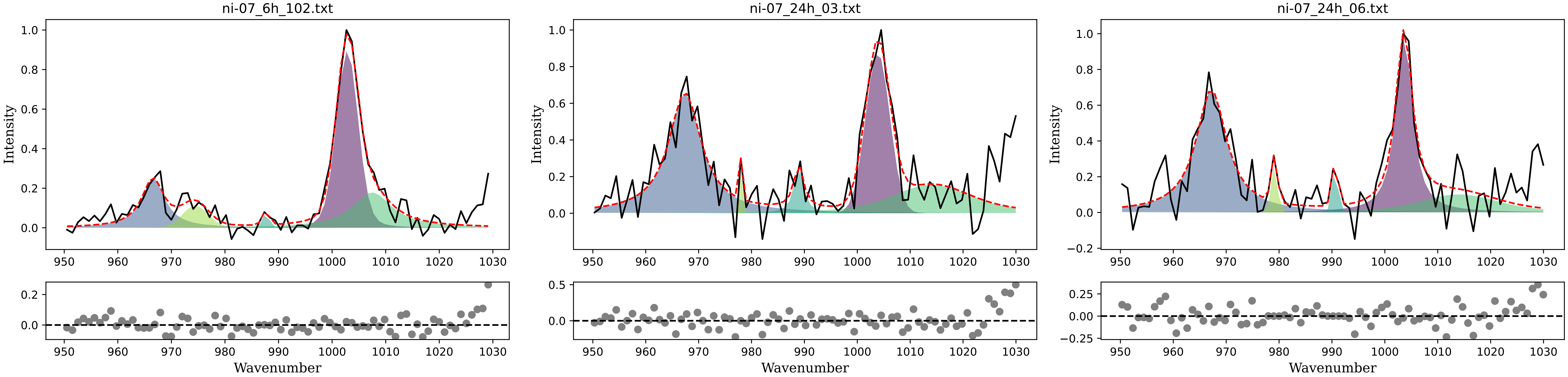

ni-07_6h_102.txt
Intensity
1.0
0.8
0.6
0.4
0.2
0.0
950 960 970 980 990 1000 1010 1020 1030
0.2
0.0
950 960 970 980 990 1000 1010 1020 1030
Wavenumber
ni-07_24h_03.txt
Intensity
1.0
0.8
0.6
0.4
0.2
0.0
950 960 970 980 990 1000 1010 1020 1030
0.5
0.0
950 960 970 980 990 1000 1010 1020 1030
Wavenumber
ni-07_24h_06.txt
Intensity
1.0
0.8
0.6
0.4
0.2
0.0
−0.2
950 960 970 980 990 1000 1010 1020 1030
0.25
0.00
−0.25
950 960 970 980 990 1000 1010 1020 1030
Wavenumber

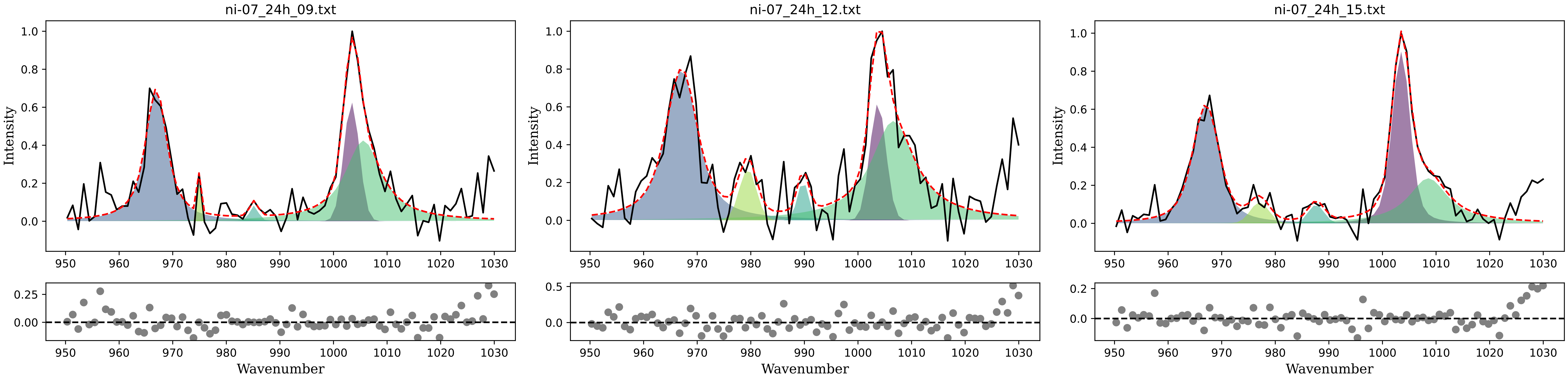

ni-07_24h_09.txt
Intensity
1.0
0.8
0.6
0.4
0.2
0.0
950 960 970 980 990 1000 1010 1020 1030
0.25
0.00
950 960 970 980 990 1000 1010 1020 1030
Wavenumber
ni-07_24h_12.txt
Intensity
1.0
0.8
0.6
0.4
0.2
0.0
950 960 970 980 990 1000 1010 1020 1030
0.5
0.0
950 960 970 980 990 1000 1010 1020 1030
Wavenumber
ni-07_24h_15.txt
Intensity
1.0
0.8
0.6
0.4
0.2
0.0
950 960 970 980 990 1000 1010 1020 1030
0.2
0.0
950 960 970 980 990 1000 1010 1020 1030
Wavenumber

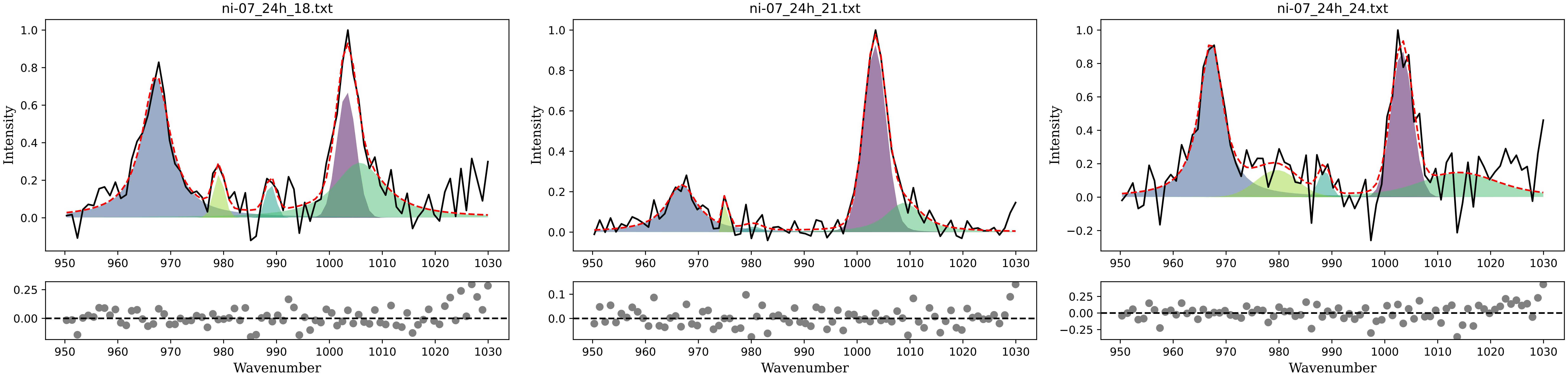

ni-07_24h_18.txt
Intensity
1.0
0.8
0.6
0.4
0.2
0.0
950 960 970 980 990 1000 1010 1020 1030
0.25
0.00
950 960 970 980 990 1000 1010 1020 1030
Wavenumber
ni-07_24h_21.txt
Intensity
1.0
0.8
0.6
0.4
0.2
0.0
950 960 970 980 990 1000 1010 1020 1030
0.1
0.0
950 960 970 980 990 1000 1010 1020 1030
Wavenumber
ni-07_24h_24.txt
Intensity
1.0
0.8
0.6
0.4
0.2
0.0
−0.2
950 960 970 980 990 1000 1010 1020 1030
0.25
0.00
−0.25
950 960 970 980 990 1000 1010 1020 1030
Wavenumber

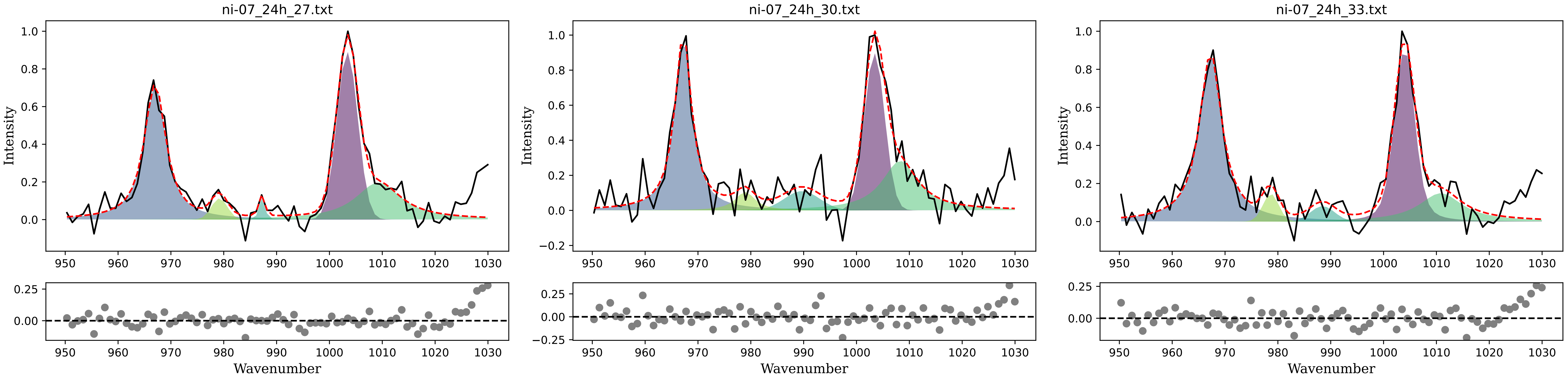

ni-07_24h_27.txt
Intensity
1.0
0.8
0.6
0.4
0.2
0.0
950 960 970 980 990 1000 1010 1020 1030
0.25
0.00
950 960 970 980 990 1000 1010 1020 1030
Wavenumber
ni-07_24h_30.txt
Intensity
1.0
0.8
0.6
0.4
0.2
0.0
−0.2
950 960 970 980 990 1000 1010 1020 1030
0.25
0.00
−0.25
950 960 970 980 990 1000 1010 1020 1030
Wavenumber
ni-07_24h_33.txt
Intensity
1.0
0.8
0.6
0.4
0.2
0.0
950 960 970 980 990 1000 1010 1020 1030
0.25
0.00
950 960 970 980 990 1000 1010 1020 1030
Wavenumber

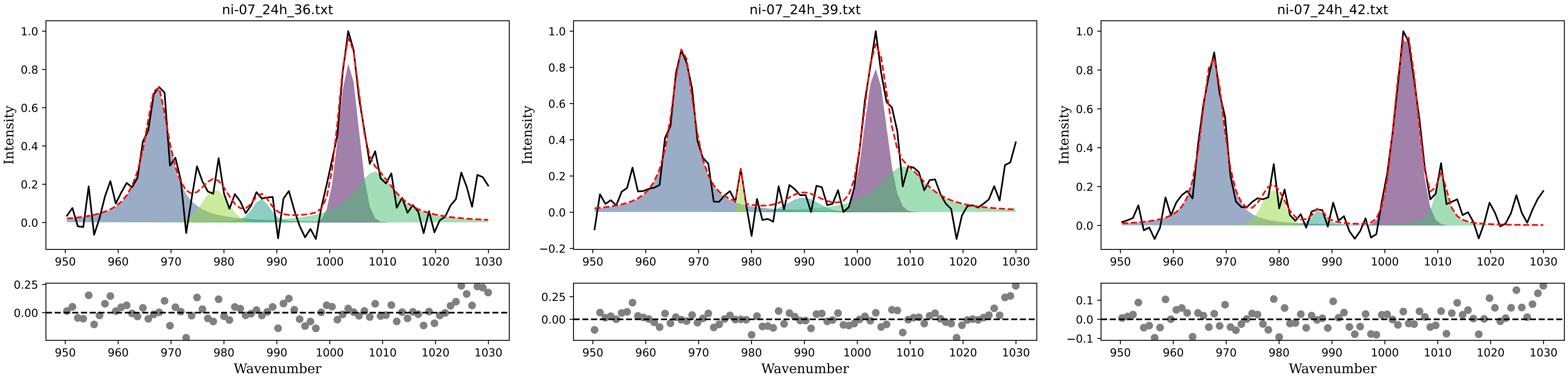

ni-07_24h_36.txt
Intensity
1.0
0.8
0.6
0.4
0.2
0.0
950 960 970 980 990 1000 1010 1020 1030
0.25
0.00
950 960 970 980 990 1000 1010 1020 1030
Wavenumber
ni-07_24h_39.txt
Intensity
1.0
0.8
0.6
0.4
0.2
0.0
−0.2
950 960 970 980 990 1000 1010 1020 1030
0.25
0.00
950 960 970 980 990 1000 1010 1020 1030
Wavenumber
ni-07_24h_42.txt
Intensity
1.0
0.8
0.6
0.4
0.2
0.0
950 960 970 980 990 1000 1010 1020 1030
0.1
0.0
−0.1
950 960 970 980 990 1000 1010 1020 1030
Wavenumber

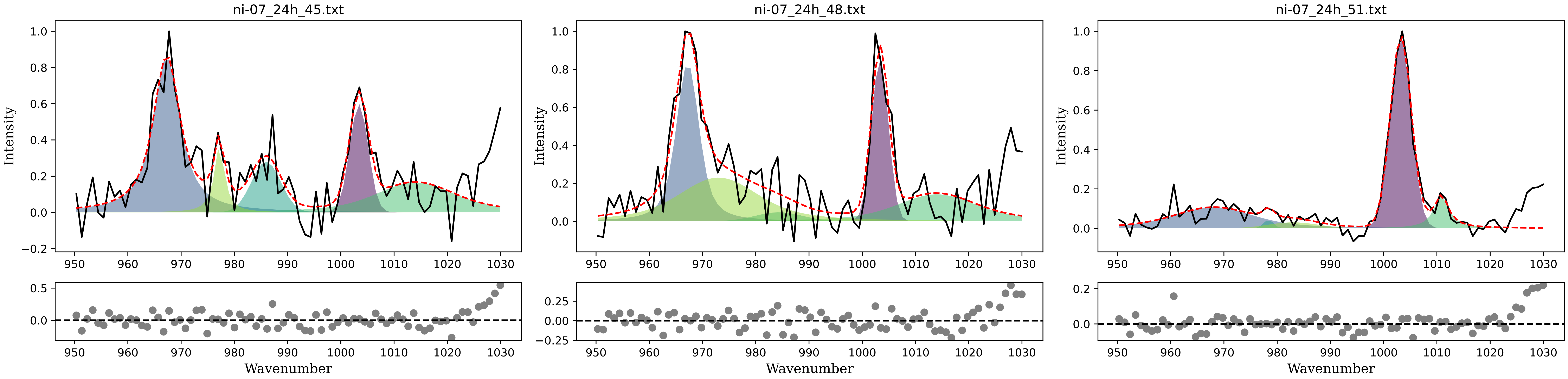

ni-07_24h_45.txt
Intensity
1.0
0.8
0.6
0.4
0.2
0.0
−0.2
950 960 970 980 990 1000 1010 1020 1030
0.5
0.0
950 960 970 980 990 1000 1010 1020 1030
Wavenumber
ni-07_24h_48.txt
Intensity
1.0
0.8
0.6
0.4
0.2
0.0
950 960 970 980 990 1000 1010 1020 1030
0.25
0.00
−0.25
950 960 970 980 990 1000 1010 1020 1030
Wavenumber
ni-07_24h_51.txt
Intensity
1.0
0.8
0.6
0.4
0.2
0.0
950 960 970 980 990 1000 1010 1020 1030
0.2
0.0
950 960 970 980 990 1000 1010 1020 1030
Wavenumber

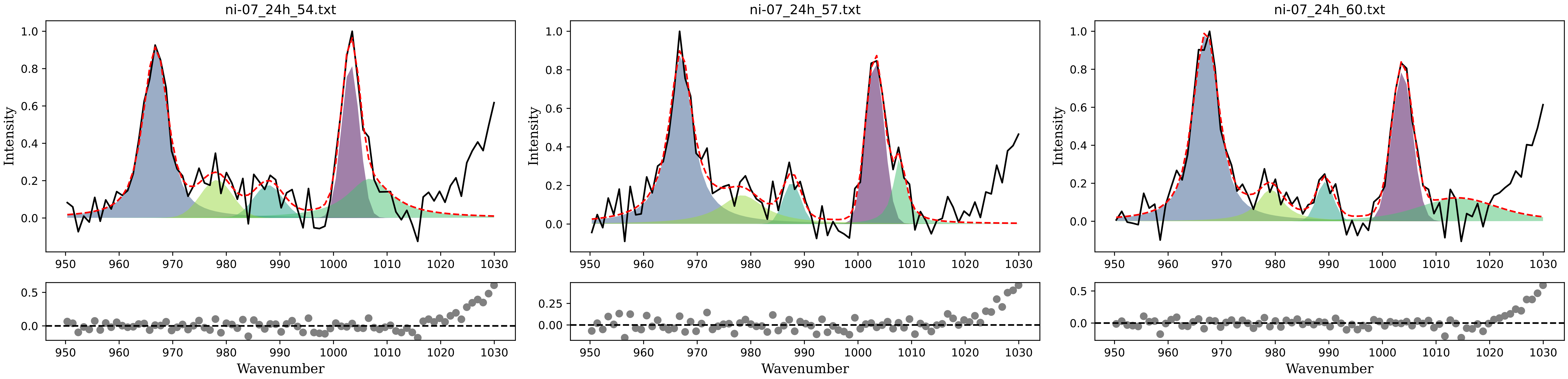

ni-07_24h_54.txt
Intensity
1.0
0.8
0.6
0.4
0.2
0.0
950 960 970 980 990 1000 1010 1020 1030
0.5
0.0
950 960 970 980 990 1000 1010 1020 1030
Wavenumber
ni-07_24h_57.txt
Intensity
1.0
0.8
0.6
0.4
0.2
0.0
950 960 970 980 990 1000 1010 1020 1030
0.25
0.00
950 960 970 980 990 1000 1010 1020 1030
Wavenumber
ni-07_24h_60.txt
Intensity
1.0
0.8
0.6
0.4
0.2
0.0
950 960 970 980 990 1000 1010 1020 1030
0.5
0.0
950 960 970 980 990 1000 1010 1020 1030
Wavenumber

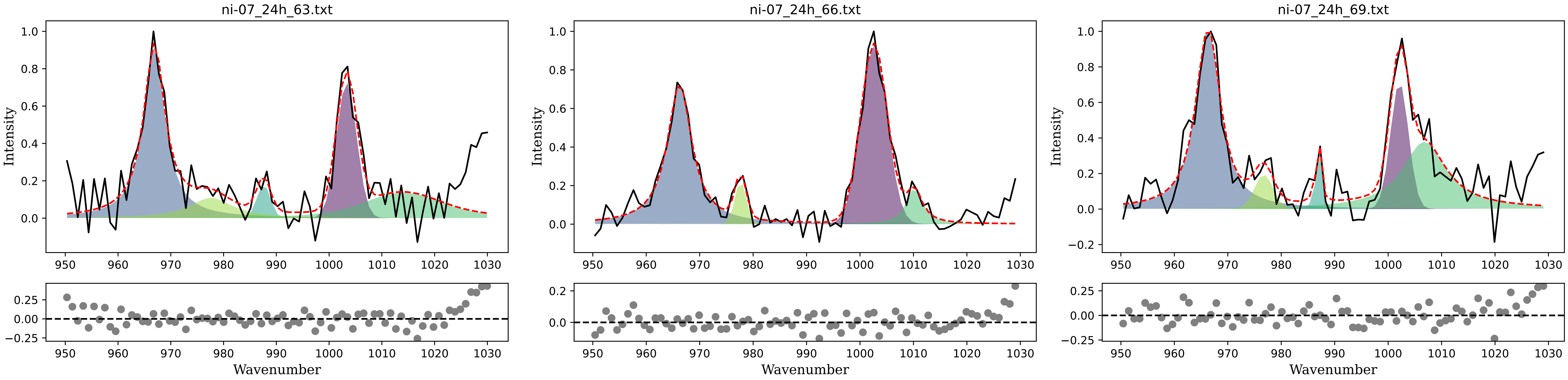

ni-07_24h_63.txt
Intensity
1.0
0.8
0.6
0.4
0.2
0.0
950 960 970 980 990 1000 1010 1020 1030
0.25
0.00
−0.25
950 960 970 980 990 1000 1010 1020 1030
Wavenumber
ni-07_24h_66.txt
Intensity
1.0
0.8
0.6
0.4
0.2
0.0
950 960 970 980 990 1000 1010 1020 1030
0.2
0.0
950 960 970 980 990 1000 1010 1020 1030
Wavenumber
ni-07_24h_69.txt
Intensity
1.0
0.8
0.6
0.4
0.2
0.0
−0.2
950 960 970 980 990 1000 1010 1020 1030
0.25
0.00
−0.25
950 960 970 980 990 1000 1010 1020 1030
Wavenumber

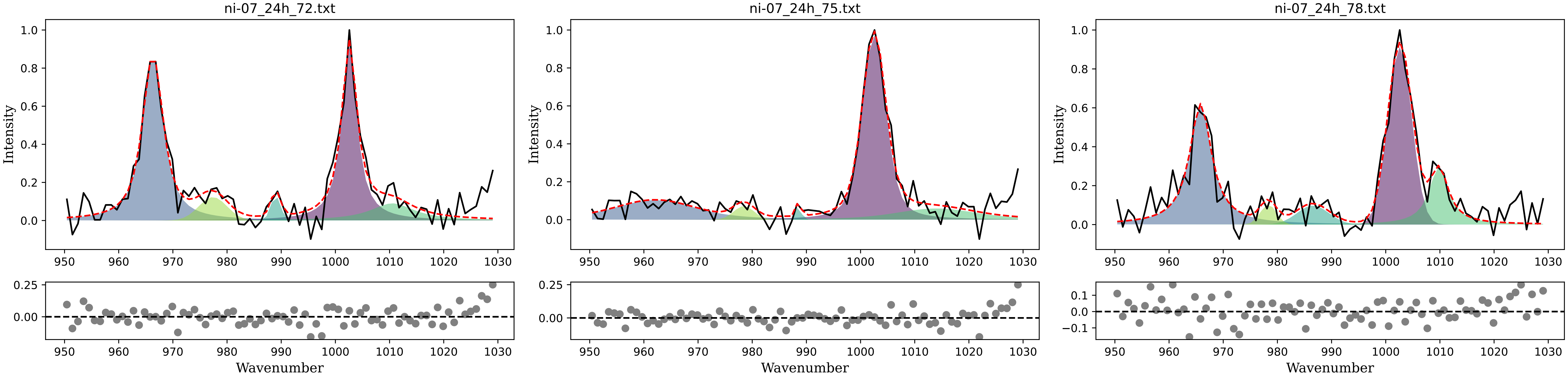

ni-07_24h_72.txt
Intensity
1.0
0.8
0.6
0.4
0.2
0.0
950 960 970 980 990 1000 1010 1020 1030
0.25
0.00
950 960 970 980 990 1000 1010 1020 1030
Wavenumber
ni-07_24h_75.txt
Intensity
1.0
0.8
0.6
0.4
0.2
0.0
950 960 970 980 990 1000 1010 1020 1030
0.25
0.00
950 960 970 980 990 1000 1010 1020 1030
Wavenumber
ni-07_24h_78.txt
Intensity
1.0
0.8
0.6
0.4
0.2
0.0
950 960 970 980 990 1000 1010 1020 1030
0.1
0.0
−0.1
950 960 970 980 990 1000 1010 1020 1030
Wavenumber

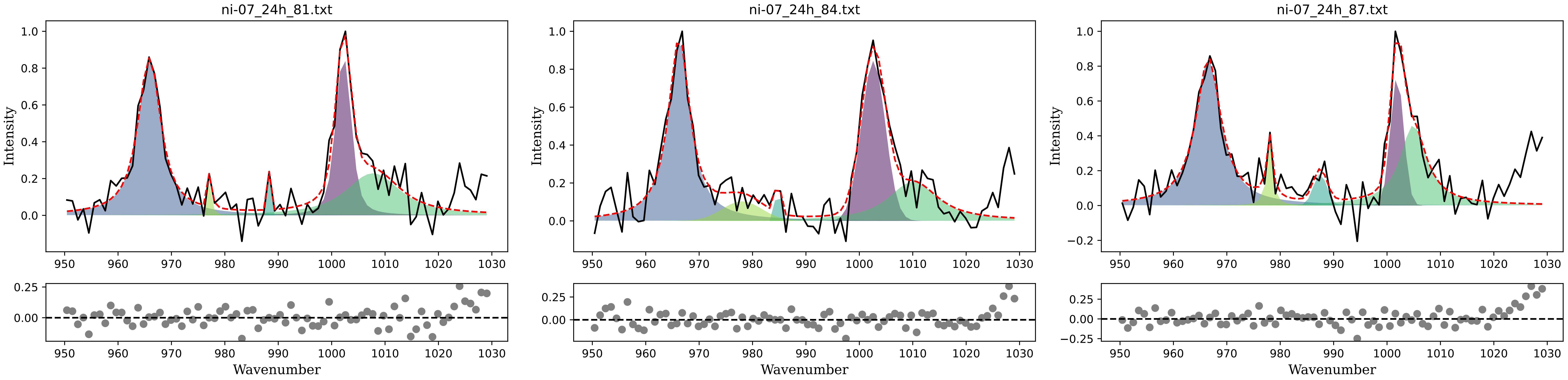

ni-07_24h_81.txt
Intensity
1.0
0.8
0.6
0.4
0.2
0.0
950 960 970 980 990 1000 1010 1020 1030
0.25
0.00
950 960 970 980 990 1000 1010 1020 1030
Wavenumber
ni-07_24h_84.txt
Intensity
1.0
0.8
0.6
0.4
0.2
0.0
950 960 970 980 990 1000 1010 1020 1030
0.25
0.00
950 960 970 980 990 1000 1010 1020 1030
Wavenumber
ni-07_24h_87.txt
Intensity
1.0
0.8
0.6
0.4
0.2
0.0
−0.2
950 960 970 980 990 1000 1010 1020 1030
0.25
0.00
−0.25
950 960 970 980 990 1000 1010 1020 1030
Wavenumber

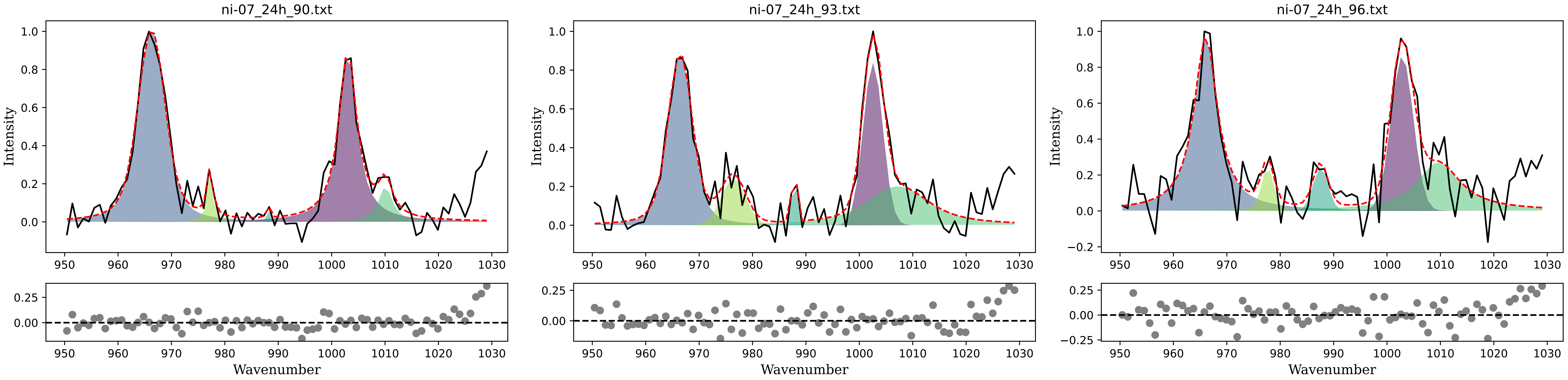

ni-07_24h_90.txt
Intensity
1.0
0.8
0.6
0.4
0.2
0.0
950 960 970 980 990 1000 1010 1020 1030
0.25
0.00
950 960 970 980 990 1000 1010 1020 1030
Wavenumber
ni-07_24h_93.txt
Intensity
1.0
0.8
0.6
0.4
0.2
0.0
950 960 970 980 990 1000 1010 1020 1030
0.25
0.00
950 960 970 980 990 1000 1010 1020 1030
Wavenumber
ni-07_24h_96.txt
Intensity
1.0
0.8
0.6
0.4
0.2
0.0
−0.2
950 960 970 980 990 1000 1010 1020 1030
0.25
0.00
−0.25
950 960 970 980 990 1000 1010 1020 1030
Wavenumber

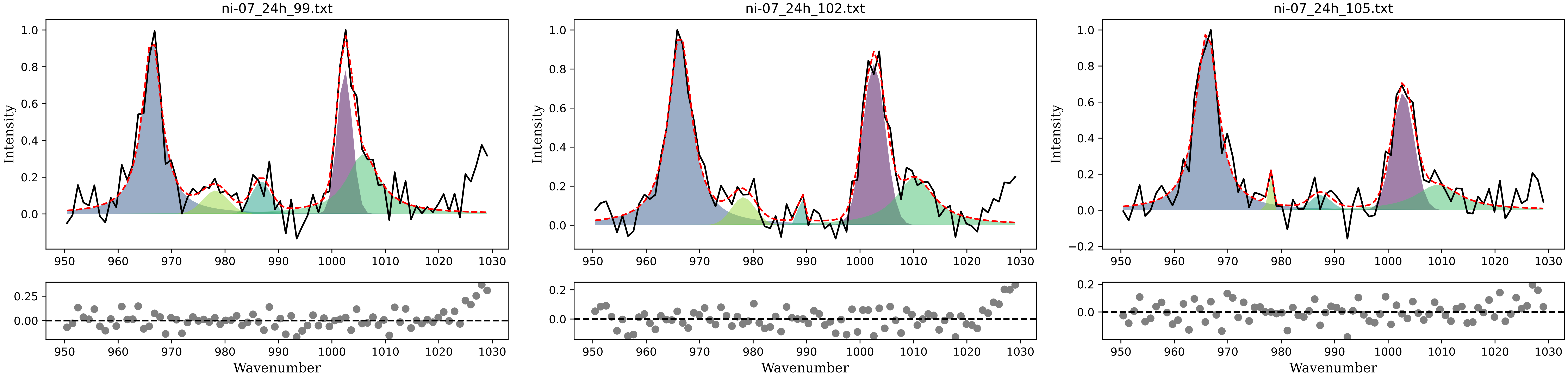

ni-07_24h_99.txt
Intensity
1.0
0.8
0.6
0.4
0.2
0.0
950 960 970 980 990 1000 1010 1020 1030
0.25
0.00
950 960 970 980 990 1000 1010 1020 1030
Wavenumber
ni-07_24h_102.txt
Intensity
1.0
0.8
0.6
0.4
0.2
0.0
950 960 970 980 990 1000 1010 1020 1030
0.2
0.0
950 960 970 980 990 1000 1010 1020 1030
Wavenumber
ni-07_24h_105.txt
Intensity
1.0
0.8
0.6
0.4
0.2
0.0
−0.2
950 960 970 980 990 1000 1010 1020 1030
0.2
0.0
950 960 970 980 990 1000 1010 1020 1030
Wavenumber

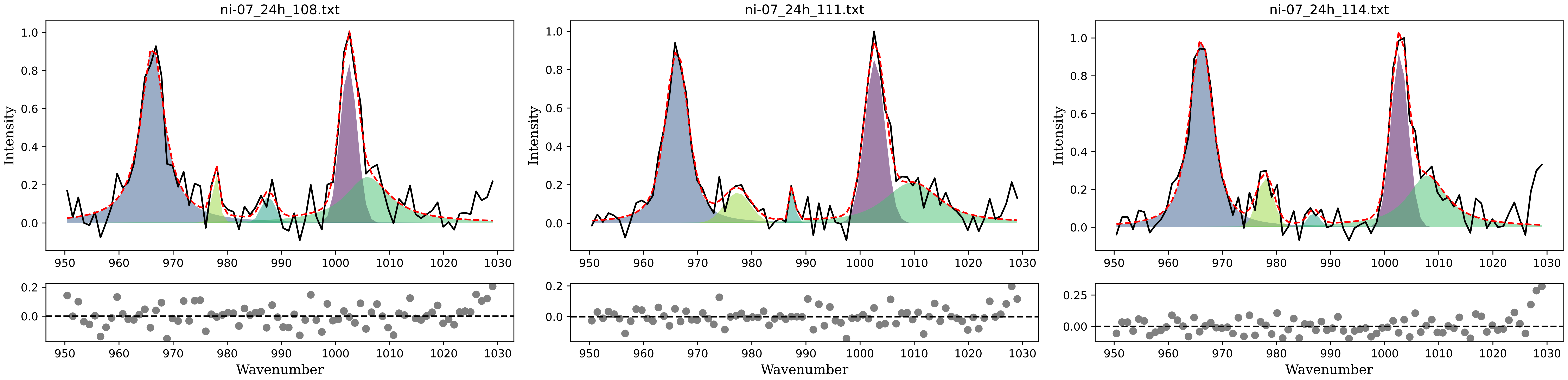

ni-07_24h_108.txt
Intensity
0.0 0.2 0.4 0.6 0.8 1.0
950 960 970 980 990 1000 1010 1020 1030
0.0 0.2
950 960 970 980 990 1000 1010 1020 1030
Wavenumber
ni-07_24h_111.txt
Intensity
0.0 0.2 0.4 0.6 0.8 1.0
950 960 970 980 990 1000 1010 1020 1030
0.0 0.2
950 960 970 980 990 1000 1010 1020 1030
Wavenumber
ni-07_24h_114.txt
Intensity
0.0 0.2 0.4 0.6 0.8 1.0
950 960 970 980 990 1000 1010 1020 1030
0.00 0.25
950 960 970 980 990 1000 1010 1020 1030
Wavenumber

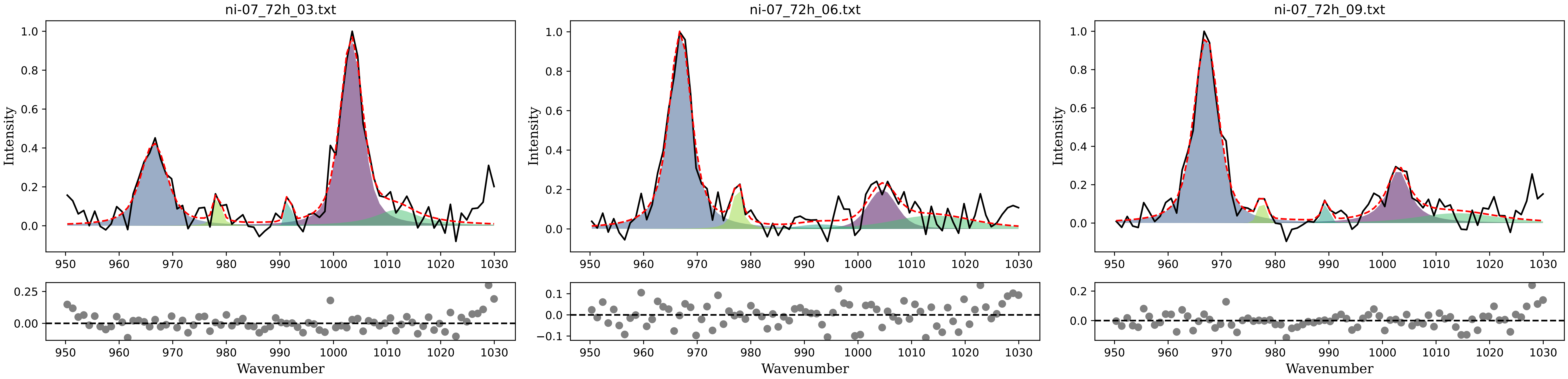

ni-07_72h_03.txt
Intensity
1.0
0.8
0.6
0.4
0.2
0.0
950 960 970 980 990 1000 1010 1020 1030
0.25
0.00
950 960 970 980 990 1000 1010 1020 1030
Wavenumber
ni-07_72h_06.txt
Intensity
1.0
0.8
0.6
0.4
0.2
0.0
950 960 970 980 990 1000 1010 1020 1030
0.1
0.0
−0.1
950 960 970 980 990 1000 1010 1020 1030
Wavenumber
ni-07_72h_09.txt
Intensity
1.0
0.8
0.6
0.4
0.2
0.0
950 960 970 980 990 1000 1010 1020 1030
0.2
0.0
950 960 970 980 990 1000 1010 1020 1030
Wavenumber

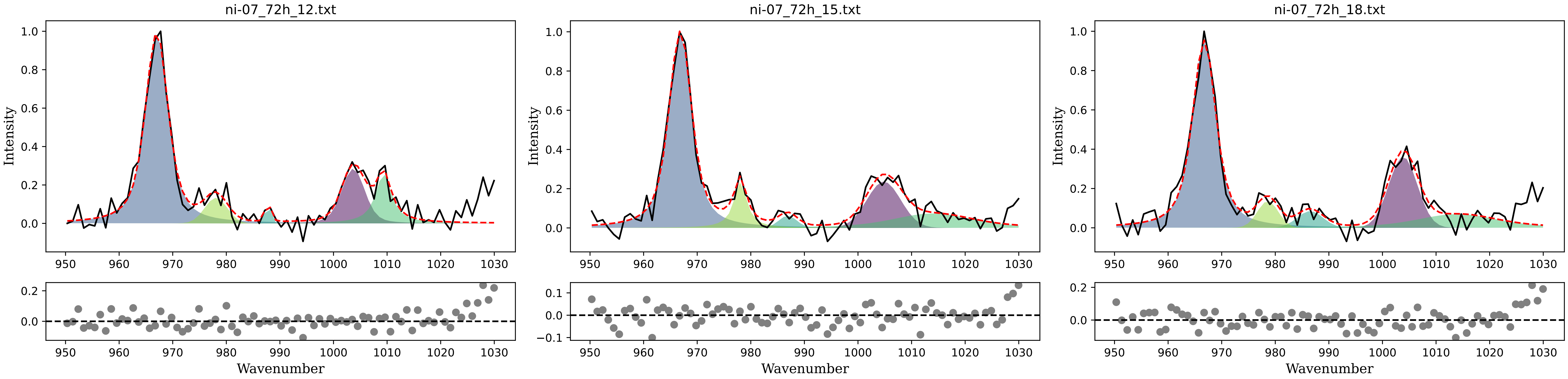

ni-07_72h_12.txt
Intensity
1.0
0.8
0.6
0.4
0.2
0.0
950 960 970 980 990 1000 1010 1020 1030
0.2
0.0
950 960 970 980 990 1000 1010 1020 1030
Wavenumber
ni-07_72h_15.txt
Intensity
1.0
0.8
0.6
0.4
0.2
0.0
950 960 970 980 990 1000 1010 1020 1030
0.1
0.0
−0.1
950 960 970 980 990 1000 1010 1020 1030
Wavenumber
ni-07_72h_18.txt
Intensity
1.0
0.8
0.6
0.4
0.2
0.0
950 960 970 980 990 1000 1010 1020 1030
0.2
0.0
950 960 970 980 990 1000 1010 1020 1030
Wavenumber

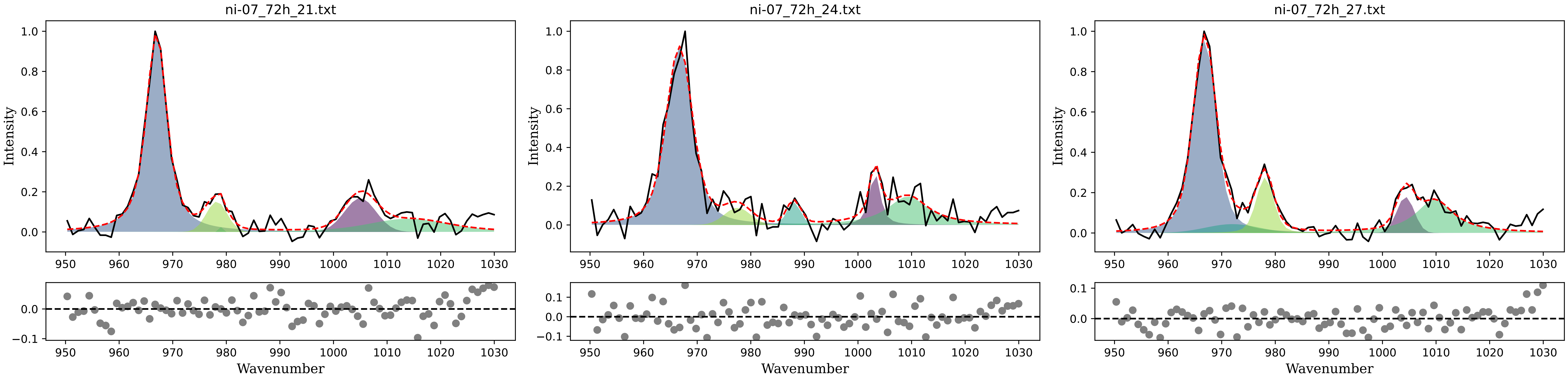

ni-07_72h_21.txt
Intensity
1.0
0.8
0.6
0.4
0.2
0.0
950 960 970 980 990 1000 1010 1020 1030
0.0
−0.1
950 960 970 980 990 1000 1010 1020 1030
Wavenumber
ni-07_72h_24.txt
Intensity
1.0
0.8
0.6
0.4
0.2
0.0
950 960 970 980 990 1000 1010 1020 1030
0.1
0.0
−0.1
950 960 970 980 990 1000 1010 1020 1030
Wavenumber
ni-07_72h_27.txt
Intensity
1.0
0.8
0.6
0.4
0.2
0.0
950 960 970 980 990 1000 1010 1020 1030
0.1
0.0
950 960 970 980 990 1000 1010 1020 1030
Wavenumber

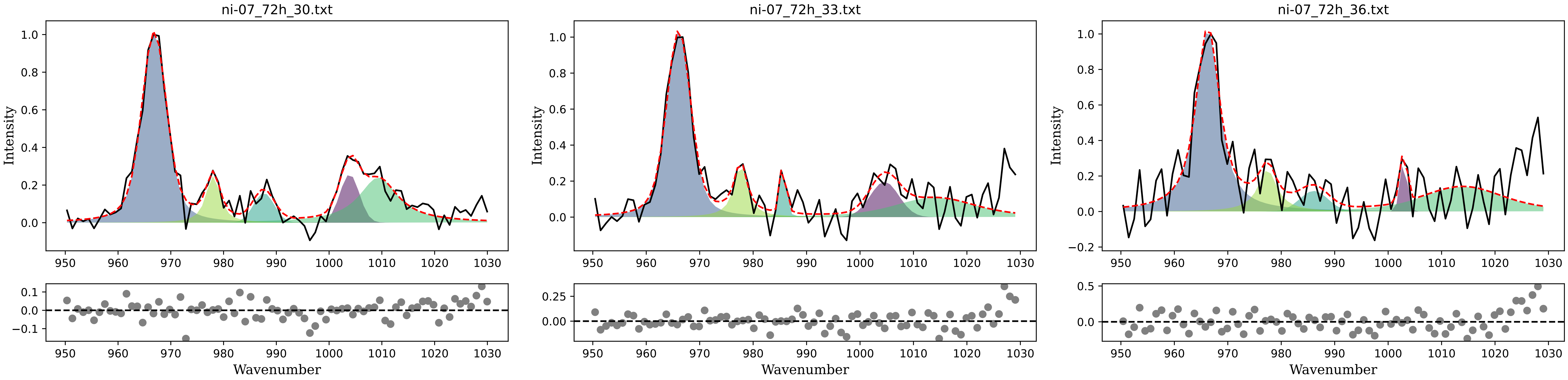

ni-07_72h_30.txt
Intensity
1.0
0.8
0.6
0.4
0.2
0.0
950 960 970 980 990 1000 1010 1020 1030
0.1
0.0
−0.1
950 960 970 980 990 1000 1010 1020 1030
Wavenumber
ni-07_72h_33.txt
Intensity
1.0
0.8
0.6
0.4
0.2
0.0
950 960 970 980 990 1000 1010 1020 1030
0.25
0.00
950 960 970 980 990 1000 1010 1020 1030
Wavenumber
ni-07_72h_36.txt
Intensity
1.0
0.8
0.6
0.4
0.2
0.0
−0.2
950 960 970 980 990 1000 1010 1020 1030
0.5
0.0
950 960 970 980 990 1000 1010 1020 1030
Wavenumber

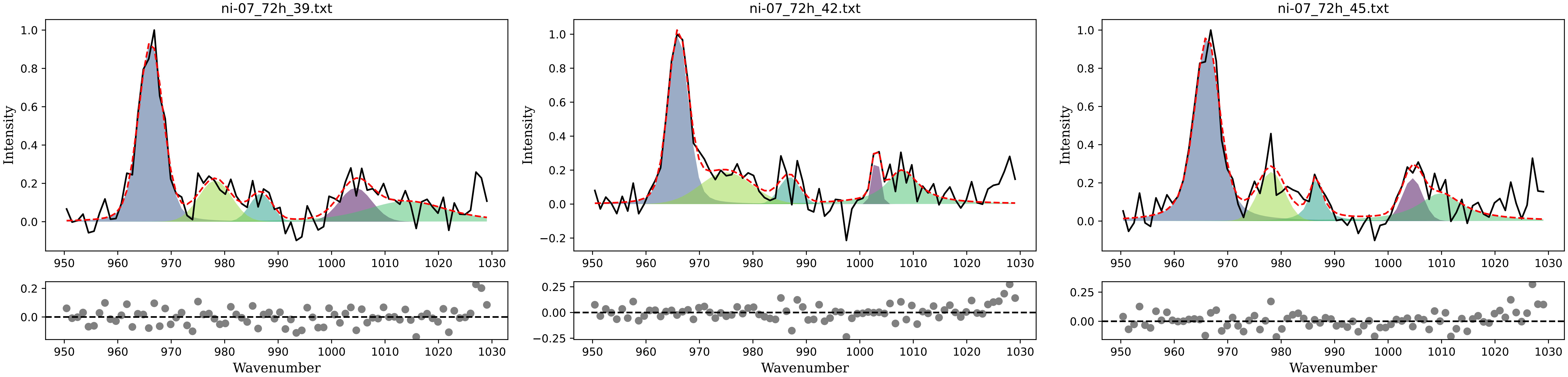

ni-07_72h_39.txt
Intensity
1.0
0.8
0.6
0.4
0.2
0.0
950 960 970 980 990 1000 1010 1020 1030
0.2
0.0
950 960 970 980 990 1000 1010 1020 1030
Wavenumber
ni-07_72h_42.txt
Intensity
1.0
0.8
0.6
0.4
0.2
0.0
−0.2
950 960 970 980 990 1000 1010 1020 1030
0.25
0.00
−0.25
950 960 970 980 990 1000 1010 1020 1030
Wavenumber
ni-07_72h_45.txt
Intensity
1.0
0.8
0.6
0.4
0.2
0.0
950 960 970 980 990 1000 1010 1020 1030
0.25
0.00
950 960 970 980 990 1000 1010 1020 1030
Wavenumber

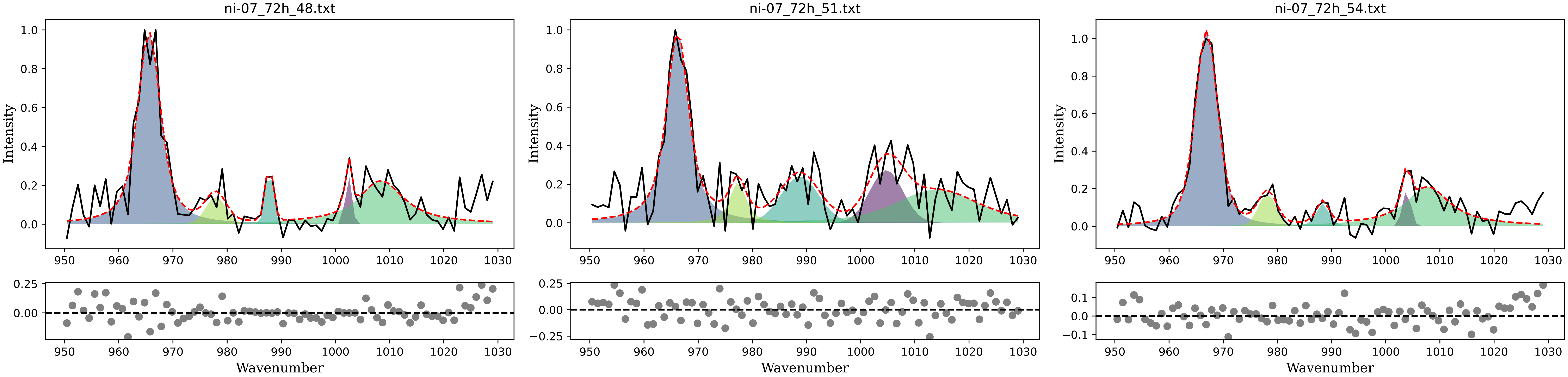

ni-07_72h_48.txt
Intensity
1.0
0.8
0.6
0.4
0.2
0.0
950 960 970 980 990 1000 1010 1020 1030
0.25
0.00
950 960 970 980 990 1000 1010 1020 1030
Wavenumber
ni-07_72h_51.txt
Intensity
1.0
0.8
0.6
0.4
0.2
0.0
950 960 970 980 990 1000 1010 1020 1030
0.25
0.00
−0.25
950 960 970 980 990 1000 1010 1020 1030
Wavenumber
ni-07_72h_54.txt
Intensity
1.0
0.8
0.6
0.4
0.2
0.0
950 960 970 980 990 1000 1010 1020 1030
0.1
0.0
−0.1
950 960 970 980 990 1000 1010 1020 1030
Wavenumber

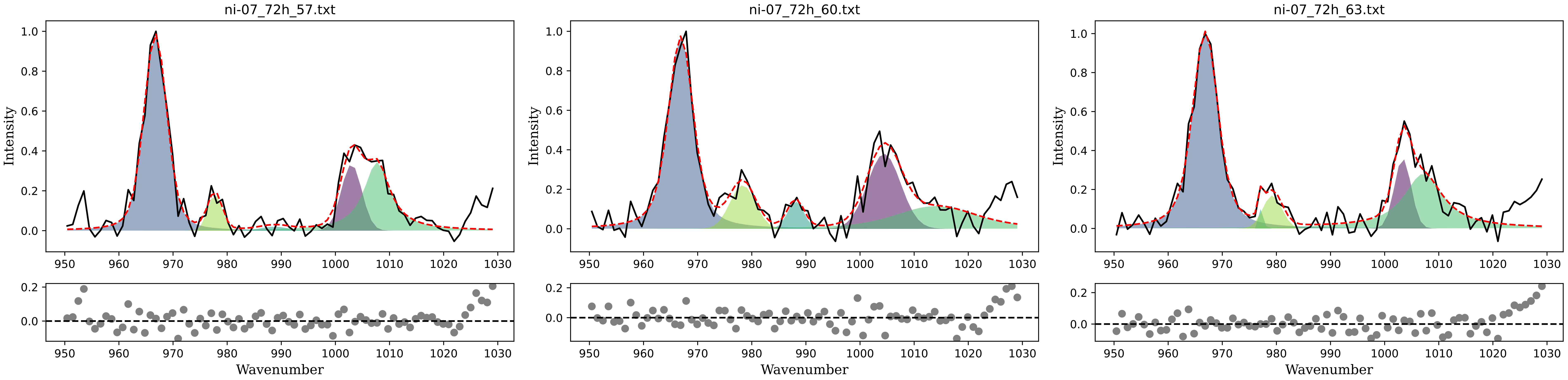

ni-07_72h_57.txt
Intensity
1.0
0.8
0.6
0.4
0.2
0.0
950 960 970 980 990 1000 1010 1020 1030
0.2
0.0
950 960 970 980 990 1000 1010 1020 1030
Wavenumber
ni-07_72h_60.txt
Intensity
1.0
0.8
0.6
0.4
0.2
0.0
950 960 970 980 990 1000 1010 1020 1030
0.2
0.0
950 960 970 980 990 1000 1010 1020 1030
Wavenumber
ni-07_72h_63.txt
Intensity
1.0
0.8
0.6
0.4
0.2
0.0
950 960 970 980 990 1000 1010 1020 1030
0.2
0.0
950 960 970 980 990 1000 1010 1020 1030
Wavenumber

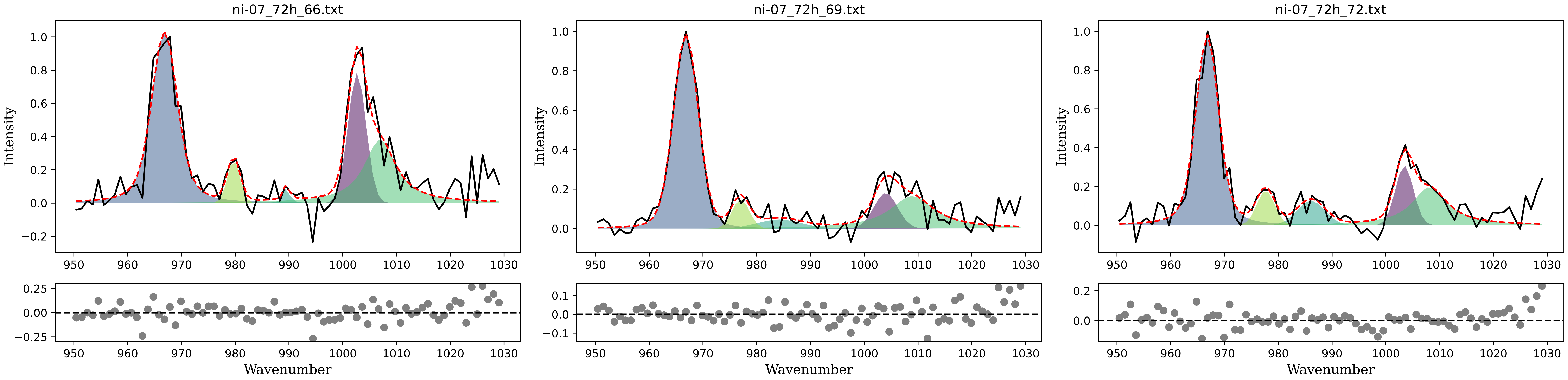

ni-07_72h_66.txt
Intensity
1.0
0.8
0.6
0.4
0.2
0.0
−0.2
950 960 970 980 990 1000 1010 1020 1030
0.25
0.00
−0.25
950 960 970 980 990 1000 1010 1020 1030
Wavenumber
ni-07_72h_69.txt
Intensity
1.0
0.8
0.6
0.4
0.2
0.0
950 960 970 980 990 1000 1010 1020 1030
0.1
0.0
−0.1
950 960 970 980 990 1000 1010 1020 1030
Wavenumber
ni-07_72h_72.txt
Intensity
1.0
0.8
0.6
0.4
0.2
0.0
950 960 970 980 990 1000 1010 1020 1030
0.2
0.0
950 960 970 980 990 1000 1010 1020 1030
Wavenumber

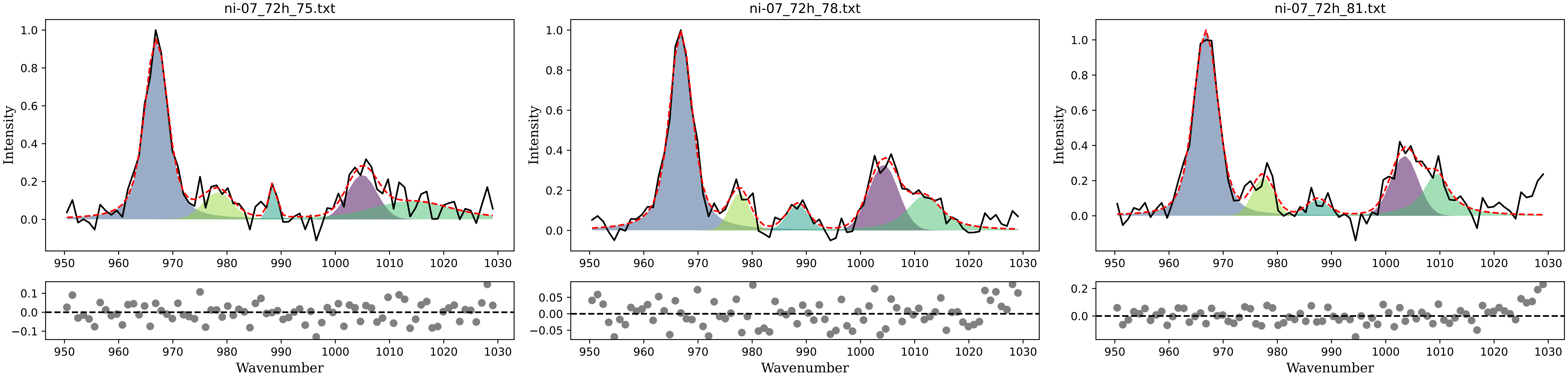

ni-07_72h_75.txt
Intensity
1.0
0.8
0.6
0.4
0.2
0.0
950 960 970 980 990 1000 1010 1020 1030
0.1
0.0
−0.1
950 960 970 980 990 1000 1010 1020 1030
Wavenumber
ni-07_72h_78.txt
Intensity
1.0
0.8
0.6
0.4
0.2
0.0
950 960 970 980 990 1000 1010 1020 1030
0.05
0.00
−0.05
950 960 970 980 990 1000 1010 1020 1030
Wavenumber
ni-07_72h_81.txt
Intensity
1.0
0.8
0.6
0.4
0.2
0.0
950 960 970 980 990 1000 1010 1020 1030
0.2
0.0
950 960 970 980 990 1000 1010 1020 1030
Wavenumber

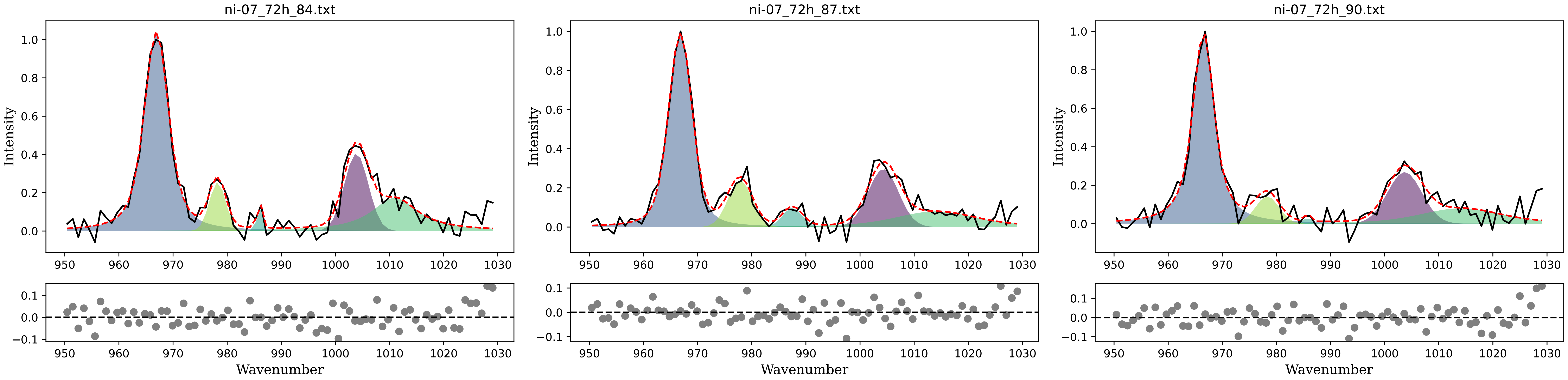

ni-07_72h_84.txt
Intensity
1.0
0.8
0.6
0.4
0.2
0.0
950 960 970 980 990 1000 1010 1020 1030
0.1
0.0
−0.1
950 960 970 980 990 1000 1010 1020 1030
Wavenumber
ni-07_72h_87.txt
Intensity
1.0
0.8
0.6
0.4
0.2
0.0
950 960 970 980 990 1000 1010 1020 1030
0.1
0.0
−0.1
950 960 970 980 990 1000 1010 1020 1030
Wavenumber
ni-07_72h_90.txt
Intensity
1.0
0.8
0.6
0.4
0.2
0.0
950 960 970 980 990 1000 1010 1020 1030
0.1
0.0
−0.1
950 960 970 980 990 1000 1010 1020 1030
Wavenumber

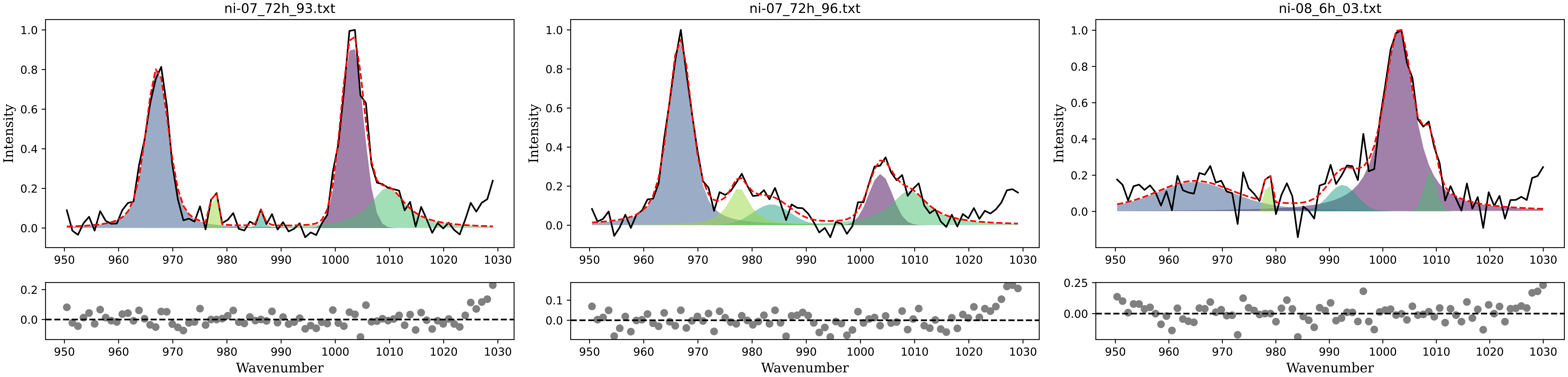

ni-07_72h_93.txt
Intensity
1.0
0.8
0.6
0.4
0.2
0.0
950 960 970 980 990 1000 1010 1020 1030
0.2
0.0
950 960 970 980 990 1000 1010 1020 1030
Wavenumber
ni-07_72h_96.txt
Intensity
1.0
0.8
0.6
0.4
0.2
0.0
950 960 970 980 990 1000 1010 1020 1030
0.1
0.0
950 960 970 980 990 1000 1010 1020 1030
Wavenumber
ni-08_6h_03.txt
Intensity
1.0
0.8
0.6
0.4
0.2
0.0
950 960 970 980 990 1000 1010 1020 1030
0.25
0.00
950 960 970 980 990 1000 1010 1020 1030
Wavenumber

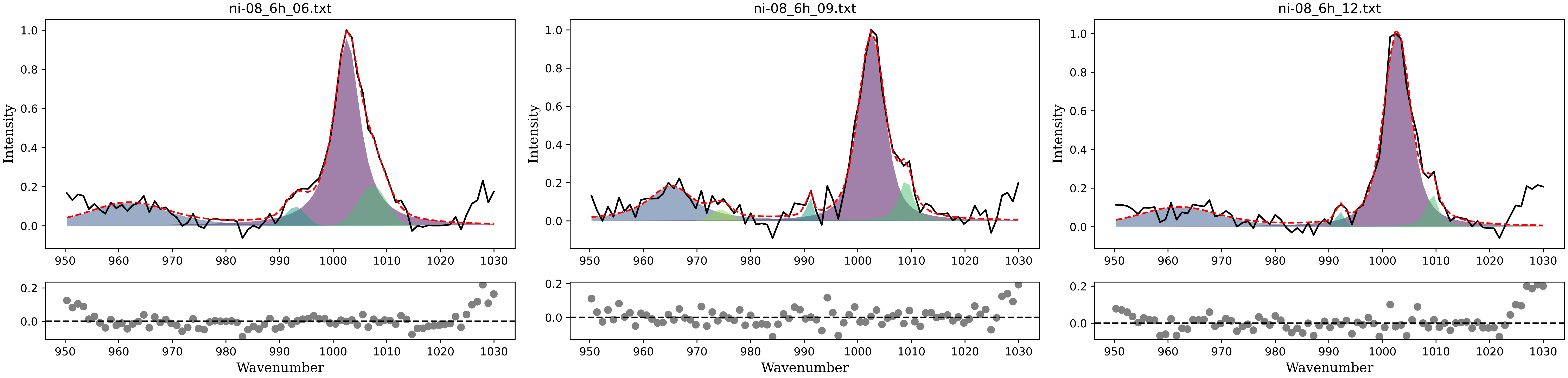

ni-08_6h_06.txt
Intensity
1.0
0.8
0.6
0.4
0.2
0.0
950 960 970 980 990 1000 1010 1020 1030
0.2
0.0
950 960 970 980 990 1000 1010 1020 1030
Wavenumber
ni-08_6h_09.txt
Intensity
1.0
0.8
0.6
0.4
0.2
0.0
950 960 970 980 990 1000 1010 1020 1030
0.2
0.0
950 960 970 980 990 1000 1010 1020 1030
Wavenumber
ni-08_6h_12.txt
Intensity
1.0
0.8
0.6
0.4
0.2
0.0
950 960 970 980 990 1000 1010 1020 1030
0.2
0.0
950 960 970 980 990 1000 1010 1020 1030
Wavenumber

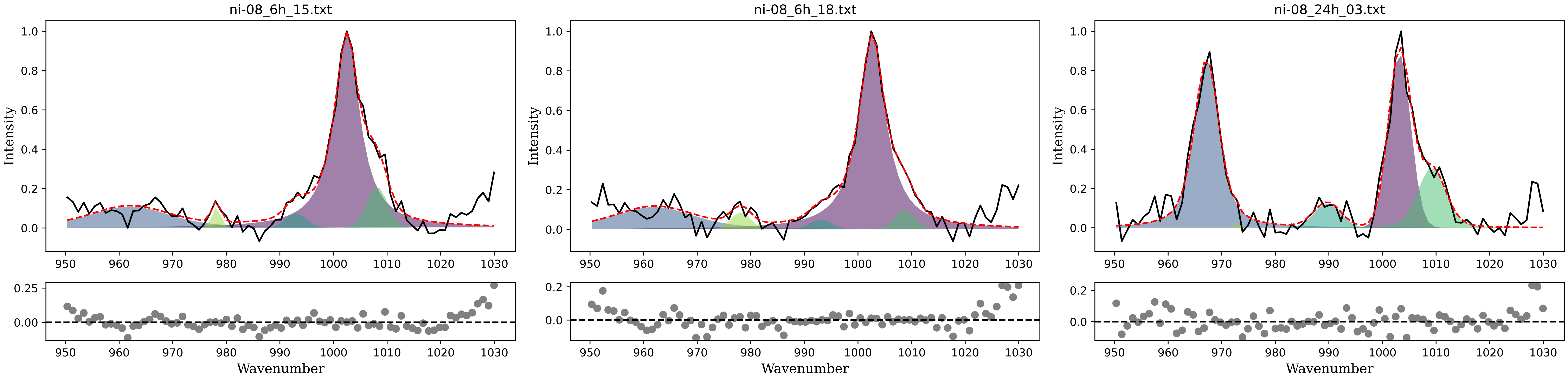

ni-08_6h_15.txt
Intensity
1.0
0.8
0.6
0.4
0.2
0.0
950 960 970 980 990 1000 1010 1020 1030
0.25
0.00
950 960 970 980 990 1000 1010 1020 1030
Wavenumber
ni-08_6h_18.txt
Intensity
1.0
0.8
0.6
0.4
0.2
0.0
950 960 970 980 990 1000 1010 1020 1030
0.2
0.0
950 960 970 980 990 1000 1010 1020 1030
Wavenumber
ni-08_24h_03.txt
Intensity
1.0
0.8
0.6
0.4
0.2
0.0
950 960 970 980 990 1000 1010 1020 1030
0.2
0.0
950 960 970 980 990 1000 1010 1020 1030
Wavenumber

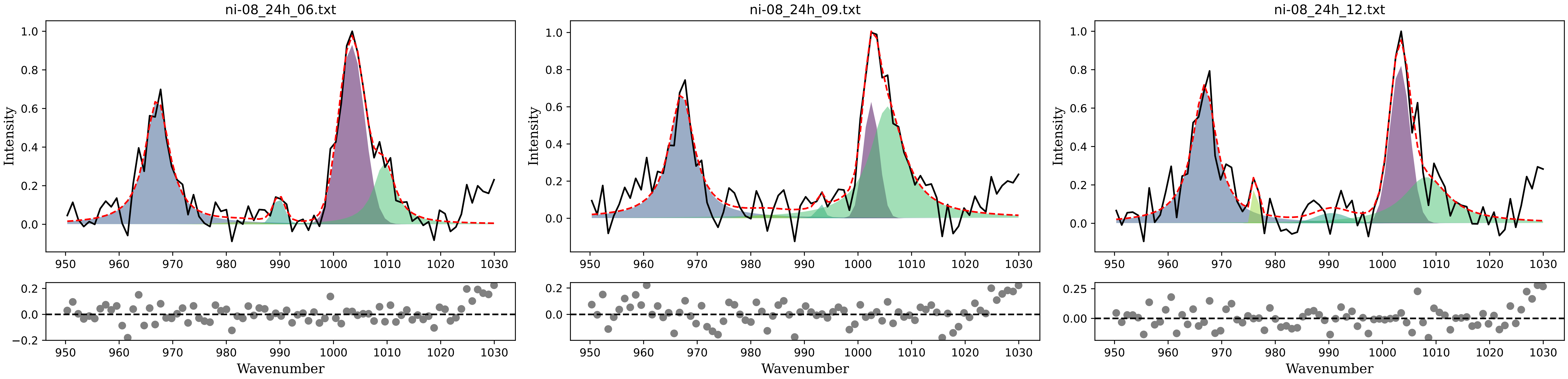

ni-08_24h_06.txt
Intensity
1.0
0.8
0.6
0.4
0.2
0.0
950 960 970 980 990 1000 1010 1020 1030
0.2
0.0
−0.2
950 960 970 980 990 1000 1010 1020 1030
Wavenumber
ni-08_24h_09.txt
Intensity
1.0
0.8
0.6
0.4
0.2
0.0
950 960 970 980 990 1000 1010 1020 1030
0.2
0.0
950 960 970 980 990 1000 1010 1020 1030
Wavenumber
ni-08_24h_12.txt
Intensity
1.0
0.8
0.6
0.4
0.2
0.0
950 960 970 980 990 1000 1010 1020 1030
0.25
0.00
950 960 970 980 990 1000 1010 1020 1030
Wavenumber

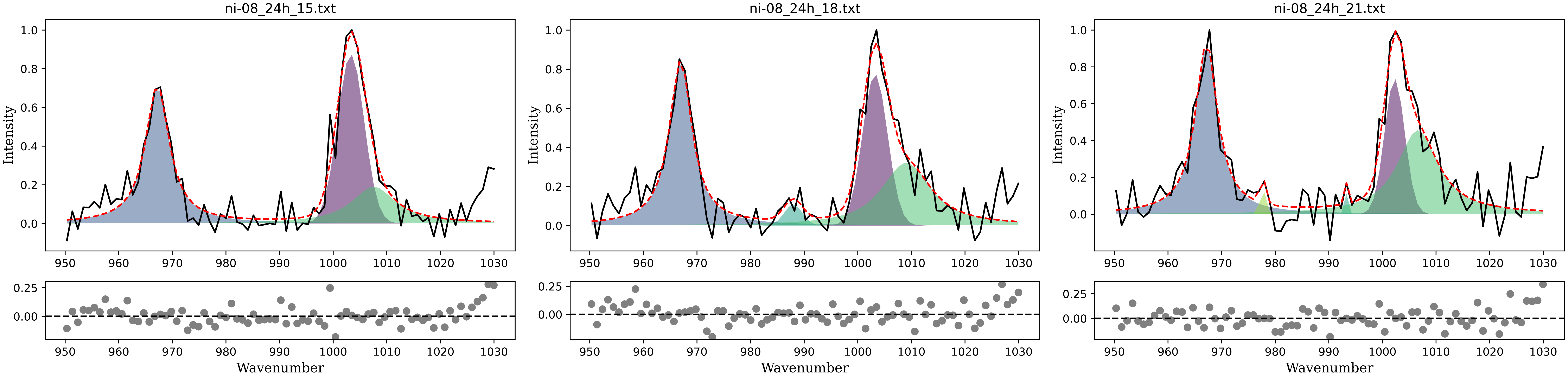

ni-08_24h_15.txt
Intensity
0.0 0.2 0.4 0.6 0.8 1.0
950 960 970 980 990 1000 1010 1020 1030
0.00 0.25
950 960 970 980 990 1000 1010 1020 1030
Wavenumber
ni-08_24h_18.txt
Intensity
0.0 0.2 0.4 0.6 0.8 1.0
950 960 970 980 990 1000 1010 1020 1030
0.00 0.25
950 960 970 980 990 1000 1010 1020 1030
Wavenumber
ni-08_24h_21.txt
Intensity
0.0 0.2 0.4 0.6 0.8 1.0
950 960 970 980 990 1000 1010 1020 1030
0.00 0.25
950 960 970 980 990 1000 1010 1020 1030
Wavenumber

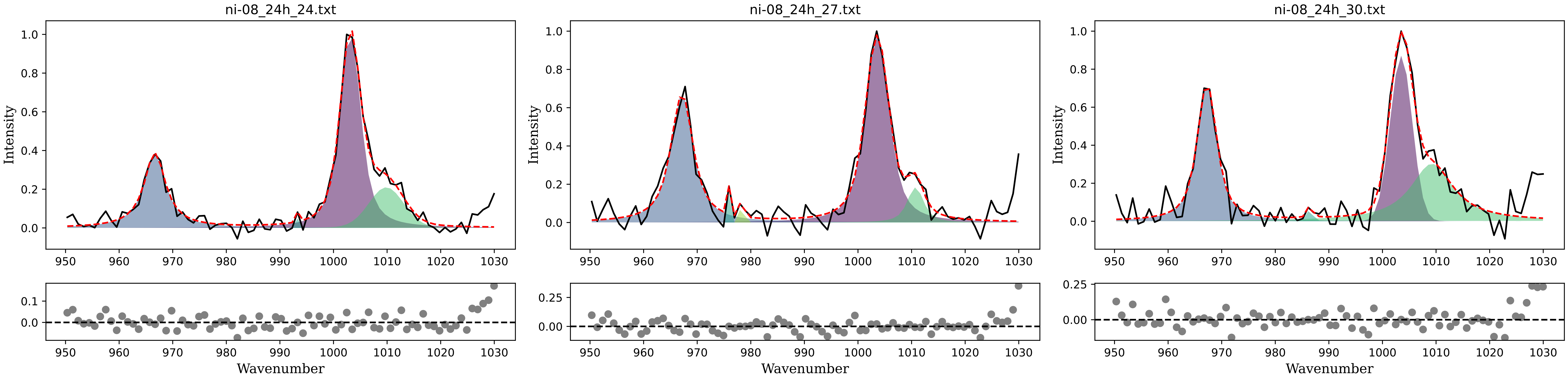

ni-08_24h_24.txt
Intensity
1.0
0.8
0.6
0.4
0.2
0.0
950 960 970 980 990 1000 1010 1020 1030
0.1
0.0
950 960 970 980 990 1000 1010 1020 1030
Wavenumber
ni-08_24h_27.txt
Intensity
1.0
0.8
0.6
0.4
0.2
0.0
950 960 970 980 990 1000 1010 1020 1030
0.25
0.00
950 960 970 980 990 1000 1010 1020 1030
Wavenumber
ni-08_24h_30.txt
Intensity
1.0
0.8
0.6
0.4
0.2
0.0
950 960 970 980 990 1000 1010 1020 1030
0.25
0.00
950 960 970 980 990 1000 1010 1020 1030
Wavenumber

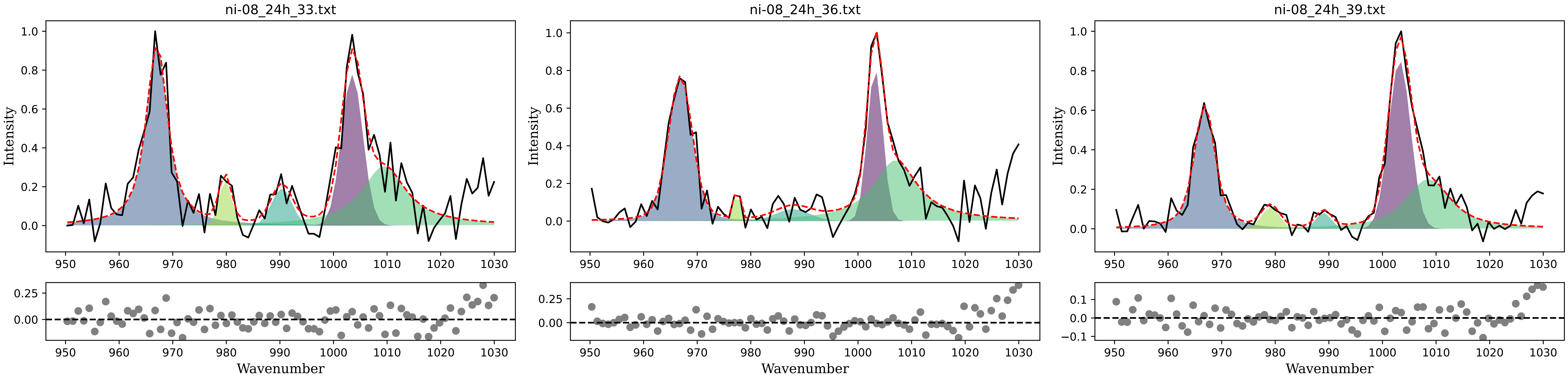

ni-08_24h_33.txt
Intensity
1.0
0.8
0.6
0.4
0.2
0.0
950 960 970 980 990 1000 1010 1020 1030
0.25
0.00
950 960 970 980 990 1000 1010 1020 1030
Wavenumber
ni-08_24h_36.txt
Intensity
1.0
0.8
0.6
0.4
0.2
0.0
950 960 970 980 990 1000 1010 1020 1030
0.25
0.00
950 960 970 980 990 1000 1010 1020 1030
Wavenumber
ni-08_24h_39.txt
Intensity
1.0
0.8
0.6
0.4
0.2
0.0
950 960 970 980 990 1000 1010 1020 1030
0.1
0.0
−0.1
950 960 970 980 990 1000 1010 1020 1030
Wavenumber

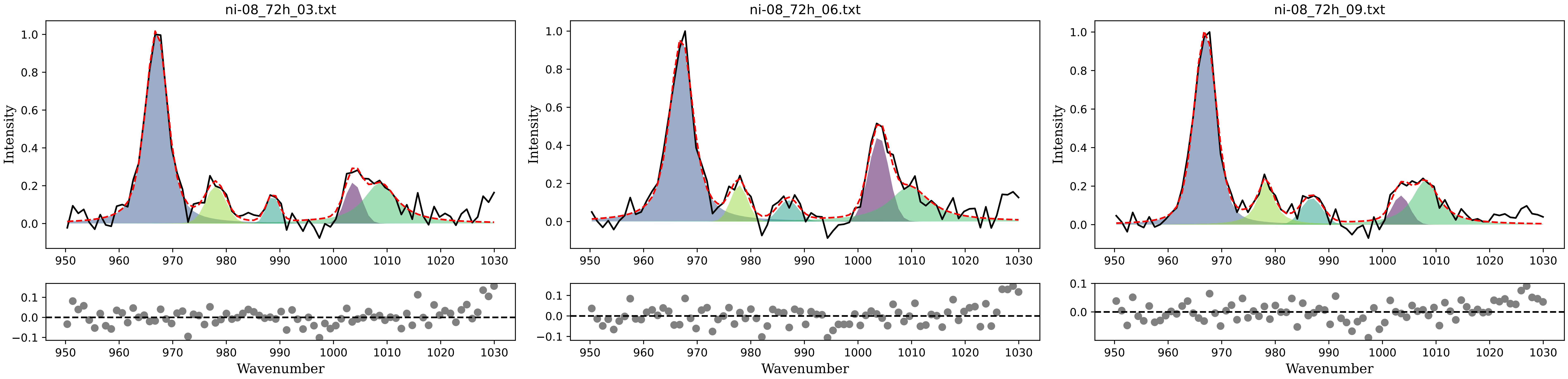

ni-08_72h_03.txt
Intensity
0.0 0.2 0.4 0.6 0.8 1.0
950 960 970 980 990 1000 1010 1020 1030
−0.1 0.0 0.1
950 960 970 980 990 1000 1010 1020 1030
Wavenumber
ni-08_72h_06.txt
Intensity
0.0 0.2 0.4 0.6 0.8 1.0
950 960 970 980 990 1000 1010 1020 1030
−0.1 0.0 0.1
950 960 970 980 990 1000 1010 1020 1030
Wavenumber
ni-08_72h_09.txt
Intensity
0.0 0.2 0.4 0.6 0.8 1.0
950 960 970 980 990 1000 1010 1020 1030
0.0 0.1
950 960 970 980 990 1000 1010 1020 1030
Wavenumber

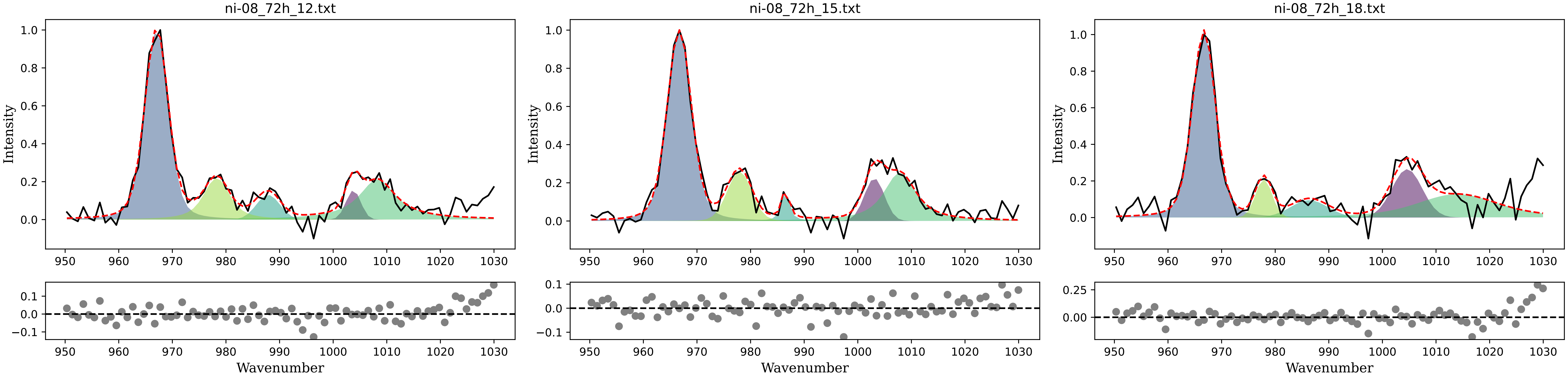

ni-08_72h_12.txt
Intensity
1.0
0.8
0.6
0.4
0.2
0.0
950 960 970 980 990 1000 1010 1020 1030
0.1
0.0
−0.1
950 960 970 980 990 1000 1010 1020 1030
Wavenumber
ni-08_72h_15.txt
Intensity
1.0
0.8
0.6
0.4
0.2
0.0
950 960 970 980 990 1000 1010 1020 1030
0.1
0.0
−0.1
950 960 970 980 990 1000 1010 1020 1030
Wavenumber
ni-08_72h_18.txt
Intensity
1.0
0.8
0.6
0.4
0.2
0.0
950 960 970 980 990 1000 1010 1020 1030
0.25
0.00
950 960 970 980 990 1000 1010 1020 1030
Wavenumber

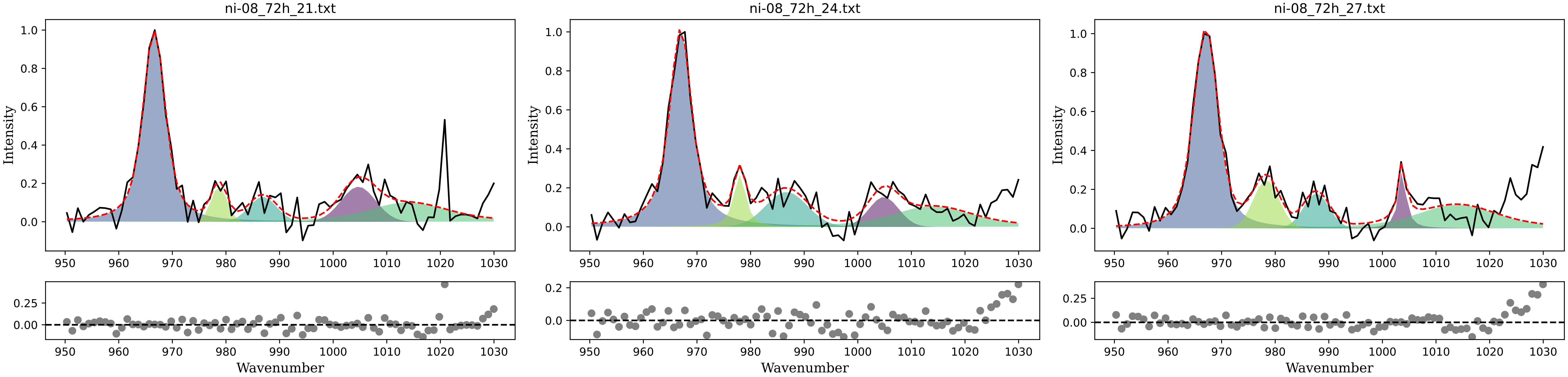

ni-08_72h_21.txt
Intensity
1.0
0.8
0.6
0.4
0.2
0.0
950 960 970 980 990 1000 1010 1020 1030
0.25
0.00
950 960 970 980 990 1000 1010 1020 1030
Wavenumber
ni-08_72h_24.txt
Intensity
1.0
0.8
0.6
0.4
0.2
0.0
950 960 970 980 990 1000 1010 1020 1030
0.2
0.0
950 960 970 980 990 1000 1010 1020 1030
Wavenumber
ni-08_72h_27.txt
Intensity
1.0
0.8
0.6
0.4
0.2
0.0
950 960 970 980 990 1000 1010 1020 1030
0.25
0.00
950 960 970 980 990 1000 1010 1020 1030
Wavenumber

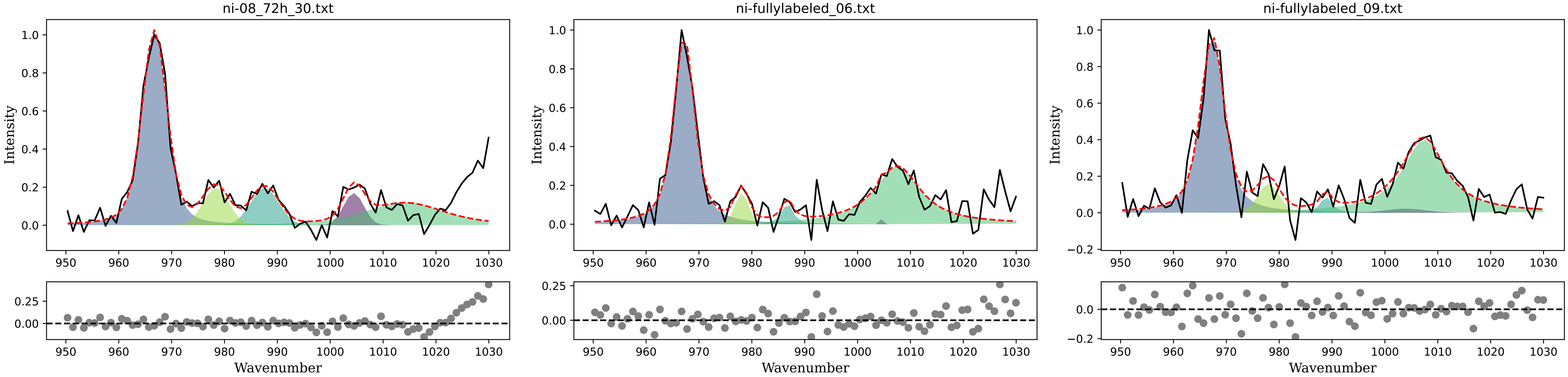

ni-08_72h_30.txt
Intensity
1.0
0.8
0.6
0.4
0.2
0.0
950 960 970 980 990 1000 1010 1020 1030
0.25
0.00
950 960 970 980 990 1000 1010 1020 1030
Wavenumber
ni-fullylabeled_06.txt
Intensity
1.0
0.8
0.6
0.4
0.2
0.0
950 960 970 980 990 1000 1010 1020 1030
0.25
0.00
950 960 970 980 990 1000 1010 1020 1030
Wavenumber
ni-fullylabeled_09.txt
Intensity
1.0
0.8
0.6
0.4
0.2
0.0
−0.2
950 960 970 980 990 1000 1010 1020 1030
0.0
−0.2
950 960 970 980 990 1000 1010 1020 1030
Wavenumber

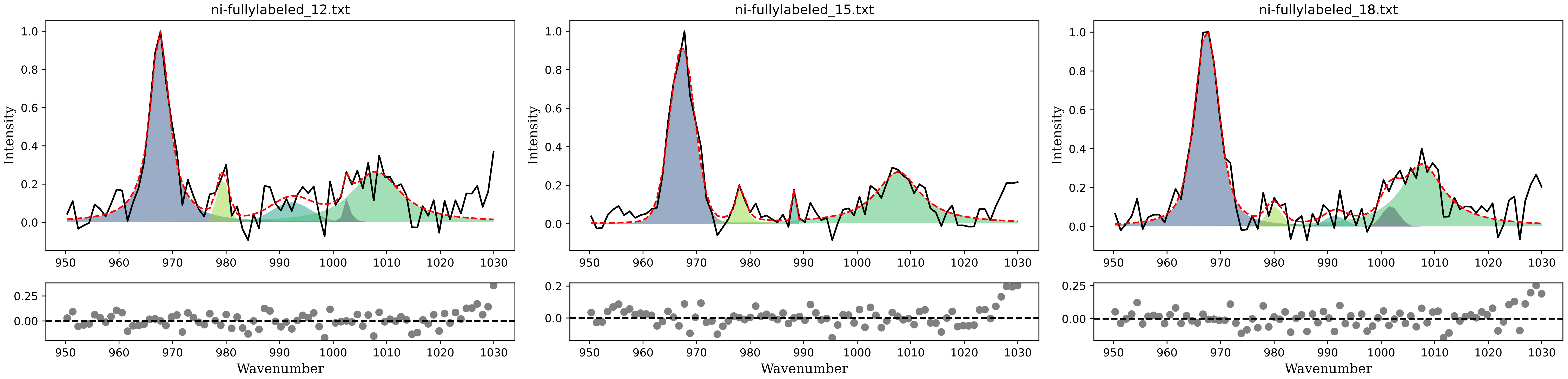

ni-fullylabeled_12.txt
Intensity
1.0
0.8
0.6
0.4
0.2
0.0
950 960 970 980 990 1000 1010 1020 1030
0.25
0.00
950 960 970 980 990 1000 1010 1020 1030
Wavenumber
ni-fullylabeled_15.txt
Intensity
1.0
0.8
0.6
0.4
0.2
0.0
950 960 970 980 990 1000 1010 1020 1030
0.2
0.0
950 960 970 980 990 1000 1010 1020 1030
Wavenumber
ni-fullylabeled_18.txt
Intensity
1.0
0.8
0.6
0.4
0.2
0.0
950 960 970 980 990 1000 1010 1020 1030
0.25
0.00
950 960 970 980 990 1000 1010 1020 1030
Wavenumber

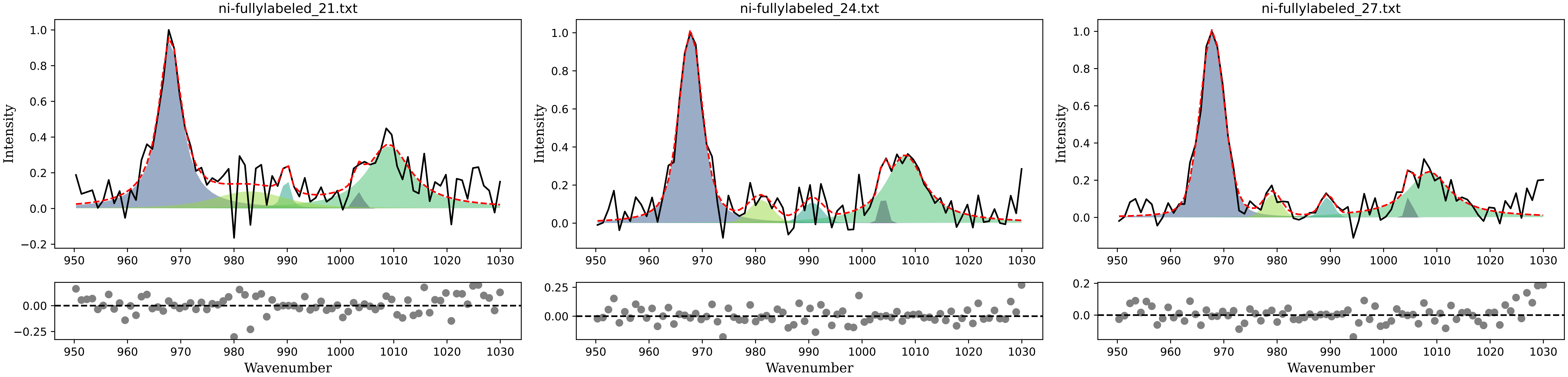

ni-fullylabeled_21.txt
Intensity
1.0
0.8
0.6
0.4
0.2
0.0
−0.2
950 960 970 980 990 1000 1010 1020 1030
0.00
−0.25
950 960 970 980 990 1000 1010 1020 1030
Wavenumber
ni-fullylabeled_24.txt
Intensity
1.0
0.8
0.6
0.4
0.2
0.0
950 960 970 980 990 1000 1010 1020 1030
0.25
0.00
950 960 970 980 990 1000 1010 1020 1030
Wavenumber
ni-fullylabeled_27.txt
Intensity
1.0
0.8
0.6
0.4
0.2
0.0
950 960 970 980 990 1000 1010 1020 1030
0.2
0.0
950 960 970 980 990 1000 1010 1020 1030
Wavenumber

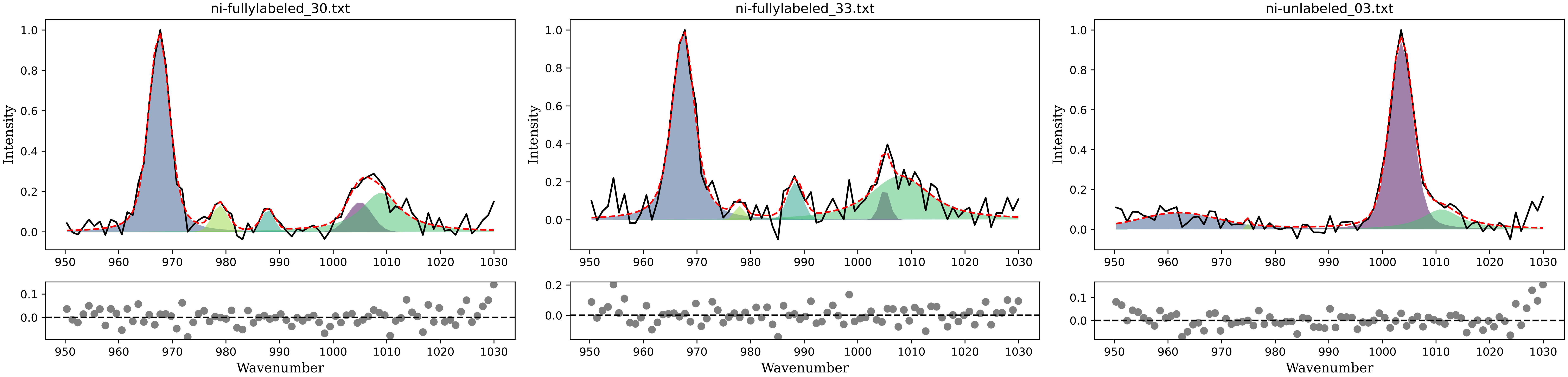

ni-fullylabeled_30.txt
Intensity
1.0
0.8
0.6
0.4
0.2
0.0
950 960 970 980 990 1000 1010 1020 1030
0.1
0.0
950 960 970 980 990 1000 1010 1020 1030
Wavenumber
ni-fullylabeled_33.txt
Intensity
1.0
0.8
0.6
0.4
0.2
0.0
950 960 970 980 990 1000 1010 1020 1030
0.2
0.0
950 960 970 980 990 1000 1010 1020 1030
Wavenumber
ni-unlabeled_03.txt
Intensity
1.0
0.8
0.6
0.4
0.2
0.0
950 960 970 980 990 1000 1010 1020 1030
0.1
0.0
950 960 970 980 990 1000 1010 1020 1030
Wavenumber

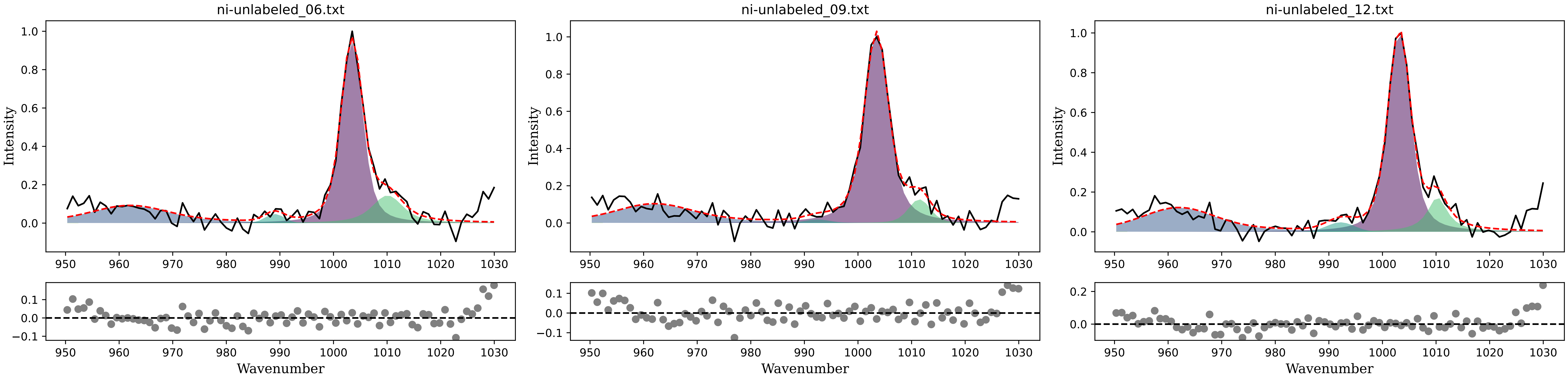

ni-unlabeled_06.txt
Intensity
1.0
0.8
0.6
0.4
0.2
0.0
950 960 970 980 990 1000 1010 1020 1030
0.1
0.0
−0.1
950 960 970 980 990 1000 1010 1020 1030
Wavenumber
ni-unlabeled_09.txt
Intensity
1.0
0.8
0.6
0.4
0.2
0.0
950 960 970 980 990 1000 1010 1020 1030
0.1
0.0
−0.1
950 960 970 980 990 1000 1010 1020 1030
Wavenumber
ni-unlabeled_12.txt
Intensity
1.0
0.8
0.6
0.4
0.2
0.0
950 960 970 980 990 1000 1010 1020 1030
0.2
0.0
950 960 970 980 990 1000 1010 1020 1030
Wavenumber

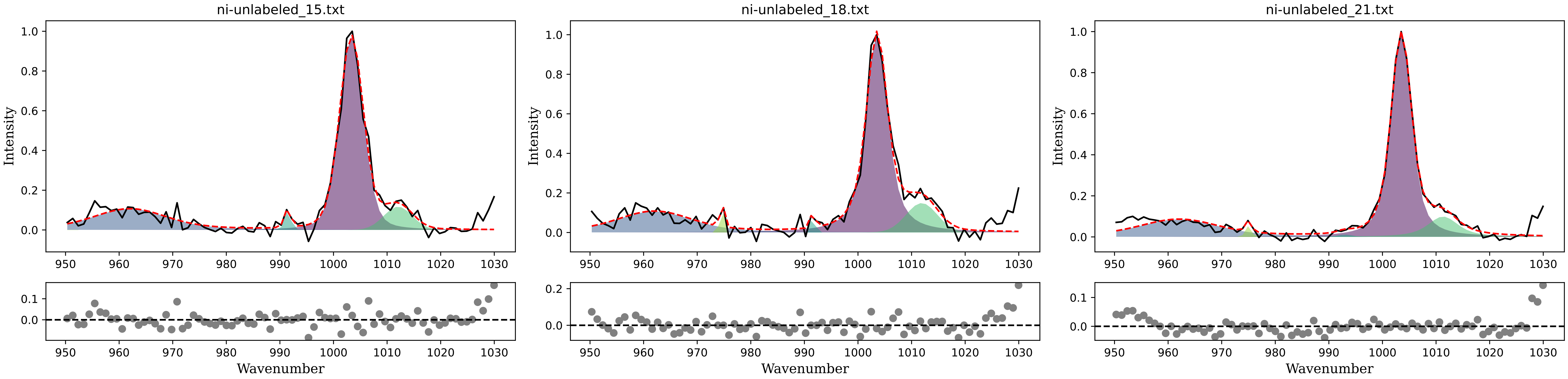

ni-unlabeled_15.txt
Intensity
1.0
0.8
0.6
0.4
0.2
0.0
950 960 970 980 990 1000 1010 1020 1030
0.1
0.0
950 960 970 980 990 1000 1010 1020 1030
Wavenumber
ni-unlabeled_18.txt
Intensity
1.0
0.8
0.6
0.4
0.2
0.0
950 960 970 980 990 1000 1010 1020 1030
0.2
0.0
950 960 970 980 990 1000 1010 1020 1030
Wavenumber
ni-unlabeled_21.txt
Intensity
1.0
0.8
0.6
0.4
0.2
0.0
950 960 970 980 990 1000 1010 1020 1030
0.1
0.0
950 960 970 980 990 1000 1010 1020 1030
Wavenumber

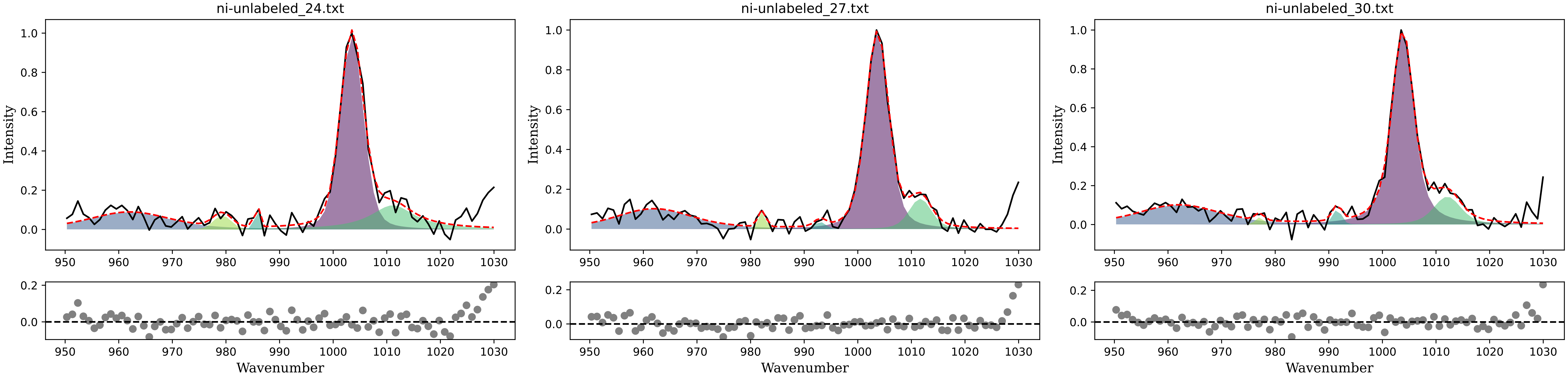

ni-unlabeled_24.txt
Intensity
1.0
0.8
0.6
0.4
0.2
0.0
950 960 970 980 990 1000 1010 1020 1030
0.2
0.0
950 960 970 980 990 1000 1010 1020 1030
Wavenumber
ni-unlabeled_27.txt
Intensity
1.0
0.8
0.6
0.4
0.2
0.0
950 960 970 980 990 1000 1010 1020 1030
0.2
0.0
950 960 970 980 990 1000 1010 1020 1030
Wavenumber
ni-unlabeled_30.txt
Intensity
1.0
0.8
0.6
0.4
0.2
0.0
950 960 970 980 990 1000 1010 1020 1030
0.2
0.0
950 960 970 980 990 1000 1010 1020 1030
Wavenumber

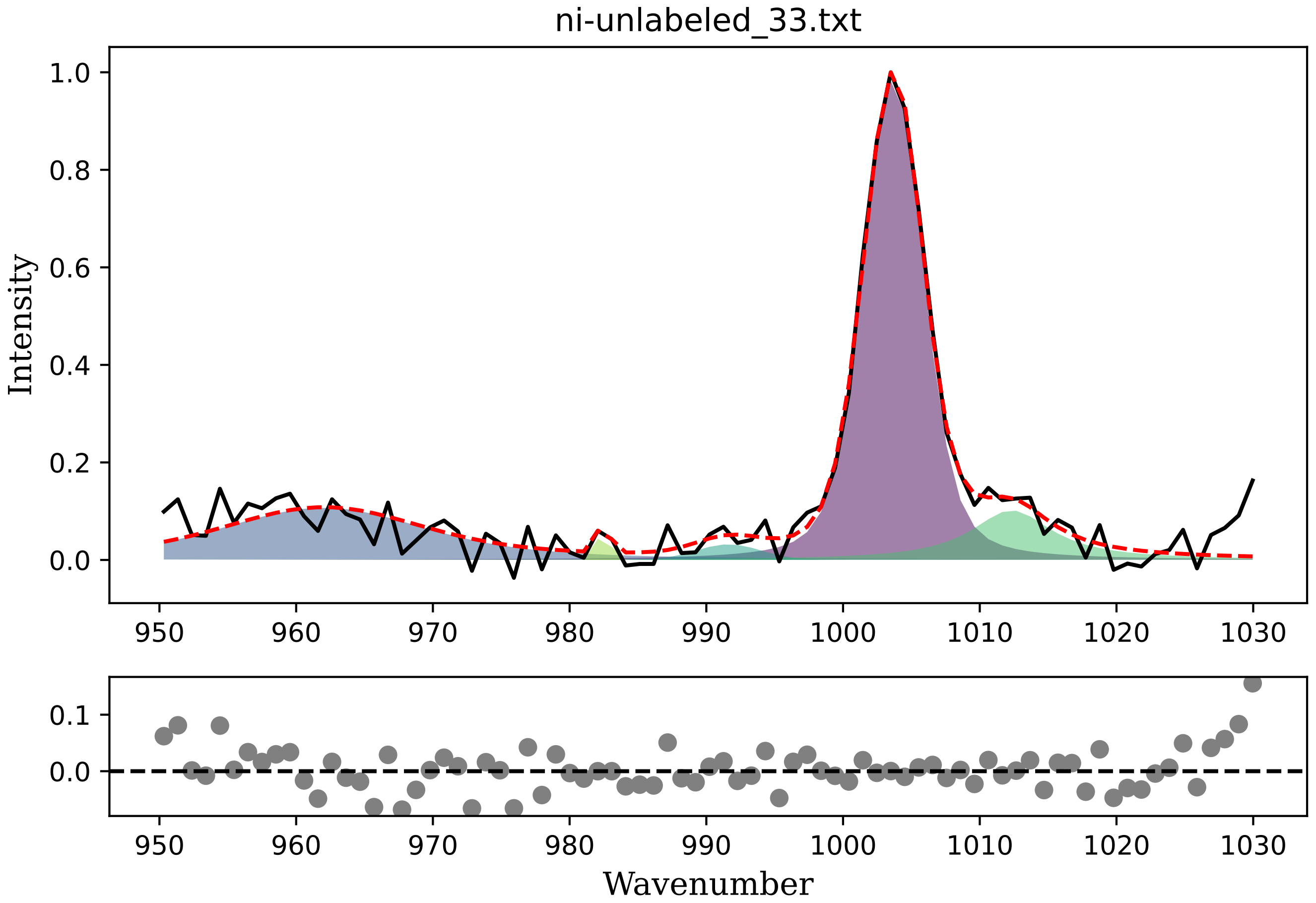

ni-unlabeled_33.txt
Intensity
1.0
0.8
0.6
0.4
0.2
0.0
950 960 970 980 990 1000 1010 1020 1030
0.1
0.0
950 960 970 980 990 1000 1010 1020 1030
Wavenumber
